# Ramp-up dynamic BH3 profiling expands rapid functional drug testing to solid tumor core biopsies

**DOI:** 10.64898/2026.12.17.774277

**Authors:** Gabriella Antonellis, Shaili Soni, Michael Yorsz, Emmalyn Lecky, Atreyi Mukherji, Elizabeth Stover, Anthony Letai, Patrick Bhola

## Abstract

Functional precision medicine (FPM), in which patient-derived tumor cells are tested against drugs ex vivo, is an emerging approach to guide therapy selection in cancer. Dynamic BH3 profiling (DBP) is one such assay that measures drug-induced apoptotic signaling after 24-hour ex vivo drug exposure. However, DBP and many other functional assays often require more cancer cells than are typically obtained from diagnostic solid tumor biopsies. This requirement can necessitate ex vivo expansion that may alter drug sensitivity or exclude limited samples from functional testing altogether. Here, we developed ramp-up dynamic BH3 profiling (RUDBP), a low-input adaptation of DBP that uses live single-cell imaging and stepwise addition of pro-apoptotic peptides to measure drug-induced apoptotic priming after 24 hours of ex vivo drug exposure. RUDBP detected drug-induced apoptotic priming in cancer cell lines using as few as 1000 plated cancer cells per drug condition and retrospectively predicted in vivo drug response in genetically engineered mouse and patient-derived xenograft models. RUDBP also identified candidate drug vulnerabilities directly from ex vivo human tumor core biopsies. These findings suggest that RUDBP can identify candidate active drugs for cancer patients from core needle biopsy material, supporting its prospective evaluation as a functional biomarker of therapy response.

## INTRODUCTION

A central goal of precision oncology is to use biomarkers to match patients with effective therapies^1^. Functional precision medicine (FPM), in which living patient-derived cells are exposed directly to drugs and assessed for evidence of drug response, is a growing class of such biomarkers^2^. New assays and improved clinical workflows have accelerated progress in FPM, particularly in hematologic malignancies^3,4^, where large quantities of viable tumor cells can often be obtained from blood or bone marrow. Although progress has been made in applying FPM to solid tumors^5,6^, broader implementation has been more challenging, in part owing to limited tissue obtained from surgery or biopsy^2,7^. One strategy to expand FPM in solid tumors is to develop assays that can work on routinely collected clinical specimens, including minimally invasive core needle biopsies, which are often obtained for diagnosis, staging, or clinical trial enrollment.

Dynamic BH3 profiling (DBP) is a functional assay that exposes cancer cells to drugs ex vivo and measures changes in apoptotic priming following treatment^8^. Because DBP detects the initiation of apoptotic signaling prior to frank cell death, it can identify drug-induced vulnerabilities after drug exposures as short as 24 hours, obviating the need for long-term ex vivo culture. In DBP, following the exposure of cells to drugs, mitochondria within plasma membrane–permeabilized cells are exposed to synthetic BH3-domain peptides, and mitochondrial outer membrane permeabilization (MOMP) is measured as a readout of apoptotic sensitivity. Cells primed for apoptosis by drug treatment undergo MOMP at lower peptide concentrations than untreated cells. DBP has previously predicted therapeutic responses to both cytotoxic and targeted therapies in preclinical models of solid tumors and hematologic malignancies, as well as in human patients^9–13^.

Using DBP broadly in solid tumors is often limited by the amount of tissue required. Prior implementations of DBP in solid tumors measured MOMP in fixed cells and required approximately 150,000 cells. This included cells used for a BH3 peptide titration to determine an appropriate peptide concentration for comparing drug-treated and untreated cells^12^. A microfluidic adaptation of DBP reduced cell input, but still required 30,000 cells per treatment to evaluate a single drug^14^. These cell requirements can exceed the yield of diagnostic core biopsies, which may yield hundreds to tens of thousands of recovered viable cells per core^15,16^. Although patient-derived model systems generated from biopsy material are valuable approaches for expanding limited samples for functional studies^17^, continued advances are needed to reliably grow these models and ensure fidelity of drug response phenotypes in long-term cultures^7^.

Here, to enable DBP in small solid tumor samples, we developed ramp-up dynamic BH3 profiling (RUDBP), a low-input adaptation of DBP. RUDBP exposes the same live cells to increasing concentrations of BH3-domain peptides while monitoring mitochondrial depolarization by live single-cell imaging. Unlike fixed-cell HT-DBP, RUDBP avoids a separate peptide-concentration optimization step and enables drug testing with 1000 plated cancer cells per drug treatment (500 cells per replicate). We show that RUDBP detects drug-induced apoptotic priming from limited cell inputs, retrospectively predicts known in vivo therapeutic responses in preclinical cancer models, and identifies candidate drug vulnerabilities from ex vivo human tumor core biopsies. Together, these findings suggest that RUDBP can extend functional precision medicine to solid tumors using tissue samples obtained from core needle biopsies.

## RESULTS

### Ramp-up dynamic BH3 profiling detects drug-induced changes in mitochondrial apoptotic priming

Previous implementations of DBP required a separate control experiment to select an optimal BH3 peptide concentration^12^. This consumes limited cells and can introduce operator-dependent variability (Supplementary Fig 1). To avoid this requirement, we reasoned that by exposing cells to increasing peptide concentrations and monitoring mitochondrial depolarization in real time by live-cell microscopy, we could identify informative concentrations using repeated measurements on the same cells (Fig. 1A). We refer to this approach as ramp-up dynamic BH3 profiling (RUDBP).

**Fig 1.**
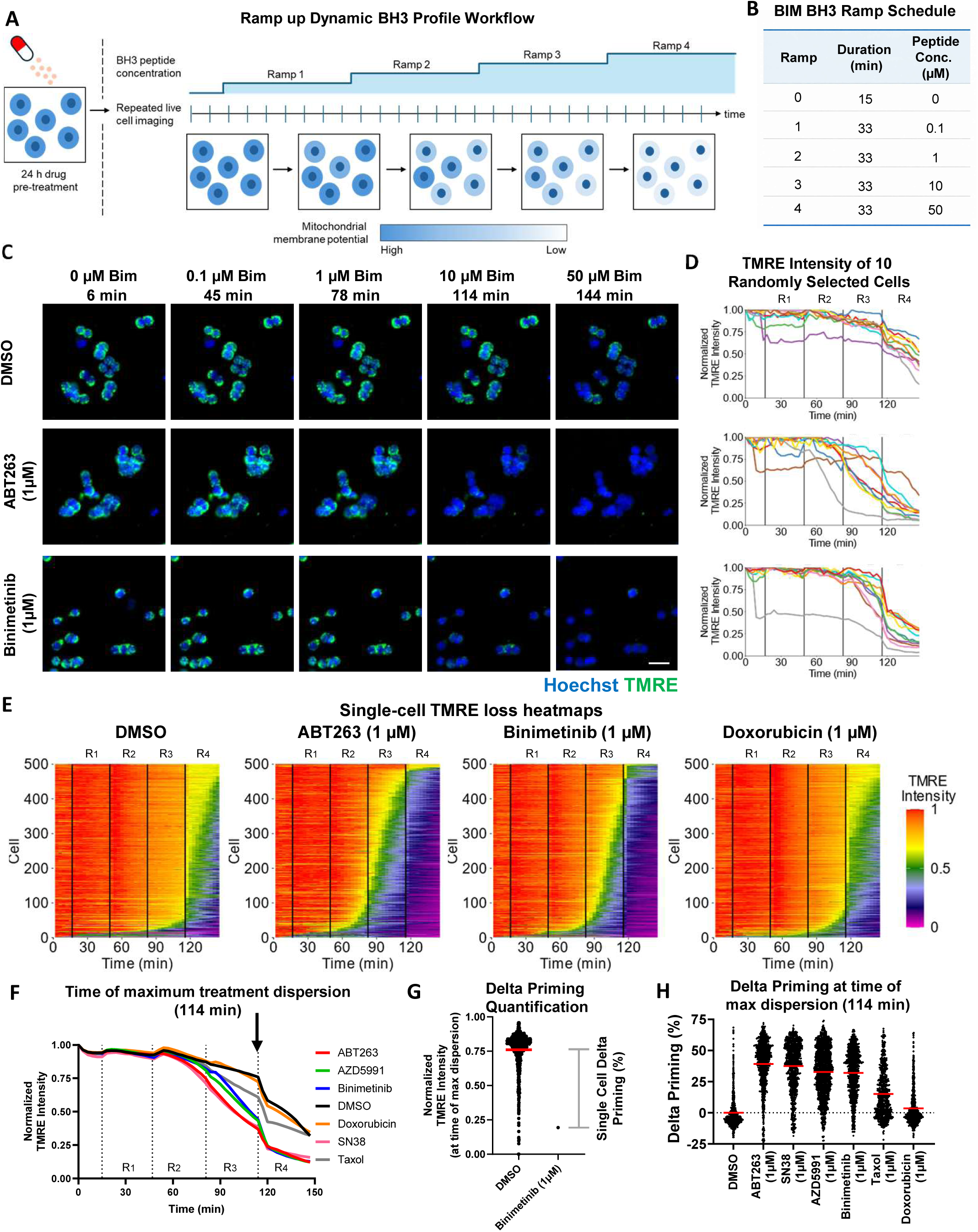
Ramp-up dynamic BH3 profiling measures drug-induced apoptotic priming in HT-29 cells. (A) Schematic of the RUDBP workflow. Cells are plated and treated with drugs for 24 hours, stained with dyes to measure mitochondrial membrane potential and DNA, permeabilized with digitonin, and exposed to stepwise increases in BIM BH3 peptide. Live-cell imaging is performed during peptide ramping to monitor mitochondrial depolarization as a surrogate for mitochondrial outer membrane permeabilization (MOMP). (B) Standard BIM BH3 peptide-ramp schedule showing peptide concentrations and the duration of each step. (C) Representative images showing loss of TMRE fluorescence during RUDBP in HT-29 cells treated with DMSO, ABT-263, or binimetinib. TMRE is shown in green, Hoechst 33342 is shown in blue. Scale bar, 10 μm. (D) Single-cell TMRE traces from 10 randomly selected cells from each treatment condition in C. (E) Single-cell TMRE loss heatmaps for selected treatments. Each row represents an individual cell, time is shown on the x-axis, and TMRE intensity is color-coded from high to low. (F) Mean normalized TMRE intensity over time for DMSO controls and six drug treatments across replicate wells. The arrow indicates the time of maximum treatment dispersion (114 min), calculated using all seven drug treatments, including A1331852, which is not displayed in the line plot. (G) Schematic of delta priming quantification. At the time point of maximum dispersion, delta priming is calculated as the difference between the mean TMRE intensity of DMSO-treated cells and the TMRE intensity of each individual cell, multiplied by 100. (H) Single-cell delta priming values across perturbations pooled across replicate wells from one representative experiment. Red lines indicate the mean delta priming value for each perturbation. Data in (C)–(H) are from one representative experiment with two technical replicate wells per treatment condition. Experiments were performed independently three times.

We first evaluated RUDBP in HT-29 colorectal cancer cells. Cells were plated in 384-well plates, allowed to attach overnight, and treated with drugs or vehicle control for 24 hours. Culture medium was then replaced with BH3 profiling buffer, and cells were stained with Hoechst 33342 to mark nuclei and the mitochondrial membrane potential dye TMRE, which we previously used as a surrogate marker of MOMP^18^. Plasma membranes were permeabilized with digitonin to allow synthetic BH3-domain peptides to access mitochondria. Hoechst 33342 and TMRE fluorescence were imaged every 3 minutes for 15 minutes to establish baseline signal. BIM BH3 peptide was then added stepwise to final concentrations of 0.1, 1, 10, and 50 μM, with imaging continued every 3 minutes for 33 minutes after each increase in peptide concentration (Fig. 1A,B). This schedule represents the standard peptide ramp used in our initial experiments.

In DMSO-treated wells, we observed progressive TMRE loss with increasing BIM BH3 peptide concentrations (Fig. 1C). By contrast, cells treated with the MEK inhibitor binimetinib or the BH3 mimetic ABT-263 showed accelerated TMRE loss at lower BIM BH3 peptide concentrations, consistent with increased apoptotic priming (Fig. 1C, Movie S1). These images indicate that RUDBP can qualitatively detect drug-induced shifts in mitochondrial sensitivity using live-cell peptide ramping.

### Single-cell analysis converts RUDBP imaging into quantitative delta priming measurements

To quantify RUDBP responses at single-cell resolution, we tracked individual cells and measured Hoechst 33342 and TMRE fluorescence over time using CellProfiler and custom scripts in Python and R, building on previously described code^18^, and as described in the Methods. Ten randomly selected cells per treatment condition from representative wells showed peptide concentration–dependent TMRE loss, with more rapid loss in drug-treated cells than in DMSO-treated controls (Fig. 1D).

To visualize priming across the full population, we generated single-cell heatmaps in which individual cells are represented as rows on the y-axis, time on the x-axis, and normalized TMRE intensity as a color scale (Fig. 1E). In DMSO-treated wells, MOMP-associated TMRE loss began after addition of 50 μM BIM BH3 peptide during ramp 4. By contrast, selected drug-treated cells showed TMRE loss during the third peptide ramp, corresponding to 10 μM BIM, consistent with increased mitochondrial sensitivity to BH3 peptide exposure (Fig. 1E).

We next sought to convert these observations into a quantitative measure of drug-induced apoptotic priming, referred to as delta priming. We first evaluated mean normalized TMRE intensity over time for each perturbation and found that several drug treatments accelerated TMRE loss relative to DMSO-treated controls (Fig. 1F). Notably, many early and late time points were less informative for distinguishing treatment conditions. We therefore developed an automated approach to identify the time point at which drug treatments produced the greatest aggregate difference in normalized TMRE intensity from DMSO controls. At each imaging time point, we calculated the mean normalized TMRE intensity for each drug treatment and the DMSO control. We then calculated the absolute difference between each drug-treatment mean and the DMSO mean and summed these differences across drug treatments (Supplementary Fig. 2). The time point at which this sum reached its maximum was defined as the time of maximum treatment dispersion and selected for delta priming analysis. For HT-29 cells, this occurred 114 minutes after the start of live-cell imaging.

At this algorithmically selected time point, we calculated the mean normalized TMRE intensity of DMSO-treated cells and measured the difference between this value and the normalized TMRE intensity of each individual cell. This difference, multiplied by 100 to express the normalized fractional difference as a percentage, was defined as delta priming (Fig. 1G). Delta priming was calculated for all single cells, including DMSO-treated cells, generating both a single-cell distribution and a mean delta priming value for each drug condition (Fig. 1H). Together, these data show that RUDBP converts live-cell peptide-ramp imaging into quantitative single-cell measurements of drug-induced apoptotic priming.

### Defining the lower cell-input limit for RUDBP

Functional precision medicine on solid tumor biopsies may benefit from assays that remain reliable even when only small numbers of viable cancer cells are available. Therefore, we next sought to define the lower cell-input limit for RUDBP. LPS141 liposarcoma cells were plated at 2,000, 500, 100, or 50 cells per well. Cells were treated for 24 hours with A1331852 (BCL-XL inhibitor), BTX-A51 (CK1α inhibitor), AZD5991 (MCL-1 inhibitor), trabectedin, or venetoclax (BCL-2 inhibitor), each at 1 μM, or DMSO; and analyzed by RUDBP using the BIM BH3 peptide-ramp schedule described above (Fig. 2A,B, Movie S2). As expected, the number of analyzed cells per well decreased with plating density, although fewer cells were analyzed than plated, likely due to incomplete attachment and the limited imaging field (Fig. 2C).

**Fig 2.**
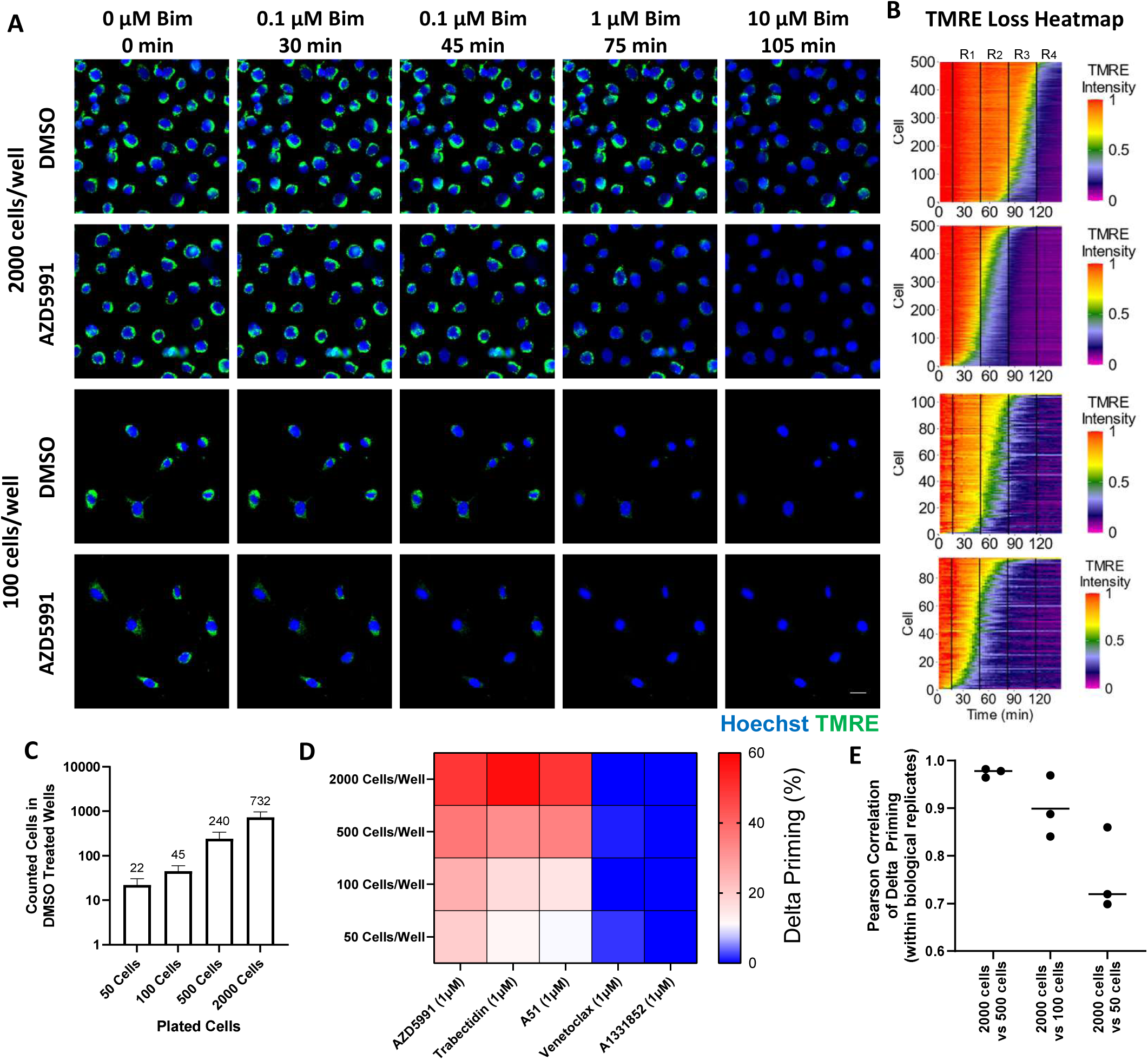
Testing the lower cell-line input limit of RUDBP. (A) Representative images of LPS141 cells during RUDBP after 24-hour pretreatment with DMSO or AZD5991. Images are shown for 2,000 and 100 plated cells per well. TMRE is shown in green and Hoechst 33342 in blue. Scale bar, 10 μm. (B) Single-cell TMRE loss heatmaps for the LPS141 conditions shown in (A). Each row represents an individual cell, time is shown on the x-axis, and normalized TMRE intensity is color-coded from high to low. (C) Relationship between the number of cells plated per well and the mean number of cells counted per well (y-axis). Bars represent means and standard deviations of cell counts pooled across three independent experiments, with up to three technical replicate wells per experiment. (D) Heatmap of mean delta priming at the time point of maximum treatment dispersion for LPS141 cells plated at different cell inputs per well. Rows indicate plating densities, and columns indicate drug treatments. Values represent the mean across three independent experiments, each with two technical replicate wells per condition. Drug treatments are ordered from left to right by decreasing mean delta priming across all plating densities. (E) Pearson correlation between delta priming measured at 2,000 cells per well and delta priming measured at lower plating densities of 500, 100, and 50 plated cells per well. Each dot represents a Pearson correlation coefficient from independent experiments.

We next compared delta priming measurements at reduced cell inputs with those obtained at 2,000 cells per well. At both 2,000 and 100 plated cells per well, the MCL-1 inhibitor AZD5991 accelerated TMRE loss, indicating that RUDBP could detect drug-induced mitochondrial priming at low input (Fig. 2A,B). Across three independent experiments, mean delta priming measurements showed similar patterns of drug-induced apoptotic priming at 2,000, 500, and 100 plated cells per well, whereas the magnitude of drug-induced priming generally decreased with decreasing cell input (Fig. 2D).

To evaluate the reliability of RUDBP at lower cell inputs, we used two complementary approaches. First, we compared delta priming values at each reduced plating density with those measured at 2,000 cells per well. Across three independent experiments, delta priming remained strongly correlated with the 2,000-cell reference at 500 cells per well (mean Pearson r = 0.97), with lower correlations at 100 cells per well (mean r = 0.90) and 50 cells per well (mean r = 0.76) (Fig. 2E).

Second, we evaluated whether lower-input RUDBP preserved the ability to distinguish drugs classified as active at 2,000 cells per well. Drugs were classified as active if their mean delta priming exceeded the DMSO mean by more than one standard deviation. Specifically, AZD5991, BTX-A51, and trabectedin were classified as active at 2000 cells per well, whereas venetoclax and A1331852 were not (Supplementary Fig. 3A). Receiver operating characteristic (ROC) analysis showed strong separation of active and inactive treatments at 500 and 100 cells per well (AUC = 1.0 for both), with weaker performance at 50 cells per well (AUC = 0.93; Supplementary Fig. 3B– D). Together, these analyses indicate that RUDBP can distinguish active from inactive drugs with as few as 100 plated cells per well in this cell-line system, corresponding to 200 cells per treatment with two technical replicates. However, 500 cells per well, or 1,000 cells per treatment, provides a more conservative lower-input benchmark for reliable RUDBP measurement.

### RUDBP predicts in vivo drug response from core biopsy material in a mouse model of breast cancer

Having established that RUDBP could measure drug-induced apoptotic priming with low cellular inputs using cancer cell lines, we next asked whether RUDBP could predict in vivo drug responses starting from tumor material at the scale of core needle biopsies. To evaluate this, we used tumors from the MMTV-PyMT genetically engineered mouse model of breast cancer and simulated diagnostic sampling by collecting ex vivo core needle biopsies from resected tumors (Fig. 3A,B). We pooled two 18-gauge ex vivo cores, dissociated the tumor material, and treated the resulting cells ex vivo with dasatinib, AZD2014, 17-DMAG, navitoclax, lapatinib, sunitinib, or vehicle control for 24 hours, followed by RUDBP.

**Fig 3.**
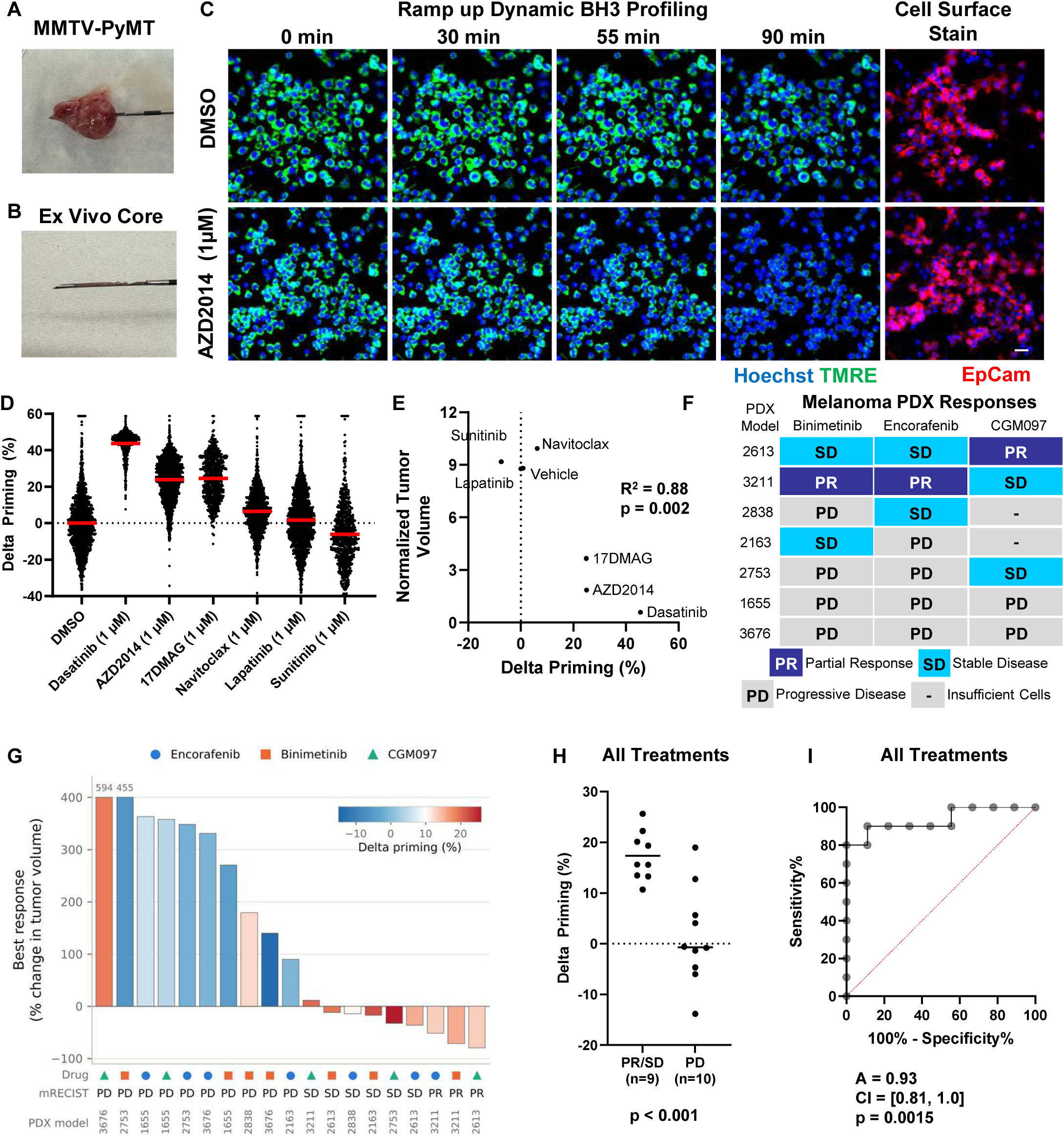
RUDBP predicts in vivo drug response in preclinical solid tumor models. (A) Representative image of a resected MMTV-PyMT tumor with an 18-gauge core needle biopsy instrument. (B) Representative ex vivo core needle biopsy collected from an MMTV-PyMT tumor. (C) Representative RUDBP images showing TMRE loss in dissociated cells from two pooled MMTV-PyMT tumor core biopsies after 24-hour pretreatment with DMSO or AZD2014. TMRE is shown in green and Hoechst 33342 in blue. The right panel shows post-assay staining for mouse EpCAM (red) and Hoechst 33342 (blue). Scale bar, 10 μm. (D) Delta priming quantification in mouse EpCAM-positive tumor cells. Each dot represents a single cell, and red lines indicate the mean delta priming value for each treatment condition. Data are pooled across two technical replicate wells from one representative experiment. Experiments were performed independently three times. (E) Correlation between ex vivo RUDBP delta priming and previously measured in vivo drug response for the same therapies in the MMTV-PyMT model. Each point represents one treatment, including vehicle control. In vivo response is shown as tumor volume normalized to tumor volume at the start of treatment; a value of 1 indicates no change in tumor volume, and values below 1 indicate tumor shrinkage. The coefficient of determination (R²) and two-tailed p value from Pearson correlation analysis are shown. (F) Melanoma patient-derived xenograft (PDX) models and their previously measured in vivo responses to binimetinib, encorafenib, or CGM097. Responses are classified using modified RECIST criteria as PR, partial response; SD, stable disease; or PD, progressive disease. A dash indicates a model–drug pair for which insufficient cells were available for RUDBP analysis. (G) Relationship between best in vivo tumor-volume response and RUDBP delta priming across 19 PDX model–drug pairs. PDX model, drug treatment, and modified RECIST response classification are indicated along the x-axis. The y-axis shows the best percentage change in tumor volume relative to baseline. Delta priming is color-coded, with red indicating higher priming and blue indicating lower priming. (H) Comparison of RUDBP delta priming in PDX model–drug pairs classified in vivo as partial response (PR) or stable disease (SD) versus progressive disease (PD). Each dot represents one PDX model–drug pair. One independent ex vivo experiment was performed per PDX model–drug pair. The p value was calculated using a two-tailed unpaired Student’s t test. Horizontal lines indicate the mean delta priming for each response group. (I) Receiver operating characteristic analysis evaluating the ability of RUDBP delta priming to distinguish PDX model–drug pairs classified as partial response or stable disease from those classified as progressive disease. Area under the curve (AUC), 95% confidence interval, and p value are shown.

Because these samples contained mixed cell populations, we fixed cells after RUDBP and stained for mouse EpCAM to identify epithelial tumor cells (Fig. 3C, Movie S3). Image registration linked post-assay immunofluorescence staining with live-cell TMRE measurements, as previously described^18^, enabling quantification of apoptotic priming specifically in EpCAM-positive cells. In this tumor-cell population, 24-hour ex vivo treatment with AZD2014 accelerated TMRE loss relative to vehicle-treated cells, consistent with increased apoptotic priming (Fig. 3C). We then quantified delta priming at the time point of maximum treatment dispersion and found that dasatinib, AZD2014, and 17-DMAG increased tumor-cell delta priming relative to vehicle control (Fig. 3D) consistent with earlier reports using conventional fixed-cell DBP in the MMTV-PyMT model^12^.

To determine whether RUDBP measurements corresponded with in vivo drug activity, we compared ex vivo delta priming values with previously reported in vivo drug responses for the same agents^12^. RUDBP delta priming was strongly correlated with in vivo tumor volume normalized to the start of treatment across treatments, including vehicle control (Pearson r = −0.94, R² = 0.88, p = 0.002; Fig. 3E). These findings demonstrate that RUDBP measurements from pooled core biopsy material are strongly associated with in vivo drug response in a preclinical mouse model of breast cancer.

### RUDBP predicts drug response in melanoma patient-derived xenograft models

We next asked whether RUDBP measurements corresponded to known in vivo therapeutic responses in patient-derived xenograft (PDX) models. We analyzed cryopreserved melanoma PDX samples and measured delta priming after ex vivo treatment with binimetinib, a MEK inhibitor; encorafenib, a BRAF inhibitor; or CGM097, an MDM2 inhibitor. In vivo responses to these agents had previously been characterized in mice bearing the corresponding PDX tumors using modified RECIST criteria and tumor-volume measurements (Fig. 3F)^19^. In total, 19 PDX model–drug pairs across seven PDX models were tested ex vivo using RUDBP, including seven pairs each for binimetinib and encorafenib and five pairs for CGM097. RUDBP identified drug-induced apoptotic priming across PDX models and drug treatments (Supplementary Fig. 4A).

To visualize the relationship between drug-induced priming and in vivo response, we ranked all 19 PDX model–drug pairs by their best tumor-volume response (percentage change from baseline) and colored each by its delta priming (Fig. 3G). PDX model–drug pairs with low delta priming tended to exhibit progressive disease, whereas those with higher delta priming generally exhibited disease control. Notable exceptions included NIBR-3676 treated with CGM097, and NIBR-2838 treated with binimetinib, both of which were classified as progressive disease despite relatively high delta priming (Fig. 3G).

We next compared delta priming with previously reported in vivo response classifications^19^. Across all three therapies, delta priming was higher in PDX model–drug pairs classified as partial response or stable disease than in those classified as progressive disease (two-tailed unpaired *t* test, p < 0.001; Fig. 3H). Receiver operating characteristic (ROC) analysis showed that RUDBP distinguished partial response or stable disease from progressive disease across PDX model–drug pairs (AUC = 0.93, p = 0.0015; Fig. 3I).

When analyzed by individual therapy, the association between delta priming and in vivo response was more apparent for the MAPK pathway inhibitors binimetinib and encorafenib than for the MDM2 inhibitor CGM097 (Supplementary Fig. 4B–D). RUDBP distinguished partial response from progressive disease (AUC = 0.90), but showed weaker discrimination when partial response was compared with stable disease and progressive disease combined (AUC = 0.65; Supplementary Fig. 5). Together, this data indicates an association between ex vivo RUDBP measurements and in vivo disease control in melanoma PDX models, while highlighting the need for broader studies to determine the therapeutic contexts in which RUDBP predicts drug response.

### RUDBP identifies drug vulnerabilities from human tumor core biopsies

We next asked whether RUDBP could be performed directly on human tumor core biopsy-scale material. To model diagnostic core biopsy testing in freshly resected human tumors, we obtained ovarian tumor specimens and collected ex vivo core needle biopsies from each specimen (Fig. 4A,B). Across three ovarian tumor specimens, six 18-gauge cores (two per specimen) yielded a mean of 20,533 total cells per core, including both tumor and non-tumor cells (Fig. 4C). The two cores from each specimen were pooled for drug testing. Dissociated cells were plated, treated with drugs for 24 hours, and analyzed by RUDBP using a PUMA BH3 peptide ramp schedule outlined in Supplementary Fig. 6A.

**Fig 4.**
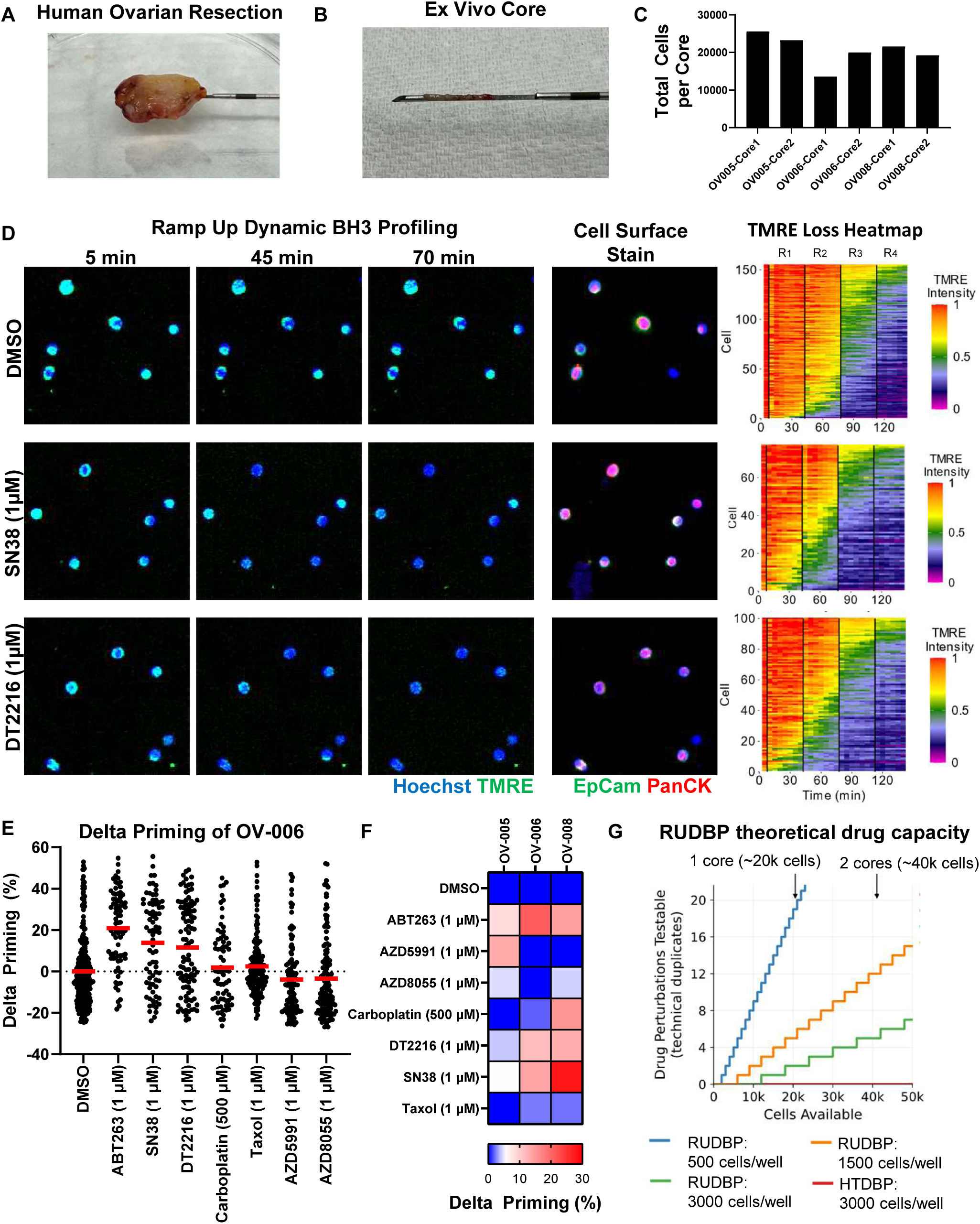
RUDBP identifies candidate drug vulnerabilities from human ovarian tumor core biopsies. (A) Representative image of a resected human ovarian tumor specimen with an 18-gauge core needle biopsy instrument. (B) Representative ex vivo core needle biopsy collected from a human ovarian tumor specimen. (C) Total cell yield from dissociated human ovarian tumor ex vivo core biopsies. Each bar represents one 18G core biopsy. Six cores were collected from three independent ovarian tumor specimens, with two cores per specimen. Cell yields include both tumor and non-tumor cells (D) Representative RUDBP images showing TMRE loss in dissociated cells from two ex vivo human ovarian tumor core biopsies after 24-hour pretreatment with vehicle, SN-38 (1 μM), or DT2216 (1 μM). TMRE is shown in green and Hoechst 33342 in blue. The right panel shows post-assay staining for human EpCAM (green), pan-cytokeratin (red), and Hoechst 33342 to identify epithelial tumor cells. Scale bar, 10 μm. Each heatmap row represents an individual cell and the colors indicate normalized TMRE fluorescence over time. (E) Delta priming quantification in EpCAM-positive, pan-cytokeratin–positive tumor cells from sample OV-006, shown in (D). Each dot represents a single cell, and red lines indicate the mean delta priming value for each treatment condition. Data are pooled across two technical replicate wells per drug treatment and five DMSO control wells from one tumor sample. (F) Heatmap of delta priming in epithelial tumor cells across three independent human ovarian tumor samples, showing shared and sample-specific patterns of drug-induced apoptotic priming. Columns represent ovarian tumor samples, rows represent drug treatments, and color indicates mean delta priming. One independent biological sample was analyzed per patient. (G) Theoretical relationship between the total number of cells available for testing and the maximum number of drug perturbations that can be evaluated. Lines indicate theoretical relationship for RUDBP at different cell plating densities of 500 cells/well (blue), 1500 cells/well (orange) and 3000 cells/well (green), or HTDBP at 3000 cells/well (red). Arrows indicate average theoretical number of cells from a single ovarian core (mean of the ovarian ex vivo cores = 20,533 cells/core) or a pool of 2 average ovarian cores.

Because primary tumor samples contain mixed cell populations, we fixed cells after RUDBP and stained for human EpCAM and pan-cytokeratin to identify epithelial tumor cells (Fig. 4D, Supplementary Fig. 6B,C, Movie S4). Post-assay immunofluorescence images were registered to live-cell RUDBP images, allowing delta priming to be quantified specifically in EpCAM-positive, pan-cytokeratin–positive tumor cells. In one ovarian tumor sample, treatment with SN-38, the active metabolite of irinotecan, or the BCL-XL degrader DT2216 accelerated TMRE loss relative to vehicle-treated cells, indicating increased apoptotic priming (Fig. 4D,E).

We then quantified delta priming across all three ovarian tumor samples (Fig. 4F and Supplementary Fig. 6D,E). RUDBP detected drug-induced apoptotic priming in primary tumor cells, with both shared and sample-specific priming patterns. For example, ABT-263 primed tumor cells in several samples, whereas SN-38 and carboplatin induced priming in specific samples (Fig. 4F). These data show that RUDBP can identify candidate therapeutic vulnerabilities directly from human tumor core biopsy material while restricting analysis to tumor cells within heterogeneous primary samples.

### Modeling the drug-testing capacity of RUDBP from limited tumor samples

To estimate how reduced cell requirements could expand functional drug-testing capacity from core biopsies, we modeled the number of drug perturbations that could be evaluated using HTDBP or RUDBP across a range of total cell inputs and at the plating densities used in this study (Fig. 4G, Supplementary Fig. 7). The model indicated greater drug-testing capacity for RUDBP compared to HTDBP, particularly at low cell inputs. Notably, the six ovarian tumor cores yielded a mean of 20,533 total cells per core, and two cores were pooled for each tumor experiment. At these cell inputs, the model predicted that RUDBP could accommodate multiple drug perturbations, whereas HTDBP would not have sufficient material for the initial peptide titration. This model illustrates the potential of RUDBP to expand functional drug testing from core needle biopsies.

## DISCUSSION

Functional precision medicine has demonstrated promise in settings where sufficient viable tumor cells are available, including hematologic malignancies, large tumor resections, and preclinical models. However, limited cell recovery from minimally invasive biopsies remains a practical barrier to using functional drug testing for patients with solid tumors^15,16^. RUDBP addresses this barrier by exposing the same live cells to increasing concentrations of BH3 peptides while monitoring mitochondrial depolarization over time (Fig. 1). By testing each cell at multiple peptide concentrations, RUDBP obtains more information from the same cells, eliminates the need for a separate peptide-titration experiment, and lowers the number of cells needed for testing. In this study, RUDBP reliably measured drug-induced apoptotic priming using 500 plated cancer cells per technical replicate (1,000 cells per drug condition) in cell-line experiments following 24 hours of ex vivo drug exposure (Fig. 2). RUDBP measurements were also associated with known in vivo therapeutic responses in preclinical solid tumor models (Fig. 3) and identified candidate therapeutic vulnerabilities in human ovarian tumor cores (Fig. 4).

By combining live-cell measurement of drug-induced apoptotic priming (RUDBP) with post-assay immunofluorescence, can link functional drug response to cell identity at single-cell resolution. In mouse and human tumor specimens, image registration enabled RUDBP to quantify apoptotic priming specifically in epithelial tumor cells (Fig. 3, 4), rather than combining tumor and non-tumor cell responses in bulk measurements. RUDBP also measured heterogeneity in drug-induced priming within epithelial tumor-cell populations (Fig. 4E). This creates an opportunity to study why some tumor cells become primed while others remain unprimed after drug treatment. Defining molecular features of these subpopulations may help identify resistant cell states and help inform rational drug-combination design ^18,20,21^.

The low cell-input requirements of RUDBP could make functional precision medicine feasible for more patients with solid tumors. Core needle biopsies are routinely collected in solid tumor care and provide a minimally invasive way to obtain tumor material, including from patients for whom surgical resection is not feasible^22^. Our demonstration of drug-induced apoptotic priming in cells obtained from ex vivo ovarian tumor core biopsies establishes the technical feasibility of RUDBP using biopsy-scale material (Fig. 4). Furthermore, RUDBP does not require growing tumor cells in the laboratory before testing, potentially reducing delays and cost, while avoiding changes in tumor-cell populations that can occur during prolonged culture.

The association between RUDBP measurements and in vivo therapeutic responses in preclinical models supports further evaluation of RUDBP as a functional biomarker for patients with solid tumors (Fig. 3), although important questions remain. A single core needle biopsy may not fully capture regional tumor heterogeneity relevant to functional drug response^23,24^. Moreover, RUDBP measurements in melanoma PDX models corresponded more closely with responses to binimetinib and encorafenib than to CGM097 (Fig. 3), highlighting the need to define the treatment classes and biological contexts in which RUDBP predicts in vivo activity. Prospective studies will be necessary to determine whether RUDBP measurements from pretreatment biopsies predict subsequent clinical response. If validated, RUDBP could help oncologists identify promising treatments using cells obtained from routine diagnostic biopsies - bringing functional precision medicine within reach of more patients with advanced solid tumors, including those with few remaining treatment options.

## MATERIALS AND METHODS

### Ramp-up dynamic BH3 profiling

For cell-line experiments, cells were seeded in 384-well plates (Corning 3764BC) at the indicated densities and allowed to attach for 16 to 24 hours at 37°C. HT-29 cells were plated at 2000 cells per well for assay-development experiments, and LPS141 cells were plated at 2000, 500, 100, or 50 cells per well for cell-input titration experiments. Cells were treated with drugs or vehicle control for 24 hours before RUDBP analysis. Drugs were dispensed using a D300e digital dispenser (Tecan/HP).

For primary tumor and PDX experiments, dissociated tumor cells were plated in 384-well plates (Corning 3764BC) at the indicated cell densities. For human ovarian tumor and melanoma PDX experiments, wells were coated with Cell-Tak (Corning, 354240) diluted to 4.76 µg/mL in water, followed by addition of bicarbonate buffer and incubation for 20 minutes. Cells were plated in serum-free medium and allowed to adhere for 20 minutes before addition of culture medium containing FBS and penicillin/streptomycin. Drugs or vehicle control were then added using the HP D300e digital dispenser. For MMTV-PyMT tumor experiments, dissociated cells were plated in 384-well plates without additional coating. All tumor-derived samples were treated ex vivo with drugs or vehicle control for 24 hours before RUDBP analysis.

Before peptide ramping, culture medium was removed and replaced with BH3 profiling buffer, pH 7.4, containing 135 mM trehalose, 10 mM HEPES, 50 mM KCl, 0.005 mM EGTA, 0.02 mM EDTA, 0.1% protease-free bovine serum albumin, 5 mM succinate, oligomycin at 20 µg/mL, TMRE at 25 nM, and Hoechst 33342 at 2.5 µg/mL. Plasma membranes were permeabilized with digitonin at a final concentration of 0.002% to allow synthetic BH3-domain peptides to access mitochondria. For all samples, Hoechst 33342 and TMRE fluorescence were imaged for 33 minutes before BH3 peptide addition. The initial 18 minutes allowed for cell permeabilization and dye equilibration and were excluded from downstream analysis. The subsequent 15 minutes were used to establish baseline fluorescence for analysis.

For cell-line experiments, BIM BH3 peptide was added stepwise to achieve final concentrations of 0.1, 1, 10, and 50 μM. After each peptide addition, cells were imaged every 3 minutes for 33 minutes, corresponding to 11 time frames per peptide-ramp interval. MMTV-PyMT tumor experiments used the same BIM BH3 peptide concentrations, but cells were imaged every 5 minutes for 7 frames after each peptide addition. Melanoma PDX experiments used the same BIM BH3 peptide concentrations and imaging schedule as the cell-line experiments. For human ovarian tumor experiments, RUDBP was performed using a PUMA BH3 peptide-ramp schedule, with stepwise PUMA BH3 peptide addition to final concentrations of 1, 5, 10, and 50 μM, as shown in Supplementary Fig. 6A. During the PUMA BH3 peptide ramp, images were acquired every 5 minutes for 7 frames after each peptide addition. TMRE fluorescence was used to monitor loss of mitochondrial membrane potential as a surrogate marker of mitochondrial outer membrane permeabilization.

Live-cell imaging was performed on an ImageXpress4 high-content widefield microscope using a 10× objective. Images were acquired in Hoechst 33342 and TMRE channels from a single field per well at room temperature and ambient air. For tumor-derived samples requiring tumor-cell identification, cells were fixed immediately after completion of RUDBP and processed for post-assay immunofluorescence staining as described below.

### Image analysis and delta priming calculation

RUDBP images were analyzed using CellProfiler and custom scripts in Python and R. For each well, nuclei were identified from Hoechst 33342 images and used to define individual cell objects. TMRE fluorescence intensity was measured for each cell object at each imaging time point. Single cells were tracked across the peptide-ramp time course using custom scripts that linked cell objects between sequential frames based on nuclear position. Cells that could not be tracked across the required imaging interval or that failed quality-control filters were excluded from downstream analysis. Quality-control exclusions included cells with low initial TMRE fluorescence or insufficient Hoechst 33342 fluorescence for reliable cell identification and tracking.

TMRE fluorescence was normalized independently for each cell at each time point by dividing the measured intensity by the maximum intensity observed for that cell up to and including the current time point. This running-maximum normalization was used to accommodate occasional increases in TMRE fluorescence following BH3 peptide addition and maintain normalized fluorescence values between 0 and 1.

For each treatment condition, normalized single-cell TMRE intensity values were summarized over time to generate population-level TMRE traces and single-cell heatmaps. Heatmaps were generated by plotting individual cells on the y-axis, imaging time on the x-axis, and TMRE fluorescence intensity as a color scale. For representative single-cell trace plots, 10 cells were randomly selected from the indicated treatment condition.

To select an analysis time point without manual inspection, we used an automated maximum treatment dispersion calculation. At each imaging time point, the mean normalized TMRE intensity was calculated for each treatment condition. For each drug treatment, the absolute difference between its mean TMRE intensity and the mean TMRE intensity of DMSO-treated controls was calculated. These absolute differences were summed across all drug treatments, and the time point with the greatest sum was defined as the time of maximum treatment dispersion and selected for delta priming analysis (Supplementary Fig. 2).

At the selected time point, the mean normalized TMRE intensity of DMSO-treated control cells was calculated. Delta priming was then calculated for each individual cell as the difference between the DMSO mean normalized TMRE intensity and that cell’s TMRE intensity, multiplied by 100 to express the fractional difference as a percentage:

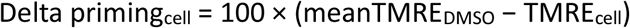

This calculation was applied to all single cells, including DMSO-treated controls, to generate single-cell delta priming values. For each perturbation, condition-level delta priming was calculated as the mean of the single-cell delta priming values pooled across replicate wells unless otherwise indicated.

For MMTV-PyMT and human ovarian tumor samples, RUDBP live-cell images were registered to post-assay immunofluorescence images. Tumor cells were identified using markers, including mouse EpCAM for MMTV-PyMT samples and human EpCAM with pan-cytokeratin for ovarian tumor samples. Delta priming analyses for these experiments were restricted to marker-positive epithelial tumor cells. For melanoma PDX samples, post-assay immunofluorescence was not performed, and delta priming was calculated from the bulk PDX-derived cell population.

### Cell culture

HT-29 colorectal cancer cells were maintained in DMEM (Gibco, 11965092) supplemented with 10% FBS (Gibco, 10082147) and penicillin/streptomycin (Gibco, 15140122). LPS141 liposarcoma cells were maintained in DMEM/F-12 (Gibco, 11320082) supplemented with 10% FBS and penicillin/streptomycin. Both cell lines were cultured at 37°C in 5% CO₂.

### MMTV-PyMT mouse tumor samples

Tumors were obtained from MMTV-PyMT genetically engineered mice under protocols approved by the DFCI IACUC (18-005). After mouse euthanasia, tumors were surgically excised and transferred to PBS at room temperature for immediate processing. To model limited diagnostic sampling, ex vivo core needle biopsies were collected from freshly resected MMTV-PyMT tumors using an 18G Bard Mission core needle biopsy instrument (1816MS). For RUDBP experiments, material from two cores was pooled, dissociated using the Mouse Tumor Dissociation Kit (Miltenyi Biotec, 130-096-730), and processed to generate a single-cell suspension. Dissociated cells were plated in 384-well plates without additional coating, treated ex vivo with drugs or vehicle control for 24 hours, and analyzed by RUDBP. Cells were plated at a density of 3,000 cells per well, with two technical replicate wells per treatment (6,000 total plated cells per treatment). After completion of RUDBP, cells were fixed and stained with an anti-mouse EpCAM antibody (BioLegend, 118210) to identify epithelial tumor cells for tumor-cell-specific delta priming analysis.

Previously measured in vivo responses to the same therapies were used for comparison with ex vivo RUDBP measurements. In vivo response was quantified as tumor volume normalized to tumor volume at the start of treatment. A normalized tumor volume of 1 indicated no change in tumor volume, whereas values less than 1 indicated tumor shrinkage.

### Melanoma patient-derived xenograft samples

Melanoma patient-derived xenograft (PDX) seed samples were obtained from Novartis as described in (19). Cryopreserved PDX seed samples were thawed and resuspended in Advanced DMEM/F-12 (Gibco, 12634010) supplemented with 10% FBS, N2 supplement (Gibco, 17502048), and B27 supplement (Gibco, 17504044). Cells were dissociated using the Human Tumor Dissociation Kit (Miltenyi Biotec, 130-095-929). Viable cells were counted using trypan blue and plated in Cell-Tak–coated 384-well plates. Cells were plated at a density of 3,000 cells per well, with two technical replicate wells per drug treatment (6,000 total plated cells per treatment).

Cells were allowed to adhere in serum-free medium for 20 minutes before addition of culture medium containing FBS and penicillin/streptomycin. PDX-derived cells were treated ex vivo with binimetinib, encorafenib, or CGM097 (1 μM each), or vehicle control for 24 hours before RUDBP analysis. RUDBP was performed using the BIM BH3 peptide-ramp schedule described above for cell-line experiments. Post-assay immunofluorescence staining was not performed. RUDBP delta priming was calculated from analyzable PDX-derived cells as described above. One independent ex vivo experiment was performed for each PDX model–drug pair. Previously determined in vivo drug response classifications for the corresponding PDX model–drug pairs were used for comparison with ex vivo RUDBP measurements. Responses were classified as partial response, stable disease, or progressive disease using modified RECIST criteria, as described in ^19^.

### Human ovarian tumor specimens and ex vivo core biopsy collection

Fresh human ovarian tumor specimens were obtained from patients undergoing surgical resection at DFCI under IRB protocol 02-051. Written informed consent was obtained from all participants. Resected tumor specimens were transferred to the laboratory in RPMI 1640 with HEPES (Gibco, 22400089) at 4°C and processed within 24 hours of surgical removal.

To model diagnostic core biopsy testing, ex vivo core needle biopsies were collected from freshly resected ovarian tumor specimens using an 18G Bard Mission core needle biopsy instrument (1816MS). Each core was dissociated to generate a single-cell suspension. Dissociation was performed using the Human Tumor Dissociation Kit (Miltenyi Biotec, 130-095-929). Total cell yield was measured using trypan blue. Dissociated ovarian tumor cells were plated in Cell-Tak–coated 384-well plates in serum-free medium and allowed to adhere for 20 minutes before addition of culture medium containing FBS and penicillin/streptomycin. Cells were plated at a density of 1,500 cells per well. Four DMSO control wells were used for OV005 and OV008 (6,000 total plated cells), and five for OV006 (7,500 total plated cells). Each drug treatment was tested in two technical replicate wells (3,000 total plated cells per drug condition). Cells were treated ex vivo with drugs or vehicle control for 24 hours before RUDBP analysis. After completion of RUDBP, cells were fixed and stained with anti-human EpCAM antibody (BioLegend, 324212) and anti-pan-cytokeratin antibody (BioLegend, 628602) to identify epithelial tumor cells. Delta priming analyses were restricted to EpCAM-positive, pan-cytokeratin–positive tumor cells.

### Statistics

Statistical analyses were performed in GraphPad Prism. Pearson correlation analysis was used to compare delta priming measurements across cell-input conditions and to compare ex vivo RUDBP delta priming with in vivo drug response in the MMTV-PyMT model. For the MMTV-PyMT analysis, in vivo response was measured as tumor volume normalized to the start of treatment, and the coefficient of determination (R²) and two-tailed Pearson correlation p value were reported.

For the LPS141 low-input experiments, drugs were classified as active if their mean delta priming at 2,000 cells per well exceeded the DMSO mean by more than one standard deviation. Receiver operating characteristic (ROC) analysis was used to determine whether lower-input RUDBP measurements distinguished active from inactive drugs. Each ROC analysis included 15 drug–experiment observations, representing five drugs evaluated across three independent experiments.

For melanoma PDX analyses, RUDBP delta priming values were compared between PDX model– drug pairs classified as partial response or stable disease and those classified as progressive disease using a two-tailed unpaired Student’s t test. Each PDX model–drug pair contributed one mean delta priming measurement from a single independent ex vivo experiment. ROC analysis was performed in GraphPad Prism to evaluate the ability of RUDBP delta priming to distinguish PDX model–drug pairs classified as partial response or stable disease from those classified as progressive disease. Additional exploratory ROC analyses evaluated the subset of PDX model– drug pairs treated with binimetinib or encorafenib and alternative response-category groupings. AUC, confidence intervals, and p values were calculated in GraphPad Prism.

Single-cell delta priming distributions, including those from primary ovarian tumor samples, were analyzed descriptively. Individual cells were not treated as independent biological replicates for inferential statistical testing.

## Supporting information

ZIP of RUDBP pipeline

## Acknowledgments

We thank Novartis for providing the melanoma PDX models, Maria Davern for helpful discussions, and Peter Sorger and the Laboratory of Systems Pharmacology for their support.

## Author contributions

P.B. designed the study. P.B. and A.L. supervised the study. G.A., S.S., M.Y., E.L., A.M., and P.B. performed experiments. E.S. contributed to the design of the ovarian tumor experiments and provided human ovarian tumor specimens. P.B. developed the custom RUDBP analysis pipeline. P.B., G.A., and S.S. performed data analysis. P.B. wrote the original draft of the manuscript. All authors reviewed and edited the manuscript.

## Use of artificial intelligence

ChatGPT (OpenAI) and Claude (Anthropic) was used to assist with language editing, developing concepts for schematic illustrations, and refinement of custom analysis code. The authors reviewed and approved all manuscript text and created the final illustrations. The RUDBP analysis pipeline was developed by P.B., who reviewed and validated all AI-assisted code modifications and verified the analytical results.

## Data, code, and materials availability

The data supporting the findings of this study are presented in the main text and Supplementary Materials. The custom analysis code used for RUDBP image processing, single-cell tracking, and delta priming quantification is provided as a supplementary ZIP file. All data and code required to interpret the paper are present in the paper and Supplementary Materials.

