## Supplemental Figures for "Ramp-up dynamic BH3 profiling expands rapid functional drug testing to solid tumor core biopsies"

### SUPPLEMENTARY MATERIALS

#### Figures:

**Fig. S1.** Workflow comparison between dynamic BH3 profiling protocols

**Fig. S2.** Identification of the time of maximum treatment dispersion for the delta priming analysis for HT-29 cells.

**Fig. S3.** Low-input RUDBP preserves drug-response classification in LPS141 cells.

**Fig. S4.** Drug-specific RUDBP analysis in melanoma PDX models.

**Fig. S5.** RUDBP delta priming grouped by different response categories for melanoma PDX models.

**Fig. S6.** RUDBP analysis of additional human ovarian tumor core biopsy samples.

**Fig. S7.** Theoretical drug-testing capacity of high-throughput dynamic BH3 profiling and ramp-up dynamic BH3 profiling as a function of cell input.

#### Movies:

**Movie S1.** Time-lapse imaging of RUDBP in HT-29 colon cancer cells.

**Movie S2.** Time-lapse imaging of RUDBP in LPS141 liposarcoma cells at different plating densities.

**Movie S3.** Time-lapse imaging of RUDBP in cells freshly isolated from ex vivo core needle biopsies of MMTV-PyMT tumors.

**Movie S4.** Time-lapse imaging of RUDBP in cells freshly isolated from an ex vivo core needle biopsy of a human ovarian tumor.

#### Data:

**Data S1.** RUDBP Analysis Code

### Supplemental Figure 1:

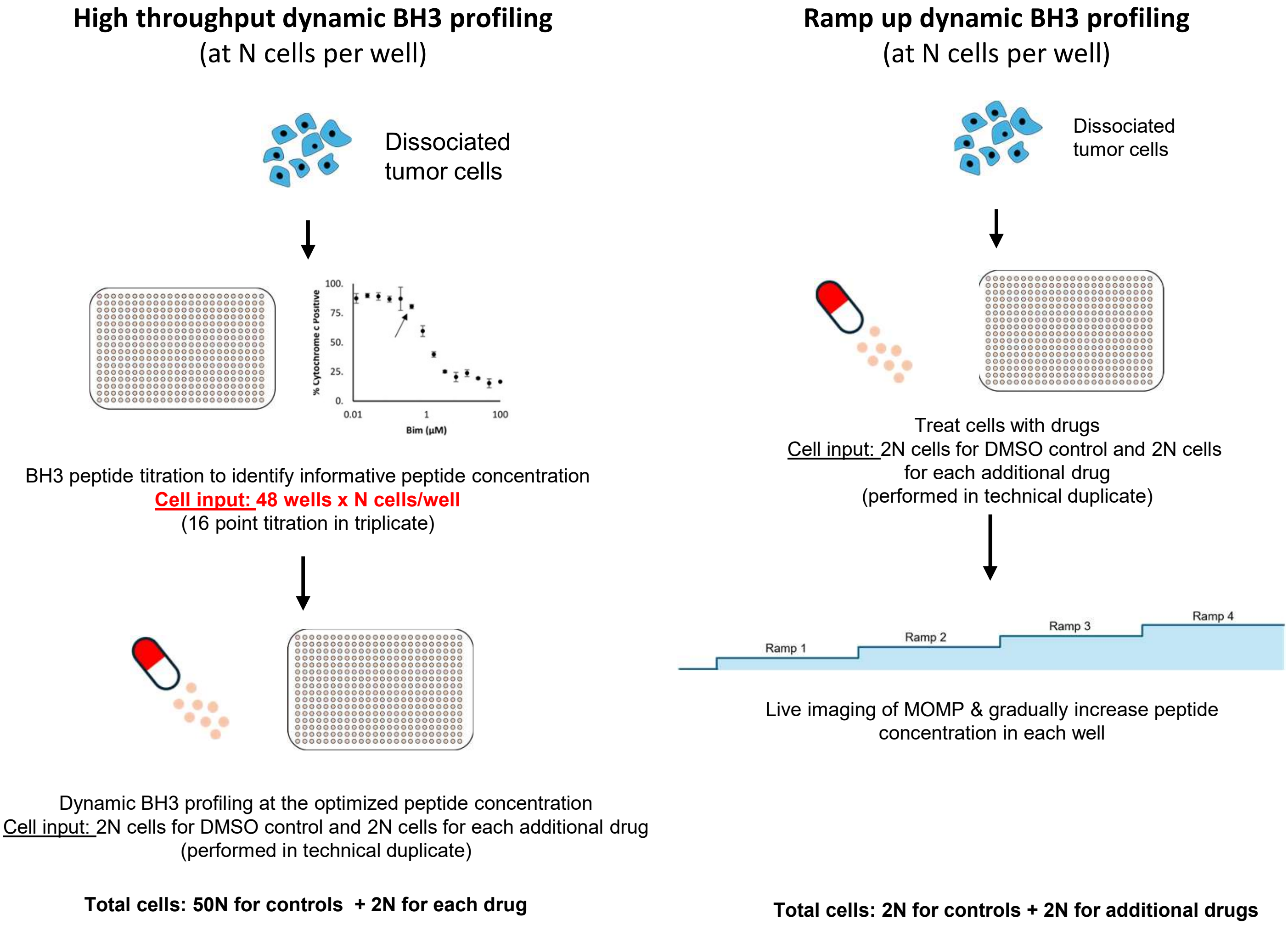

**Fig. S1. Workflow comparison between dynamic BH3 profiling protocols.** (A) High throughput dynamic BH3 profiling (HTDBP) protocol (as described in reference 12). HTDBP measures apoptotic priming by treating cells with drugs and then applying a single peptide concentration to drug treated wells and then fixing cells and measuring cytochrome c response. Because of variation in apoptotic priming across primary tumors, HTDBP requires performing a peptide titration to determine the optimal peptide concentration. Too high of a peptide concentration results in cytochrome c loss even for vehicle treated wells and is not informative. Too low of a peptide concentration results in an assay that may miss drug induced apoptotic priming. Ultimately the cell input for performing this peptide titration may exceed the viable cell yield from small diagnostic biopsies. Notably, in prior versions the selection of the optimal peptide concentration is dependent on the choice of the operator, (B) By contrast, ramp up dynamic BH3 profiling attempts to use real time measurements of MOMP and exposes cells to multiple peptide concentrations. This eliminates the cell input requirements for peptide concentration optimization.

### Supplemental Figure 2:

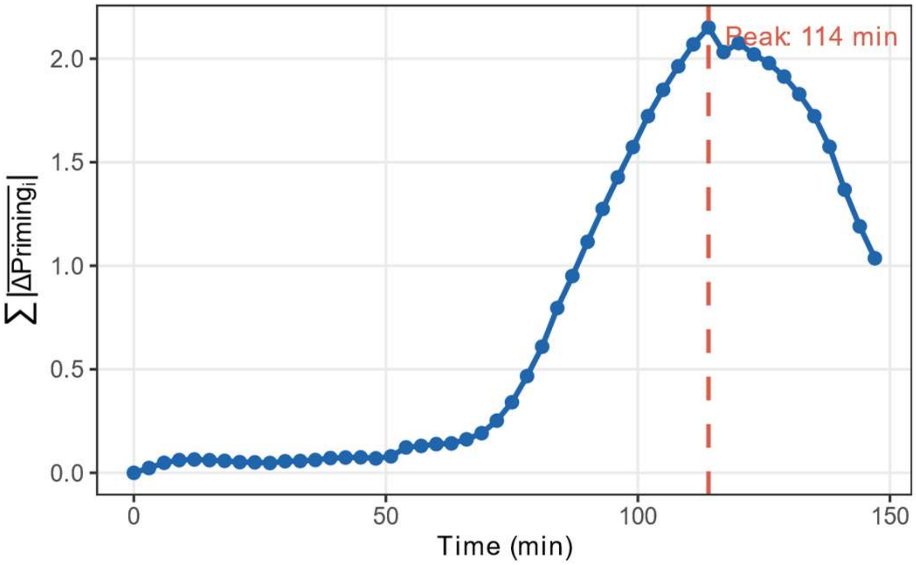

**Fig. S2. Identification of the time of maximum treatment dispersion for the delta priming analysis for HT-29 cells.** For each RUDBP imaging time point, mean delta priming was calculated for each treatment condition, and the absolute values of delta priming were summed to generate a total priming signal. The time of maximum treatment dispersion was defined as the time point with the maximum summed absolute delta priming across treatments. Here, this metric reached a maximum at 114 minutes, which was selected as the peak priming time point for delta priming quantification for this experiment.

### Supplemental Figure 3:

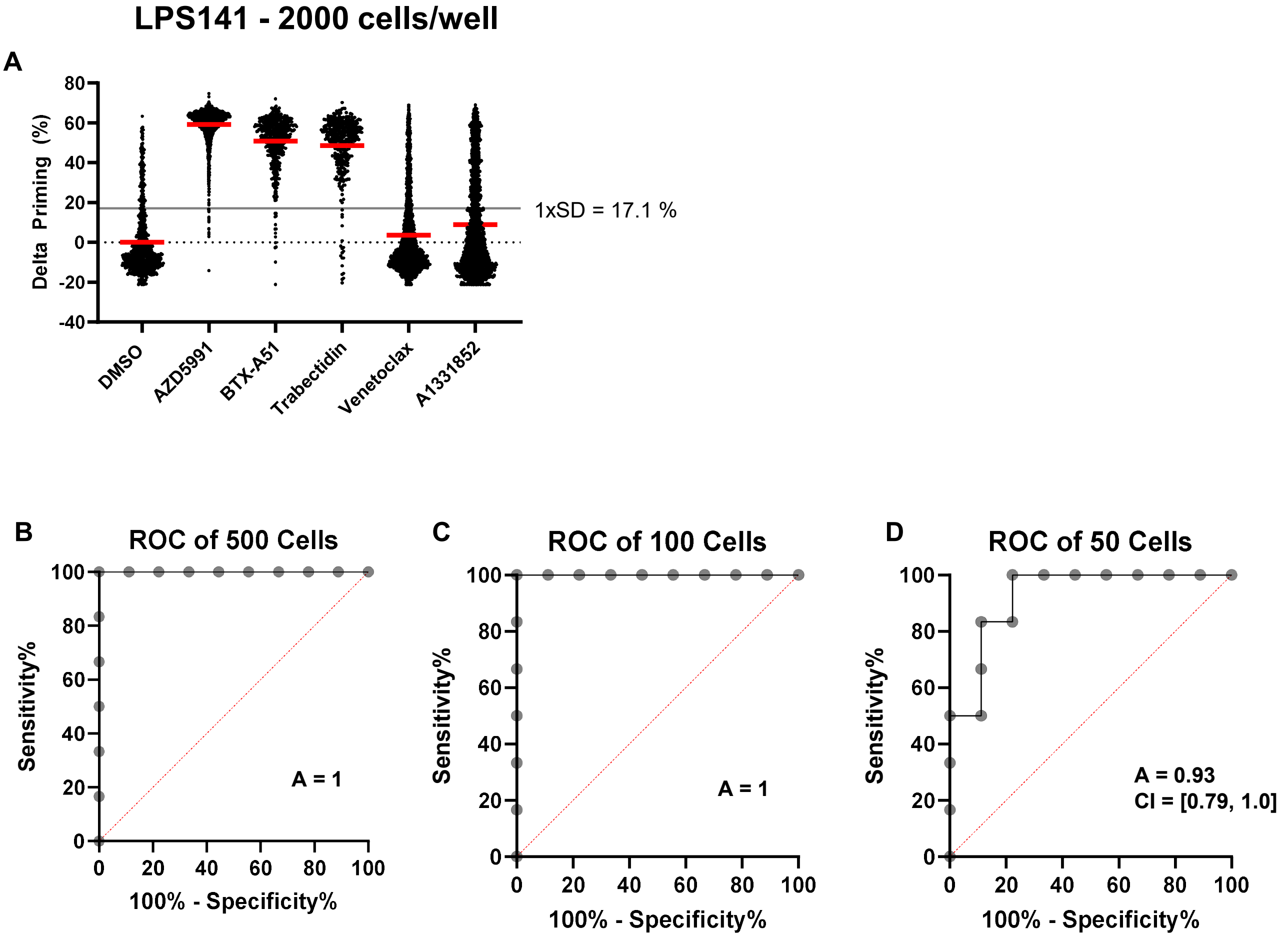

**Fig. S3. Low-input RUDBP preserves drug-response classification in LPS141 cells.**
(A) Delta priming quantification in LPS141 cells plated at 2,000 cells per well from one representative experiment. Each dot represents a single cell, and red lines indicate the mean delta priming value for each treatment condition. The solid gray line indicates one standard deviation above the mean delta priming of DMSO-treated cells.(B–D) Receiver operating characteristic analysis evaluating whether lower-input RUDBP preserved drug-response classifications defined at 2,000 cells per well. Trabectedin, BTX-A51, and AZD5991 were classified as active, whereas venetoclax and A1331852 were classified as inactive. Receiver operating characteristic analyses were performed at 500 cells per well (B), 100 cells per well (C), and 50 cells per well (D). Each analysis included 15 observations representing five drug treatments across three independent experiments. Area under the curve (AUC) is reported with 95% confidence intervals where applicable.

### Supplemental Figure 4:

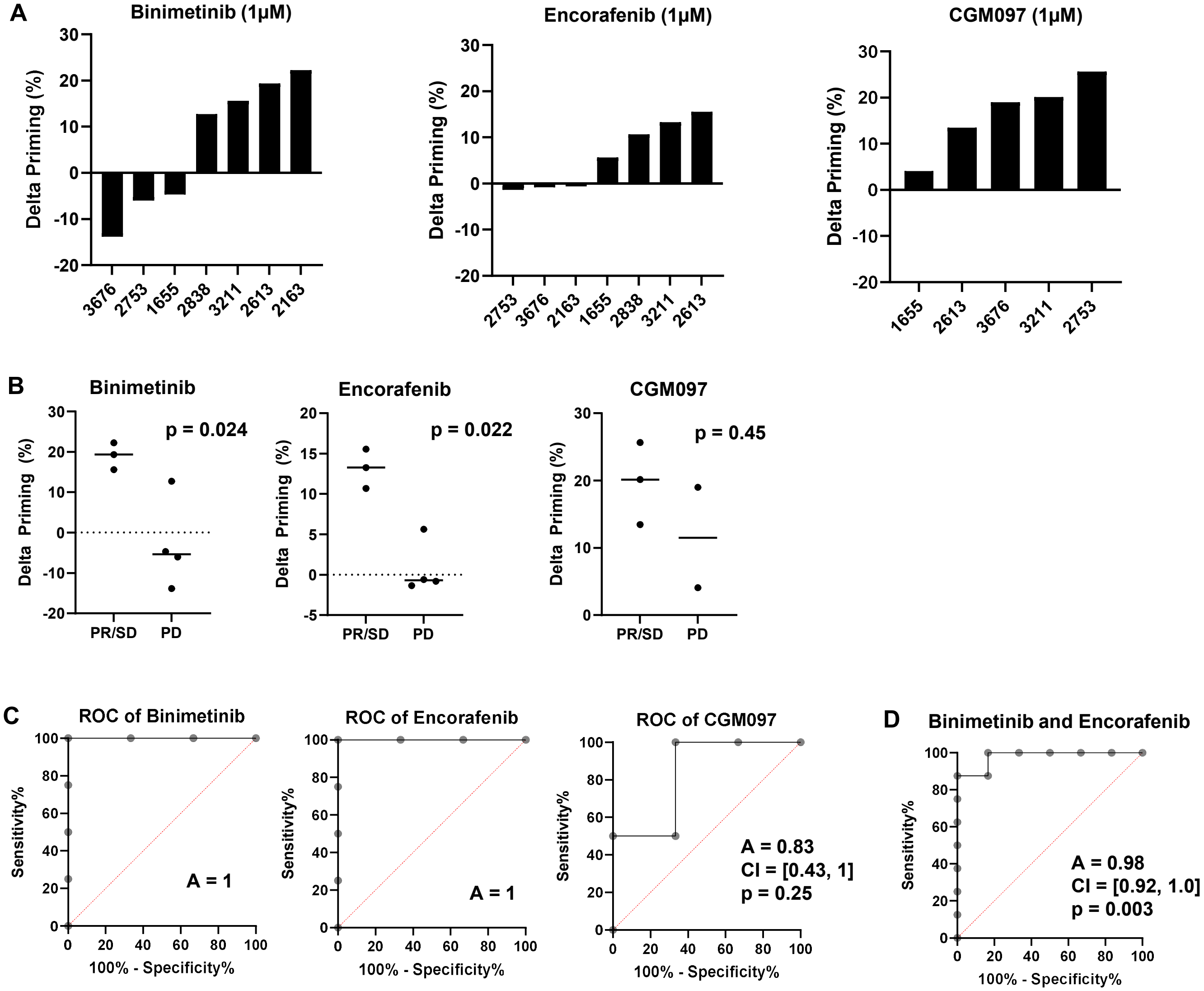

**Fig. S4. Drug-specific RUDBP analysis in melanoma PDX models.** (A) Delta priming quantification after ex vivo treatment with binimetinib (1 μM), encorafenib (1 μM), or CGM097 (1 μM) across melanoma patient-derived xenograft (PDX) models. Each bar represents the mean delta priming across all analyzed cells from one PDX model–drug pair.(B) Delta priming after ex vivo treatment with the indicated drugs (1 μM) in melanoma PDX models, grouped by previously determined in vivo response classification. Disease control includes partial response (PR) and stable disease (SD), progressive disease (PD) indicates lack of disease control. P-values calculated using Welch’s t-test. (C) Drug-specific receiver operating characteristic (ROC) analyses evaluating the ability of RUDBP delta priming to distinguish disease control (PR or SD) from progressive disease (PD) for binimetinib, encorafenib, and CGM097 separately..(D) ROC analysis evaluating the ability of RUDBP delta priming to distinguish disease control (PR or SD) from PD for the MAPK pathway inhibitors binimetinib and encorafenib (1 μM), excluding CGM097.One independent ex vivo experiment was performed per PDX model–drug pair. Area under the curve (AUC) is reported with 95% confidence intervals where applicable.

### Supplemental Figure 5:

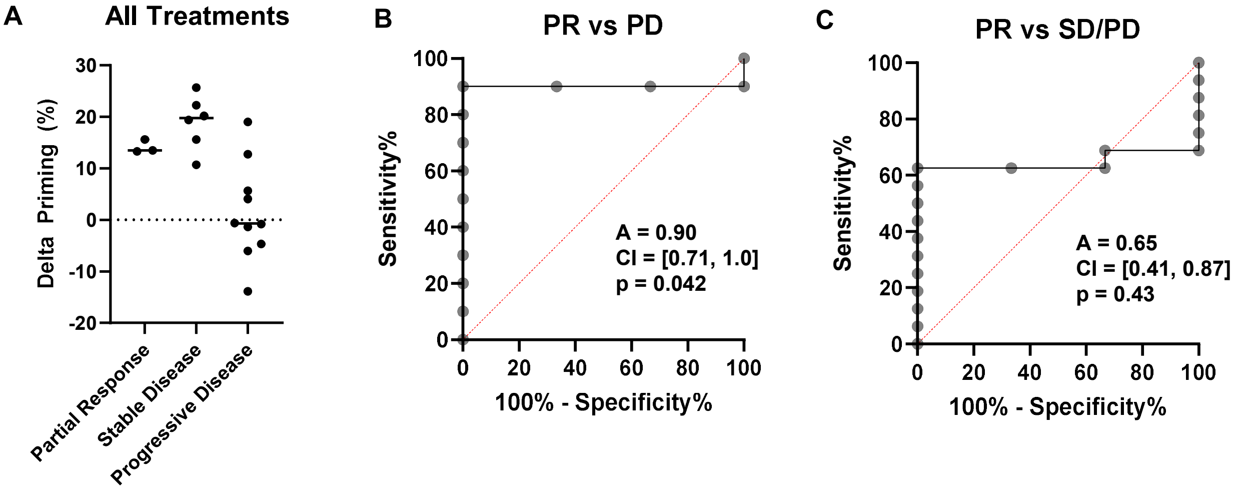

**Fig. S5. RUDBP delta priming grouped by different response categories for melanoma PDX models.** (A) Delta priming by in vivo response category across all therapies in melanoma patient-derived xenograft (PDX) models. PDX model–drug pairs are grouped as partial response (PR), stable disease (SD), or progressive disease (PD). Each dot represents the mean delta priming from one PDX model–drug pair, with one independent ex vivo experiment per pair.(B) Receiver operating characteristic (ROC) analysis evaluating the ability of RUDBP delta priming to distinguish partial response (PR) from progressive disease (PD) across PDX model–drug pairs.(C) ROC analysis evaluating the ability of RUDBP delta priming to distinguish partial response (PR) from stable disease or progressive disease (SD or PD) across PDX model–drug pairs.Area under the curve (AUC) is reported with 95% confidence intervals and p values.

### Supplemental Figure 6:

**A**

**PUMA BH3 Ramp Schedule**

| Ramp | Duration (min) | Peptide Conc. (µM) |
| --- | --- | --- |
| 0 | 15 | 0 |
| 1 | 35 | 1 |
| 2 | 35 | 5 |
| 3 | 35 | 10 |
| 4 | 35 | 50 |

**B**

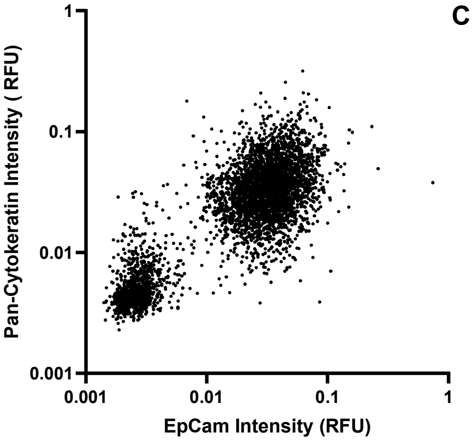


**C**

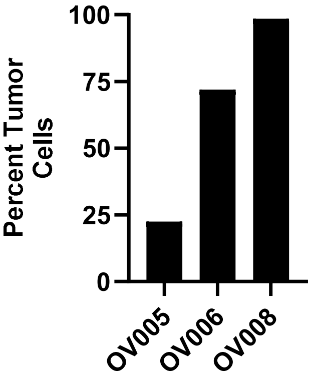


**D**

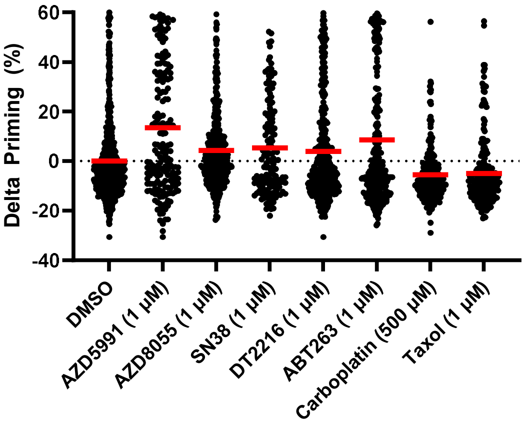


**E**

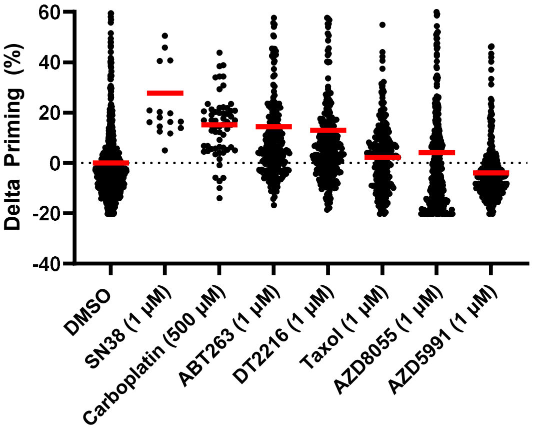

**Fig. S6. RUDBP analysis of additional human ovarian tumor core biopsy samples.**
(A) PUMA BH3 peptide-ramp schedule used for RUDBP analysis of human ovarian tumor samples.(B) Scatter plot of post-assay EpCAM and pan-cytokeratin fluorescence intensities in cells from ovarian tumor sample OV-006, used to identify epithelial tumor cells after RUDBP imaging. (C) Percentage of tumor cells (EpCam and pan-Cytokeratin positive) from the ex vivo ovarian cores. (D) Delta priming quantification in EpCAM-positive, pan-cytokeratin–positive tumor cells from sample OV-005. Each dot represents an individual tumor cell, and red lines indicate the mean delta priming value for each treatment condition.(E) Delta priming quantification in EpCAM-positive, pan-cytokeratin–positive tumor cells from sample OV-008. Each dot represents an individual tumor cell, and red lines indicate the mean delta priming value for each treatment condition. Data in (D) and (E) are pooled across two technical replicate wells per treatment condition, with one independent experiment performed per patient sample.

### Supplemental Figure 7:

**A**

$$\boxed{N_{drugs} = \max\left(0, \text{floor}\left(\frac{N_{cells} - N_{optimization} - n_{cont}C}{n_{rep}C}\right)\right)}$$

$N_{cells}$ = total cells available for testing
$C$ = number of cells plated per well
$N_{optimization}$ = cells required for BH3 peptide optimization
$n_{cont}$ = number of control wells
$n_{rep}$ = number of replicate wells per drug
floor( ) = round down to the nearest whole number

**B**

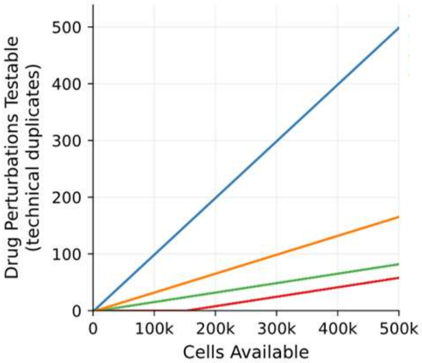

**Fig. S7. Theoretical drug-testing capacity of high-throughput dynamic BH3 profiling and ramp-up dynamic BH3 profiling as a function of cell input.** (A) Formula for the theoretical relationship between the number of drugs that can be tested using RUDBP or HTDBP and the cell plating parameters (cells/well, replicates, and cells used for peptide concentration optimization). Note that for RUDBP the Noptimization value is zero which is the major savings for numbers of cells. (B) Drug-testing capacity across a broad range of cell inputs, up to 500,000 cells. HTDBP (red) was modeled using the cell requirements of the previously described fixed-cell assay (ref. 12). RUDBP was modeled at three plating densities used in this study: 500 cells per well in LPS141 cell-line experiments (blue), 1,500 cells per well in primary human ovarian tumor experiments (orange), and 3,000 cells per well in MMTV-PyMT mouse tumor and melanoma patient-derived xenograft experiments (green).

**Model assumptions for Figure 4G and Figure S7B:** HTDBP was assumed to require 144,000 cells for initial BH3 peptide titration to determine an appropriate peptide concentration (16 point dose response curve in triplicate; plated at 3,000 cells/well), followed by 3,000 cells per well in two technical replicates for the DMSO control (6,000 cells total) and each additional drug perturbation (6,000 cells per drug). RUDBP does not require a separate peptide-titration step because increasing BH3 peptide concentrations are applied sequentially to the same cells. For each RUDBP plating density, the model assumes two technical replicate wells per drug perturbation and one additional two-well set for the vehicle control. Note that in the human ovarian tumor experiments (Fig. 4), four or five vehicle-control wells were used (6,000-7,500 cells), rather than the two wells (3,000 cells) assumed in the theoretical model. The maximum number of drug perturbations was calculated from the remaining cell input after accounting for these fixed requirements. These calculations represent theoretical assay capacity based on cell-plating requirements and do not account for cell loss during sample processing or plating, cell viability after dissociation or after drug incubation, variation in tumor-cell content, or a greater number of technical replicates. Experimental validation across tumor types will be needed to establish practical drug-testing capacity.

**Movie S1. Time-lapse imaging of RUDBP in HT-29 colon cancer cells.** Cells were treated with DMSO (vehicle), ABT-263 (1 μM), or binimetinib (1 μM) for 24 hours before being exposed to increasing peptide concentrations, as described in Fig. 1. TMRE fluorescence is shown in green and Hoechst 33342 fluorescence in blue. Elapsed time is displayed in hours:minutes (h:min). Images were acquired at 3-min intervals.

**Movie S2. Time-lapse imaging of RUDBP in LPS141 liposarcoma cells at different plating densities.** Cells were plated at densities of 2,000 or 100 cells per well and treated with DMSO (vehicle) or AZD5991 (1 μM) for 24 hours before being exposed to increasing peptide concentrations, as shown in Fig. 2. TMRE fluorescence is shown in green and Hoechst 33342 fluorescence in blue. Elapsed time is displayed in hours:minutes (h:min). Images were acquired at 3-min intervals.

**Movie S3. Time-lapse imaging of RUDBP in cells freshly isolated from ex vivo core needle biopsies of MMTV-PyMT tumors.** Cells were treated with DMSO (vehicle) or AZD2014 (1 μM) for 24 hours before being exposed to increasing peptide concentrations. In the upper panels, TMRE fluorescence is shown in green and Hoechst 33342 fluorescence in blue. The lower panels show post-RUDBP immunofluorescence images of the same fields of view following cell fixation, with EpCAM shown in red and Hoechst 33342 in blue, enabling retrospective identification of tumor cells following functional profiling. Elapsed time is displayed in hours:minutes (h:min). Time-lapse images were acquired at 5-min intervals. Images correspond to those shown in Fig. 3.

**Movie S4. Time-lapse imaging of RUDBP in cells freshly isolated from an ex vivo core needle biopsy of a human ovarian tumor.** Cells were treated with DMSO (vehicle), SN-38 (1 μM), or DT2216 (1 μM) for 24 hours before being exposed to increasing peptide concentrations. In the live-cell imaging panels, TMRE fluorescence is shown in green and Hoechst 33342 fluorescence in blue. Post-RUDBP immunofluorescence images of the same fields of view following cell fixation show human EpCAM in green, pan-cytokeratin in red, and Hoechst 33342 in blue, enabling retrospective identification of epithelial tumor cells following functional profiling. Elapsed time is displayed in hours:minutes (h:min). Time-lapse images were acquired at 5-min intervals. Images correspond to those shown in Fig. 4D (sample OV-006).

#### Data S1. RUDBP Analysis Code

This is a zip file containing the code in Python or R, or cell profiler files that were used in the Ramp Up Dynamic BH3 Profiling pipeline. The RUDBP pipeline is designed for primary tumor samples where immunofluorescence staining is performed after the live-cell assay to assign molecular identity (e.g. EpCAM/PanCK positivity to gate tumor epithelial cells) to each tracked cell. Cell line experiments are a subset ofthis pipeline. A README file in the folder explains the individual files.
