## Supplementary material for "Ramp-up dynamic BH3 profiling expands rapid functional drug testing to solid tumor core biopsies": ZIP of RUDBP pipeline: 1-Rename.py

```
"""
FileRename_V5_Batch.py

Python conversion of FileRename_V5_Batch_PB.R

Purpose:
    (1) Copy time-lapse image folders from the server to the local computer.
    (2) Skip thumbnail files.
    (3) Rename the .tif files with a sequential timepoint suffix so that
        ImageJ can do background subtraction and CellProfiler can recognize them.

Expected input layout:
    C:/RTDBP/RUDBP_Primary/BatchAnalysis/3-Rename/ServerFiles.csv
        Columns: Plate_ID
    C:/RTDBP/RUDBP_Primary/<Plate_ID>/Rename/CopyFrom.csv
        Columns: Ramp, Plate_ID, Input_Files, Core_File_Name

Output:
    C:/RTDBP/RUDBP_Primary/<Plate_ID>/Images/Output/<renamed .tif files>
"""

from pathlib import Path
import shutil
import pandas as pd

# -----------------------------------------------------------------------------
# Configuration — edit these if your paths change
# -----------------------------------------------------------------------------
BATCH_FILE_DIR = Path(r"C:/RTDBP/RUDBP_Primary/BatchAnalysis/3-Rename")
BATCH_FILE_NAME = "ServerFiles.csv"
COPY_FILE_NAME = "CopyFrom.csv"
ROOT_DIR = Path(r"C:/RTDBP/RUDBP_Primary")

# Tail trim length on the filename (R used str_sub(name, 1, -41), which drops
# the last 40 characters — i.e. ".tif" plus the trailing "odd digits").
TAIL_TRIM_CHARS = 40


def copy_directory_contents(src: Path, dst: Path) -> None:
    """
    Mirror R's R.utils::copyDirectory(src, dst):
    copy the CONTENTS of src into dst, overwriting on collision.

    shutil.copytree with dirs_exist_ok=True merges directories but can raise on
    file collisions in some Python versions, so we walk and copy file by file.
    """
    dst.mkdir(parents=True, exist_ok=True)
    for child in src.iterdir():
        target = dst / child.name
        if child.is_dir():
            copy_directory_contents(child, target)
        else:
            shutil.copy2(child, target)  # overwrites if target exists


def rename_one_plate(plate_id: str) -> None:
    """Process a single plate from ServerFiles.csv."""
    master_dir = ROOT_DIR / plate_id / "Rename"
    print(f"Master dir: {master_dir}")

    # Load the per-plate copy list. Force Plate_ID to string so any leading
    # zeros are preserved and folder-name math is consistent.
    copy_files_path = master_dir / COPY_FILE_NAME
    copy_files = pd.read_csv(copy_files_path, dtype={"Plate_ID": str})

    # Normalize backslashes to forward slashes for Input_Files
    copy_files["Input_Files"] = copy_files["Input_Files"].str.replace("\\", "/", regex=False)
    print(copy_files)

    # Make the destination Images folder
    copy_to = ROOT_DIR / plate_id / "Images"
    copy_to.mkdir(parents=True, exist_ok=True)

    # Copy every source folder's contents into the Images directory.
    for src_str in copy_files["Input_Files"]:
        src = Path(src_str)
        if not src.exists():
            print(f"  WARNING: source does not exist: {src}")
            continue
        print(f"  Copying contents of {src}  ->  {copy_to}")
        copy_directory_contents(src, copy_to)

    # Output folder for the renamed images
    out_folder = copy_to / "Output"
    out_folder.mkdir(parents=True, exist_ok=True)

    # Running counter across ALL folders/timepoints for this plate
    total_timepoint = 0

    for _, row in copy_files.iterrows():
        input_plate = str(row["Plate_ID"])
        core_fn = f"{row['Core_File_Name']}_"  # leading piece of the filename to strip

        input_directory = copy_to / input_plate
        print(f"  Input directory: {input_directory}")

        if not input_directory.is_dir():
            print(f"  WARNING: expected plate folder not found: {input_directory}")
            continue

        # Build list of TimePoint_* subfolders, sorted numerically.
        tp_folders = []
        for entry in input_directory.iterdir():
            if entry.is_dir() and entry.name.startswith("TimePoint_"):
                try:
                    num = int(entry.name.replace("TimePoint_", ""))
                    tp_folders.append((num, entry))
                except ValueError:
                    pass  # ignore folders that don't end in a number
        tp_folders.sort(key=lambda x: x[0])

        # Iterate timepoints in order (1, 2, 3, ...)
        for _, tp_dir in tp_folders:
            total_timepoint += 1
            # R logic: pad with "0" only when < 10 (so t01..t09, then t10, t11, ... t100)
            suffix = f"_t{total_timepoint:02d}.tif"

            for img_path in tp_dir.iterdir():
                if not img_path.is_file():
                    continue
                old_name = img_path.name

                # Skip thumbnails (R used case-sensitive "thumb"; we match that)
                if "thumb" in old_name:
                    continue

                # Strip the FIRST occurrence of the core filename
                # (matches R's str_replace, which only replaces the first match)
                new_name = old_name.replace(core_fn, "", 1)

                # Drop the trailing ".tif" + trailing junk digits.
                # R: str_sub(name, 1, -41) -> always slice off the last 40 chars,
                # even if it makes the result empty.
                new_name = new_name[:-TAIL_TRIM_CHARS]

                # Remove FIRST "_s1" (matches R's str_replace)
                new_name = new_name.replace("_s1", "", 1)

                # Append the global timepoint
                new_name = f"{new_name}{suffix}"

                dest = out_folder / new_name
                if dest.exists():
                    # R's file.copy / file.rename would silently skip on collision;
                    # we make this loud because it almost certainly means two source
                    # files reduced to the same renamed name, which is a real problem.
                    print(f"    SKIP (output already exists): {new_name}")
                    continue
                print(f"    {old_name}  ->  {new_name}")
                shutil.copy2(img_path, dest)

        # Remove the per-plate copied folder once we're done renaming
        try:
            shutil.rmtree(input_directory)
        except OSError as e:
            print(f"  WARNING: could not remove {input_directory}: {e}")


def main() -> None:
    # Load ServerFiles.csv (list of plate IDs). Force Plate_ID to string.
    batch_files = pd.read_csv(BATCH_FILE_DIR / BATCH_FILE_NAME, dtype={"Plate_ID": str})

    for plate_id in batch_files["Plate_ID"]:
        try:
            rename_one_plate(plate_id)
        except Exception as e:
            # Don't let one bad plate kill the whole batch
            print(f"ERROR processing plate {plate_id}: {e}")


if __name__ == "__main__":
    main()
```
