## Supplementary material for "Ramp-up dynamic BH3 profiling expands rapid functional drug testing to solid tumor core biopsies": ZIP of RUDBP pipeline: Cell_Line_DeltaPriming_v8.R

```
###############################################################################
# RTDBP-- Delta Priming Analysis
#
###############################################################################

library(vroom);
library(tidyverse);
library(plotly);
library(htmlwidgets);
library(ggbeeswarm);

# Set the directory to find the FileList.
setwd("C:/RTDBP/RUDBP_Primary/BatchAnalysis/10-PrelimDeltaPriming");
FileListName <- "Analysis_Files.csv";
ListofFiles  <- read.csv(FileListName, header = TRUE, sep = ",");
totalfiles   <- nrow(ListofFiles);

indfile <-1;

for (indfile in 1:totalfiles) {
  
  # Identify the plate and cell line for this iteration.
  PlateOfInt <- ListofFiles$PlateID[indfile];
  CellOfInt  <- ListofFiles$CellLine[indfile];
  
  # Move into the Analysis folder for this plate/cell.
  AnalysisFolder <- paste("C:/RTDBP/RUDBP_Primary/", PlateOfInt,
                          "/Analysis/", CellOfInt, sep = "");
  print(AnalysisFolder);
  
  # Skip gracefully if the folder is missing.
  if (!dir.exists(AnalysisFolder)) {
    print(paste("SKIP -- Analysis folder not found:", AnalysisFolder));
    next;
  }
  setwd(AnalysisFolder);
  
  # Subfolder for all plot outputs, to keep the Analysis folder uncluttered.
  # Absolute path so saveWidget places its dependency files correctly.
  DeltaPrimingDir <- file.path(AnalysisFolder, "PrelimDeltaPriming");
  if (!dir.exists(DeltaPrimingDir)) {
    dir.create(DeltaPrimingDir);
  }
  
  # Build the two file names.
  TimeResolvedFileName <- paste("OUTPUT_TimeResolved_",
                                PlateOfInt, "_", CellOfInt, ".csv", sep = "");
  ObjectSummaryFileName <- paste("OUTPUT_ObjectSummary_",
                                 PlateOfInt, "_", CellOfInt, ".csv", sep = "");
  
  # Skip gracefully if either file is missing.
  if (!file.exists(TimeResolvedFileName) || !file.exists(ObjectSummaryFileName)) {
    if (!file.exists(TimeResolvedFileName))
      print(paste("SKIP -- file not found:", TimeResolvedFileName));
    if (!file.exists(ObjectSummaryFileName))
      print(paste("SKIP -- file not found:", ObjectSummaryFileName));
    next;
  }
  
  # Open both files.
  TimeResolvedDF  <- as.data.frame(vroom(TimeResolvedFileName));
  ObjectSummaryDF <- as.data.frame(vroom(ObjectSummaryFileName));
  
  
  #### ---- ADD PROCESSING LOGIC HERE ---- ####
  
  # Select tumor cells: note that for cell lines, this does not apply
  TimeResolvedDF_Tumor <- TimeResolvedDF;
  ObjectSummaryDF_Tumor <- ObjectSummaryDF;
  
  print(paste("TimeResolved tumor cells:", nrow(TimeResolvedDF_Tumor)));
  print(paste("ObjectSummary tumor cells:", nrow(ObjectSummaryDF_Tumor)));
  
  
  # ---- Drug-induced apoptotic priming (dynamic BH3 profiling) ----
  # For each peptide, compute the mean TMREAUC of DMSO-treated cells, then
  # define DeltaPriming as that DMSO baseline minus each cell's own TMREAUC.
  
  # Mean TMREAUC of DMSO-treated cells, per peptide.
  DMSO_Baseline <- ObjectSummaryDF_Tumor %>%
    filter(Drug == "DMSO") %>%
    group_by(Peptides) %>%
    summarise(DMSO_Mean_TMREAUC = mean(TMREAUC, na.rm = TRUE),
              .groups = "drop");
  
  # Attach the per-peptide DMSO baseline to every cell and compute delta
  # priming = DMSO mean TMREAUC - this cell's TMREAUC.
  ObjectSummaryDF_Tumor <- ObjectSummaryDF_Tumor %>%
    left_join(DMSO_Baseline, by = "Peptides");
  
  
  ObjectSummaryDF_Tumor <- ObjectSummaryDF_Tumor %>% mutate(DeltaPriming = DMSO_Mean_TMREAUC - TMREAUC);
  
  
  # ---- Mean / SD of DeltaPriming per perturbation, per peptide ----
  # New data frame: one row per Peptides x UniquePerturb, carrying the
  # requested descriptor columns plus mean and SD of DeltaPriming.
  DeltaPrimingSummary <- ObjectSummaryDF_Tumor %>%
    group_by(Peptides, Peptide_Conc, Drug, Drug_Conc_nM,
             Cell_Line, Unique_Plate_ID, UniquePerturb) %>%
    summarise(Mean_DeltaPriming = mean(DeltaPriming, na.rm = TRUE),
              SD_DeltaPriming   = sd(DeltaPriming, na.rm = TRUE),
              N_Cells           = sum(!is.na(DeltaPriming)),
              .groups = "drop");
  
  print(paste("DeltaPriming summary rows:", nrow(DeltaPrimingSummary)));
  
  
  # ---- Compare each non-DMSO UniquePerturb to DMSO ----
  # For each peptide, take the DMSO DeltaPriming distribution and test every
  # non-DMSO UniquePerturb against it with a Wilcoxon rank-sum test.
  # Swap wilcox.test for t.test if a parametric comparison is preferred.
  Perturb_DMSO_Comparison <- data.frame();
  
  for (ThisPeptide in unique(ObjectSummaryDF_Tumor$Peptides)) {
    
    PeptideData <- ObjectSummaryDF_Tumor %>%
      filter(Peptides == ThisPeptide, !is.na(DeltaPriming));
    
    DMSO_Values <- PeptideData %>%
      filter(Drug == "DMSO") %>%
      pull(DeltaPriming);
    
    # No DMSO cells for this peptide -> nothing to compare against.
    if (length(DMSO_Values) < 2) {
      print(paste("SKIP comparison -- too few DMSO cells for peptide:",
                  ThisPeptide));
      next;
    }
    
    for (ThisPerturb in unique(PeptideData$UniquePerturb)) {
      
      # Skip DMSO vs. itself.
      PerturbData <- PeptideData %>%
        filter(UniquePerturb == ThisPerturb);
      if (all(PerturbData$Drug == "DMSO")) next;
      
      PerturbValues <- PerturbData$DeltaPriming;
      if (length(PerturbValues) < 2) next;
      
      TestResult <- wilcox.test(PerturbValues, DMSO_Values);
      
      # Effect size: probability that a random perturbation cell exceeds a
      # random DMSO cell (a.k.a. probability of superiority / common-language
      # effect size). 0.5 = no difference; 0/1 = complete separation.
      # Derived from the Wilcoxon W statistic, so no extra computation cost.
      ProbSuperiority <- TestResult$statistic /
        (length(PerturbValues) * length(DMSO_Values));
      
      # Cliff's delta: rescales the above to -1..+1, sign shows direction.
      CliffsDelta <- 2 * ProbSuperiority - 1;
      
      # Standardized mean difference (pooled SD), an easier-to-explain measure.
      PooledSD <- sqrt((var(PerturbValues) + var(DMSO_Values)) / 2);
      StdMeanDiff <- if (PooledSD > 0) {
        (mean(PerturbValues) - mean(DMSO_Values)) / PooledSD;
      } else { NA_real_ };
      
      Perturb_DMSO_Comparison <- rbind(Perturb_DMSO_Comparison, data.frame(
        Peptides         = ThisPeptide,
        UniquePerturb    = ThisPerturb,
        N_DMSO           = length(DMSO_Values),
        N_Perturb        = length(PerturbValues),
        Mean_DMSO        = mean(DMSO_Values),
        Mean_Delta       = mean(PerturbValues),
        P_Value          = TestResult$p.value,
        ProbSuperiority  = as.numeric(ProbSuperiority),
        CliffsDelta      = as.numeric(CliffsDelta),
        StdMeanDiff      = StdMeanDiff,
        stringsAsFactors = FALSE));
    }
  }
  
  # Multiple comparisons: many perturbations tested against one DMSO baseline.
  # Benjamini-Hochberg keeps the false discovery rate controlled.
  if (nrow(Perturb_DMSO_Comparison) > 0) {
    Perturb_DMSO_Comparison$P_Value_Adj <- p.adjust(
      Perturb_DMSO_Comparison$P_Value, method = "BH");
    print(paste("DMSO comparison rows:", nrow(Perturb_DMSO_Comparison)));
  } else {
    print("No DMSO comparisons could be computed.");
  }
  
  
  # ---- Export summary tables ----
  # Both tables are rebuilt each loop iteration; write them to disk so the
  # results for this plate/cell pair are preserved.
  DeltaPrimingSummaryName <- paste("OUTPUT_DeltaPrimingSummary_",
                                   PlateOfInt, "_", CellOfInt, ".csv",
                                   sep = "");
  write.csv(DeltaPrimingSummary, file = DeltaPrimingSummaryName,
            row.names = FALSE);
  print(paste("Saved table:", DeltaPrimingSummaryName));
  
  if (nrow(Perturb_DMSO_Comparison) > 0) {
    PerturbDMSOName <- paste("OUTPUT_Perturb_DMSO_Comparison_",
                             PlateOfInt, "_", CellOfInt, ".csv", sep = "");
    write.csv(Perturb_DMSO_Comparison, file = PerturbDMSOName,
              row.names = FALSE);
    print(paste("Saved table:", PerturbDMSOName));
  }
  
  
  # ---- Scatter: Mean Delta Priming AUC vs. Cliff's Delta ----
  # One interactive Plotly widget per peptide, from Perturb_DMSO_Comparison.
  if (nrow(Perturb_DMSO_Comparison) > 0) {
    for (ThisPeptide in unique(Perturb_DMSO_Comparison$Peptides)) {
      
      CliffPlotData <- Perturb_DMSO_Comparison %>%
        filter(Peptides == ThisPeptide);
      if (nrow(CliffPlotData) == 0) next;
      
      CliffPlot <- ggplot(CliffPlotData,
                          aes(x = Mean_Delta, y = CliffsDelta,
                              colour = UniquePerturb)) +
        geom_point(size = 2) +
        labs(title = paste("Cliff's Delta vs. Mean Delta Priming --",
                           ThisPeptide),
             x = "Mean Delta Priming AUC",
             y = "Cliff's Delta",
             colour = "Perturbation") +
        theme_bw();
      
      CliffPlotly <- ggplotly(CliffPlot);
      
      SafePeptide <- gsub("[^A-Za-z0-9._-]", "_", ThisPeptide);
      CliffHTMLName <- file.path(DeltaPrimingDir,
                                 paste("PLOT_MeanVsCliffsDelta_", PlateOfInt,
                                       "_", CellOfInt, "_", SafePeptide,
                                       ".html", sep = ""));
      saveWidget(CliffPlotly, file = CliffHTMLName, selfcontained = TRUE);
      print(paste("Saved plot widget:", CliffHTMLName));
    }
  }
  
  
  # ---- Scatter: Mean Delta Priming AUC vs. Number of Cells ----
  # One interactive Plotly widget per peptide, from Perturb_DMSO_Comparison.
  if (nrow(Perturb_DMSO_Comparison) > 0) {
    for (ThisPeptide in unique(Perturb_DMSO_Comparison$Peptides)) {
      
      NCellPlotData <- Perturb_DMSO_Comparison %>%
        filter(Peptides == ThisPeptide);
      if (nrow(NCellPlotData) == 0) next;
      
      NCellPlot <- ggplot(NCellPlotData,
                          aes(x = Mean_Delta, y = N_Perturb,
                              colour = UniquePerturb)) +
        geom_point(size = 2) +
        labs(title = paste("Cell Count vs. Mean Delta Priming --",
                           ThisPeptide),
             x = "Mean Delta Priming AUC",
             y = "Number of Cells",
             colour = "Perturbation") +
        theme_bw();
      
      NCellPlotly <- ggplotly(NCellPlot);
      
      SafePeptide <- gsub("[^A-Za-z0-9._-]", "_", ThisPeptide);
      NCellHTMLName <- file.path(DeltaPrimingDir,
                                 paste("PLOT_MeanVsNumCells_", PlateOfInt,
                                       "_", CellOfInt, "_", SafePeptide,
                                       ".html", sep = ""));
      saveWidget(NCellPlotly, file = NCellHTMLName, selfcontained = TRUE);
      print(paste("Saved plot widget:", NCellHTMLName));
    }
  }
  
  
  # ---- BIM vs. PUMA scatter ----
  # Only runs if DeltaPrimingSummary contains exactly the BIM and PUMA
  # peptides -- nothing more, nothing less. For each Drug x Drug_Conc_nM
  # combination, plot BIM Mean_DeltaPriming (x) against PUMA (y).
  PeptideSet <- sort(unique(DeltaPrimingSummary$Peptides));
  
  if (length(PeptideSet) == 2 &&
      all(PeptideSet == c("BIM", "PUMA"))) {
    
    # Reshape so each Drug x Drug_Conc_nM combo has a BIM and a PUMA column.
    BimPumaWide <- DeltaPrimingSummary %>%
      select(Drug, Drug_Conc_nM, Peptides, Mean_DeltaPriming) %>%
      pivot_wider(names_from = Peptides,
                  values_from = Mean_DeltaPriming) %>%
      filter(!is.na(BIM) & !is.na(PUMA));
    
    if (nrow(BimPumaWide) > 0) {
      BimPumaPlot <- ggplot(BimPumaWide,
                            aes(x = BIM, y = PUMA,
                                colour = Drug)) +
        geom_point(size = 2) +
        labs(title = "BIM vs. PUMA Mean Delta Priming",
             x = "BIM Mean Delta Priming AUC",
             y = "PUMA Mean Delta Priming AUC",
             colour = "Drug") +
        theme_bw();
      
      BimPumaPlotly <- ggplotly(BimPumaPlot);
      
      BimPumaHTMLName <- file.path(DeltaPrimingDir,
                                   paste("PLOT_BIMvsPUMA_", PlateOfInt, "_",
                                         CellOfInt, ".html", sep = ""));
      saveWidget(BimPumaPlotly, file = BimPumaHTMLName,
                 selfcontained = TRUE);
      print(paste("Saved plot widget:", BimPumaHTMLName));
    } else {
      print("BIM/PUMA scatter -- no Drug/Conc combos shared by both peptides.");
    }
  } else {
    print(paste("BIM/PUMA scatter skipped -- peptides present:",
                paste(PeptideSet, collapse = ", ")));
  }
  
  
  # ---- Histograms of DeltaPriming by perturbation ----
  # One interactive Plotly histogram per peptide, saved as a self-contained
  # HTML widget. Each perturbation (a drug at a specific concentration) is one
  # overlaid colored histogram. Cell lines are kept on separate widgets.
  # NumBins sets the bin width: fewer bins = wider bars.
  NumBins <- 25;
  for (ThisCellLine in unique(ObjectSummaryDF_Tumor$Cell_Line)) {
    
    CellPlotData <- ObjectSummaryDF_Tumor %>%
      filter(Cell_Line == ThisCellLine);
    if (nrow(CellPlotData) == 0) next;
    
    for (ThisPeptide in unique(CellPlotData$Peptides)) {
      
      PeptidePlotData <- CellPlotData %>%
        filter(Peptides == ThisPeptide);
      if (nrow(PeptidePlotData) == 0) next;
      
      PrimingPlot <- ggplot(PeptidePlotData,
                            aes(x = DeltaPriming, fill = UniquePerturb)) +
        geom_histogram(position = "identity", alpha = 0.4, bins = NumBins) +
        labs(title = paste("Delta Priming --", ThisCellLine, "--",
                           ThisPeptide),
             x = "Delta Priming (DMSO mean TMREAUC - cell TMREAUC)",
             y = "Cell count",
             fill = "Perturbation") +
        theme_bw();
      
      PrimingPlotly <- ggplotly(PrimingPlot);
      
      # Build a file-safe name (strip characters not allowed in file names).
      SafePeptide  <- gsub("[^A-Za-z0-9._-]", "_", ThisPeptide);
      SafeCellLine <- gsub("[^A-Za-z0-9._-]", "_", ThisCellLine);
      PrimingHTMLName <- file.path(DeltaPrimingDir,
                                   paste("PLOT_DeltaPriming_", PlateOfInt,
                                         "_", CellOfInt, "_", SafeCellLine,
                                         "_", SafePeptide, ".html",
                                         sep = ""));
      
      saveWidget(PrimingPlotly, file = PrimingHTMLName, selfcontained = TRUE);
      print(paste("Saved plot widget:", PrimingHTMLName));
      
      # Normalized version: each perturbation's histogram scaled so its bars
      # sum to 100%, so distribution shape can be compared across perturbations
      # with different cell counts. ..density.. * binwidth * 100 gives percent.
      PrimingBinWidth <- diff(range(PeptidePlotData$DeltaPriming,
                                    na.rm = TRUE)) / NumBins;
      
      PrimingPlotNorm <- ggplot(PeptidePlotData,
                                aes(x = DeltaPriming, fill = UniquePerturb)) +
        geom_histogram(aes(y = after_stat(density) * PrimingBinWidth * 100),
                       position = "identity", alpha = 0.4, bins = NumBins) +
        labs(title = paste("Delta Priming (normalized) --", ThisCellLine,
                           "--", ThisPeptide),
             x = "Delta Priming (DMSO mean TMREAUC - cell TMREAUC)",
             y = "Percent of cells (%)",
             fill = "Perturbation") +
        theme_bw();
      
      PrimingPlotlyNorm <- ggplotly(PrimingPlotNorm);
      
      PrimingHTMLNameNorm <- file.path(DeltaPrimingDir,
                                       paste("PLOT_DeltaPriming_Normalized_",
                                             PlateOfInt, "_", CellOfInt, "_",
                                             SafeCellLine, "_", SafePeptide,
                                             ".html", sep = ""));
      
      saveWidget(PrimingPlotlyNorm, file = PrimingHTMLNameNorm,
                 selfcontained = TRUE);
      print(paste("Saved plot widget:", PrimingHTMLNameNorm));
    }
  }
  
  
  # ---- Violin plots of DeltaPriming by perturbation ----
  # One static violin plot per peptide per cell line, saved as PNG. Each
  # UniquePerturb (drug + concentration) is one violin. DMSO is pinned to the
  # first (leftmost) position; all other perturbations are ordered left to
  # right from highest to lowest median DeltaPriming.
  for (ThisCellLine in unique(ObjectSummaryDF_Tumor$Cell_Line)) {
    
    CellViolinData <- ObjectSummaryDF_Tumor %>%
      filter(Cell_Line == ThisCellLine);
    if (nrow(CellViolinData) == 0) next;
    
    for (ThisPeptide in unique(CellViolinData$Peptides)) {
      
      PeptideViolinData <- CellViolinData %>%
        filter(Peptides == ThisPeptide,
               !is.na(DeltaPriming));
      if (nrow(PeptideViolinData) == 0) next;
      
      # Rank the non-DMSO perturbations by median DeltaPriming, high to low.
      # Change 'median' to 'mean' below if mean-based ranking is preferred.
      PerturbRank <- PeptideViolinData %>%
        filter(UniquePerturb != "DMSO") %>%
        group_by(UniquePerturb) %>%
        summarise(RankStat = median(DeltaPriming, na.rm = TRUE),
                  .groups = "drop") %>%
        arrange(desc(RankStat));
      
      # DMSO first, then the ranked perturbations.
      PerturbOrder <- c("DMSO", PerturbRank$UniquePerturb);
      PerturbOrder <- PerturbOrder[PerturbOrder %in%
                                     unique(PeptideViolinData$UniquePerturb)];
      
      PeptideViolinData <- PeptideViolinData %>%
        mutate(UniquePerturb = factor(UniquePerturb, levels = PerturbOrder));
      
      # X-axis label = drug + concentration only, built from the Drug and
      # Drug_Conc_nM columns.
      PerturbLabels <- PeptideViolinData %>%
        distinct(UniquePerturb, Drug, Drug_Conc_nM) %>%
        mutate(PerturbLabel = paste(Drug, Drug_Conc_nM));
      PerturbLabelVec <- setNames(PerturbLabels$PerturbLabel,
                                  PerturbLabels$UniquePerturb);
      
      ViolinPlot <- ggplot(PeptideViolinData,
                           aes(x = UniquePerturb, y = DeltaPriming,
                               fill = UniquePerturb)) +
        geom_violin(scale = "width", trim = FALSE, alpha = 0.6) +
        geom_boxplot(width = 0.1, outlier.size = 0.5, alpha = 0.8) +
        scale_x_discrete(labels = PerturbLabelVec) +
        labs(title = paste("Delta Priming --", ThisCellLine, "--",
                           ThisPeptide),
             x = "Perturbation (drug + concentration)",
             y = "Delta Priming (DMSO mean TMREAUC - cell TMREAUC)",
             fill = "Perturbation") +
        theme_bw() +
        theme(axis.text.x = element_text(angle = 90, hjust = 1, vjust = 0.5));
      
      # Build a file-safe name (strip characters not allowed in file names).
      SafePeptide  <- gsub("[^A-Za-z0-9._-]", "_", ThisPeptide);
      SafeCellLine <- gsub("[^A-Za-z0-9._-]", "_", ThisCellLine);
      ViolinPNGName <- file.path(DeltaPrimingDir,
                                 paste("PLOT_DeltaPriming_Violin_", PlateOfInt,
                                       "_", CellOfInt, "_", SafeCellLine, "_",
                                       SafePeptide, ".png", sep = ""));
      
      ggsave(filename = ViolinPNGName, plot = ViolinPlot,
             width = 10, height = 6, dpi = 300);
      print(paste("Saved violin plot:", ViolinPNGName));
    }
  }
  
  
  ###### Time resolved information ###############
  
  
  
  # ---- Uniq_Drug_Conc column (needed by line plots and GIF script below) ----
  TimeResolvedDF_Tumor$Uniq_Drug_Conc <- paste(TimeResolvedDF_Tumor$Drug,
                                               TimeResolvedDF_Tumor$Drug_Conc_nM);
  
  # ---- Time-resolved delta priming (needed by line plots below) ----
  # Per peptide AND per time point, compute the mean Norm_TMRE of DMSO cells,
  # then define TimeDeltaPriming as that DMSO baseline minus each cell's own
  # Norm_TMRE. Time-resolved analogue of DeltaPriming; baseline matched on
  # Peptides + TimeMin.
  
  # Mean Norm_TMRE of DMSO cells, per peptide per time point.
  TimeDMSO_Baseline <- TimeResolvedDF_Tumor %>%
    filter(Drug == "DMSO") %>%
    group_by(Peptides, TimeMin) %>%
    summarise(Mean_TMRE_Norm_DMSO = mean(Norm_TMRE, na.rm = TRUE),
              .groups = "drop");
  
  # Attach the per-peptide, per-timepoint DMSO baseline to every cell and
  # compute time delta priming = DMSO mean Norm_TMRE - this cell's Norm_TMRE.
  TimeResolvedDF_Tumor <- TimeResolvedDF_Tumor %>%
    left_join(TimeDMSO_Baseline, by = c("Peptides", "TimeMin")) %>%
    mutate(TimeDeltaPriming = Mean_TMRE_Norm_DMSO - Norm_TMRE);
  
  # ---- Faceted violin plots: Norm_TMRE and TimeDeltaPriming ----
  # These have been moved to a separate script: MakeFacetedViolinPlots.R
  # Run that script after this one to produce the faceted violin outputs.
  # It reads the same FileList and output folders used here.
  
  
  # ---- Line plot: mean TimeDeltaPriming per perturbation over time ----
  # One interactive Plotly widget per peptide. Mean TimeDeltaPriming is taken
  # per Uniq_Drug_Conc per TimeMin; each perturbation is one line over time.
  
  # Mean TimeDeltaPriming per peptide x perturbation x time point.
  TimeDeltaPrimingMeans <- TimeResolvedDF_Tumor %>%
    group_by(Peptides, Uniq_Drug_Conc, TimeMin) %>%
    summarise(Mean_TimeDeltaPriming = mean(TimeDeltaPriming, na.rm = TRUE),
              .groups = "drop");
  
  for (ThisPeptide in unique(TimeDeltaPrimingMeans$Peptides)) {
    
    LinePlotData <- TimeDeltaPrimingMeans %>%
      filter(Peptides == ThisPeptide,
             !is.na(Mean_TimeDeltaPriming));
    if (nrow(LinePlotData) == 0) next;
    
    LinePlot <- ggplot(LinePlotData,
                       aes(x = TimeMin, y = Mean_TimeDeltaPriming,
                           colour = Uniq_Drug_Conc,
                           group = Uniq_Drug_Conc)) +
      geom_line() +
      geom_point(size = 1) +
      theme_classic() +
      labs(x = "Time (min)", y = "Mean Time Delta Priming",
           title = paste("Mean Time Delta Priming over time --", ThisPeptide),
           colour = "Perturbation");
    
    LinePlotly <- ggplotly(LinePlot);
    
    SafePeptide <- gsub("[^A-Za-z0-9._-]", "_", ThisPeptide);
    LinePlotName <- file.path(DeltaPrimingDir,
                              paste("PLOT_TimeDeltaPriming_Line_", SafePeptide,
                                    "_", PlateOfInt, "_", CellOfInt, ".html",
                                    sep = ""));
    saveWidget(LinePlotly, file = LinePlotName, selfcontained = TRUE);
    print(paste("Saved line plot widget:", LinePlotName));
  }
  
  
  # ---- Max TimeDeltaPriming per perturbation across the timecourse ----
  # For each peptide x perturbation, take the peak of the already-computed
  # Mean_TimeDeltaPriming curve (TimeDeltaPrimingMeans, above) over all
  # TimeMin -- i.e. the highest mean delta priming reached at any time point,
  # plus the TimeMin at which that peak occurred.
  
  MaxTimeDeltaPriming <- TimeDeltaPrimingMeans %>%
    filter(!is.na(Mean_TimeDeltaPriming)) %>%
    group_by(Peptides, Uniq_Drug_Conc) %>%
    slice_max(Mean_TimeDeltaPriming, n = 1, with_ties = FALSE) %>%
    ungroup() %>%
    rename(Max_TimeDeltaPriming = Mean_TimeDeltaPriming,
           TimeMin_At_Max       = TimeMin);
  
  # Attach Drug / Drug_Conc_nM descriptors (dropped during the group_by/
  # summarise that produced TimeDeltaPrimingMeans) for a more readable table.
  PerturbDescriptors <- TimeResolvedDF_Tumor %>%
    distinct(Uniq_Drug_Conc, Drug, Drug_Conc_nM);
  
  MaxTimeDeltaPriming <- MaxTimeDeltaPriming %>%
    left_join(PerturbDescriptors, by = "Uniq_Drug_Conc") %>%
    relocate(Drug, Drug_Conc_nM, .after = Uniq_Drug_Conc);
  
  # Total number of individual cells behind each peptide x perturbation,
  # counted from TimeResolvedDF_Tumor (each cell appears once per time point
  # there, identified by UniqWellPertObjID, so n_distinct gives cell count
  # regardless of how many time points/wells it was tracked across).
  CellCounts <- TimeResolvedDF_Tumor %>%
    group_by(Peptides, Uniq_Drug_Conc) %>%
    summarise(N_Cells = n_distinct(UniqWellPertObjID), .groups = "drop");
  
  MaxTimeDeltaPriming <- MaxTimeDeltaPriming %>%
    left_join(CellCounts, by = c("Peptides", "Uniq_Drug_Conc"));
  
  print(paste("Max TimeDeltaPriming computed for",
              nrow(MaxTimeDeltaPriming), "peptide x perturbation rows"));
  
  MaxTimeDeltaPrimingName <- file.path(DeltaPrimingDir,
                                       paste("OUTPUT_MaxTimeDeltaPriming_",
                                             PlateOfInt, "_", CellOfInt,
                                             ".csv", sep = ""));
  write.csv(MaxTimeDeltaPriming, file = MaxTimeDeltaPrimingName,
            row.names = FALSE);
  print(paste("Saved table:", MaxTimeDeltaPrimingName));
  
  
  # ---- Max TimeDeltaPriming per perturbation, PER WELL ----
  # Same peak-of-the-mean-curve logic as above, but the curve is averaged
  # within each well separately instead of across all wells sharing a
  # Peptides x Uniq_Drug_Conc combo. This keeps technical replicate wells
  # distinguishable, so their agreement can be checked (e.g. by comparing
  # Max_TimeDeltaPriming across wells with the same Uniq_Drug_Conc).
  
  # Mean TimeDeltaPriming per peptide x perturbation x well x time point.
  TimeDeltaPrimingMeans_ByWell <- TimeResolvedDF_Tumor %>%
    group_by(Peptides, Uniq_Drug_Conc, Well_Name, TimeMin) %>%
    summarise(Mean_TimeDeltaPriming = mean(TimeDeltaPriming, na.rm = TRUE),
              .groups = "drop");
  
  # Peak of that curve, per peptide x perturbation x well.
  MaxTimeDeltaPriming_ByWell <- TimeDeltaPrimingMeans_ByWell %>%
    filter(!is.na(Mean_TimeDeltaPriming)) %>%
    group_by(Peptides, Uniq_Drug_Conc, Well_Name) %>%
    slice_max(Mean_TimeDeltaPriming, n = 1, with_ties = FALSE) %>%
    ungroup() %>%
    rename(Max_TimeDeltaPriming = Mean_TimeDeltaPriming,
           TimeMin_At_Max       = TimeMin);
  
  # Attach Drug / Drug_Conc_nM descriptors (same lookup table used above).
  MaxTimeDeltaPriming_ByWell <- MaxTimeDeltaPriming_ByWell %>%
    left_join(PerturbDescriptors, by = "Uniq_Drug_Conc") %>%
    relocate(Drug, Drug_Conc_nM, .after = Uniq_Drug_Conc);
  
  # Total number of individual cells behind each peptide x perturbation x
  # well (same UniqWellPertObjID logic as above, grouped down to well level).
  CellCounts_ByWell <- TimeResolvedDF_Tumor %>%
    group_by(Peptides, Uniq_Drug_Conc, Well_Name) %>%
    summarise(N_Cells = n_distinct(UniqWellPertObjID), .groups = "drop");
  
  MaxTimeDeltaPriming_ByWell <- MaxTimeDeltaPriming_ByWell %>%
    left_join(CellCounts_ByWell, by = c("Peptides", "Uniq_Drug_Conc", "Well_Name"));
  
  print(paste("Max TimeDeltaPriming (by well) computed for",
              nrow(MaxTimeDeltaPriming_ByWell),
              "peptide x perturbation x well rows"));
  
  MaxTimeDeltaPrimingByWellName <- file.path(DeltaPrimingDir,
                                             paste("OUTPUT_MaxTimeDeltaPriming_ByWell_",
                                                   PlateOfInt, "_", CellOfInt,
                                                   ".csv", sep = ""));
  write.csv(MaxTimeDeltaPriming_ByWell, file = MaxTimeDeltaPrimingByWellName,
            row.names = FALSE);
  print(paste("Saved table:", MaxTimeDeltaPrimingByWellName));
  
  
  # ---- Inter-well replicate correlation of Max TimeDeltaPriming ----
  # For each peptide, correlate Max_TimeDeltaPriming across technical
  # replicate wells (same drug+conc, different Well_Name). Replicate wells
  # are identified by well *column* (last 2 characters of Well_Name, e.g.
  # "02", "03", "04"), since each drug occupies its own row on the plate --
  # mirrors the well-replicate logic used for DeltaPriming50PerAUC further
  # below.
  
  MaxTimeDeltaPriming_ByWell <- MaxTimeDeltaPriming_ByWell %>%
    mutate(WellReplicate = substr(Well_Name, nchar(Well_Name) - 1, nchar(Well_Name)));
  
  AllWellCorr_MaxTimeDP <- data.frame();
  
  for (ThisPeptide in unique(MaxTimeDeltaPriming_ByWell$Peptides)) {
    
    PeptideWellData <- MaxTimeDeltaPriming_ByWell %>%
      filter(Peptides == ThisPeptide);
    
    RepNames <- sort(unique(PeptideWellData$WellReplicate));
    
    # Need at least 2 replicate positions to compute a correlation.
    if (length(RepNames) < 2) {
      print(paste("Max TimeDeltaPriming well-corr SKIP (fewer than 2 replicate positions) -- peptide:",
                  ThisPeptide));
      next;
    }
    
    # Lookup: replicate index -> actual well names observed (for labelling).
    RepToWells <- PeptideWellData %>%
      group_by(WellReplicate) %>%
      summarise(WellsUsed = paste(sort(unique(Well_Name)), collapse = "/"),
                .groups = "drop");
    
    # Pivot wide: rows = perturbations (Uniq_Drug_Conc), columns = replicate index.
    WellWide <- PeptideWellData %>%
      select(Uniq_Drug_Conc, WellReplicate, Max_TimeDeltaPriming) %>%
      pivot_wider(names_from  = WellReplicate,
                  values_from = Max_TimeDeltaPriming,
                  values_fn   = mean);
    
    RepMatrix <- WellWide %>%
      select(all_of(RepNames)) %>%
      as.data.frame();
    
    CompleteRows <- complete.cases(RepMatrix);
    NComplete    <- sum(CompleteRows);
    
    # Need at least 3 perturbations with values in every replicate position.
    if (NComplete < 3) {
      print(paste("Max TimeDeltaPriming well-corr SKIP (fewer than 3 complete perturbations) -- peptide:",
                  ThisPeptide));
      next;
    }
    
    RepMatrix_Complete <- RepMatrix[CompleteRows, , drop = FALSE];
    
    # All pairwise Pearson and Spearman correlations between replicate columns.
    CorrMatrix_Pearson  <- cor(RepMatrix_Complete, method = "pearson",  use = "complete.obs");
    CorrMatrix_Spearman <- cor(RepMatrix_Complete, method = "spearman", use = "complete.obs");
    
    CorrLong <- as.data.frame(as.table(CorrMatrix_Pearson)) %>%
      rename(Replicate_A = Var1, Replicate_B = Var2, Pearson_r = Freq) %>%
      filter(as.character(Replicate_A) < as.character(Replicate_B)) %>%
      left_join(
        as.data.frame(as.table(CorrMatrix_Spearman)) %>%
          rename(Replicate_A = Var1, Replicate_B = Var2, Spearman_rho = Freq),
        by = c("Replicate_A", "Replicate_B")) %>%
      left_join(RepToWells %>% rename(Replicate_A = WellReplicate, Wells_A = WellsUsed),
                by = "Replicate_A") %>%
      left_join(RepToWells %>% rename(Replicate_B = WellReplicate, Wells_B = WellsUsed),
                by = "Replicate_B") %>%
      mutate(Peptides        = ThisPeptide,
             Plate_ID        = PlateOfInt,
             Cell_ID         = CellOfInt,
             N_Perturbations = NComplete,
             .before         = Replicate_A);
    
    AllWellCorr_MaxTimeDP <- rbind(AllWellCorr_MaxTimeDP, CorrLong);
    
    print(paste("Max TimeDeltaPriming well-corr -- peptide:", ThisPeptide,
                "| replicate positions:", paste(RepNames, collapse = ", "),
                "| complete perturbations:", NComplete));
  }
  
  if (nrow(AllWellCorr_MaxTimeDP) > 0) {
    WellCorr_MaxTimeDPName <- file.path(DeltaPrimingDir,
                                        paste("OUTPUT_WellCorr_MaxTimeDeltaPriming_",
                                              PlateOfInt, "_", CellOfInt, ".csv",
                                              sep = ""));
    write.csv(AllWellCorr_MaxTimeDP, file = WellCorr_MaxTimeDPName,
              row.names = FALSE);
    print(paste("Saved table:", WellCorr_MaxTimeDPName));
  } else {
    print("No Max TimeDeltaPriming inter-well correlations could be computed.");
  }
  
  
  # ---- Plot: Max TimeDeltaPriming per perturbation ----
  # One interactive Plotly widget per peptide. One point per perturbation,
  # at its peak Mean_TimeDeltaPriming value; a lollipop line back to zero
  # makes the magnitude easy to read. DMSO is pinned first on the x-axis;
  # all other perturbations are ordered left to right from highest to lowest
  # peak value. Hover text reports the TimeMin at which the peak occurred.
  
  for (ThisPeptide in unique(MaxTimeDeltaPriming$Peptides)) {
    
    MaxDPPlotData <- MaxTimeDeltaPriming %>%
      filter(Peptides == ThisPeptide, !is.na(Max_TimeDeltaPriming));
    if (nrow(MaxDPPlotData) == 0) next;
    
    # X-axis order: DMSO first, then non-DMSO ranked high to low.
    NonDMSO_Rank <- MaxDPPlotData %>%
      filter(Uniq_Drug_Conc != "DMSO") %>%
      arrange(desc(Max_TimeDeltaPriming)) %>%
      pull(Uniq_Drug_Conc);
    PerturbOrder_Max <- c("DMSO", NonDMSO_Rank);
    PerturbOrder_Max <- PerturbOrder_Max[
      PerturbOrder_Max %in% unique(MaxDPPlotData$Uniq_Drug_Conc)];
    
    MaxDPPlotData <- MaxDPPlotData %>%
      mutate(Uniq_Drug_Conc = factor(Uniq_Drug_Conc,
                                     levels = PerturbOrder_Max));
    
    MaxDPPlot <- ggplot(MaxDPPlotData,
                        aes(x = Uniq_Drug_Conc, y = Max_TimeDeltaPriming,
                            colour = Uniq_Drug_Conc,
                            text = paste0("Perturbation: ", Uniq_Drug_Conc,
                                          "<br>Max Time Delta Priming: ",
                                          round(Max_TimeDeltaPriming, 3),
                                          "<br>Time of peak (min): ",
                                          TimeMin_At_Max))) +
      geom_segment(aes(xend = Uniq_Drug_Conc, y = 0,
                       yend = Max_TimeDeltaPriming),
                   linewidth = 0.7) +
      geom_point(size = 3) +
      geom_hline(yintercept = 0, linetype = "dashed", colour = "grey50") +
      theme_classic() +
      theme(axis.text.x    = element_text(angle = 45, hjust = 1),
            text           = element_text(size = 11, family = "sans"),
            legend.position = "none") +
      labs(x     = "Drug Perturbation",
           y     = "Max Time Delta Priming\n(peak of mean curve over time)",
           title = paste("Max Time Delta Priming --", ThisPeptide));
    
    SafePeptide <- gsub("[^A-Za-z0-9._-]", "_", ThisPeptide);
    MaxDPPlotName <- file.path(DeltaPrimingDir,
                               paste("PLOT_MaxTimeDeltaPriming_", SafePeptide,
                                     "_", PlateOfInt, "_", CellOfInt,
                                     ".html", sep = ""));
    saveWidget(ggplotly(MaxDPPlot, tooltip = "text"),
               file = MaxDPPlotName, selfcontained = TRUE);
    print(paste("Saved max time delta priming plot:", MaxDPPlotName));
  }
  
  
  # ---- Line plot: mean Norm_TMRE per perturbation over time ----
  # One interactive Plotly widget per peptide. Mean Norm_TMRE is taken
  # per Uniq_Drug_Conc per TimeMin; each perturbation is one line over time.
  
  # Mean Norm_TMRE per peptide x perturbation x time point.
  NormTMREMeans <- TimeResolvedDF_Tumor %>%
    group_by(Peptides, Uniq_Drug_Conc, TimeMin) %>%
    summarise(Mean_Norm_TMRE = mean(Norm_TMRE, na.rm = TRUE),
              .groups = "drop");
  
  for (ThisPeptide in unique(NormTMREMeans$Peptides)) {
    
    NormTMRELinePlotData <- NormTMREMeans %>%
      filter(Peptides == ThisPeptide,
             !is.na(Mean_Norm_TMRE));
    if (nrow(NormTMRELinePlotData) == 0) next;
    
    NormTMRELinePlot <- ggplot(NormTMRELinePlotData,
                               aes(x = TimeMin, y = Mean_Norm_TMRE,
                                   colour = Uniq_Drug_Conc,
                                   group = Uniq_Drug_Conc)) +
      geom_line() +
      geom_point(size = 1) +
      theme_classic() +
      labs(x = "Time (min)", y = "Mean Normalized TMRE Intensity",
           title = paste("Mean Normalized TMRE Intensity over time --",
                         ThisPeptide),
           colour = "Perturbation");
    
    NormTMRELinePlotly <- ggplotly(NormTMRELinePlot);
    
    SafePeptide <- gsub("[^A-Za-z0-9._-]", "_", ThisPeptide);
    NormTMRELinePlotName <- file.path(DeltaPrimingDir,
                                      paste("PLOT_NormTMRE_Line_", SafePeptide,
                                            "_", PlateOfInt, "_", CellOfInt,
                                            ".html", sep = ""));
    saveWidget(NormTMRELinePlotly, file = NormTMRELinePlotName,
               selfcontained = TRUE);
    print(paste("Saved Norm_TMRE line plot widget:", NormTMRELinePlotName));
  }
  
  
  # ---- Animated GIF: Norm_TMRE per cell over time, by perturbation ----
  # GIF generation has been moved to a separate script: MakeNormTMRE_GIFs.R
  # Run that script after this one to produce the animated GIFs.
  # It reads the same FileList and output folders used here.
  
  
  # ---- DMSO threshold: first time mean Norm_TMRE drops below 0.9 ----
  DMSO_Means <- TimeResolvedDF_Tumor %>%
    filter(Drug == "DMSO", !is.na(Norm_TMRE)) %>%
    group_by(TimeMin) %>%
    summarise(Mean_Norm_TMRE = mean(Norm_TMRE, na.rm = TRUE),
              .groups = "drop") %>%
    arrange(TimeMin);
  
  DMSO_Below <- DMSO_Means %>%
    filter(Mean_Norm_TMRE < 0.9);
  
  if (nrow(DMSO_Below) > 0) {
    DMSO_Threshold_Time <- min(DMSO_Below$TimeMin);
    print(paste("DMSO mean Norm_TMRE first drops below 0.9 at TimeMin =",
                DMSO_Threshold_Time));
  } else {
    DMSO_Threshold_Time <- NA;
    print("DMSO mean Norm_TMRE never drops below 0.9 in this dataset");
  }
  
  
  # ---- Delta Priming at DMSO threshold time ----
  # Delta Priming = mean Norm_TMRE of DMSO - Norm_TMRE of each drug-treated cell
  # computed at DMSO_Threshold_Time only.
  
  if (!is.na(DMSO_Threshold_Time)) {
    
    # Mean DMSO Norm_TMRE at the threshold time point.
    DMSO_Mean_At_Threshold <- DMSO_Means %>%
      filter(TimeMin == DMSO_Threshold_Time) %>%
      pull(Mean_Norm_TMRE);
    
    # Single-cell Norm_TMRE for all non-DMSO drugs at the threshold time.
    DeltaPriming_At_Threshold_DF <- TimeResolvedDF_Tumor %>%
      filter(TimeMin == DMSO_Threshold_Time,
             Drug    != "DMSO",
             !is.na(Norm_TMRE)) %>%
      mutate(DMSO_Mean_Norm_TMRE     = DMSO_Mean_At_Threshold,
             DeltaPriming_Threshold  = DMSO_Mean_At_Threshold - Norm_TMRE);
    
    print(paste("Delta Priming at threshold time computed for",
                nrow(DeltaPriming_At_Threshold_DF), "cells"));
    
    # X-axis order: perturbations alphabetically.
    DrugOrder_DP <- sort(unique(DeltaPriming_At_Threshold_DF$Uniq_Drug_Conc));
    DeltaPriming_At_Threshold_DF$Uniq_Drug_Conc <-
      factor(DeltaPriming_At_Threshold_DF$Uniq_Drug_Conc,
             levels = DrugOrder_DP);
    
    # Per-perturbation mean for the crossbar overlay.
    DP_Threshold_Means <- DeltaPriming_At_Threshold_DF %>%
      group_by(Uniq_Drug_Conc) %>%
      summarise(Mean_DeltaPriming = mean(DeltaPriming_Threshold, na.rm = TRUE),
                .groups = "drop");
    
    for (ThisPeptide in unique(DeltaPriming_At_Threshold_DF$Peptides)) {
      
      DP_PlotData <- DeltaPriming_At_Threshold_DF %>%
        filter(Peptides == ThisPeptide);
      if (nrow(DP_PlotData) == 0) next;
      
      DP_MeanData <- DP_Threshold_Means %>%
        filter(Uniq_Drug_Conc %in% unique(DP_PlotData$Uniq_Drug_Conc));
      
      DP_ThresholdPlot <- ggplot(DP_PlotData,
                                 aes(x = Uniq_Drug_Conc,
                                     y = DeltaPriming_Threshold,
                                     colour = Uniq_Drug_Conc)) +
        geom_quasirandom(width = 0.3, size = 0.8, alpha = 0.5) +
        geom_crossbar(data = DP_MeanData,
                      aes(x = Uniq_Drug_Conc,
                          y = Mean_DeltaPriming,
                          ymin = Mean_DeltaPriming,
                          ymax = Mean_DeltaPriming),
                      colour = "black", width = 0.5, linewidth = 0.7) +
        geom_hline(yintercept = 0, linetype = "dashed", colour = "grey50") +
        theme_classic() +
        theme(axis.text.x   = element_text(angle = 45, hjust = 1),
              text          = element_text(size = 11, family = "sans"),
              legend.position = "none") +
        labs(x     = "Drug Perturbation",
             y     = "Delta Priming (DMSO mean - Drug)",
             title = paste("Delta Priming at DMSO Threshold Time (",
                           DMSO_Threshold_Time, "min ) --", ThisPeptide));
      
      SafePeptide <- gsub("[^A-Za-z0-9._-]", "_", ThisPeptide);
      DP_PlotName <- file.path(DeltaPrimingDir,
                               paste("PLOT_DeltaPriming_Threshold_", SafePeptide,
                                     "_", PlateOfInt, "_", CellOfInt, ".html",
                                     sep = ""));
      saveWidget(ggplotly(DP_ThresholdPlot),
                 file = DP_PlotName, selfcontained = TRUE);
      print(paste("Saved delta priming threshold plot:", DP_PlotName));
    }
    
  } else {
    DeltaPriming_At_Threshold_DF <- data.frame();
    print("Skipping delta priming threshold plot: DMSO_Threshold_Time is NA");
  }
  
  
  # ---- 50Per_AUC Delta Priming analysis ----
  # (1) Find first time DMSO mean Norm_TMRE drops below 0.5.
  # (2) For each individual cell, compute AUC of Norm_TMRE vs time from t=0
  #     up to and including that time point (trapezoidal rule).
  # (3) Compute DMSO_50Per_AUC_Mean = mean AUC across all DMSO cells.
  # (4) DeltaPriming50PerAUC = DMSO_50Per_AUC_Mean - cell's own 50Per_AUC.
  # (5) Store in AUC_DeltaPriming_DF; plot per peptide.
  
  # NOTE: UniqWellPertObjID is the column that uniquely identifies a single
  # cell across time points.  If this ever changes, update CellIDCol below.
  CellIDCol <- "UniqWellPertObjID";
  
  # (1) First time DMSO mean Norm_TMRE drops below 0.5.
  DMSO_Means_05 <- TimeResolvedDF_Tumor %>%
    filter(Drug == "DMSO", !is.na(Norm_TMRE)) %>%
    group_by(TimeMin) %>%
    summarise(Mean_Norm_TMRE = mean(Norm_TMRE, na.rm = TRUE),
              .groups = "drop") %>%
    arrange(TimeMin);
  
  DMSO_Below_05 <- DMSO_Means_05 %>% filter(Mean_Norm_TMRE < 0.5);
  
  if (nrow(DMSO_Below_05) > 0) {
    
    DMSO_50Per_Time <- min(DMSO_Below_05$TimeMin);
    print(paste("DMSO mean Norm_TMRE first drops below 0.5 at TimeMin =",
                DMSO_50Per_Time));
    
    # Restrict data to time points up to and including DMSO_50Per_Time.
    AUC_InputData <- TimeResolvedDF_Tumor %>%
      filter(TimeMin <= DMSO_50Per_Time, !is.na(Norm_TMRE));
    
    # (2) Per-cell AUC using the trapezoidal rule (pracma::trapz).
    #     Group by the cell ID column + treatment descriptors + peptide so
    #     each cell gets its own AUC value.
    #     Well_Name and UniqCellPertID are included so they flow through to
    #     AUC_DeltaPriming_DF for the inter-well replicate correlation analysis.
    AUC_PerCell <- AUC_InputData %>%
      group_by(across(all_of(c(CellIDCol, "Peptides", "Drug",
                               "Drug_Conc_nM", "Uniq_Drug_Conc",
                               "Well_Name", "UniqCellPertID")))) %>%
      arrange(TimeMin, .by_group = TRUE) %>%
      summarise(Fifty_Per_AUC = sum(diff(TimeMin) * (head(Norm_TMRE, -1) + tail(Norm_TMRE, -1)) / 2),
                N_Timepoints  = n(),
                .groups = "drop");
    
    # (3) DMSO mean AUC per peptide.
    DMSO_AUC_Mean <- AUC_PerCell %>%
      filter(Drug == "DMSO") %>%
      group_by(Peptides) %>%
      summarise(DMSO_50Per_AUC_Mean = mean(Fifty_Per_AUC, na.rm = TRUE),
                .groups = "drop");
    
    # (4) Join DMSO mean back and compute DeltaPriming50PerAUC.
    AUC_DeltaPriming_DF <- AUC_PerCell %>%
      left_join(DMSO_AUC_Mean, by = "Peptides") %>%
      mutate(DeltaPriming50PerAUC = DMSO_50Per_AUC_Mean - Fifty_Per_AUC);
    
    print(paste("50Per AUC Delta Priming computed for",
                nrow(AUC_DeltaPriming_DF), "cells"));
    
    # (5) Plot: one interactive HTML per peptide.
    #     X = drug perturbation, Y = DeltaPriming50PerAUC, dots = single cells,
    #     black crossbar = mean per perturbation.
    for (ThisPeptide in unique(AUC_DeltaPriming_DF$Peptides)) {
      
      AUC_PlotData <- AUC_DeltaPriming_DF %>%
        filter(Peptides == ThisPeptide, !is.na(DeltaPriming50PerAUC));
      if (nrow(AUC_PlotData) == 0) next;
      
      # X-axis order: DMSO first, then non-DMSO alphabetically.
      NonDMSO_AUC <- sort(unique(
        AUC_PlotData$Uniq_Drug_Conc[AUC_PlotData$Drug != "DMSO"]));
      DrugOrder_AUC <- c(
        grep("^DMSO", unique(AUC_PlotData$Uniq_Drug_Conc), value = TRUE),
        NonDMSO_AUC);
      DrugOrder_AUC <- DrugOrder_AUC[
        DrugOrder_AUC %in% unique(AUC_PlotData$Uniq_Drug_Conc)];
      AUC_PlotData$Uniq_Drug_Conc <- factor(AUC_PlotData$Uniq_Drug_Conc,
                                            levels = DrugOrder_AUC);
      
      AUC_MeanData <- AUC_PlotData %>%
        group_by(Uniq_Drug_Conc) %>%
        summarise(Mean_DP_AUC = mean(DeltaPriming50PerAUC, na.rm = TRUE),
                  .groups = "drop");
      
      AUC_DeltaPlot <- ggplot(AUC_PlotData,
                              aes(x = Uniq_Drug_Conc,
                                  y = DeltaPriming50PerAUC,
                                  colour = Uniq_Drug_Conc)) +
        geom_quasirandom(width = 0.3, size = 0.8, alpha = 0.5) +
        geom_crossbar(data = AUC_MeanData,
                      aes(x    = Uniq_Drug_Conc,
                          y    = Mean_DP_AUC,
                          ymin = Mean_DP_AUC,
                          ymax = Mean_DP_AUC),
                      colour = "black", width = 0.5, linewidth = 0.7) +
        geom_hline(yintercept = 0, linetype = "dashed", colour = "grey50") +
        theme_classic() +
        theme(axis.text.x    = element_text(angle = 45, hjust = 1),
              text           = element_text(size = 11, family = "sans"),
              legend.position = "none") +
        labs(x     = "Drug Perturbation",
             y     = "Delta Priming 50% AUC\n(DMSO mean AUC - Cell AUC)",
             title = paste("Delta Priming 50% AUC -- ", ThisPeptide,
                           "\n(AUC computed 0 to", DMSO_50Per_Time, "min)"));
      
      SafePeptide <- gsub("[^A-Za-z0-9._-]", "_", ThisPeptide);
      AUC_PlotName <- file.path(DeltaPrimingDir,
                                paste("PLOT_DeltaPriming50PerAUC_", SafePeptide,
                                      "_", PlateOfInt, "_", CellOfInt,
                                      ".html", sep = ""));
      saveWidget(ggplotly(AUC_DeltaPlot),
                 file = AUC_PlotName, selfcontained = TRUE);
      print(paste("Saved 50Per AUC delta priming plot:", AUC_PlotName));
    }
    
  } else {
    DMSO_50Per_Time        <- NA;
    AUC_DeltaPriming_DF    <- data.frame();
    print("DMSO mean Norm_TMRE never drops below 0.5; skipping 50Per_AUC analysis");
  }
  
  
  # ---- Combined summary: mean DeltaPriming & mean DeltaPriming50PerAUC ----
  # One row per Peptides x UniquePerturb, with:
  #   Mean_DeltaPriming        -- mean of the object-level DeltaPriming
  #                                (ObjectSummaryDF_Tumor$DeltaPriming)
  #   Mean_DeltaPriming50PerAUC -- mean of DeltaPriming50PerAUC
  #                                (AUC_DeltaPriming_DF$DeltaPriming50PerAUC)
  # The two metrics come from different cell-level tables, so each mean is
  # computed separately, then full-joined on Peptides + UniquePerturb so a
  # perturbation present in only one table still appears (with NA for the
  # other column) rather than being silently dropped.
  #
  # NOTE: UniquePerturb exists natively on TimeResolvedDF_Tumor, but the
  # AUC_PerCell group_by (above) does not include it, so it does not survive
  # into AUC_DeltaPriming_DF. It is re-attached below via a lookup keyed on
  # Uniq_Drug_Conc (which AUC_DeltaPriming_DF does retain) before grouping.
  
  MeanDeltaPriming_ByDrug <- ObjectSummaryDF_Tumor %>%
    filter(!is.na(DeltaPriming)) %>%
    group_by(Peptides, UniquePerturb) %>%
    summarise(Mean_DeltaPriming = mean(DeltaPriming, na.rm = TRUE),
              .groups = "drop");
  
  if (nrow(AUC_DeltaPriming_DF) > 0) {
    
    # Lookup to recover UniquePerturb on the AUC table (see NOTE above).
    UniquePerturb_Lookup <- TimeResolvedDF_Tumor %>%
      distinct(Uniq_Drug_Conc, UniquePerturb);
    
    MeanDeltaPriming50PerAUC_ByDrug <- AUC_DeltaPriming_DF %>%
      filter(!is.na(DeltaPriming50PerAUC)) %>%
      left_join(UniquePerturb_Lookup, by = "Uniq_Drug_Conc") %>%
      group_by(Peptides, UniquePerturb) %>%
      summarise(Mean_DeltaPriming50PerAUC = mean(DeltaPriming50PerAUC, na.rm = TRUE),
                .groups = "drop");
  } else {
    MeanDeltaPriming50PerAUC_ByDrug <- data.frame(
      Peptides = character(), UniquePerturb = character(),
      Mean_DeltaPriming50PerAUC = numeric());
  }
  
  MeanDeltaPriming_Combined <- MeanDeltaPriming_ByDrug %>%
    full_join(MeanDeltaPriming50PerAUC_ByDrug,
              by = c("Peptides", "UniquePerturb"));
  
  # Attach Drug / Drug_Conc_nM descriptors for a more readable table.
  PerturbDescriptors_ByUniquePerturb <- TimeResolvedDF_Tumor %>%
    distinct(UniquePerturb, Drug, Drug_Conc_nM);
  
  MeanDeltaPriming_Combined <- MeanDeltaPriming_Combined %>%
    left_join(PerturbDescriptors_ByUniquePerturb, by = "UniquePerturb") %>%
    relocate(Drug, Drug_Conc_nM, .after = UniquePerturb) %>%
    arrange(Peptides, UniquePerturb);
  
  print(paste("Mean DeltaPriming / DeltaPriming50PerAUC summarised for",
              nrow(MeanDeltaPriming_Combined), "peptide x perturbation rows"));
  
  MeanDeltaPriming_CombinedName <- file.path(DeltaPrimingDir,
                                             paste("OUTPUT_MeanDeltaPriming_Combined_",
                                                   PlateOfInt, "_", CellOfInt,
                                                   ".csv", sep = ""));
  write.csv(MeanDeltaPriming_Combined, file = MeanDeltaPriming_CombinedName,
            row.names = FALSE);
  print(paste("Saved table:", MeanDeltaPriming_CombinedName));
  
  
  
  # ---- Inter-well replicate correlation of DeltaPriming50PerAUC ----
  # For each peptide, assess how consistently DeltaPriming50PerAUC is
  # reproduced across technical replicate wells (same drug+conc, different
  # Well_Name).
  #
  # Plate layout note: each drug occupies one row of the 96-well plate, and
  # the replicate wells are the columns within that row (e.g. B02/B03/B04
  # for one drug, C02/C03/C04 for another). Because each drug is in its own
  # row, pivoting on the full Well_Name produces a wide table where every
  # perturbation has values in only its 3 columns and NAs everywhere else --
  # yielding zero complete rows and making correlation impossible.
  #
  # The correct approach is to use the well column number (last 2 characters
  # of Well_Name, e.g. "02", "03", "04") as the replicate index. This gives
  # one column per replicate position, with one row per perturbation
  # (UniqCellPertID), so all perturbations contribute to the correlation.
  #
  # Strategy:
  #   (a) Compute mean DeltaPriming50PerAUC per well per perturbation per
  #       peptide (one number per well, summarising all cells in that well).
  #   (b) Extract the replicate index (last 2 chars of Well_Name) and also
  #       record the actual well names used for each replicate so outputs are
  #       interpretable.
  #   (c) Pivot wide: rows = perturbations (UniqCellPertID), columns =
  #       replicate index ("02", "03", "04", ...).
  #   (d) Compute all pairwise Pearson correlations between replicate columns.
  #   (e) Save a tidy CSV and a heatmap + scatter plots per peptide.
  #
  # Requires: AUC_DeltaPriming_DF with Well_Name and UniqCellPertID columns.
  # Only runs when the 50Per AUC block above succeeded (nrow > 0).
  
  if (exists("AUC_DeltaPriming_DF") && nrow(AUC_DeltaPriming_DF) > 0 &&
      all(c("Well_Name", "UniqCellPertID") %in% names(AUC_DeltaPriming_DF))) {
    
    # (a) Mean DeltaPriming50PerAUC per well x perturbation x peptide.
    #     Drug is included so it is available for the CV summary below.
    WellMeans_AUC <- AUC_DeltaPriming_DF %>%
      filter(!is.na(DeltaPriming50PerAUC)) %>%
      group_by(Peptides, UniqCellPertID, Uniq_Drug_Conc, Drug, Well_Name) %>%
      summarise(Mean_DP_AUC_Well = mean(DeltaPriming50PerAUC, na.rm = TRUE),
                N_Cells_Well     = sum(!is.na(DeltaPriming50PerAUC)),
                .groups = "drop");
    
    # (b) Extract the replicate index from the well name.
    #     Convention: Well_Name is like "B02", "C04"; last 2 characters are
    #     the column number and serve as the replicate identifier.
    WellMeans_AUC <- WellMeans_AUC %>%
      mutate(WellReplicate = substr(Well_Name, nchar(Well_Name) - 1, nchar(Well_Name)));
    
    # ---- CV of DeltaPriming50PerAUC across replicate wells ----
    # For each perturbation x peptide, compute the CV across the per-well means.
    # CV = (SD of well means / mean of well means) x 100.
    # Flags perturbations where replicate wells are inconsistent.
    #
    # Note: CV is unreliable when the mean is near zero (expected for DMSO
    # since DeltaPriming50PerAUC is defined relative to the DMSO baseline).
    # A flag column marks those rows for cautious interpretation.
    
    WellCV_AUC <- WellMeans_AUC %>%
      group_by(Peptides, UniqCellPertID, Uniq_Drug_Conc, Drug) %>%
      summarise(
        N_Wells          = n(),
        Mean_Across_Wells = mean(Mean_DP_AUC_Well, na.rm = TRUE),
        SD_Across_Wells   = sd(Mean_DP_AUC_Well,   na.rm = TRUE),
        CV_Pct            = ifelse(
          abs(mean(Mean_DP_AUC_Well, na.rm = TRUE)) > 0,
          (sd(Mean_DP_AUC_Well, na.rm = TRUE) /
             abs(mean(Mean_DP_AUC_Well, na.rm = TRUE))) * 100,
          NA_real_),
        NearZero_Mean     = abs(mean(Mean_DP_AUC_Well, na.rm = TRUE)) <= 1,
        Plate_ID          = PlateOfInt,
        Cell_ID           = CellOfInt,
        .groups = "drop"
      ) %>%
      arrange(Peptides, CV_Pct);
    
    # Save one CSV per plate/cell containing CV for all peptides.
    WellCV_Name <- file.path(DeltaPrimingDir,
                             paste("OUTPUT_WellCV_DP50AUC_",
                                   PlateOfInt, "_", CellOfInt, ".csv",
                                   sep = ""));
    write.csv(WellCV_AUC, file = WellCV_Name, row.names = FALSE);
    print(paste("Saved per-perturbation CV table:", WellCV_Name));
    
    # Flag any perturbations with CV > 15% (excluding near-zero means).
    HighCV <- WellCV_AUC %>%
      filter(!NearZero_Mean, !is.na(CV_Pct), CV_Pct > 15);
    if (nrow(HighCV) > 0) {
      print(paste("WARNING -- high CV (>15%) perturbations:"));
      print(HighCV %>% select(Peptides, Uniq_Drug_Conc, Mean_Across_Wells,
                              SD_Across_Wells, CV_Pct));
    } else {
      print("All perturbations have CV <= 15% (or near-zero mean excluded).");
    }
    
    # Collectors for pairwise results across all peptides.
    AllWellCorr_AUC <- data.frame();
    AllBA_AUC       <- data.frame();
    
    for (ThisPeptide in unique(WellMeans_AUC$Peptides)) {
      
      PeptideWellData <- WellMeans_AUC %>%
        filter(Peptides == ThisPeptide);
      
      RepNames <- sort(unique(PeptideWellData$WellReplicate));
      
      # Need at least 2 replicate positions to compute a correlation.
      if (length(RepNames) < 2) {
        print(paste("Inter-well corr SKIP (fewer than 2 replicate positions) -- peptide:",
                    ThisPeptide));
        next;
      }
      
      # Build a lookup: replicate index -> actual well names observed, for
      # use in axis labels and hover text.
      RepToWells <- PeptideWellData %>%
        group_by(WellReplicate) %>%
        summarise(WellsUsed = paste(sort(unique(Well_Name)), collapse = "/"),
                  .groups = "drop");
      RepLabel <- setNames(
        paste0(RepToWells$WellReplicate, " (", RepToWells$WellsUsed, ")"),
        RepToWells$WellReplicate);
      
      # (c) Pivot wide: rows = perturbations, columns = replicate index.
      WellWide <- PeptideWellData %>%
        select(UniqCellPertID, Uniq_Drug_Conc, WellReplicate, Mean_DP_AUC_Well) %>%
        pivot_wider(names_from  = WellReplicate,
                    values_from = Mean_DP_AUC_Well,
                    values_fn   = mean);
      
      # Keep only perturbations present in ALL replicate positions.
      RepMatrix <- WellWide %>%
        select(all_of(RepNames)) %>%
        as.data.frame();
      
      CompleteRows  <- complete.cases(RepMatrix);
      NComplete     <- sum(CompleteRows);
      
      if (NComplete < 3) {
        print(paste("Inter-well corr SKIP (fewer than 3 complete perturbations) -- peptide:",
                    ThisPeptide));
        next;
      }
      
      RepMatrix_Complete <- RepMatrix[CompleteRows, , drop = FALSE];
      PerturbLabels      <- WellWide$Uniq_Drug_Conc[CompleteRows];
      PerturbIDs         <- WellWide$UniqCellPertID[CompleteRows];
      
      print(paste("Inter-well correlation -- peptide:", ThisPeptide,
                  "| replicate positions:", paste(RepNames, collapse = ", "),
                  "| complete perturbations:", NComplete));
      
      # (d) All pairwise Pearson correlations between replicate columns.
      CorrMatrix <- cor(RepMatrix_Complete, method = "pearson", use = "complete.obs");
      
      # Tidy the correlation matrix into long form for the CSV, and annotate
      # with the actual well names that correspond to each replicate index.
      CorrLong <- as.data.frame(as.table(CorrMatrix)) %>%
        rename(Replicate_A = Var1, Replicate_B = Var2, Pearson_r = Freq) %>%
        filter(as.character(Replicate_A) < as.character(Replicate_B)) %>%
        left_join(RepToWells %>% rename(Replicate_A = WellReplicate,
                                        Wells_A      = WellsUsed),
                  by = "Replicate_A") %>%
        left_join(RepToWells %>% rename(Replicate_B = WellReplicate,
                                        Wells_B      = WellsUsed),
                  by = "Replicate_B") %>%
        mutate(Peptides        = ThisPeptide,
               Plate_ID        = PlateOfInt,
               Cell_ID         = CellOfInt,
               N_Perturbations = NComplete,
               .before         = Replicate_A);
      
      AllWellCorr_AUC <- rbind(AllWellCorr_AUC, CorrLong);
      
      # (e-i) Save the tidy correlation table for this peptide.
      SafePeptide <- gsub("[^A-Za-z0-9._-]", "_", ThisPeptide);
      CorrCSVName <- file.path(DeltaPrimingDir,
                               paste("OUTPUT_WellCorr_DP50AUC_", SafePeptide,
                                     "_", PlateOfInt, "_", CellOfInt, ".csv",
                                     sep = ""));
      write.csv(CorrLong, file = CorrCSVName, row.names = FALSE);
      print(paste("Saved inter-well correlation table:", CorrCSVName));
      
      # (e-ii) Heatmap of the correlation matrix.
      #        Axes labelled with replicate index + actual well names.
      #        Colour scale anchored at -1 / 0 / +1 for cross-plate comparability.
      CorrHeatDF <- as.data.frame(as.table(CorrMatrix)) %>%
        rename(Replicate_A = Var1, Replicate_B = Var2, Pearson_r = Freq) %>%
        mutate(Label_A = RepLabel[as.character(Replicate_A)],
               Label_B = RepLabel[as.character(Replicate_B)]);
      
      # Fix factor levels so axes are ordered by replicate index.
      CorrHeatDF$Label_A <- factor(CorrHeatDF$Label_A,
                                   levels = RepLabel[RepNames]);
      CorrHeatDF$Label_B <- factor(CorrHeatDF$Label_B,
                                   levels = RepLabel[RepNames]);
      
      CorrHeatPlot <- ggplot(CorrHeatDF,
                             aes(x = Label_A, y = Label_B, fill = Pearson_r,
                                 text = paste0("Replicate A: ", Label_A,
                                               "<br>Replicate B: ", Label_B,
                                               "<br>Pearson r: ",
                                               round(Pearson_r, 3)))) +
        geom_tile(colour = "white", linewidth = 0.4) +
        geom_text(aes(label = round(Pearson_r, 2)),
                  size = 3, colour = "black") +
        scale_fill_gradient2(low      = "#d73027",
                             mid      = "#ffffbf",
                             high     = "#1a9850",
                             midpoint = 0,
                             limits   = c(-1, 1),
                             name     = "Pearson r") +
        theme_classic() +
        theme(axis.text.x    = element_text(angle = 45, hjust = 1),
              text           = element_text(size = 11, family = "sans")) +
        labs(x     = "Replicate",
             y     = "Replicate",
             title = paste("Inter-well replicate correlation (DeltaPriming 50% AUC) --",
                           ThisPeptide,
                           "\n(", NComplete, "perturbations, Pearson r)"));
      
      CorrHeatName <- file.path(DeltaPrimingDir,
                                paste("PLOT_WellCorr_DP50AUC_", SafePeptide,
                                      "_", PlateOfInt, "_", CellOfInt, ".html",
                                      sep = ""));
      saveWidget(ggplotly(CorrHeatPlot, tooltip = "text"),
                 file = CorrHeatName, selfcontained = TRUE);
      print(paste("Saved inter-well correlation heatmap:", CorrHeatName));
      
      # (e-iii) Scatter plot for every replicate pair; each point = one
      #         perturbation (UniqCellPertID), labelled by Uniq_Drug_Conc.
      for (ri in seq_along(RepNames)) {
        for (rj in seq_along(RepNames)) {
          if (rj <= ri) next;   # upper triangle only
          
          RepA <- RepNames[ri];
          RepB <- RepNames[rj];
          
          ScatterDF <- data.frame(
            UniqCellPertID = PerturbIDs,
            Uniq_Drug_Conc = PerturbLabels,
            X              = RepMatrix_Complete[[RepA]],
            Y              = RepMatrix_Complete[[RepB]]
          );
          
          PairR    <- CorrMatrix[RepA, RepB];
          LabelA   <- RepLabel[RepA];
          LabelB   <- RepLabel[RepB];
          
          ScatterPlot <- ggplot(ScatterDF,
                                aes(x = X, y = Y,
                                    text = paste0("Perturbation: ", Uniq_Drug_Conc,
                                                  "<br>", LabelA, ": ", round(X, 3),
                                                  "<br>", LabelB, ": ", round(Y, 3)))) +
            geom_point(size = 2, alpha = 0.8, colour = "#2166ac") +
            geom_abline(slope = 1, intercept = 0,
                        linetype = "dashed", colour = "grey50") +
            geom_smooth(method = "lm", se = TRUE,
                        colour = "#d73027", linewidth = 0.8) +
            theme_classic() +
            theme(text = element_text(size = 11, family = "sans")) +
            labs(x     = paste("Mean DeltaPriming50AUC --", LabelA),
                 y     = paste("Mean DeltaPriming50AUC --", LabelB),
                 title = paste("Replicate correlation:", LabelA, "vs", LabelB,
                               "\n", ThisPeptide,
                               "  Pearson r =", round(PairR, 3),
                               "  n =", NComplete, "perturbations"));
          
          ScatterName <- file.path(DeltaPrimingDir,
                                   paste("PLOT_WellCorr_Scatter_", SafePeptide,
                                         "_Rep", RepA, "_vs_Rep", RepB,
                                         "_", PlateOfInt, "_", CellOfInt,
                                         ".html", sep = ""));
          saveWidget(ggplotly(ScatterPlot, tooltip = "text"),
                     file = ScatterName, selfcontained = TRUE);
          print(paste("Saved well-pair scatter:", ScatterName));
          
          # ---- Bland-Altman plot for this replicate pair ----
          # Difference (A - B) vs mean ((A + B) / 2).
          # Each point = one perturbation (drug+conc).
          # Three reference lines: bias (mean difference), and upper/lower
          # limits of agreement (bias +/- 1.96 * SD of differences).
          # A proportional bias check (linear regression of diff ~ mean) is
          # also run; a significant slope flags disagreement that worsens at
          # higher response values.
          
          ScatterDF$BA_Mean <- (ScatterDF$X + ScatterDF$Y) / 2;
          ScatterDF$BA_Diff <- ScatterDF$X - ScatterDF$Y;
          
          BA_Bias  <- mean(ScatterDF$BA_Diff, na.rm = TRUE);
          BA_SD    <- sd(ScatterDF$BA_Diff,   na.rm = TRUE);
          BA_Upper <- BA_Bias + 1.96 * BA_SD;
          BA_Lower <- BA_Bias - 1.96 * BA_SD;
          
          # Proportional bias: regress difference on mean.
          BA_LM      <- lm(BA_Diff ~ BA_Mean, data = ScatterDF);
          BA_LM_Sum  <- summary(BA_LM);
          BA_Slope   <- coef(BA_LM)[["BA_Mean"]];
          BA_Slope_P <- coef(BA_LM_Sum)["BA_Mean", "Pr(>|t|)"];
          
          # Collect summary statistics for the combined CSV.
          BA_Row <- data.frame(
            Plate_ID          = PlateOfInt,
            Cell_ID           = CellOfInt,
            Peptides          = ThisPeptide,
            Replicate_A       = RepA,
            Wells_A           = RepToWells$WellsUsed[RepToWells$WellReplicate == RepA],
            Replicate_B       = RepB,
            Wells_B           = RepToWells$WellsUsed[RepToWells$WellReplicate == RepB],
            N_Perturbations   = NComplete,
            Bias              = round(BA_Bias,  4),
            SD_Diff           = round(BA_SD,    4),
            LoA_Upper         = round(BA_Upper, 4),
            LoA_Lower         = round(BA_Lower, 4),
            Prop_Bias_Slope   = round(BA_Slope,   4),
            Prop_Bias_P       = round(BA_Slope_P, 4),
            Prop_Bias_Flag    = BA_Slope_P < 0.05
          );
          AllBA_AUC <- rbind(AllBA_AUC, BA_Row);
          
          # Annotation text for the plot.
          BA_Annot <- paste0(
            "Bias = ",      round(BA_Bias,  3),
            "  SD = ",      round(BA_SD,    3),
            "  LoA: [",     round(BA_Lower, 3), ", ", round(BA_Upper, 3), "]",
            if (BA_Slope_P < 0.05)
              paste0("  \u26a0 Proportional bias (slope=", round(BA_Slope, 3),
                     ", p=", round(BA_Slope_P, 3), ")")
            else ""
          );
          
          BA_Plot <- ggplot(ScatterDF,
                            aes(x = BA_Mean, y = BA_Diff,
                                text = paste0("Perturbation: ", Uniq_Drug_Conc,
                                              "<br>Mean: ", round(BA_Mean, 3),
                                              "<br>Diff (A-B): ", round(BA_Diff, 3)))) +
            geom_point(size = 2, alpha = 0.8, colour = "#2166ac") +
            geom_hline(yintercept = BA_Bias,  colour = "black",
                       linewidth = 0.8) +
            geom_hline(yintercept = BA_Upper, colour = "#d73027",
                       linetype = "dashed", linewidth = 0.7) +
            geom_hline(yintercept = BA_Lower, colour = "#d73027",
                       linetype = "dashed", linewidth = 0.7) +
            geom_hline(yintercept = 0, colour = "grey50",
                       linetype = "dotted", linewidth = 0.5) +
            annotate("text", x = -Inf, y = BA_Upper,
                     label = paste("  +1.96 SD:", round(BA_Upper, 2)),
                     hjust = 0, vjust = -0.4, size = 3, colour = "#d73027") +
            annotate("text", x = -Inf, y = BA_Bias,
                     label = paste("  Bias:", round(BA_Bias, 2)),
                     hjust = 0, vjust = -0.4, size = 3, colour = "black") +
            annotate("text", x = -Inf, y = BA_Lower,
                     label = paste("  -1.96 SD:", round(BA_Lower, 2)),
                     hjust = 0, vjust = 1.2,  size = 3, colour = "#d73027") +
            theme_classic() +
            theme(text = element_text(size = 11, family = "sans")) +
            labs(x     = paste("Mean of", LabelA, "and", LabelB),
                 y     = paste("Difference (", LabelA, "minus", LabelB, ")"),
                 title = paste("Bland-Altman:", LabelA, "vs", LabelB,
                               "\n", ThisPeptide),
                 subtitle = BA_Annot);
          
          BA_Name <- file.path(DeltaPrimingDir,
                               paste("PLOT_BlandAltman_", SafePeptide,
                                     "_Rep", RepA, "_vs_Rep", RepB,
                                     "_", PlateOfInt, "_", CellOfInt,
                                     ".html", sep = ""));
          saveWidget(ggplotly(BA_Plot, tooltip = "text"),
                     file = BA_Name, selfcontained = TRUE);
          print(paste("Saved Bland-Altman plot:", BA_Name));
        }
      }
      
    } # end loop over peptides
    
    # Write a single combined correlation table for the whole plate/cell.
    if (nrow(AllWellCorr_AUC) > 0) {
      AllCorrName <- file.path(DeltaPrimingDir,
                               paste("OUTPUT_WellCorr_DP50AUC_AllPeptides_",
                                     PlateOfInt, "_", CellOfInt, ".csv",
                                     sep = ""));
      write.csv(AllWellCorr_AUC, file = AllCorrName, row.names = FALSE);
      print(paste("Saved combined inter-well correlation table:", AllCorrName));
    }
    
    # Write a single combined Bland-Altman summary table for the whole plate/cell.
    if (nrow(AllBA_AUC) > 0) {
      AllBA_Name <- file.path(DeltaPrimingDir,
                              paste("OUTPUT_BlandAltman_DP50AUC_AllPeptides_",
                                    PlateOfInt, "_", CellOfInt, ".csv",
                                    sep = ""));
      write.csv(AllBA_AUC, file = AllBA_Name, row.names = FALSE);
      print(paste("Saved combined Bland-Altman summary table:", AllBA_Name));
    }
    
  } else {
    print("Inter-well correlation skipped: AUC_DeltaPriming_DF unavailable or missing Well_Name / UniqCellPertID columns.");
  }
  
  
  ##### END PROCESSING FOR THIS FILE
  
} # end loop over files
```
