## Supplementary material for "Ramp-up dynamic BH3 profiling expands rapid functional drug testing to solid tumor core biopsies": ZIP of RUDBP pipeline: CyCIF_CopyFile_V3.R

```
## The point of this file is to 
## (1)copy the files from the server to the current computer
## (2)remove the files that are not of interest
## (3)rename the files so that imagej can perform a background subtraction, and so cell profiler can recognize the files
##install.packages('R.utils')
##
## ---------------------------------------------------------------------------
## KEY INPUT FILES
## ---------------------------------------------------------------------------
## 1) ServerFiles.csv
##    Location: BatchFileDir (set below).
##    One row per plate/cell-line batch to process. Columns:
##      - Plate_ID : the LCI plate number (used to build MasterDir, i.e. where
##                   on the local machine this batch's files will end up)
##      - Cell_ID  : the cell line / well-plate identifier (e.g. "OV005"),
##                   also used to build MasterDir
##    Each row drives one full pass through the main loop below.
##
## 2) CycifAnnotation_File1.csv
##    Location: MasterDir/R-Script-RenameFiles (i.e. <PlateID>/CyCIF/<CellID>/R-Script-RenameFiles),
##    one copy per batch (so each Plate_ID/Cell_ID pair from ServerFiles.csv has its own).
##    One row per imaging cycle (including Cycle 0, the last live-cell timepoint). Columns:
##      - LCI_Plate_Number   : reference plate number (not used by this script)
##      - Cycif_Plate_Number : plate number used to build the folder path for
##                             CyCIF cycles (Cycle >= 1 only; appended onto
##                             Cycif_Directory to form CurrentCycleDir)
##      - Cycle              : 0 = last live-cell imaging timepoint,
##                             1, 2, 3... = CyCIF staining cycles, in order
##      - Cycif_Directory    : folder on the server/mirror where that cycle's
##                             raw images live (backslashes get converted to
##                             forward slashes below)
##      - Root_Name          : filename prefix to strip off that cycle's raw
##                             images when building the new, standardized name
## ---------------------------------------------------------------------------

#This requires the stringr library
library(stringr);
library(vroom);
library(R.utils);
library(dplyr);


## Import the Batch file information
#Top-level folder where ServerFiles.csv lives, and where we start each run
BatchFileDir <- "C:/RTDBP/RUDBP_Primary/BatchAnalysis/11-CyCIFRename";
setwd(BatchFileDir);

#Open the file with the names of the server locations
#(one row per Plate_ID / Cell_ID batch to be processed -- see header comment above)
BatchFileName <- "ServerFiles.csv";
BatchFiles <- vroom(BatchFileName, delim = ",");
BatchFiles <- as.data.frame(BatchFiles);


#Loop over all of the batches to be copied
NumBatchFiles <- nrow(BatchFiles);

BatchInd <- 3;
for (BatchInd in 1:NumBatchFiles){
  
  #Pull this batch's plate/cell identifiers out of ServerFiles.csv
  PlateID <- BatchFiles[BatchInd, 1];
  CellID <- BatchFiles[BatchInd, 2];
  #Local folder for this batch, where the per-batch annotation csv lives and
  #where renamed images will ultimately be written (CopyTo, defined below)
  MasterDir <- paste("C:/RTDBP/RUDBP_Primary/",PlateID,"/CyCIF/", CellID, "/R-Script-RenameFiles", sep = "");
  print(MasterDir);
  
  #Open the file with the location of the folders
  setwd(MasterDir);
  
  
  #Open the csv file with the name of the folders
  #(one row per imaging cycle for THIS batch -- see header comment above)
  CopyFileName <- "CycifAnnotation_File1.csv"
  CopyFiles <- vroom(CopyFileName);
  CopyFiles <- as.data.frame(CopyFiles);
  
  #If there are slashes in the wrong direction
  #(annotation file may have Windows-style backslashes; normalize to forward slashes)
  CopyFiles$Cycif_Directory <- str_replace_all(CopyFiles$Cycif_Directory, "\\\\", "/");
  
  #Determine the number of folders to copy
  NumFolders <- nrow(CopyFiles);
  
  #Create the CopyTo folder
  #(sibling of MasterDir -- same batch folder, just "Images" instead of "R-Script-RenameFiles";
  #this is where every renamed file for this batch ends up)
  CopyTo <- str_replace_all(MasterDir, "R-Script-RenameFiles", "Images");
  dir.create(CopyTo);
  
  #Open the folders and copy the files into a single folder
  
  ###Open the file from the last time point cycle
  #Cycle 0 is the LAST LIVE CELL IMAGING time point, not a CyCIF cycle.
  #It is acquired during live imaging (before fixation/staining begins), so it
  #lives in a different directory than the CyCIF cycle images (which is why its
  #directory is handled separately from CurrentCycleDir below).
  LastTimePoint <- CopyFiles %>% filter(Cycle == 0);
  LastTimePointDir <- LastTimePoint$Cycif_Directory;
  
  #Get the names of the images from the folder
  ListOfFiles_TP <- as.data.frame(list.files(path = LastTimePointDir));
  names(ListOfFiles_TP)[1]<-"Filename";
  
  #Copy the files if they are from the correct time point
  
  #Determine the marker of the last time point automatically.
  #Filenames follow the pattern: "Reg_", WellName, "_", wavelength (w1/w2/...), "_t", timepoint number.
  #The last live-cell time point is whichever "_t##" value is largest in this folder, so pull out
  #every timepoint number present and use the max -- this way TimeID no longer needs to be hand-edited
  #per experiment (some runs end at a later frame than others).
  TimePointNumbers <- str_extract(ListOfFiles_TP$Filename, "(?<=_t)[0-9]+");
  TimePointNumbers <- as.numeric(TimePointNumbers);
  MaxTimePoint <- max(TimePointNumbers, na.rm = TRUE);
  TimeID <- paste("_t", MaxTimePoint, sep = "");
  print(paste("Detected last live-cell time point:", TimeID));
  
  #Loop over all of the files in the directory and copy them
  NumFiles <- nrow(ListOfFiles_TP);
  
  fileind <- 1;
  for (fileind in 1:NumFiles){
    #Only files matching the detected last timepoint (TimeID) are copied --
    #this excludes every other live-imaging frame in the folder
    FileOfInt <- ListOfFiles_TP$Filename[fileind];
    if (str_detect(FileOfInt, TimeID)){
      print(FileOfInt);
      #Strip the "Reg_" prefix and the "_t##" timepoint marker, and relabel
      #this file as cycle 00 (the baseline/live-cell image) so downstream
      #tools (ImageJ/CellProfiler) see it as the first cycle in the stack
      NewFileName <- FileOfInt %>% str_replace_all("Reg_", "") %>% str_replace_all(TimeID, "") %>%
        str_replace_all(".tif", "_cyc00.tif");
      FileFrom <- paste(LastTimePointDir, "/", FileOfInt, sep = "");
      FileTo <- paste(CopyTo, "/", NewFileName, sep = "");
      
      #Only copy if the file isn't already in place
      if (!file.exists(FileTo)){
        file.copy(FileFrom, FileTo);
      } else {
        print(paste("File already in place, copy not performed:", FileTo));
      }
    }
  }
  
  
  #Get the names of the unique wells
  #(the set of wells present at the live-cell timepoint -- this becomes the
  #reference list of "wells we care about" for every later CyCIF cycle)
  UniqueWells <- ListOfFiles_TP;
  names(UniqueWells)[1] <- "WellName";
  UniqueWells$WellName <- str_replace_all(UniqueWells$WellName, "Reg_", "");
  #Well ID is assumed to be the first 3 characters of the filename (e.g. "A01")
  UniqueWells$WellName <- str_sub(UniqueWells$WellName, 1, 3);
  UniqueWells <- as.data.frame(unique(UniqueWells));
  
  
  #Copy the files from the other cycles 
  #Highest cycle number listed in the annotation file (Cycle 0 is excluded by
  #the loop below, since it was already handled above as the live-cell image)
  NumCycles <- max(CopyFiles$Cycle);
  
  CycleInd <- 1;
  #Loop over all of the other cycles
  for (CycleInd in 1:NumCycles){
    #Get the name of the directory
    #(this cycle's row from the annotation file, and its source folder on
    #the server -- note this appends Cycif_Plate_Number as a subfolder,
    #unlike the Cycle-0 directory above, because CyCIF cycles are stored
    #under a plate-number subfolder while the live-cell image is not)
    CurrentCycle <- CopyFiles %>% filter(Cycle == CycleInd);
    CurrentCycleDir <- paste(CurrentCycle$Cycif_Directory, "/", CurrentCycle$Cycif_Plate_Number, sep = "");
    
    #Get the name of the files
    ListOfFiles_TP <- as.data.frame(list.files(path = CurrentCycleDir));
    names(ListOfFiles_TP)[1]<-"OriginalName";
    ListOfFiles_TP <- ListOfFiles_TP %>% mutate(NewName = OriginalName);
    
    #Remove files that contain thumb from the list of names
    #(thumbnail files generated by the scanner -- not real images)
    ListOfFiles_TP <- ListOfFiles_TP %>% filter(!str_detect(ListOfFiles_TP$OriginalName, "thumb"));
    
    #Get the root file name of the images
    #(prefix specific to this cycle's raw files, from Root_Name in the annotation csv, to strip off)
    RootNameFiles <- paste(CurrentCycle$Root_Name, "_", sep = "");
    #Build the "cycNN" tag for this cycle (zero-padded below 10) that will be
    #appended to every renamed file from this cycle
    if(CycleInd < 10){
      ReplaceName <- paste("cyc0", CycleInd, sep = "");
    } else {
      ReplaceName <- paste("cyc", CycleInd, sep = "");
    }
    
    #Change the names of the files
    #Strip the root name prefix...
    ListOfFiles_TP$NewName <- str_replace_all(ListOfFiles_TP$NewName, RootNameFiles, "");  
    #...and the "_s1" scan-site marker...
    ListOfFiles_TP$NewName <- str_replace_all(ListOfFiles_TP$NewName, "_s1", "");  
    #...and the trailing 40 characters of scanner metadata/timestamp that are
    #not needed downstream (hardcoded to this scanner's filename format)...
    ListOfFiles_TP$NewName <- str_sub(ListOfFiles_TP$NewName, 1, -41);
    #...then append this cycle's tag and restore the .tif extension
    ListOfFiles_TP$NewName <- paste(ListOfFiles_TP$NewName, "_", ReplaceName, ".tif", sep = "");
    
    #Identify the files that we want to copy.  Note that these are files that correspond to the live cell image
    #(only keep files whose well ID matches a well that was present in the
    #live-cell/Cycle-0 image set -- drops any extra wells scanned in this cycle)
    ListOfFiles_TP <- ListOfFiles_TP %>% mutate(WellID = str_sub(NewName, 1, 3));
    ListOfFiles_TP <- ListOfFiles_TP %>% filter(WellID %in% UniqueWells$WellName);
    
    
    #Copy the files from the storage directory to the new directory
    
    #Loop over all of the files in the list and copy the files
    NumFiles <- nrow(ListOfFiles_TP);
    
    fileindex <- 1;
    for (fileindex in 1:NumFiles){
      
      #Get the original and new file names
      OrigFN <- ListOfFiles_TP$OriginalName[fileindex];
      NewFN <-  ListOfFiles_TP$NewName[fileindex];
      
      print(OrigFN);
      print(NewFN);
      
      #Link these to the path
      FileFrom <- paste(CurrentCycleDir, "/", OrigFN, sep = "");
      FileTo <- paste(CopyTo, "/", NewFN, sep = "");
      
      #Copy the files, unless the destination file is already in place
      if (!file.exists(FileTo)){
        file.copy(FileFrom, FileTo);
      } else {
        print(paste("File already in place, copy not performed:", FileTo));
      }
    }
    
    
  }
  
  
  ### If there are not 4 full wavelengths, replicate the hoechst wavelength
  #(some cycles may be missing one or more of w2/w3/w4 -- CellProfiler still
  #expects 4 channels per cycle, so any missing channel is backfilled with a
  #copy of the w1/Hoechst channel for that same cycle)
  
  #Get all of the files in the current directory
  ListOfFiles <- as.data.frame(list.files(path = CopyTo));
  names(ListOfFiles)[1] <- "Filename";
  
  #Loop over all of the cycles
  #(including cycle 0, the live-cell baseline, since it can be missing wavelengths too)
  CycleInd <- 0;
  for (CycleInd in 0:NumCycles){
    
    #Get the string cycle
    if(CycleInd < 10){
      StrCycle <- paste("cyc0", CycleInd, sep = "");
    } else {
      StrCycle <- paste("cyc", CycleInd, sep = "");
    }
    
    #Get the list of files from the current cycle
    CurCycleFiles <- ListOfFiles %>% filter(str_detect(Filename, StrCycle));
    
    #loop over w2, w3, w4
    #(w1/Hoechst is assumed always present, since it's the nuclear stain
    #used for registration and is never skipped)
    waveindex <- 3;
    for (waveindex in 2:4){
      StrCurWave <- paste("w", waveindex, sep = "");
      CurWave <- CurCycleFiles %>% filter(str_detect(Filename, StrCurWave));
      
      #if there are no objects with the current wavelength, duplicate wavelength 1
      if (nrow(CurWave) == 0){
        #Take this cycle's w1 files and build their w2/w3/w4-equivalent name
        W1Files <- CurCycleFiles %>% filter(str_detect(Filename, "w1"));
        W1Files <- W1Files %>% mutate(NewFileName = Filename);
        W1Files$NewFileName <- str_replace_all(W1Files$NewFileName, "w1", StrCurWave);
        
        #Loop over all of the files and copy them with the new filename
        NumFiles <- nrow(W1Files);
        
        fileindex <- 1;
        for (fileindex in 1:NumFiles){
          
          #Get the original and new file names
          OrigFN <- W1Files$Filename[fileindex];
          NewFN <-  W1Files$NewFileName[fileindex];
          
          print(OrigFN);
          print(NewFN);
          
          #Link these to the path
          #(both FileFrom and FileTo point into CopyTo -- this is a same-folder
          #duplicate, not a copy from the original server location)
          FileFrom <- paste(CopyTo, "/", OrigFN, sep = "");
          FileTo <- paste(CopyTo, "/", NewFN, sep = "");
          
          #Copy the files, unless the destination file is already in place
          if (!file.exists(FileTo)){
            file.copy(FileFrom, FileTo);
          } else {
            print(paste("File already in place, copy not performed:", FileTo));
          }
        }
      }
    }
    
  }
  
  #Get the names of wells from the final cycle
  #(used below to identify -- and remove -- any well that didn't make it all
  #the way through to the last CyCIF cycle, e.g. lost during processing)
  
  #Get the string cycle
  if(CycleInd < 10){
    StrCycle <- paste("cyc0", NumCycles, sep = "");
  } else {
    StrCycle <- paste("cyc", NumCycles, sep = "");
  }
  
  #Get the list of files
  ListOfFiles <- as.data.frame(list.files(path = CopyTo));
  names(ListOfFiles)[1] <- "Filename";
  
  #Get the list of wells from the final cycle
  #(w1 only, since one wavelength is enough to know which wells are present)
  FinalCycleFiles <- ListOfFiles %>% filter(str_detect(Filename, StrCycle));
  FinalCycleFiles <- FinalCycleFiles %>% filter(str_detect(Filename, "w1"));
  #Strip everything down to just the bare well identifier for matching below
  FinalCycleFiles$Filename <- FinalCycleFiles$Filename %>% str_replace_all(StrCycle, "") %>%
    str_replace_all("_", "") %>% str_replace_all(".tif", "")%>% str_replace_all("w1", "");
  
  
  #Loop over all of the files in the directory, and delete wells that were not in the final cycle
  NumFiles <- nrow(ListOfFiles);
  
  #Remove the wells that are not in the final data frame
  fileind <- 1;
  for (fileind in 1:NumFiles){
    #Check whether this file's well identifier appears among the wells that
    #survived to the final cycle; if not, it's an orphaned/incomplete well
    #and gets deleted from CopyTo entirely
    FileOfInt <- ListOfFiles$Filename[fileind];
    StrFound <- max(str_detect(FileOfInt, FinalCycleFiles$Filename));
    if(StrFound ==0){
      print(FileOfInt);
      FileRemoveName <- paste(CopyTo, "/", FileOfInt, sep = "");
      print(FileRemoveName);
      file.remove(FileRemoveName);
    }
    
  }
  
} ## End looping over the different cell types
```
