## Supplementary material for "Ramp-up dynamic BH3 profiling expands rapid functional drug testing to solid tumor core biopsies": ZIP of RUDBP pipeline: FileFinder_V2_Seagate.R

```
## The point of this file is to 
## (1)copy the files from the server to the current computer
## (2)remove the files that are not of interest
## (3)rename the files so that imagej can perform a background subtraction, and so cell profiler can recognize the files
##install.packages('R.utils')

#This requires the stringr library
library(stringr);
library(vroom);
library(R.utils);
library(dplyr);


#This is the location of the images
ImageDir <- "F:/GYN_RUDBP/MirrorFiles";

#Get the names of the directories
FilesDF <- as.data.frame(list.dirs(path = ImageDir, full.names = TRUE, recursive = FALSE));
names(FilesDF)[1] <- "SubDir";

#Remove - print what is is the SubDir variable
FilesDF$SubDir[1]

#Select the folders that contain the word ramp
RampFindOnly <- FALSE;

RampFileDF <- FilesDF;
if (RampFindOnly == TRUE){
  RampFileDF <- FilesDF %>% filter(str_detect(SubDir, "ramp|Ramp|RAMP|step|Step|STEP"));
}

#Get the date the file was created and the plate number
#Make another column of the ramp file data frame
RampFileDF <- RampFileDF %>% mutate(DateCreated = "CreatedDateNotFound");
RampFileDF <- RampFileDF %>% mutate(PlateID = "PlateIDNotFound");
RampFileDF <- RampFileDF %>% mutate(FileName = "FileNameNotFound");

fileind <- 1
#Loop over all the file names, and get the plate ID
for (fileind in 1:nrow(RampFileDF)){
  #Get the directory of interest
  DirOfInt <- RampFileDF[fileind, 1];
  print(DirOfInt);
  
  #Get the date the file was created.  This is the first directory in the subfolder
  DateDir <- list.dirs(path = DirOfInt, full.names = TRUE, recursive = FALSE);
  
  #If there are multiple files within the directory, it means that either a plate was reimaged, or a mistake was 
  #made in naming the plates.  In this instance, the script will return a note that there are multiple files
  
  if (length(DateDir)>1){
    RampFileDF[fileind, 2] <- "MultipleFilesFound"
  } else if (length(DateDir == 1)){
    #if there is only a single date file
    TempDate <- str_remove(DateDir[1], DirOfInt);
    TempDate <- str_remove(TempDate, "/");
    RampFileDF[fileind, 2] <- TempDate;
    
    
    #Get the plate ID
    #Get the foldername
    PlateDir <- list.dirs(path = DateDir[1], full.names = TRUE, recursive = FALSE);
    
    #If there are multiple files within the directory, it means that either a plate was reimaged, or a mistake was 
    #made in naming the plates.  In this instance, the script will return a note that there are multiple files
    
    if (length(PlateDir)>1){
      RampFileDF[fileind, 3] <- "MultipleFilesFound"
    } else if (length(PlateDir == 1)){
      #if there is only a single date file
      TempPlateID <- str_remove(PlateDir[1], DateDir[1]);
      TempPlateID <- str_remove(TempPlateID, "/");
      RampFileDF[fileind, 3] <- TempPlateID;
    }#End multiple plate ID
    
    
    
  } #End multiple date directories
  
  #Get the file name
  TempFileName <- str_remove_all(DirOfInt, ImageDir);
  TempFileName <- str_remove_all(TempFileName, "/");
  RampFileDF[fileind, 4] <- TempFileName;
  
  
} #End loop over all the file names


RampFileDF <- RampFileDF %>% mutate(FullSubDirName = paste(SubDir, "/", DateCreated, sep = ""))

RampFileOut <- data.frame(SubDir = RampFileDF$SubDir, 
                          DateCreated = RampFileDF$DateCreated, 
                          PlateID = RampFileDF$PlateID, 
                          FullSubDirName = RampFileDF$FullSubDirName, 
                          FileName = RampFileDF$FileName);


#Set working directory to write the files
OutputDirectory <- "C:/RTDBP/RUDBP_Primary/BatchAnalysis/2-GetFiles"
setwd(OutputDirectory);
write.csv(RampFileOut, "RampFileSummarySeagate.csv")
```
