## Supplementary material for "Ramp-up dynamic BH3 profiling expands rapid functional drug testing to solid tumor core biopsies": ZIP of RUDBP pipeline: FileSplit_V5_Batch.R

```
## The point of this file is to 
## (1)copy the files from the server to the current computer
## (2)remove the files that are not of interest
## (3)rename the files so that imagej can perform a background subtraction, and so cell profiler can recognize the files
##install.packages('R.utils')

#This requires the stringr library
library(stringr);
library(vroom);
library(R.utils);
library(dplyr);


## Import the Batch file information
BatchFileDir <- "C:/RTDBP/RUDBP_Primary/BatchAnalysis/5-Split";
setwd(BatchFileDir);


#Open the file with the names of the server locations
BatchFileName <- "PlateNames.csv";
BatchFiles <- vroom(BatchFileName, delim = ",");
BatchFiles <- as.data.frame(BatchFiles);


#Loop over all of the batches to be copied
NumBatchFiles <- nrow(BatchFiles);

BatchInd <- 1;
for (BatchInd in 1:NumBatchFiles){
  PlateID <- BatchFiles[BatchInd, 1];
  MasterDir <- paste("C:/RTDBP/RUDBP_Primary/", PlateID, sep = "");
  print(MasterDir);
  
  #Open the file with the location of the folders
  #setwd(C:"/RTDBP/RUDBP/");
  
  #Get the annotation file
  AnnotateDir <- paste(MasterDir, "/Analysis", sep = "");
  setwd(AnnotateDir);
  
  #Open the annotation file
  AnnotateFileName <- paste(PlateID, "Annotation.csv", sep = "");
  AnnotationDF <- vroom(AnnotateFileName);
  
  
  #Determine the unique plate names
  UniqueCells <- as.data.frame(unique(AnnotationDF$Cell_Line));
  names(UniqueCells)[1] <- "Cell_Line";
  print(UniqueCells);
  
  
  #Loop over the cell lines
  cellind <- 1;
  for (cellind in 1:nrow(UniqueCells)){
    CellOfInt <- UniqueCells$Cell_Line[cellind];
    print(CellOfInt)
    
    #Get the well names
    CellLineDF <- AnnotationDF %>% filter(Cell_Line == CellOfInt);
    
    #Get the imagename folder
    ImageFolderName <- paste(MasterDir, "/Images/Output", sep = "");
    
    #Get and create the cell foldername
    CellFolderName <- paste(MasterDir, "/Images/", CellOfInt, sep = "");
    dir.create(CellFolderName)
    
    #Get the names of the files in the Images folder
    setwd(ImageFolderName);
    ListOfFiles_TP <- as.data.frame(list.files(path = ImageFolderName));
    names(ListOfFiles_TP)[1] <- "FileNames";
    
    #Get the list of files that are part of the cell line
    CellFiles <- ListOfFiles_TP;
    CellFiles <- CellFiles %>% mutate(Reg = str_sub(FileNames, 1, 3));
    CellFiles <- CellFiles %>% mutate(WellName = str_sub(FileNames, 5, 7));
    CopyCellFiles <- CellFiles %>% filter(Reg == "Reg") %>% filter(WellName %in% CellLineDF$Well_Name)
  
    #Copy the file
    for (fileind in 1:nrow(CopyCellFiles)){
      FileOfInt <- CopyCellFiles$FileNames[fileind];
      file.copy(FileOfInt, CellFolderName);
    }
    
  }
  
}
  
  
  
```
