## Supplementary material for "Ramp-up dynamic BH3 profiling expands rapid functional drug testing to solid tumor core biopsies": ZIP of RUDBP pipeline: FullVariableTransform-v2.R

```
# ============================================================================
# FullVariableTransform-v2.R
#
# PURPOSE:
#   For each plate listed in PlateList.csv, this script reads five separate
#   plate-layout CSVs (one per experimental variable), converts each from
#   wide grid format (rows A-P x columns 1-24) into a long well-level format,
#   joins all five variables together by well name, filters out empty wells,
#   and writes a per-plate annotation CSV to two output locations.
#
# INPUT:
#   - PlateList.csv  : A CSV with a "PlateID" column listing each plate to process.
#   - For each plate, five CSVs in the plate's PlateGenerate/ folder:
#       Peptides.csv, Peptide_Conc.csv, Drug.csv, Drug_Conc.csv, Cell_Line.csv
#     Each CSV is a 16-row x 24-column plate grid. The first column contains
#     row labels (A-P); columns 2-25 correspond to plate columns 1-24.
#     Empty wells should be left blank (read in as NA).
#
# OUTPUT:
#   - PlateAnnotation.csv    : Written to the plate's PlateGenerate/ folder.
#   - <PlateID>Annotation.csv: Written to the plate's Analysis/ folder.
#
# DEPENDENCIES: stringr, vroom, R.utils, dplyr
# ============================================================================

library(stringr)
library(vroom)
library(R.utils)
library(dplyr)

# Set the working directory to where PlateList.csv lives
SummaryDir <- "C:/RTDBP/RUDBP_Primary/BatchAnalysis/1-GenerateAnnotation/1-AnnotFullTransform"
setwd(SummaryDir)

# Read the list of plates to process.
# Expected column: "PlateID" — one plate identifier per row.
FolderFileName <- "PlateList.csv"
FolderDF <- vroom(FolderFileName, delim = ",")

# --- Outer loop: iterate over each plate ---
folderind <- 1
for (folderind in 1:nrow(FolderDF)) {
  
  # Get the plate ID for this iteration.
  # In this pipeline, the folder name and the Plate ID are the same string.
  FolderOfInt <- FolderDF$PlateID[folderind]
  print(FolderOfInt)
  
  PlateID <- FolderOfInt
  
  # Switch to the directory containing this plate's layout CSVs
  FileDir <- paste("C:/RTDBP/RUDBP_Primary/", FolderOfInt, "/Analysis/PlateGenerate", sep = "")
  setwd(FileDir)
  
  # The five experimental variables to extract from their respective grid CSVs.
  # Each variable has its own CSV file named <VarName>.csv.
  VarNames <- c("Peptides", "Peptide_Conc", "Drug", "Drug_Conc", "Cell_Line")
  
  # --- Inner loop: process each variable's plate-layout CSV ---
  PlateVar <- 1
  for (PlateVar in 1:length(VarNames)) {
    
    PlateVarInt <- VarNames[PlateVar]
    
    # Read the plate grid CSV for this variable.
    # Layout: 16 rows (A-P) x 24 columns (1-24), with a leading "Row" label column.
    FileNameIn  <- paste(PlateVarInt, ".csv", sep = "")
    PlateInput  <- vroom(FileNameIn, delim = ",")
    PlateInput  <- as.data.frame(PlateInput)
    
    # Standardize the first column name to "Row" (contains row letters A-P)
    colnames(PlateInput)[1] <- "Row"
    
    # --- Convert the wide grid to long (well-level) format ---
    # Iterate over all 24 plate columns (CSV cols 2-25) and 16 plate rows (rows 1-16).
    # For each cell, compute the standard well name and extract the variable value.
    colind <- 2
    rowind <- 1
    for (colind in 2:25) {
      for (rowind in 1:16) {
        
        # Convert the CSV column index to the plate column number (1-24)
        RealCol <- colind - 1
        
        # Build the well name: row letter + zero-padded column number (e.g. "A01", "B12")
        if (RealCol < 10) {
          WellNameInt <- paste(PlateInput$Row[rowind], "0", RealCol, sep = "")
        } else {
          WellNameInt <- paste(PlateInput$Row[rowind], RealCol, sep = "")
        }
        
        # Extract the variable value for this well; replace NA with a sentinel string
        VarName <- PlateInput[rowind, colind]
        if (is.na(VarName)) {
          VarName <- "NO-ENTRY"
        }
        
        # CellNum is used to detect the very first well (col 1, row 1 → CellNum == 1)
        # so we can initialize MasterDF rather than rbind into an undefined object.
        # Note: this relies on (colind-1)*rowind == 1 only when colind==2 & rowind==1.
        CellNum <- (colind - 1) * rowind
        
        # Build a one-row data frame for this well
        NewDF <- data.frame(WellName = WellNameInt, VariableName = VarName)
        
        # Rename the second column to the current variable name (e.g. "Peptides")
        colnames(NewDF)[2] <- PlateVarInt
        
        # Initialize MasterDF on the first well; append on all subsequent wells
        if (CellNum == 1) {
          MasterDF <- NewDF
        } else {
          MasterDF <- rbind(MasterDF, NewDF)
        }
      }
    }
    
    # --- Join this variable's long-format table into the combined output ---
    # The first variable seeds OutDF; all subsequent variables are left-joined
    # on WellName so each row ends up with all five variable values.
    if (PlateVar == 1) {
      OutDF <- MasterDF
    } else {
      OutDF <- left_join(OutDF, MasterDF, by = "WellName")
    }
    
  } # end inner loop (variables)
  
  # --- Filter out wells that had no entry in ANY of the five variables ---
  # A well is kept only if every variable has a real value (not "NO-ENTRY").
  OutDF <- OutDF %>%
    filter(Peptides     != "NO-ENTRY") %>%
    filter(Peptide_Conc != "NO-ENTRY") %>%
    filter(Drug         != "NO-ENTRY") %>%
    filter(Drug_Conc    != "NO-ENTRY") %>%
    filter(Cell_Line    != "NO-ENTRY")
  
  # --- Add metadata columns ---
  # Unique_Plate_ID links each well back to its source plate.
  # BP_DBP flags these records as belonging to the DBP batch process.
  OutDF <- OutDF %>%
    mutate(Unique_Plate_ID = PlateID) %>%
    mutate(BP_DBP = "DBP")
  
  # --- Rename and reorder columns for downstream compatibility ---
  # Drug_Conc is renamed to Drug_Conc_nM to make units explicit.
  OutDF <- OutDF %>%
    rename(
      Well_Name    = WellName,
      Drug_Conc_nM = Drug_Conc
    ) %>%
    select(Peptides, Peptide_Conc, Well_Name, Drug, Drug_Conc_nM,
           Cell_Line, Unique_Plate_ID, BP_DBP)
  
  # --- Write output CSVs ---
  # Copy 1: in the plate's PlateGenerate/ directory (current working dir)
  write.csv(OutDF, "PlateAnnotation.csv", row.names = FALSE)
  
  # Copy 2: in the plate's Analysis/ directory, named with the Plate ID
  FileDir <- paste("C:/RTDBP/RUDBP_Primary/", FolderOfInt, "/Analysis", sep = "")
  setwd(FileDir)
  write.csv(OutDF, paste(PlateID, "Annotation.csv", sep = ""), row.names = FALSE)
  
} # end outer loop (plates)
```
