## Supplementary material for "Ramp-up dynamic BH3 profiling expands rapid functional drug testing to solid tumor core biopsies": ZIP of RUDBP pipeline: HeteroRTDBP_BATCH_Object_Track_v9-FLEX.R

```
################################################################################
## HeteroRTDBP_BATCH_Object_Track_v9
##
## PURPOSE
##   Performs object (cell) tracking on CellProfiler output for BH3 profiling
##   experiments. Each object identified by CellProfiler at the first timepoint
##   is followed through subsequent timepoints by nearest-neighbour matching of
##   its X/Y location, so that per-object measurements can be analysed over time.
##
## KEY FEATURES
##   - Continues tracking across wells even when some wells contain no objects.
##   - Does not require the experiment to have a fixed maximum number of
##     timepoints; the maximum is determined per well from the data.
##   - Runs as a batch: a list of input files is processed one after another.
##   - Uses parallel processing (one well per worker) to speed up tracking.
##
## WORKFLOW
##   1. Read a list of files to process from ListOfFiles.csv.
##   2. For each file: load the CellProfiler CSV, clean and filter the data,
##      then track objects well-by-well in parallel using BH3ProfilingTrack().
##   3. Write one tracked-objects CSV per input file.
##
## INPUT
##   ListOfFiles.csv with columns: Plate identifier, Cell line identifier,
##   and a timeframe correction value (see the file loop below for details).
##
## NOTE
##   The current file is v9.
################################################################################


######################################### FUNCTIONS ###########################

######################### Track objects during BH3 profiling ##################

library(FNN)   # Provides get.knnx() for fast nearest-neighbour search

## BH3ProfilingTrack
##
## Tracks every object present at Timeframe 1 of a single well through all
## later timepoints by nearest-neighbour matching on X/Y location.
##
## Arguments:
##   WellofInterest - character; name of the well being processed (for logging).
##   toler          - numeric; maximum allowed distance (in the same units as
##                    Loc_X / Loc_Y) for an object to be considered the same
##                    object between consecutive timepoints.
##   WellDataFrame  - data frame; all CellProfiler rows for this one well.
##
## Returns:
##   A data frame containing only the successfully tracked objects, with the
##   CP_Object column carrying a consistent object ID across timepoints.
##   If any timepoint has no objects (in either the prior or current frame),
##   an empty data frame is returned for the whole well (see NullReturn below).
##
## Approach:
##   The track is seeded from Timeframe 1. At each subsequent timepoint, every
##   object already in the track is matched to its nearest object in the new
##   frame. Matches beyond 'toler' are rejected, conflicts are resolved in
##   favour of the closest match, unmatched objects are dropped from the track,
##   and matched objects inherit the prior object's CP_Object ID.
BH3ProfilingTrack <- function(WellofInterest, toler, WellDataFrame) {
  
  # Seed the running track with every object present at the first timepoint.
  FinalWellDataFrame <- filter(WellDataFrame, Timeframe == 1)
  
  # An empty data frame with the correct columns, used as the "no result"
  # return value. Filtering on a Timeframe that cannot exist (9999) is a
  # convenient way to get a zero-row frame with the right structure.
  NullReturnDataFrame <- filter(WellDataFrame, Timeframe == 9999)
  
  # Flag: set TRUE if any timepoint is found to have no objects to match.
  NullReturn <- FALSE
  
  # The last timepoint in this well (the experiment length is not fixed).
  MaxTimeFrame <- max(WellDataFrame$Timeframe)
  
  # Step through each timepoint after the first, extending the track.
  for (CurrentTimePoint in 2:MaxTimeFrame) {
    print(paste("Current Time Point:", CurrentTimePoint, "Well of interest:", WellofInterest))
    
    # Objects currently in the track at the previous timepoint, and the
    # candidate objects newly detected at the current timepoint.
    PriorWellDF   <- filter(FinalWellDataFrame, Timeframe == CurrentTimePoint - 1)
    CurrentWellDF <- filter(WellDataFrame, Timeframe == CurrentTimePoint)
    CurrentWellDF <- filter(CurrentWellDF, !is.na(Loc_X), !is.na(Loc_Y))
    
    PriorNumObject   <- nrow(PriorWellDF)
    CurrentNumObject <- nrow(CurrentWellDF)
    
    # If either frame is empty there is nothing to match at this timepoint.
    # Flag the well for a null return and skip to the next timepoint.
    if (PriorNumObject == 0 || CurrentNumObject == 0) {
      NullReturn <- TRUE
      next
    }
    
    # Build X/Y coordinate matrices for the nearest-neighbour search.
    prior_coords   <- cbind(PriorWellDF$Loc_X,   PriorWellDF$Loc_Y)
    current_coords <- cbind(CurrentWellDF$Loc_X, CurrentWellDF$Loc_Y)
    
    # For each prior object, find its single nearest neighbour in current.
    # get.knnx returns indices into current_coords and the actual distances.
    knn_result <- get.knnx(data = current_coords, query = prior_coords, k = 1)
    
    nearest_idx  <- knn_result$nn.index[, 1]   # which current object is closest
    nearest_dist <- knn_result$nn.dist[, 1]    # actual (non-squared) distance
    
    # Only keep matches within the distance tolerance.
    within_toler <- nearest_dist <= toler
    
    # Resolve conflicts: two prior objects may point to the same current
    # object. Keep only the closer prior object for each contested current
    # object so that no current object is claimed twice.
    matched_current <- nearest_idx[within_toler]   # current indices kept
    matched_prior   <- which(within_toler)         # prior indices kept
    
    if (length(matched_current) > 0) {
      # Tabulate the candidate matches so conflicts can be resolved.
      match_df <- data.frame(
        prior_idx   = matched_prior,
        current_idx = matched_current,
        dist        = nearest_dist[within_toler]
      )
      # Sort by distance (closest first), then drop duplicate current_idx
      # rows so each current object is kept only for its closest prior object.
      match_df <- match_df[order(match_df$dist), ]
      match_df <- match_df[!duplicated(match_df$current_idx), ]
    } else {
      # No matches within tolerance: an empty match table.
      match_df <- data.frame(prior_idx = integer(0),
                             current_idx = integer(0),
                             dist = numeric(0))
    }
    
    # Build the new track rows: take each matched current object and give it
    # the CP_Object ID of the prior object it was matched to, so the ID is
    # consistent across timepoints.
    new_rows <- vector("list", nrow(match_df))
    for (k in seq_len(nrow(match_df))) {
      pi <- match_df$prior_idx[k]      # row index into PriorWellDF
      ci <- match_df$current_idx[k]    # row index into CurrentWellDF
      ObjectToInsert <- CurrentWellDF[ci, ]
      ObjectToInsert$CP_Object <- PriorWellDF$CP_Object[pi]
      new_rows[[k]] <- ObjectToInsert
    }
    
    # Any prior object that was not matched is lost at this timepoint; remove
    # its entire history from the running track so only complete tracks remain.
    matched_prior_ids   <- PriorWellDF$CP_Object[match_df$prior_idx]
    unmatched_prior_ids <- setdiff(PriorWellDF$CP_Object, matched_prior_ids)
    if (length(unmatched_prior_ids) > 0) {
      FinalWellDataFrame <- filter(FinalWellDataFrame,
                                   !CP_Object %in% unmatched_prior_ids)
    }
    
    # Add the confirmed matches for this timepoint to the running track.
    if (length(new_rows) > 0) {
      FinalWellDataFrame <- bind_rows(FinalWellDataFrame, do.call(rbind, new_rows))
    }
    
  } # End timepoint loop
  
  # If any timepoint had nothing to match, discard the whole well's track
  # and return the empty (zero-row) data frame instead.
  if (NullReturn) {
    FinalWellDataFrame <- NullReturnDataFrame
  }
  
  return(FinalWellDataFrame)
}

############################### End of BH3ProfilingTrack #######################


################################################################################################
##Open the file, and setup the matrix to store the different tracked objects

################################################################################
## SETUP: packages, parameters, and input directories
################################################################################

## Package installation
## Uncomment the lines below to install the required packages on a new machine.
## On Windows, Rtools is also needed: https://cran.rstudio.com/bin/windows/Rtools/
##install.packages("tidyverse");
##install.packages("officer");
##install.packages("ggplot2");
##install.packages("rvg");
##install.packages("vroom");
##install.packages("foreach");
##install.packages("doParallel")
##install.packages("FNN")

## Tracking tolerance: the maximum distance (in Loc_X / Loc_Y units) allowed
## between an object at one timepoint and its match at the next. Larger values
## allow more movement but increase the risk of mismatching different objects.
toler <-3;

# Load the packages used below. (xlsx is intentionally left commented out.)
#library(xlsx);
library(ggplot2);        # Plotting
library(officer);        # Office document output (loaded for downstream use)
library(rvg);            # Vector graphics for Office output
library(RColorBrewer);   # Colour palettes
library(reshape2);       # Data reshaping
library(dplyr);          # Data manipulation (filter, select, group_by, etc.)
library(vroom);          # Fast reading of large delimited files
library(foreach);        # foreach loop construct for parallel iteration
library(doParallel);     # Parallel backend for foreach
library(stringr);        # String handling
library(plotly);         # Interactive plots
library(htmlwidgets);    # Saving interactive plots as HTML


## Root folder for all RTDBP / RUDBP data on this machine.
RootName <- "C:/RTDBP/RUDBP_Primary/";

# Folder containing the batch file list, and the name of that list file.
WorkingDirList <- paste(RootName, "BatchAnalysis/7-ObjectTrack", sep = "");
FileListName <- "ListOfFiles.csv"
setwd(WorkingDirList);

# Read the list of files to be batch analysed and record how many there are.
ListofFiles <-read.csv(FileListName,header=TRUE, sep=",");
AnalysisDate <- format(Sys.time(),"%Y-%m-%d-%H-%M-%S");
totalfiles <- nrow(ListofFiles);

# Save a timestamped copy of the file list to the Log folder as an audit record.
LogDir <- paste(WorkingDirList, "/Log", sep = "");
setwd(LogDir);
write.csv(ListofFiles, paste("Analysis-Log-", AnalysisDate, ".csv", sep = ""));

# Dummy initial value for the file index, useful when running the loop body
# interactively for troubleshooting.
indfile <- 1;

#### Check that there are enough CPU cores before starting ####
# CoresToReserve: cores held back for the OS / other work.
# MinCoresRequired: minimum number of usable cores needed to run the batch.
CoresToReserve  <- 12;
MinCoresRequired <- 1;

# Detect the machine's cores and work out how many are left for this job.
DetectedCores <- detectCores();
UsableCores   <- DetectedCores - CoresToReserve;

# On some systems detectCores() cannot determine the count; stop if so.
if (is.na(DetectedCores)) {
  stop("Unable to detect the number of CPU cores (detectCores() returned NA). ",
       "Cannot start the object tracking batch.");
}

# Stop before doing any work if too few cores remain after the reservation.
# The message names both the detected and required counts for clarity.
if (UsableCores < MinCoresRequired) {
  stop("Not enough CPU cores to run the object tracking batch. ",
       "Detected ", DetectedCores, " core(s); ",
       CoresToReserve, " are reserved, leaving ", UsableCores, " usable. ",
       "At least ", MinCoresRequired, " usable core(s) are required.");
}

print(paste0("Core check passed: ", DetectedCores, " detected, ",
             UsableCores, " usable after reserving ", CoresToReserve, "."));


################################################################################
## MAIN BATCH LOOP: process each input file in turn
################################################################################

# For each file, run the object tracking
for (indfile in 1:totalfiles){
  
  # Read this file's identifiers from the file list:
  #   column 1 - Plate identifier (folder name)
  #   column 2 - Cell line identifier (sub-folder name, or "NONE")
  #   column 3 - Timeframe correction value (timepoints to shift / drop)
  PlateIdentif <- as.character(ListofFiles[indfile, 1]);
  CellIdentif <- as.character(ListofFiles[indfile, 2]);
  TimeCorVal <- ListofFiles[indfile, 3];
  
  # Build the path to this file's analysis folder. If there is no cell-line
  # specific breakdown ("NONE"), the cell line is not part of the path.
  if (CellIdentif != "NONE"){
    CurrentDir <- paste(RootName, PlateIdentif, "/Analysis/", CellIdentif, sep = "");
  } else if (CellIdentif == "NONE"){
    CurrentDir <- paste(RootName, PlateIdentif, "/Analysis", sep = "");
  }
  
  # Move into this file's analysis folder.
  print(CurrentDir);
  setwd(CurrentDir);
  
  # Name of the CellProfiler output file expected in that folder.
  RawInputFileName <-"RU_Test_DATA.csv";
  print(RawInputFileName);
  
  # (Optional) quick test-load of just the first few rows for troubleshooting.
  #TestInput <- vroom(RawInputFileName, col_names = FALSE);
  #TestInput <- TestInput[1:5,];
  
  # Load the full CellProfiler CSV. The first 2 rows are skipped (header rows
  # that are not data). This file can be large and may take ~10 s per well.
  UnprocessedRawInput <- vroom(RawInputFileName, col_names = FALSE, skip = 2);
  TestInput <- UnprocessedRawInput[1:5,];   # First few rows kept for inspection
  
  if (ncol(UnprocessedRawInput)==35) {
    # Rename the columns to meaningful names. CellProfiler exports columns by
    # position only, so each measurement is assigned by its column index.
    # NOTE: this mapping is specific to the V1S3 pipeline; if the CellProfiler
    # pipeline changes, these indices must be updated to match.
    #
    # The block below is an older index mapping, kept for reference only.
    names(UnprocessedRawInput)[11] = "Timeframe";
    names(UnprocessedRawInput)[12] = "Well_Name";
    names(UnprocessedRawInput)[13] = "Expand_INT_TMRE";
    names(UnprocessedRawInput)[15] = "Expand_Mean_TMRE";
    names(UnprocessedRawInput)[16] = "Expand_STDEV_TMRE";
    names(UnprocessedRawInput)[18] = "CP_Object";
    names(UnprocessedRawInput)[19] = "Area_DAPI";
    names(UnprocessedRawInput)[20] = "Integ_DAPI";
    names(UnprocessedRawInput)[21] = "Mean_DAPI";
    names(UnprocessedRawInput)[22] = "Loc_X";
    names(UnprocessedRawInput)[23] = "Loc_Y";
    names(UnprocessedRawInput)[24] = "LocBKG_LQ_TMRE";
    names(UnprocessedRawInput)[25] = "LocBKG_Min_TMRE";
    names(UnprocessedRawInput)[27] = "Cyto_Area";
    names(UnprocessedRawInput)[28] = "Cyto_Integ_TMRE";
    names(UnprocessedRawInput)[30] = "Cyto_Mean_TMRE";
    names(UnprocessedRawInput)[31] = "Cyto_STDEV_TMRE";
    names(UnprocessedRawInput)[33] = "ShNuc_LQ_TMRE";
    names(UnprocessedRawInput)[34] = "ShNuc_Mean_TMRE";
    names(UnprocessedRawInput)[35] = "ShNuc_Min_TMRE";
    print('35 rows in the input');
  }
  
  if (ncol(UnprocessedRawInput)==33) {
    # Current column-index to name mapping (V1S3 pipeline).
    names(UnprocessedRawInput)[9] = "Timeframe";          # Timepoint index
    names(UnprocessedRawInput)[10] = "Well_Name";         # Plate well (e.g. "M12")
    names(UnprocessedRawInput)[11] = "Expand_INT_TMRE";   # Integrated TMRE, expanded region
    names(UnprocessedRawInput)[13] = "Expand_Mean_TMRE";  # Mean TMRE, expanded region
    names(UnprocessedRawInput)[14] = "Expand_STDEV_TMRE"; # SD of TMRE, expanded region
    names(UnprocessedRawInput)[16] = "CP_Object";         # CellProfiler object ID
    names(UnprocessedRawInput)[17] = "Area_DAPI";         # Nuclear (DAPI) area
    names(UnprocessedRawInput)[18] = "Integ_DAPI";        # Integrated DAPI intensity
    names(UnprocessedRawInput)[19] = "Mean_DAPI";         # Mean DAPI intensity
    names(UnprocessedRawInput)[20] = "Loc_X";             # Object X location
    names(UnprocessedRawInput)[21] = "Loc_Y";             # Object Y location
    names(UnprocessedRawInput)[22] = "LocBKG_LQ_TMRE";    # Local background TMRE, lower quartile
    names(UnprocessedRawInput)[23] = "LocBKG_Min_TMRE";   # Local background TMRE, minimum
    names(UnprocessedRawInput)[25] = "Cyto_Area";         # Cytoplasm area
    names(UnprocessedRawInput)[26] = "Cyto_Integ_TMRE";   # Integrated cytoplasmic TMRE
    names(UnprocessedRawInput)[28] = "Cyto_Mean_TMRE";    # Mean cytoplasmic TMRE
    names(UnprocessedRawInput)[29] = "Cyto_STDEV_TMRE";   # SD of cytoplasmic TMRE
    names(UnprocessedRawInput)[31] = "ShNuc_LQ_TMRE";     # Shrunken-nucleus TMRE, lower quartile
    names(UnprocessedRawInput)[32] = "ShNuc_Mean_TMRE";   # Shrunken-nucleus TMRE, mean
    names(UnprocessedRawInput)[33] = "ShNuc_Min_TMRE";    # Shrunken-nucleus TMRE, minimum
    print('33 rows in the input');
  }
  
  
  # Keep only the named columns of interest, discarding all unused columns.
  UnprocessedRawInput <- select(UnprocessedRawInput, one_of(c("Timeframe", "Well_Name", "Expand_INT_TMRE",
                                                              "Expand_Mean_TMRE",  "Expand_STDEV_TMRE", "CP_Object", 
                                                              "Area_DAPI", "Integ_DAPI", "Mean_DAPI", "Loc_X", "Loc_Y",
                                                              "LocBKG_LQ_TMRE", "LocBKG_Min_TMRE", 
                                                              "Cyto_Area", "Cyto_Integ_TMRE","Cyto_Mean_TMRE", "Cyto_STDEV_TMRE",
                                                              "ShNuc_LQ_TMRE", "ShNuc_Min_TMRE", "ShNuc_Mean_TMRE")));
  

  # Ensure Timeframe is numeric so it can be compared and arithmetic-corrected.
  UnprocessedRawInput$Timeframe <- as.numeric(UnprocessedRawInput$Timeframe);
  
  # Build the list of unique well names present in this file.
  WellNames <- UnprocessedRawInput %>% select(one_of("Well_Name")) %>% distinct() %>% as.data.frame
  
  # Total number of wells to process for this file.
  numwells <- nrow(WellNames);
  
  
  #### Quality-control plots (before any selection / filtering) ####
  
  # Count objects per timeframe and plot the trend as an interactive HTML file.
  WellTimeSumm <- UnprocessedRawInput %>% group_by(Timeframe) %>% summarize(CountObj = n());
  PlotTimeF <- ggplot(WellTimeSumm, aes(x = Timeframe, y = CountObj)) + geom_point() + xlab("Timeframe") + ylab("Counted Objects");
  PlotTimeF <- ggplotly(PlotTimeF);
  saveWidget(PlotTimeF, paste("Object_Count_Over_Time_WO_Selection.html", sep = ""), selfcontained = T);
  
  # Plot the distribution of nuclear (DAPI) area on a log scale, as a QC check
  # on object segmentation before any size filtering is applied.
  PlotDAPI <- ggplot(UnprocessedRawInput, aes(x = Area_DAPI)) + geom_histogram(alpha = 0.5, bins = 100)+ scale_x_continuous(trans = 'log10');
  PlotDAPI <- ggplotly(PlotDAPI);
  saveWidget(PlotDAPI, paste("DAPIHisto_WO_Selection.html", sep = ""), selfcontained = T);
  
  
  #### Adjust and exclude time frames, then filter objects ####
  
  # Shift all timepoints by the per-file correction value, then drop any
  # timepoint that becomes <= 0 (i.e. before the corrected experiment start).
  UnprocessedRawInput$Timeframe <- UnprocessedRawInput$Timeframe - TimeCorVal;
  UnprocessedRawInput <- UnprocessedRawInput %>% filter(Timeframe > 0);
  
  # Remove very small objects (likely debris / segmentation artefacts).
  UnprocessedRawInput <- UnprocessedRawInput %>% filter(Area_DAPI > 20);
  
  # (Optional) repeat the object-count-over-time QC plot after time correction.
  #WellTimeSumm <- UnprocessedRawInput %>% group_by(Timeframe) %>% summarize(CountObj = n());
  #PlotTimeF <- ggplot(WellTimeSumm, aes(x = Timeframe, y = CountObj)) + geom_point() + xlab("Timeframe") + ylab("Counted Objects");
  #PlotTimeF <- ggplotly(PlotTimeF);
  #saveWidget(PlotTimeF, paste("Object_Count_Over_Time_With_TimeCor.html", sep = ""), selfcontained = T);
  
  
  # Remove any objects with a missing X or Y location, since they cannot be
  # tracked. The before/after counts are printed to report how many were lost.
  # (1/5/2022 - cause of location-less objects is unclear; appeared recently.)
  PreNA <- nrow(UnprocessedRawInput);
  UnprocessedRawInput <- filter(UnprocessedRawInput, !(is.na(Loc_X)));
  UnprocessedRawInput <- filter(UnprocessedRawInput, !(is.na(Loc_Y)));
  PostNA <- nrow(UnprocessedRawInput);
  DiffNA <- PreNA - PostNA;
  print(DiffNA);
  
  # The last timepoint present in this file (the experiment length is not fixed).
  MaxTimeFrame <- max(UnprocessedRawInput$Timeframe);
  
  # Spatial selection: keep only objects within the valid imaging region of
  # the well (Loc_Y > 300 and Loc_X < 900). These bounds are pipeline-specific.
  UnprocessedRawInputSel <- UnprocessedRawInput %>% filter(Loc_Y > 300) %>% filter (Loc_X < 900);
  UnprocessedRawInput <- UnprocessedRawInputSel;
  
  
  ####  End of data cleaning and selection. ####
  
  
  #### Parallel object tracking: one well per worker ####
  
  # Start a parallel cluster. UsableCores was validated up front, before the
  # file loop, so it is guaranteed to be at least MinCoresRequired here.
  n_cores <- UsableCores
  cl <- parallel::makeCluster(n_cores)
  doParallel::registerDoParallel(cl);
  
  # Dummy initial value for the well index, useful when running the loop body
  # interactively for troubleshooting.
  ind <- 14;
  
  # For each well (indexed by ind), run object tracking in parallel. Results
  # from all workers are row-bound together into one master data frame.
  # .inorder = FALSE allows workers to return in any order (faster).
  MasterDataFrameOutput <- foreach(ind=1:numwells, .combine = 'rbind', .inorder = FALSE, 
                                   .packages = c('dplyr', 'FNN')) %dopar% {
                                     # The well this worker is responsible for.
                                     WellofInterest <- as.character(WellNames[ind,1]);
                                     
                                     print(WellofInterest);
                                     
                                     # Write a small marker file naming this well. It acts as a simple progress
                                     # indicator while the batch runs, and is deleted at the end of the worker.
                                     OutputFileName <- paste("ParallelFile", WellofInterest, ".csv");
                                     write.csv(WellofInterest, OutputFileName);
                                     
                                     
                                     # Extract just this well's rows from the cleaned data.
                                     WellDataFrame <- filter(UnprocessedRawInput, Well_Name == WellofInterest);
                                     
                                     # Default output: if nothing below assigns WellOutput, an empty NULL_WELL
                                     # data frame is returned. This also guarantees TrackedWellDF is never
                                     # referenced unless WellDataFrame actually had rows.
                                     WellOutput <- filter(UnprocessedRawInput, Well_Name == "NULL_WELL");
                                     
                                     if (nrow(WellDataFrame) == 0) {
                                       
                                       # No data for this well - WellOutput stays as the empty NULL_WELL frame.
                                       
                                     } else {
                                       
                                       # Run the nearest-neighbour tracking for this well.
                                       TrackedWellDF <- BH3ProfilingTrack(WellofInterest, toler, WellDataFrame);
                                       
                                       if (nrow(TrackedWellDF) > 0){
                                         
                                         # Determine the maximum CP_Object ID present among tracked objects.
                                         # na.rm = TRUE so NA values in CP_Object do not propagate to MaxTracked.
                                         # If every CP_Object is NA, max() returns -Inf; treat that as 0 tracked.
                                         MaxTracked <- suppressWarnings(max(TrackedWellDF$CP_Object, na.rm = TRUE));
                                         if (!is.finite(MaxTracked)){
                                           MaxTracked <- 0;
                                         }
                                         
                                         # Counter for re-numbered objects (produces gap-free IDs 1, 2, 3, ...).
                                         ActualTrackedObject <- 0;
                                         
                                         # Re-number the tracked objects so their IDs are consecutive with no
                                         # gaps, and accumulate them into WellOutput. The original CP_Object
                                         # IDs can be sparse because unmatched objects were dropped.
                                         for (PosObj in seq_len(MaxTracked)){
                                           TrackedObject <- filter(TrackedWellDF, CP_Object == PosObj)
                                           if (nrow(TrackedObject)>0){
                                             # This ID is in use: assign it the next consecutive number.
                                             ActualTrackedObject <- ActualTrackedObject + 1;
                                             TrackedObject$CP_Object <- ActualTrackedObject;
                                             
                                             # First object starts WellOutput; later objects are appended.
                                             if (ActualTrackedObject == 1){
                                               WellOutput <- TrackedObject;
                                             }
                                             
                                             if (ActualTrackedObject > 1){
                                               WellOutput <- rbind(WellOutput, TrackedObject);
                                             }
                                             
                                           }
                                         } #End CP Object correction loop
                                         
                                         # If no objects were actually tracked, return the empty NULL_WELL frame.
                                         if (ActualTrackedObject == 0){
                                           WellOutput <- filter(UnprocessedRawInput, Well_Name == "NULL_WELL");
                                         }
                                         
                                       } #End the if statement for trackedDF > 0
                                       
                                       # If nrow(TrackedWellDF) == 0, WellOutput remains the empty NULL_WELL frame.
                                       
                                     }#End the if/else statement for well data frame
                                     
                                     
                                     # Remove this well's progress-marker file now that the worker is finished.
                                     if (file.exists(OutputFileName)){ 
                                       file.remove(OutputFileName);
                                     }
                                     
                                     # Value returned by this worker; foreach row-binds it into the master frame.
                                     WellOutput
                                     
                                   }
  
  # All wells processed for this file: shut down the parallel cluster.
  parallel::stopCluster(cl);    
  
  
  #### Write the tracked results for this file ####
  
  # Build a plate- and cell-line-specific output file name, then save the
  # combined tracked-objects data frame as a CSV in the current folder.
  OutputFileName <- paste("TrackedObjects-Plate-", PlateIdentif, "-Cell-",CellIdentif , ".csv", sep="");
  
  write.csv(MasterDataFrameOutput, OutputFileName);
  
  print("Write");
  print(OutputFileName);
  
  
  ################ End of object tracking for this file. ################
  
  # (Placeholder) A QC step plotting the tracked objects could be added here.
  
  
}#End of loop over the files
```
