## Supplementary material for "Ramp-up dynamic BH3 profiling expands rapid functional drug testing to solid tumor core biopsies": ZIP of RUDBP pipeline: PrimaryTumor_DeltaPriming_v11.R

```
###############################################################################
# RTDBP-CyCIF Second Script -- Delta Priming Analysis
#
# Loops over every plate/cell pair listed in Analysis_Files.csv, enters each
# Analysis folder, and opens the two CyCIF-linked output files. For each pair
# it selects tumor cells, computes drug-induced apoptotic priming (DeltaPriming)
# relative to a per-peptide DMSO baseline, summarises priming per perturbation,
# tests each perturbation against DMSO, and writes summary tables and a series
# of plots (histograms, violin plots, and interactive scatter widgets).
###############################################################################

library(vroom);
library(tidyverse);
library(plotly);
library(htmlwidgets);
library(ggbeeswarm);
library(openxlsx);

# Set the directory to find the FileList.
setwd("C:/RTDBP/RUDBP_Primary/BatchAnalysis/16-Select_DeltaPriming");
FileListName <- "Analysis_Files.csv";
ListofFiles  <- read.csv(FileListName, header = TRUE, sep = ",");
totalfiles   <- nrow(ListofFiles);

indfile <-1;

for (indfile in 1:totalfiles) {
  
  # Identify the plate and cell line for this iteration.
  PlateOfInt <- ListofFiles$PlateID[indfile];
  CellOfInt  <- ListofFiles$CellID[indfile];
  
  # Move into the Analysis folder for this plate/cell.
  AnalysisFolder <- paste("C:/RTDBP/RUDBP_Primary/", PlateOfInt,
                          "/Analysis/", CellOfInt, sep = "");
  print(AnalysisFolder);
  
  # Skip gracefully if the folder is missing.
  if (!dir.exists(AnalysisFolder)) {
    print(paste("SKIP -- Analysis folder not found:", AnalysisFolder));
    next;
  }
  setwd(AnalysisFolder);
  
  # Subfolder for all plot outputs, to keep the Analysis folder uncluttered.
  # Absolute path so saveWidget places its dependency files correctly.
  DeltaPrimingDir <- file.path(AnalysisFolder, "DeltaPriming");
  if (!dir.exists(DeltaPrimingDir)) {
    dir.create(DeltaPrimingDir);
  }
  
  # Build the two file names.
  TimeResolvedFileName <- paste("OUTPUT_TimeResolved_CyCIFLinked_",
                                PlateOfInt, "_", CellOfInt, ".csv", sep = "");
  ObjectSummaryFileName <- paste("OUTPUT_ObjectSummary_CyCIFLinked_",
                                 PlateOfInt, "_", CellOfInt, ".csv", sep = "");
  
  # Skip gracefully if either file is missing.
  if (!file.exists(TimeResolvedFileName) || !file.exists(ObjectSummaryFileName)) {
    if (!file.exists(TimeResolvedFileName))
      print(paste("SKIP -- file not found:", TimeResolvedFileName));
    if (!file.exists(ObjectSummaryFileName))
      print(paste("SKIP -- file not found:", ObjectSummaryFileName));
    next;
  }
  
  # Open both files.
  TimeResolvedDF  <- as.data.frame(vroom(TimeResolvedFileName));
  ObjectSummaryDF <- as.data.frame(vroom(ObjectSummaryFileName));
  
  print(paste("Loaded:", TimeResolvedFileName,
              "(", nrow(TimeResolvedDF), "rows )"));
  print(paste("Loaded:", ObjectSummaryFileName,
              "(", nrow(ObjectSummaryDF), "rows )"));
  
  #### ---- ADD PROCESSING LOGIC HERE ---- ####
  
  # Open the EpCam/PanCK cutoff file. This file lives in the same Analysis
  # folder and always has exactly the columns EpCam and PanCK, with a single
  # row holding the intensity cutoffs that define a tumor cell.
  CutoffFileName <- "INPUT_EpCamPanCK_Cutoffs.csv";
  
  if (!file.exists(CutoffFileName)) {
    print(paste("SKIP -- cutoff file not found:", CutoffFileName));
    next;
  }
  
  CutoffDF    <- read.csv(CutoffFileName, header = TRUE, sep = ",");
  EpCamCutoff <- CutoffDF$EpCam[1];
  PanCKCutoff <- CutoffDF$PanCK[1];
  print(paste("Cutoffs -- EpCam >", EpCamCutoff, "| PanCK >", PanCKCutoff));
  
  # Select tumor cells: entries where BOTH EpCam and PanCK exceed their
  # respective cutoffs. Applied to each data frame independently.
  TimeResolvedDF_Tumor <- TimeResolvedDF %>%
    filter(EpCam > EpCamCutoff & PanCK > PanCKCutoff);
  
  ObjectSummaryDF_Tumor <- ObjectSummaryDF %>%
    filter(EpCam > EpCamCutoff & PanCK > PanCKCutoff);
  
  print(paste("TimeResolved tumor cells:", nrow(TimeResolvedDF_Tumor),
              "of", nrow(TimeResolvedDF)));
  print(paste("ObjectSummary tumor cells:", nrow(ObjectSummaryDF_Tumor),
              "of", nrow(ObjectSummaryDF)));
  
  # Write out the tumor-only ObjectSummary table for this plate/cell pair.
  ObjectSummaryTumorCSVName <- paste("OUTPUT_ObjectSummary_Tumor_",
                                     PlateOfInt, "_", CellOfInt, ".csv",
                                     sep = "");
  write.csv(ObjectSummaryDF_Tumor, file = ObjectSummaryTumorCSVName,
            row.names = FALSE);
  print(paste("Saved table:", ObjectSummaryTumorCSVName));

  # ---- Non-tumor cell subsets ----
  # Everything that does NOT meet the tumor cutoffs (EpCam > EpCamCutoff AND
  # PanCK > PanCKCutoff). These are the stromal / immune / other cells excluded
  # from all downstream analysis. Saved here for reference; not used further
  # in this script.
  ObjectSummaryDF_NonTumor <- ObjectSummaryDF %>%
    filter(!(EpCam > EpCamCutoff & PanCK > PanCKCutoff));

  TimeResolvedDF_NonTumor <- TimeResolvedDF %>%
    filter(!(EpCam > EpCamCutoff & PanCK > PanCKCutoff));

  print(paste("ObjectSummary non-tumor cells:", nrow(ObjectSummaryDF_NonTumor),
              "of", nrow(ObjectSummaryDF)));
  print(paste("TimeResolved non-tumor cells:", nrow(TimeResolvedDF_NonTumor),
              "of", nrow(TimeResolvedDF)));

  ObjectSummaryNonTumorCSVName <- paste("OUTPUT_ObjectSummary_NonTumor_",
                                        PlateOfInt, "_", CellOfInt, ".csv",
                                        sep = "");
  write.csv(ObjectSummaryDF_NonTumor, file = ObjectSummaryNonTumorCSVName,
            row.names = FALSE);
  print(paste("Saved table:", ObjectSummaryNonTumorCSVName));

  TimeResolvedNonTumorCSVName <- paste("OUTPUT_TimeResolved_NonTumor_",
                                       PlateOfInt, "_", CellOfInt, ".csv",
                                       sep = "");
  write.csv(TimeResolvedDF_NonTumor, file = TimeResolvedNonTumorCSVName,
            row.names = FALSE);
  print(paste("Saved table:", TimeResolvedNonTumorCSVName));


  # ---- Drug-induced apoptotic priming (dynamic BH3 profiling) ----
  # For each peptide, compute the mean TMREAUC of DMSO-treated cells, then
  # define DeltaPriming as that DMSO baseline minus each cell's own TMREAUC.
  
  # Mean TMREAUC of DMSO-treated cells, per peptide.
  DMSO_Baseline <- ObjectSummaryDF_Tumor %>%
    filter(Drug == "DMSO") %>%
    group_by(Peptides) %>%
    summarise(DMSO_Mean_TMREAUC = mean(TMREAUC, na.rm = TRUE),
              .groups = "drop");
  
  # Attach the per-peptide DMSO baseline to every cell and compute delta
  # priming = DMSO mean TMREAUC - this cell's TMREAUC.
  ObjectSummaryDF_Tumor <- ObjectSummaryDF_Tumor %>%
    left_join(DMSO_Baseline, by = "Peptides") %>%
    mutate(DeltaPriming = DMSO_Mean_TMREAUC - TMREAUC);
  
  
  # ---- Per-peptide CSV: raw DeltaPriming values, one column per perturbation ----
  # One file per peptide. Each UniquePerturb becomes its own column of raw
  # (cell-level) DeltaPriming values. Columns are different lengths (different
  # N per perturbation), so shorter columns are padded with NA to make a
  # rectangular table -- this is standard for this kind of wide CSV and is
  # not a sign of missing data within a column.
  for (ThisPeptide in unique(ObjectSummaryDF_Tumor$Peptides)) {
    
    PeptideRawData <- ObjectSummaryDF_Tumor %>%
      filter(Peptides == ThisPeptide, !is.na(DeltaPriming));
    if (nrow(PeptideRawData) == 0) next;
    
    # List of DeltaPriming vectors, one per UniquePerturb.
    PerturbList <- split(PeptideRawData$DeltaPriming,
                         PeptideRawData$UniquePerturb);
    
    # Column order: DMSO first, then the remaining perturbations
    # alphabetically -- same convention used for the violin plot x-axes.
    NonDMSOCols <- sort(setdiff(names(PerturbList), "DMSO"));
    ColOrder <- c(intersect("DMSO", names(PerturbList)), NonDMSOCols);
    PerturbList <- PerturbList[ColOrder];
    
    # Pad every vector to the length of the longest one with NA, then bind
    # into columns so write.csv produces a rectangular table.
    MaxLen <- max(lengths(PerturbList));
    PerturbListPadded <- lapply(PerturbList, function(Vals) {
      c(Vals, rep(NA, MaxLen - length(Vals)));
    });
    PeptideRawWide <- as.data.frame(PerturbListPadded, check.names = FALSE);
    
    SafePeptide <- gsub("[^A-Za-z0-9._-]", "_", ThisPeptide);
    PeptideRawCSVName <- paste("OUTPUT_DeltaPriming_RawByPerturb_",
                               SafePeptide, "_", PlateOfInt, "_", CellOfInt,
                               ".csv", sep = "");
    write.csv(PeptideRawWide, file = PeptideRawCSVName, row.names = FALSE,
              na = "");
    print(paste("Saved raw-by-perturbation table:", PeptideRawCSVName));
  }
  
  
  # ---- Mean / SD of DeltaPriming per perturbation, per peptide ----
  # New data frame: one row per Peptides x UniquePerturb, carrying the
  # requested descriptor columns plus mean and SD of DeltaPriming.
  DeltaPrimingSummary <- ObjectSummaryDF_Tumor %>%
    group_by(Peptides, Peptide_Conc, Drug, Drug_Conc_nM,
             Cell_Line, Unique_Plate_ID, UniquePerturb) %>%
    summarise(Mean_DeltaPriming = mean(DeltaPriming, na.rm = TRUE),
              SD_DeltaPriming   = sd(DeltaPriming, na.rm = TRUE),
              N_Cells           = sum(!is.na(DeltaPriming)),
              .groups = "drop");
  
  print(paste("DeltaPriming summary rows:", nrow(DeltaPrimingSummary)));
  
  
  # ---- Compare each non-DMSO UniquePerturb to DMSO ----
  # For each peptide, take the DMSO DeltaPriming distribution and test every
  # non-DMSO UniquePerturb against it with a Wilcoxon rank-sum test.
  # Swap wilcox.test for t.test if a parametric comparison is preferred.
  Perturb_DMSO_Comparison <- data.frame();
  
  for (ThisPeptide in unique(ObjectSummaryDF_Tumor$Peptides)) {
    
    PeptideData <- ObjectSummaryDF_Tumor %>%
      filter(Peptides == ThisPeptide, !is.na(DeltaPriming));
    
    DMSO_Values <- PeptideData %>%
      filter(Drug == "DMSO") %>%
      pull(DeltaPriming);
    
    # No DMSO cells for this peptide -> nothing to compare against.
    if (length(DMSO_Values) < 2) {
      print(paste("SKIP comparison -- too few DMSO cells for peptide:",
                  ThisPeptide));
      next;
    }
    
    for (ThisPerturb in unique(PeptideData$UniquePerturb)) {
      
      # Skip DMSO vs. itself.
      PerturbData <- PeptideData %>%
        filter(UniquePerturb == ThisPerturb);
      if (all(PerturbData$Drug == "DMSO")) next;
      
      PerturbValues <- PerturbData$DeltaPriming;
      if (length(PerturbValues) < 2) next;
      
      TestResult <- wilcox.test(PerturbValues, DMSO_Values);
      
      # Effect size: probability that a random perturbation cell exceeds a
      # random DMSO cell (a.k.a. probability of superiority / common-language
      # effect size). 0.5 = no difference; 0/1 = complete separation.
      # Derived from the Wilcoxon W statistic, so no extra computation cost.
      ProbSuperiority <- TestResult$statistic /
        (length(PerturbValues) * length(DMSO_Values));
      
      # Cliff's delta: rescales the above to -1..+1, sign shows direction.
      CliffsDelta <- 2 * ProbSuperiority - 1;
      
      # Standardized mean difference (pooled SD), an easier-to-explain measure.
      PooledSD <- sqrt((var(PerturbValues) + var(DMSO_Values)) / 2);
      StdMeanDiff <- if (PooledSD > 0) {
        (mean(PerturbValues) - mean(DMSO_Values)) / PooledSD;
      } else { NA_real_ };
      
      Perturb_DMSO_Comparison <- rbind(Perturb_DMSO_Comparison, data.frame(
        Peptides         = ThisPeptide,
        UniquePerturb    = ThisPerturb,
        N_DMSO           = length(DMSO_Values),
        N_Perturb        = length(PerturbValues),
        Mean_DMSO        = mean(DMSO_Values),
        Mean_Perturb     = mean(PerturbValues),
        P_Value          = TestResult$p.value,
        ProbSuperiority  = as.numeric(ProbSuperiority),
        CliffsDelta      = as.numeric(CliffsDelta),
        StdMeanDiff      = StdMeanDiff,
        stringsAsFactors = FALSE));
    }
  }
  
  # Multiple comparisons: many perturbations tested against one DMSO baseline.
  # Benjamini-Hochberg keeps the false discovery rate controlled.
  if (nrow(Perturb_DMSO_Comparison) > 0) {
    Perturb_DMSO_Comparison$P_Value_Adj <- p.adjust(
      Perturb_DMSO_Comparison$P_Value, method = "BH");
    print(paste("DMSO comparison rows:", nrow(Perturb_DMSO_Comparison)));
  } else {
    print("No DMSO comparisons could be computed.");
  }
  
  
  # ---- Export summary tables ----
  # Both tables are rebuilt each loop iteration; write them to disk so the
  # results for this plate/cell pair are preserved.
  DeltaPrimingSummaryName <- paste("OUTPUT_DeltaPrimingSummary_",
                                   PlateOfInt, "_", CellOfInt, ".csv",
                                   sep = "");
  write.csv(DeltaPrimingSummary, file = DeltaPrimingSummaryName,
            row.names = FALSE);
  print(paste("Saved table:", DeltaPrimingSummaryName));
  
  if (nrow(Perturb_DMSO_Comparison) > 0) {
    PerturbDMSOName <- paste("OUTPUT_Perturb_DMSO_Comparison_",
                             PlateOfInt, "_", CellOfInt, ".csv", sep = "");
    write.csv(Perturb_DMSO_Comparison, file = PerturbDMSOName,
              row.names = FALSE);
    print(paste("Saved table:", PerturbDMSOName));
  }
  
  
  # ---- Scatter: Mean Delta Priming AUC vs. Cliff's Delta ----
  # One interactive Plotly widget per peptide, from Perturb_DMSO_Comparison.
  if (nrow(Perturb_DMSO_Comparison) > 0) {
    for (ThisPeptide in unique(Perturb_DMSO_Comparison$Peptides)) {
      
      CliffPlotData <- Perturb_DMSO_Comparison %>%
        filter(Peptides == ThisPeptide);
      if (nrow(CliffPlotData) == 0) next;
      
      CliffPlot <- ggplot(CliffPlotData,
                          aes(x = Mean_Perturb, y = CliffsDelta,
                              colour = UniquePerturb)) +
        geom_point(size = 2) +
        labs(title = paste("Cliff's Delta vs. Mean Delta Priming --",
                           ThisPeptide),
             x = "Mean Delta Priming AUC",
             y = "Cliff's Delta",
             colour = "Perturbation") +
        theme_bw();
      
      CliffPlotly <- ggplotly(CliffPlot);
      
      SafePeptide <- gsub("[^A-Za-z0-9._-]", "_", ThisPeptide);
      CliffHTMLName <- file.path(DeltaPrimingDir,
                                 paste("PLOT_MeanVsCliffsDelta_", PlateOfInt,
                                       "_", CellOfInt, "_", SafePeptide,
                                       ".html", sep = ""));
      saveWidget(CliffPlotly, file = CliffHTMLName, selfcontained = TRUE);
      print(paste("Saved plot widget:", CliffHTMLName));
    }
  }
  
  
  # ---- Scatter: Mean Delta Priming AUC vs. Number of Cells ----
  # One interactive Plotly widget per peptide, from Perturb_DMSO_Comparison.
  if (nrow(Perturb_DMSO_Comparison) > 0) {
    for (ThisPeptide in unique(Perturb_DMSO_Comparison$Peptides)) {
      
      NCellPlotData <- Perturb_DMSO_Comparison %>%
        filter(Peptides == ThisPeptide);
      if (nrow(NCellPlotData) == 0) next;
      
      NCellPlot <- ggplot(NCellPlotData,
                          aes(x = Mean_Perturb, y = N_Perturb,
                              colour = UniquePerturb)) +
        geom_point(size = 2) +
        labs(title = paste("Cell Count vs. Mean Delta Priming --",
                           ThisPeptide),
             x = "Mean Delta Priming AUC",
             y = "Number of Cells",
             colour = "Perturbation") +
        theme_bw();
      
      NCellPlotly <- ggplotly(NCellPlot);
      
      SafePeptide <- gsub("[^A-Za-z0-9._-]", "_", ThisPeptide);
      NCellHTMLName <- file.path(DeltaPrimingDir,
                                 paste("PLOT_MeanVsNumCells_", PlateOfInt,
                                       "_", CellOfInt, "_", SafePeptide,
                                       ".html", sep = ""));
      saveWidget(NCellPlotly, file = NCellHTMLName, selfcontained = TRUE);
      print(paste("Saved plot widget:", NCellHTMLName));
    }
  }
  
  
  # ---- BIM vs. PUMA scatter ----
  # Only runs if DeltaPrimingSummary contains exactly the BIM and PUMA
  # peptides -- nothing more, nothing less. For each Drug x Drug_Conc_nM
  # combination, plot BIM Mean_DeltaPriming (x) against PUMA (y).
  PeptideSet <- sort(unique(DeltaPrimingSummary$Peptides));
  
  if (length(PeptideSet) == 2 &&
      all(PeptideSet == c("BIM", "PUMA"))) {
    
    # Reshape so each Drug x Drug_Conc_nM combo has a BIM and a PUMA column.
    BimPumaWide <- DeltaPrimingSummary %>%
      select(Drug, Drug_Conc_nM, Peptides, Mean_DeltaPriming) %>%
      pivot_wider(names_from = Peptides,
                  values_from = Mean_DeltaPriming) %>%
      filter(!is.na(BIM) & !is.na(PUMA));
    
    if (nrow(BimPumaWide) > 0) {
      BimPumaPlot <- ggplot(BimPumaWide,
                            aes(x = BIM, y = PUMA,
                                colour = Drug)) +
        geom_point(size = 2) +
        labs(title = "BIM vs. PUMA Mean Delta Priming",
             x = "BIM Mean Delta Priming AUC",
             y = "PUMA Mean Delta Priming AUC",
             colour = "Drug") +
        theme_bw();
      
      BimPumaPlotly <- ggplotly(BimPumaPlot);
      
      BimPumaHTMLName <- file.path(DeltaPrimingDir,
                                   paste("PLOT_BIMvsPUMA_", PlateOfInt, "_",
                                         CellOfInt, ".html", sep = ""));
      saveWidget(BimPumaPlotly, file = BimPumaHTMLName,
                 selfcontained = TRUE);
      print(paste("Saved plot widget:", BimPumaHTMLName));
    } else {
      print("BIM/PUMA scatter -- no Drug/Conc combos shared by both peptides.");
    }
  } else {
    print(paste("BIM/PUMA scatter skipped -- peptides present:",
                paste(PeptideSet, collapse = ", ")));
  }
  
  
  # ---- Histograms of DeltaPriming by perturbation ----
  # One interactive Plotly histogram per peptide, saved as a self-contained
  # HTML widget. Each perturbation (a drug at a specific concentration) is one
  # overlaid colored histogram. Cell lines are kept on separate widgets.
  # NumBins sets the bin width: fewer bins = wider bars.
  NumBins <- 25;
  for (ThisCellLine in unique(ObjectSummaryDF_Tumor$Cell_Line)) {
    
    CellPlotData <- ObjectSummaryDF_Tumor %>%
      filter(Cell_Line == ThisCellLine);
    if (nrow(CellPlotData) == 0) next;
    
    for (ThisPeptide in unique(CellPlotData$Peptides)) {
      
      PeptidePlotData <- CellPlotData %>%
        filter(Peptides == ThisPeptide);
      if (nrow(PeptidePlotData) == 0) next;
      
      PrimingPlot <- ggplot(PeptidePlotData,
                            aes(x = DeltaPriming, fill = UniquePerturb)) +
        geom_histogram(position = "identity", alpha = 0.4, bins = NumBins) +
        labs(title = paste("Delta Priming --", ThisCellLine, "--",
                           ThisPeptide),
             x = "Delta Priming (DMSO mean TMREAUC - cell TMREAUC)",
             y = "Cell count",
             fill = "Perturbation") +
        theme_bw();
      
      PrimingPlotly <- ggplotly(PrimingPlot);
      
      # Build a file-safe name (strip characters not allowed in file names).
      SafePeptide  <- gsub("[^A-Za-z0-9._-]", "_", ThisPeptide);
      SafeCellLine <- gsub("[^A-Za-z0-9._-]", "_", ThisCellLine);
      PrimingHTMLName <- file.path(DeltaPrimingDir,
                                   paste("PLOT_DeltaPriming_", PlateOfInt,
                                         "_", CellOfInt, "_", SafeCellLine,
                                         "_", SafePeptide, ".html",
                                         sep = ""));
      
      saveWidget(PrimingPlotly, file = PrimingHTMLName, selfcontained = TRUE);
      print(paste("Saved plot widget:", PrimingHTMLName));
      
      # Normalized version: each perturbation's histogram scaled so its bars
      # sum to 100%, so distribution shape can be compared across perturbations
      # with different cell counts. ..density.. * binwidth * 100 gives percent.
      PrimingBinWidth <- diff(range(PeptidePlotData$DeltaPriming,
                                    na.rm = TRUE)) / NumBins;
      
      PrimingPlotNorm <- ggplot(PeptidePlotData,
                                aes(x = DeltaPriming, fill = UniquePerturb)) +
        geom_histogram(aes(y = after_stat(density) * PrimingBinWidth * 100),
                       position = "identity", alpha = 0.4, bins = NumBins) +
        labs(title = paste("Delta Priming (normalized) --", ThisCellLine,
                           "--", ThisPeptide),
             x = "Delta Priming (DMSO mean TMREAUC - cell TMREAUC)",
             y = "Percent of cells (%)",
             fill = "Perturbation") +
        theme_bw();
      
      PrimingPlotlyNorm <- ggplotly(PrimingPlotNorm);
      
      PrimingHTMLNameNorm <- file.path(DeltaPrimingDir,
                                       paste("PLOT_DeltaPriming_Normalized_",
                                             PlateOfInt, "_", CellOfInt, "_",
                                             SafeCellLine, "_", SafePeptide,
                                             ".html", sep = ""));
      
      saveWidget(PrimingPlotlyNorm, file = PrimingHTMLNameNorm,
                 selfcontained = TRUE);
      print(paste("Saved plot widget:", PrimingHTMLNameNorm));
    }
  }
  
  
  # ---- Violin plots of DeltaPriming by perturbation ----
  # One static violin plot per peptide per cell line, saved as PNG. Each
  # UniquePerturb (drug + concentration) is one violin. DMSO is pinned to the
  # first (leftmost) position; all other perturbations are ordered left to
  # right from highest to lowest median DeltaPriming.
  for (ThisCellLine in unique(ObjectSummaryDF_Tumor$Cell_Line)) {
    
    CellViolinData <- ObjectSummaryDF_Tumor %>%
      filter(Cell_Line == ThisCellLine);
    if (nrow(CellViolinData) == 0) next;
    
    for (ThisPeptide in unique(CellViolinData$Peptides)) {
      
      PeptideViolinData <- CellViolinData %>%
        filter(Peptides == ThisPeptide,
               !is.na(DeltaPriming));
      if (nrow(PeptideViolinData) == 0) next;
      
      # Rank the non-DMSO perturbations by median DeltaPriming, high to low.
      # Change 'median' to 'mean' below if mean-based ranking is preferred.
      PerturbRank <- PeptideViolinData %>%
        filter(UniquePerturb != "DMSO") %>%
        group_by(UniquePerturb) %>%
        summarise(RankStat = median(DeltaPriming, na.rm = TRUE),
                  .groups = "drop") %>%
        arrange(desc(RankStat));
      
      # DMSO first, then the ranked perturbations.
      PerturbOrder <- c("DMSO", PerturbRank$UniquePerturb);
      PerturbOrder <- PerturbOrder[PerturbOrder %in%
                                     unique(PeptideViolinData$UniquePerturb)];
      
      PeptideViolinData <- PeptideViolinData %>%
        mutate(UniquePerturb = factor(UniquePerturb, levels = PerturbOrder));
      
      # X-axis label = drug + concentration only, built from the Drug and
      # Drug_Conc_nM columns.
      PerturbLabels <- PeptideViolinData %>%
        distinct(UniquePerturb, Drug, Drug_Conc_nM) %>%
        mutate(PerturbLabel = paste(Drug, Drug_Conc_nM));
      PerturbLabelVec <- setNames(PerturbLabels$PerturbLabel,
                                  PerturbLabels$UniquePerturb);
      
      ViolinPlot <- ggplot(PeptideViolinData,
                           aes(x = UniquePerturb, y = DeltaPriming,
                               fill = UniquePerturb)) +
        geom_violin(scale = "width", trim = FALSE, alpha = 0.6) +
        geom_boxplot(width = 0.1, outlier.size = 0.5, alpha = 0.8) +
        scale_x_discrete(labels = PerturbLabelVec) +
        labs(title = paste("Delta Priming --", ThisCellLine, "--",
                           ThisPeptide),
             x = "Perturbation (drug + concentration)",
             y = "Delta Priming (DMSO mean TMREAUC - cell TMREAUC)",
             fill = "Perturbation") +
        theme_bw() +
        theme(axis.text.x = element_text(angle = 90, hjust = 1, vjust = 0.5));
      
      # Build a file-safe name (strip characters not allowed in file names).
      SafePeptide  <- gsub("[^A-Za-z0-9._-]", "_", ThisPeptide);
      SafeCellLine <- gsub("[^A-Za-z0-9._-]", "_", ThisCellLine);
      ViolinPNGName <- file.path(DeltaPrimingDir,
                                 paste("PLOT_DeltaPriming_Violin_", PlateOfInt,
                                       "_", CellOfInt, "_", SafeCellLine, "_",
                                       SafePeptide, ".png", sep = ""));
      
      ggsave(filename = ViolinPNGName, plot = ViolinPlot,
             width = 10, height = 6, dpi = 300);
      print(paste("Saved violin plot:", ViolinPNGName));
    }
  }
  
  
  ###### Time resolved information ###############
  
  
  
  # ---- Faceted violin plots: Norm_TMRE by drug, across time points ----
  # One plot per peptide, from TimeResolvedDF_Tumor. Each Uniq_Drug_Conc
  # (drug + concentration) is one violin; facets split by TimeMin. Saved as
  # both an SVG and an interactive Plotly HTML widget.
  
  print("Making faceted violin plots - may take a while to render");
  
  # Uniq_Drug_Conc = drug + concentration. Built unconditionally here.
  TimeResolvedDF_Tumor$Uniq_Drug_Conc <- paste(TimeResolvedDF_Tumor$Drug,
                                               TimeResolvedDF_Tumor$Drug_Conc_nM);
  
  # ---- Time-resolved delta priming ----
  # Per peptide AND per time point, compute the mean Norm_TMRE of DMSO cells,
  # then define TimeDeltaPriming as that DMSO baseline minus each cell's own
  # Norm_TMRE. Time-resolved analogue of DeltaPriming; baseline matched on
  # Peptides + TimeMin.
  
  # Mean Norm_TMRE of DMSO cells, per peptide per time point.
  TimeDMSO_Baseline <- TimeResolvedDF_Tumor %>%
    filter(Drug == "DMSO") %>%
    group_by(Peptides, TimeMin) %>%
    summarise(Mean_TMRE_Norm_DMSO = mean(Norm_TMRE, na.rm = TRUE),
              .groups = "drop");
  
  # Attach the per-peptide, per-timepoint DMSO baseline to every cell and
  # compute time delta priming = DMSO mean Norm_TMRE - this cell's Norm_TMRE.
  TimeResolvedDF_Tumor <- TimeResolvedDF_Tumor %>%
    left_join(TimeDMSO_Baseline, by = c("Peptides", "TimeMin")) %>%
    mutate(TimeDeltaPriming = Mean_TMRE_Norm_DMSO - Norm_TMRE,
           TimeDeltaPrimingPercent = TimeDeltaPriming * 100);
  
  # Write out the tumor-only TimeResolved table, including Uniq_Drug_Conc,
  # TimeDeltaPriming, and TimeDeltaPrimingPercent, for this plate/cell pair.
  TimeResolvedTumorCSVName <- paste("OUTPUT_TimeResolved_Tumor_",
                                    PlateOfInt, "_", CellOfInt, ".csv",
                                    sep = "");
  write.csv(TimeResolvedDF_Tumor, file = TimeResolvedTumorCSVName,
            row.names = FALSE);
  print(paste("Saved table:", TimeResolvedTumorCSVName));
  
  # Write out BIM-only and PUMA-only subsets, independently of one another --
  # each is written whenever that peptide is present, regardless of whether
  # the other one is. Each workbook has one sheet per TimeMin.
  for (ThisPeptide in c("BIM", "PUMA")) {
    
    if (!(ThisPeptide %in% unique(TimeResolvedDF_Tumor$Peptides))) {
      print(paste("SKIP -- peptide not present in TimeResolvedDF_Tumor:",
                  ThisPeptide));
      next;
    }
    
    PeptideOnlyData <- TimeResolvedDF_Tumor %>%
      filter(Peptides == ThisPeptide);
    
    PeptideWorkbook <- createWorkbook();
    
    # One sheet per TimeMin, sorted ascending. Excel sheet names cap at 31
    # characters and disallow \ / ? * [ ] : -- "Time_<value>" is short and
    # safe for any numeric TimeMin.
    for (ThisTimeMin in sort(unique(PeptideOnlyData$TimeMin))) {
      
      TimeSheetData <- PeptideOnlyData %>%
        filter(TimeMin == ThisTimeMin);
      
      SheetName <- paste0("Time_", ThisTimeMin);
      addWorksheet(PeptideWorkbook, SheetName);
      writeData(PeptideWorkbook, SheetName, TimeSheetData);
    }
    
    PeptideOnlyXLSXName <- paste("OUTPUT_TimeResolved_Tumor_", ThisPeptide,
                                 "_", PlateOfInt, "_", CellOfInt, ".xlsx",
                                 sep = "");
    saveWorkbook(PeptideWorkbook, file = PeptideOnlyXLSXName,
                 overwrite = TRUE);
    print(paste("Saved workbook:", PeptideOnlyXLSXName));
  }
  
  
  for (ThisPeptide in unique(TimeResolvedDF_Tumor$Peptides)) {
    
    FacetVioData <- TimeResolvedDF_Tumor %>%
      filter(Peptides == ThisPeptide, !is.na(Norm_TMRE));
    if (nrow(FacetVioData) == 0) next;
    
    # X-axis order: DMSO first, then remaining perturbations by name.
    NonDMSO <- sort(unique(FacetVioData$Uniq_Drug_Conc[
      FacetVioData$Drug != "DMSO"]));
    DrugOrder <- c(grep("^DMSO", unique(FacetVioData$Uniq_Drug_Conc),
                        value = TRUE), NonDMSO);
    DrugOrder <- DrugOrder[DrugOrder %in% unique(FacetVioData$Uniq_Drug_Conc)];
    
    FacetVioPlot <- FacetVioData %>%
      ggplot(aes(x = Uniq_Drug_Conc, y = Norm_TMRE, fill = Uniq_Drug_Conc)) +
      geom_violin(scale = "width") +
      theme_classic() +
      theme(axis.text.x = element_text(angle = 45, hjust = 1),
            text = element_text(size = 10, family = "sans")) +
      labs(x = "Drug", y = "Normalized TMRE Intensity",
           title = paste("TMRE Intensity at different time points --",
                         ThisPeptide)) +
      stat_summary(fun = median, geom = "point", size = 1, colour = "black") +
      scale_x_discrete(limits = DrugOrder) +
      facet_wrap(~TimeMin);
    
    SafePeptide <- gsub("[^A-Za-z0-9._-]", "_", ThisPeptide);
    FacetVioBase <- file.path(DeltaPrimingDir,
                              paste("OUTPUT_VioPlot_Alltimes_", SafePeptide,
                                    "_", PlateOfInt, "_", CellOfInt,
                                    sep = ""));
    
    ggsave(filename = paste(FacetVioBase, ".svg", sep = ""),
           plot = FacetVioPlot, width = 14, height = 8, units = "in");
    
    FacetVioPlotly <- ggplotly(FacetVioPlot);
    saveWidget(FacetVioPlotly, paste(FacetVioBase, ".html", sep = ""),
               selfcontained = TRUE);
    
    print(paste("Completed faceted violin plot:", FacetVioBase));
  }
  
  
  # ---- Faceted violin plots: TimeDeltaPriming by drug, across time points ----
  # One interactive Plotly widget per peptide, from TimeResolvedDF_Tumor. Each
  # Uniq_Drug_Conc is one violin; facets split by TimeMin. Mirrors the Norm_TMRE
  # faceted violin above, but plots time-resolved delta priming instead.
  
  print("Making TimeDeltaPriming faceted violin plots - may take a while");
  
  for (ThisPeptide in unique(TimeResolvedDF_Tumor$Peptides)) {
    
    TimeVioData <- TimeResolvedDF_Tumor %>%
      filter(Peptides == ThisPeptide, !is.na(TimeDeltaPriming));
    if (nrow(TimeVioData) == 0) next;
    
    # X-axis order: DMSO first, then remaining perturbations by name.
    NonDMSO <- sort(unique(TimeVioData$Uniq_Drug_Conc[
      TimeVioData$Drug != "DMSO"]));
    DrugOrder <- c(grep("^DMSO", unique(TimeVioData$Uniq_Drug_Conc),
                        value = TRUE), NonDMSO);
    DrugOrder <- DrugOrder[DrugOrder %in% unique(TimeVioData$Uniq_Drug_Conc)];
    
    TimeVioPlot <- TimeVioData %>%
      ggplot(aes(x = Uniq_Drug_Conc, y = TimeDeltaPriming,
                 fill = Uniq_Drug_Conc)) +
      geom_violin(scale = "width") +
      theme_classic() +
      theme(axis.text.x = element_text(angle = 45, hjust = 1),
            text = element_text(size = 10, family = "sans")) +
      labs(x = "Drug", y = "Time Delta Priming",
           title = paste("Time Delta Priming at different time points --",
                         ThisPeptide)) +
      stat_summary(fun = median, geom = "point", size = 1, colour = "black") +
      scale_x_discrete(limits = DrugOrder) +
      facet_wrap(~TimeMin);
    
    SafePeptide <- gsub("[^A-Za-z0-9._-]", "_", ThisPeptide);
    TimeVioBase <- file.path(DeltaPrimingDir,
                             paste("OUTPUT_VioPlot_TimeDeltaPriming_",
                                   SafePeptide, "_", PlateOfInt, "_",
                                   CellOfInt, sep = ""));
    
    TimeVioPlotly <- ggplotly(TimeVioPlot);
    saveWidget(TimeVioPlotly, paste(TimeVioBase, ".html", sep = ""),
               selfcontained = TRUE);
    
    print(paste("Completed TimeDeltaPriming violin plot:", TimeVioBase));
  }
  
  
  # ---- Line plot: mean TimeDeltaPriming per perturbation over time ----
  # One interactive Plotly widget per peptide. Mean TimeDeltaPriming is taken
  # per Uniq_Drug_Conc per TimeMin; each perturbation is one line over time.
  
  # Mean TimeDeltaPriming per peptide x perturbation x time point.
  TimeDeltaPrimingMeans <- TimeResolvedDF_Tumor %>%
    group_by(Peptides, Uniq_Drug_Conc, TimeMin) %>%
    summarise(Mean_TimeDeltaPriming = mean(TimeDeltaPriming, na.rm = TRUE),
              .groups = "drop");
  
  for (ThisPeptide in unique(TimeDeltaPrimingMeans$Peptides)) {
    
    LinePlotData <- TimeDeltaPrimingMeans %>%
      filter(Peptides == ThisPeptide,
             !is.na(Mean_TimeDeltaPriming));
    if (nrow(LinePlotData) == 0) next;
    
    LinePlot <- ggplot(LinePlotData,
                       aes(x = TimeMin, y = Mean_TimeDeltaPriming,
                           colour = Uniq_Drug_Conc,
                           group = Uniq_Drug_Conc)) +
      geom_line() +
      geom_point(size = 1) +
      theme_classic() +
      labs(x = "Time (min)", y = "Mean Time Delta Priming",
           title = paste("Mean Time Delta Priming over time --", ThisPeptide),
           colour = "Perturbation");
    
    LinePlotly <- ggplotly(LinePlot);
    
    SafePeptide <- gsub("[^A-Za-z0-9._-]", "_", ThisPeptide);
    LinePlotName <- file.path(DeltaPrimingDir,
                              paste("PLOT_TimeDeltaPriming_Line_", SafePeptide,
                                    "_", PlateOfInt, "_", CellOfInt, ".html",
                                    sep = ""));
    saveWidget(LinePlotly, file = LinePlotName, selfcontained = TRUE);
    print(paste("Saved line plot widget:", LinePlotName));
  }
  
  
  # ---- Cell-level TimeDeltaPriming at the peak time, per Peptide x Perturb ----
  # For each peptide, find the single TimeMin at which TimeDeltaPriming is
  # highest, looking across all non-DMSO perturbations together (i.e. one
  # shared peak time per peptide, not a separate peak per Uniq_Drug_Conc).
  # "Highest" is judged by the MEDIAN TimeDeltaPriming at each time point
  # (more robust to outlier cells than the mean). Every perturbation for that
  # peptide -- including DMSO -- is then read out at that same time point, so
  # perturbations stay directly comparable to each other and to the DMSO
  # baseline.
  # DMSO is excluded only from the peak-finding step (PeptideTimeMedians
  # below) since it's the baseline, not a perturbation of interest, and
  # shouldn't influence which time point is chosen. DMSO IS included in the
  # final table, CSV, and plots once that peak time is fixed.
  # NOTE: assumes Well_Name, CP_Object, and UniqWellPertObjID are columns in
  # TimeResolvedDF_Tumor (carried through from the CyCIF-linked input file).
  # Verify these names match the actual file -- they are not used elsewhere
  # in this script and so were not checked against real data here.
  
  # Median TimeDeltaPriming per peptide per time point, computed directly
  # over every non-DMSO cell (pooled across perturbations) rather than
  # combining per-perturbation medians -- so perturbations with more cells
  # contribute proportionally more to the peak-time decision. DMSO excluded
  # here only.
  PeptideTimeMedians <- TimeResolvedDF_Tumor %>%
    filter(!is.na(TimeDeltaPriming), !grepl("^DMSO", Uniq_Drug_Conc)) %>%
    group_by(Peptides, TimeMin) %>%
    summarise(Median_TimeDeltaPriming = median(TimeDeltaPriming, na.rm = TRUE),
              .groups = "drop");
  
  # Peak time per peptide. If there's a tie for the max, slice_max keeps all
  # tied TimeMin rows by default, so ties are broken by taking the first
  # (earliest) one explicitly with with_ties = FALSE.
  PeakTimeLookup <- PeptideTimeMedians %>%
    group_by(Peptides) %>%
    slice_max(Median_TimeDeltaPriming, n = 1, with_ties = FALSE) %>%
    ungroup() %>%
    select(Peptides, PeakTimeMin = TimeMin);
  
  # Join the peak time back onto the lookup, then filter TimeResolvedDF_Tumor
  # down to exactly those Peptides x TimeMin rows -- i.e. each cell's
  # TimeDeltaPriming at its peptide's shared peak time only. DMSO cells are
  # included here even though they didn't help choose the peak time.
  PeakTimeDeltaPriming <- TimeResolvedDF_Tumor %>%
    inner_join(PeakTimeLookup, by = "Peptides") %>%
    filter(TimeMin == PeakTimeMin, !is.na(TimeDeltaPriming)) %>%
    select(Peptides,
           Uniq_Drug_Conc,
           PeakTimeMin,
           Well_Name,
           CP_Object,
           UniqWellPertObjID,
           TimeDeltaPriming);
  
  print(paste("Peak-time TimeDeltaPriming rows:", nrow(PeakTimeDeltaPriming)));
  
  PeakTimeDeltaPrimingName <- paste("OUTPUT_PeakTimeDeltaPriming_",
                                    PlateOfInt, "_", CellOfInt, ".csv",
                                    sep = "");
  write.csv(PeakTimeDeltaPriming, file = PeakTimeDeltaPrimingName,
            row.names = FALSE);
  print(paste("Saved table:", PeakTimeDeltaPrimingName));
  
  
  # ---- Excel workbook: shared-peak-time TimeDeltaPriming ----
  # One workbook per plate/cell. One sheet per Peptide (tab labelled with the
  # peptide name and its shared peak time). Within each sheet, one column per
  # Uniq_Drug_Conc -- values are TimeDeltaPriming, NA-padded to rectangular
  # so all columns are the same length. DMSO is pinned as the first column;
  # remaining perturbations follow in the order they appear in the data.
  # The shared-peak analysis has no ComparisonGroup (one peak time per peptide,
  # not per perturbation), so the tab key is Peptide alone.
  PeakTimeXLName <- paste("OUTPUT_PeakTimeDeltaPriming_",
                          PlateOfInt, "_", CellOfInt, ".xlsx", sep = "");
  PeakTimeWB <- openxlsx::createWorkbook();
  
  for (ThisPeptide in unique(PeakTimeDeltaPriming$Peptides)) {
    
    SheetData <- PeakTimeDeltaPriming %>% filter(Peptides == ThisPeptide);
    ThisPeakTime <- unique(SheetData$PeakTimeMin);
    
    # Column order: DMSO first, then remaining perturbations as they appear.
    ColOrder <- c("DMSO", setdiff(unique(SheetData$Uniq_Drug_Conc), "DMSO"));
    
    # Pivot to wide: one column per Uniq_Drug_Conc, values are TimeDeltaPriming.
    # NA-pad shorter columns automatically via pivot_wider's values_fn = list
    # and values_fill = NA.
    SheetWide <- SheetData %>%
      select(Uniq_Drug_Conc, TimeDeltaPriming) %>%
      group_by(Uniq_Drug_Conc) %>%
      mutate(RowIndex = row_number()) %>%
      ungroup() %>%
      pivot_wider(names_from = Uniq_Drug_Conc,
                  values_from = TimeDeltaPriming,
                  id_cols = RowIndex,
                  values_fill = NA) %>%
      select(-RowIndex) %>%
      select(any_of(ColOrder));
    
    # Tab name: peptide + peak time. Excel tab names are capped at 31 chars.
    SafeTab <- substr(paste0(gsub("[^A-Za-z0-9_]", "_", ThisPeptide),
                             "_t", ThisPeakTime), 1, 31);
    openxlsx::addWorksheet(PeakTimeWB, sheetName = SafeTab);
    openxlsx::writeData(PeakTimeWB, sheet = SafeTab, x = SheetWide);
  }
  
  openxlsx::saveWorkbook(PeakTimeWB, file = PeakTimeXLName, overwrite = TRUE);
  print(paste("Saved Excel workbook:", PeakTimeXLName));
  
  
  # ---- Violin plots of peak-time TimeDeltaPriming by perturbation ----
  # One static violin plot per peptide, from PeakTimeDeltaPriming. Each
  # Uniq_Drug_Conc is one violin, including DMSO. Ordered left to right from
  # highest to lowest median TimeDeltaPriming.
  for (ThisPeptide in unique(PeakTimeDeltaPriming$Peptides)) {
    
    PeakViolinData <- PeakTimeDeltaPriming %>%
      filter(Peptides == ThisPeptide, !is.na(TimeDeltaPriming));
    if (nrow(PeakViolinData) == 0) next;
    
    # Order perturbations by median TimeDeltaPriming, high to low.
    PerturbOrder <- PeakViolinData %>%
      group_by(Uniq_Drug_Conc) %>%
      summarise(RankStat = median(TimeDeltaPriming, na.rm = TRUE),
                .groups = "drop") %>%
      arrange(desc(RankStat)) %>%
      pull(Uniq_Drug_Conc);
    
    PeakViolinData <- PeakViolinData %>%
      mutate(Uniq_Drug_Conc = factor(Uniq_Drug_Conc, levels = PerturbOrder));
    
    PeakViolinPlot <- ggplot(PeakViolinData,
                             aes(x = Uniq_Drug_Conc, y = TimeDeltaPriming,
                                 fill = Uniq_Drug_Conc)) +
      geom_violin(scale = "width", trim = FALSE, alpha = 0.6) +
      geom_boxplot(width = 0.1, outlier.size = 0.5, alpha = 0.8) +
      labs(title = paste("Peak-Time Delta Priming --", ThisPeptide),
           x = "Perturbation (drug + concentration)",
           y = "Time Delta Priming (at peak time)",
           fill = "Perturbation") +
      theme_bw() +
      theme(axis.text.x = element_text(angle = 90, hjust = 1, vjust = 0.5));
    
    SafePeptide <- gsub("[^A-Za-z0-9._-]", "_", ThisPeptide);
    PeakViolinPNGName <- file.path(DeltaPrimingDir,
                                   paste("PLOT_PeakTimeDeltaPriming_Violin_",
                                         SafePeptide, "_", PlateOfInt, "_",
                                         CellOfInt, ".png", sep = ""));
    
    ggsave(filename = PeakViolinPNGName, plot = PeakViolinPlot,
           width = 10, height = 6, dpi = 300);
    print(paste("Saved violin plot:", PeakViolinPNGName));
  }
  
  
  # ---- Beeswarm plots of peak-time TimeDeltaPriming by perturbation ----
  # One static beeswarm plot per peptide, from PeakTimeDeltaPriming. Each
  # Uniq_Drug_Conc is one swarm of points (one point per cell), ordered the
  # same way as the violin plots above (highest to lowest median
  # TimeDeltaPriming) so the two are directly comparable side by side.
  for (ThisPeptide in unique(PeakTimeDeltaPriming$Peptides)) {
    
    PeakBeeData <- PeakTimeDeltaPriming %>%
      filter(Peptides == ThisPeptide, !is.na(TimeDeltaPriming));
    if (nrow(PeakBeeData) == 0) next;
    
    # Order perturbations by median TimeDeltaPriming, high to low (same
    # ranking logic as the violin plot, computed independently here since
    # each plot is built in its own loop over peptides).
    PerturbOrder <- PeakBeeData %>%
      group_by(Uniq_Drug_Conc) %>%
      summarise(RankStat = median(TimeDeltaPriming, na.rm = TRUE),
                .groups = "drop") %>%
      arrange(desc(RankStat)) %>%
      pull(Uniq_Drug_Conc);
    
    PeakBeeData <- PeakBeeData %>%
      mutate(Uniq_Drug_Conc = factor(Uniq_Drug_Conc, levels = PerturbOrder));
    
    PeakBeePlot <- ggplot(PeakBeeData,
                          aes(x = Uniq_Drug_Conc, y = TimeDeltaPriming,
                              colour = Uniq_Drug_Conc)) +
      geom_beeswarm(size = 0.7, cex = 0.8, alpha = 0.7) +
      stat_summary(fun = median, geom = "crossbar", width = 0.5,
                   colour = "black", linewidth = 0.4) +
      labs(title = paste("Peak-Time Delta Priming (beeswarm) --", ThisPeptide),
           x = "Perturbation (drug + concentration)",
           y = "Time Delta Priming (at peak time)",
           colour = "Perturbation") +
      theme_bw() +
      theme(axis.text.x = element_text(angle = 90, hjust = 1, vjust = 0.5));
    
    SafePeptide <- gsub("[^A-Za-z0-9._-]", "_", ThisPeptide);
    PeakBeePNGName <- file.path(DeltaPrimingDir,
                                paste("PLOT_PeakTimeDeltaPriming_Beeswarm_",
                                      SafePeptide, "_", PlateOfInt, "_",
                                      CellOfInt, ".png", sep = ""));
    
    ggsave(filename = PeakBeePNGName, plot = PeakBeePlot,
           width = 10, height = 6, dpi = 300);
    print(paste("Saved beeswarm plot:", PeakBeePNGName));
  }
  
  
  
  # ---- ALTERNATE: peak time per PERTURBATION, not shared across a peptide ----
  # This is a separate analysis from the shared-peak-time one above (that one
  # is left untouched). Here, instead of finding one peak time per peptide
  # (pooling all non-DMSO perturbations together), a peak time is found
  # independently for EACH perturbation (Uniq_Drug_Conc) within a peptide.
  # DMSO is still excluded from the peak-FINDING step (it's the baseline, not
  # a perturbation with a "peak" of its own), but for each perturbation's own
  # peak time, the matching DMSO cells AT THAT SAME TIME are pulled in
  # alongside it as that perturbation's dedicated comparison baseline.
  # Because different perturbations can land on different peak times, the same
  # underlying DMSO cells can appear more than once in the output table --
  # once for each perturbation whose peak time they get matched against. To
  # keep that unambiguous downstream (rather than merging all of a peptide's
  # DMSO cells into one bucket that would mix cells from different time
  # points), every row carries a ComparisonGroup column tagging which
  # perturbation's peak-time comparison it belongs to.
  # NOTE: assumes Well_Name, CP_Object, and UniqWellPertObjID are columns in
  # TimeResolvedDF_Tumor -- confirmed present via the Linker script's
  # TR_KeepCols list.
  
  # Median TimeDeltaPriming per peptide x perturbation x time point, over
  # non-DMSO cells only (DMSO excluded from peak-finding, same as above).
  PerturbTimeMedians <- TimeResolvedDF_Tumor %>%
    filter(!is.na(TimeDeltaPriming), Drug != "DMSO") %>%
    group_by(Peptides, Uniq_Drug_Conc, TimeMin) %>%
    summarise(Median_TimeDeltaPriming = median(TimeDeltaPriming, na.rm = TRUE),
              .groups = "drop");
  
  # Peak time per peptide x perturbation. Ties broken by taking the earliest
  # TimeMin (with_ties = FALSE), same convention as the shared-peak analysis.
  PerturbPeakTimeLookup <- PerturbTimeMedians %>%
    group_by(Peptides, Uniq_Drug_Conc) %>%
    slice_max(Median_TimeDeltaPriming, n = 1, with_ties = FALSE) %>%
    ungroup() %>%
    select(Peptides, Uniq_Drug_Conc, PeakTimeMin = TimeMin);
  
  # For each perturbation's own peak time, pull that perturbation's cells at
  # that time, plus the matching DMSO cells at that same time, both tagged
  # with ComparisonGroup = the perturbation name so they stay paired together.
  PerturbPeakTimeDeltaPriming <- data.frame();
  
  for (RowInd in seq_len(nrow(PerturbPeakTimeLookup))) {
    
    ThisPeptideRow  <- PerturbPeakTimeLookup$Peptides[RowInd];
    ThisPerturbRow  <- PerturbPeakTimeLookup$Uniq_Drug_Conc[RowInd];
    ThisPeakTimeRow <- PerturbPeakTimeLookup$PeakTimeMin[RowInd];
    
    # This perturbation's own cells at its own peak time.
    PerturbRows <- TimeResolvedDF_Tumor %>%
      filter(Peptides == ThisPeptideRow,
             Uniq_Drug_Conc == ThisPerturbRow,
             TimeMin == ThisPeakTimeRow,
             !is.na(TimeDeltaPriming)) %>%
      mutate(ComparisonGroup = ThisPerturbRow, PeakTimeMin = ThisPeakTimeRow);
    
    # DMSO cells at that same time point, tagged under this same
    # ComparisonGroup so they stay paired with the right perturbation.
    DMSORows <- TimeResolvedDF_Tumor %>%
      filter(Peptides == ThisPeptideRow,
             Drug == "DMSO",
             TimeMin == ThisPeakTimeRow,
             !is.na(TimeDeltaPriming)) %>%
      mutate(ComparisonGroup = ThisPerturbRow, PeakTimeMin = ThisPeakTimeRow);
    
    PerturbPeakTimeDeltaPriming <- rbind(PerturbPeakTimeDeltaPriming,
      bind_rows(PerturbRows, DMSORows) %>%
        select(Peptides, ComparisonGroup, Uniq_Drug_Conc, PeakTimeMin,
               Well_Name, CP_Object, UniqWellPertObjID, TimeDeltaPriming));
  }
  
  print(paste("Per-perturbation peak-time TimeDeltaPriming rows:",
              nrow(PerturbPeakTimeDeltaPriming)));
  
  PerturbPeakTimeDeltaPrimingName <- paste("OUTPUT_PerturbPeakTimeDeltaPriming_",
                                           PlateOfInt, "_", CellOfInt, ".csv",
                                           sep = "");
  write.csv(PerturbPeakTimeDeltaPriming, file = PerturbPeakTimeDeltaPrimingName,
            row.names = FALSE);
  print(paste("Saved table:", PerturbPeakTimeDeltaPrimingName));
  
  
  # ---- Excel workbook: per-perturbation peak-time TimeDeltaPriming ----
  # One workbook per plate/cell. One sheet per Peptide x ComparisonGroup
  # combination (e.g. "BIM_ABT263_1_t45", "PUMA_ABT263_1_t60"). Within each
  # sheet, one column per Uniq_Drug_Conc -- for this analysis the sheet will
  # always contain exactly two columns: the ComparisonGroup perturbation itself
  # and the DMSO cells drawn at that same peak time. NA-padded to rectangular.
  # DMSO is pinned as the first column.
  # Note: tab names are capped at 31 characters by Excel; long peptide names
  # or perturbation names will be truncated.
  PerturbPeakTimeXLName <- paste("OUTPUT_PerturbPeakTimeDeltaPriming_",
                                 PlateOfInt, "_", CellOfInt, ".xlsx", sep = "");
  PerturbPeakTimeWB <- openxlsx::createWorkbook();
  
  # Get the unique Peptide x ComparisonGroup combinations in the order they
  # appear in the data (preserves the order perturbations were processed above).
  SheetKeys <- PerturbPeakTimeDeltaPriming %>%
    select(Peptides, ComparisonGroup, PeakTimeMin) %>%
    distinct();
  
  for (KeyInd in seq_len(nrow(SheetKeys))) {
    
    ThisPeptide  <- SheetKeys$Peptides[KeyInd];
    ThisGroup    <- SheetKeys$ComparisonGroup[KeyInd];
    ThisPeakTime <- SheetKeys$PeakTimeMin[KeyInd];
    
    SheetData <- PerturbPeakTimeDeltaPriming %>%
      filter(Peptides == ThisPeptide, ComparisonGroup == ThisGroup);
    
    # DMSO pinned first, then the perturbation for this ComparisonGroup.
    ColOrder <- c("DMSO", setdiff(unique(SheetData$Uniq_Drug_Conc), "DMSO"));
    
    SheetWide <- SheetData %>%
      select(Uniq_Drug_Conc, TimeDeltaPriming) %>%
      group_by(Uniq_Drug_Conc) %>%
      mutate(RowIndex = row_number()) %>%
      ungroup() %>%
      pivot_wider(names_from = Uniq_Drug_Conc,
                  values_from = TimeDeltaPriming,
                  id_cols = RowIndex,
                  values_fill = NA) %>%
      select(-RowIndex) %>%
      select(any_of(ColOrder));
    
    # Tab name: peptide + ComparisonGroup + peak time, capped at 31 chars.
    SafeTab <- substr(paste0(gsub("[^A-Za-z0-9_]", "_", ThisPeptide), "_",
                             gsub("[^A-Za-z0-9_]", "_", ThisGroup),
                             "_t", ThisPeakTime), 1, 31);
    openxlsx::addWorksheet(PerturbPeakTimeWB, sheetName = SafeTab);
    openxlsx::writeData(PerturbPeakTimeWB, sheet = SafeTab, x = SheetWide);
  }
  
  openxlsx::saveWorkbook(PerturbPeakTimeWB, file = PerturbPeakTimeXLName,
                         overwrite = TRUE);
  print(paste("Saved Excel workbook:", PerturbPeakTimeXLName));
  
  
  # ---- Violin plots: per-perturbation peak-time TimeDeltaPriming ----
  # One plot per peptide, faceted by ComparisonGroup (one facet per
  # perturbation) so each perturbation is shown next to its own dedicated
  # DMSO comparison rather than being mixed with DMSO cells drawn at a
  # different perturbation's peak time. The facet strip label includes the
  # peak time used for that perturbation.
  for (ThisPeptide in unique(PerturbPeakTimeDeltaPriming$Peptides)) {
    
    PerturbPeakViolinData <- PerturbPeakTimeDeltaPriming %>%
      filter(Peptides == ThisPeptide, !is.na(TimeDeltaPriming));
    if (nrow(PerturbPeakViolinData) == 0) next;
    
    PerturbPeakViolinData <- PerturbPeakViolinData %>%
      mutate(FacetLabel = paste0(ComparisonGroup, " (peak t=", PeakTimeMin, ")"),
             Uniq_Drug_Conc = factor(Uniq_Drug_Conc,
                                     levels = c("DMSO",
                                                setdiff(unique(Uniq_Drug_Conc),
                                                        "DMSO"))));
    
    PerturbPeakViolinPlot <- ggplot(PerturbPeakViolinData,
                             aes(x = Uniq_Drug_Conc, y = TimeDeltaPriming,
                                 fill = Uniq_Drug_Conc)) +
      geom_violin(scale = "width", trim = FALSE, alpha = 0.6) +
      geom_boxplot(width = 0.1, outlier.size = 0.5, alpha = 0.8) +
      facet_wrap(~FacetLabel, scales = "free_x") +
      labs(title = paste("Per-Perturbation Peak-Time Delta Priming --",
                         ThisPeptide),
           x = "Perturbation (own peak time)",
           y = "Time Delta Priming (at that perturbation's peak time)",
           fill = "Condition") +
      theme_bw() +
      theme(axis.text.x = element_text(angle = 90, hjust = 1, vjust = 0.5));
    
    SafePeptide <- gsub("[^A-Za-z0-9._-]", "_", ThisPeptide);
    PerturbPeakViolinPNGName <- file.path(DeltaPrimingDir,
                                   paste("PLOT_PerturbPeakTimeDeltaPriming_Violin_",
                                         SafePeptide, "_", PlateOfInt, "_",
                                         CellOfInt, ".png", sep = ""));
    
    ggsave(filename = PerturbPeakViolinPNGName, plot = PerturbPeakViolinPlot,
           width = 12, height = 8, dpi = 300);
    print(paste("Saved violin plot:", PerturbPeakViolinPNGName));
  }
  
  
  # ---- Beeswarm plots: per-perturbation peak-time TimeDeltaPriming ----
  # Same faceting approach as the violin plots above.
  for (ThisPeptide in unique(PerturbPeakTimeDeltaPriming$Peptides)) {
    
    PerturbPeakBeeData <- PerturbPeakTimeDeltaPriming %>%
      filter(Peptides == ThisPeptide, !is.na(TimeDeltaPriming));
    if (nrow(PerturbPeakBeeData) == 0) next;
    
    PerturbPeakBeeData <- PerturbPeakBeeData %>%
      mutate(FacetLabel = paste0(ComparisonGroup, " (peak t=", PeakTimeMin, ")"),
             Uniq_Drug_Conc = factor(Uniq_Drug_Conc,
                                     levels = c("DMSO",
                                                setdiff(unique(Uniq_Drug_Conc),
                                                        "DMSO"))));
    
    PerturbPeakBeePlot <- ggplot(PerturbPeakBeeData,
                          aes(x = Uniq_Drug_Conc, y = TimeDeltaPriming,
                              colour = Uniq_Drug_Conc)) +
      geom_beeswarm(size = 0.7, cex = 0.8, alpha = 0.7) +
      stat_summary(fun = median, geom = "crossbar", width = 0.5,
                   colour = "black", linewidth = 0.4) +
      facet_wrap(~FacetLabel, scales = "free_x") +
      labs(title = paste("Per-Perturbation Peak-Time Delta Priming (beeswarm) --",
                         ThisPeptide),
           x = "Perturbation (own peak time)",
           y = "Time Delta Priming (at that perturbation's peak time)",
           colour = "Condition") +
      theme_bw() +
      theme(axis.text.x = element_text(angle = 90, hjust = 1, vjust = 0.5));
    
    SafePeptide <- gsub("[^A-Za-z0-9._-]", "_", ThisPeptide);
    PerturbPeakBeePNGName <- file.path(DeltaPrimingDir,
                                paste("PLOT_PerturbPeakTimeDeltaPriming_Beeswarm_",
                                      SafePeptide, "_", PlateOfInt, "_",
                                      CellOfInt, ".png", sep = ""));
    
    ggsave(filename = PerturbPeakBeePNGName, plot = PerturbPeakBeePlot,
           width = 12, height = 8, dpi = 300);
    print(paste("Saved beeswarm plot:", PerturbPeakBeePNGName));
  }
  
  
  
  ##### END PROCESSING FOR THIS FILE
  
} # end loop over files
```
