## Supplementary material for "Ramp-up dynamic BH3 profiling expands rapid functional drug testing to solid tumor core biopsies": ZIP of RUDBP pipeline: RTDBP-CyCIF_Linker_BATCH_V3.R

```
##################################################### LOAD LIBRARIES ###################################################
# Original libraries -- unchanged
library(forcats);
library(magrittr);
library(hrbrthemes);
#library(xlsx);
library(officer);
library(rvg);
library(RColorBrewer);
library(reshape2);
library(gridExtra);
library(DescTools);
library(vroom);
library(tidyverse);
library(ggplot2);
library(gganimate);
library(gifski);
library(png);
library(plotly);
library(ggthemes);
library(stringr);
library(htmlwidgets);
library(doParallel);

# NEW LIBRARIES (two additions):
#
# RANN  -- Approximate Nearest Neighbor search via a k-d tree.
#          Replaces the O(N^2) while-loop matcher with an O(N log N) spatial index.
#          Install once with: install.packages("RANN")
#
# foreach -- Already pulled in transitively by doParallel, but listed explicitly
#            so the %dopar% operator is always in scope.
#            Install once with: install.packages("foreach")
library(RANN);
library(foreach);


# =============================================================================
# FILE AVAILABILITY HELPER
# -----------------------------------------------------------------------------
# Some required input files (the tracked object summary, the CyCIF data
# export) are sometimes not yet present in FolderOfInt. This function checks
# for the file there first; if it's missing, it checks a known fallback
# directory for this plate/cell and copies the file into FolderOfInt if
# found there. If the file isn't in either location, the script stops
# entirely -- there's no way to proceed without it.
# =============================================================================
EnsureFileAvailable <- function(FileName, FolderOfInt, FallbackDir){
  
  LocalPath <- file.path(FolderOfInt, FileName);
  
  if (file.exists(LocalPath)){
    return(invisible(TRUE));
  }
  
  FallbackPath <- file.path(FallbackDir, FileName);
  
  if (file.exists(FallbackPath)){
    print(paste("'", FileName, "' not found in ", FolderOfInt,
                " -- copying from ", FallbackDir, sep = ""));
    file.copy(FallbackPath, LocalPath);
    return(invisible(TRUE));
  }
  
  stop(paste("Required file '", FileName, "' was not found in either:\n  ",
             FolderOfInt, "\n  ", FallbackDir,
             "\nStopping -- cannot proceed without this file.", sep = ""));
}


# =============================================================================
# PERFORMANCE CHANGES SUMMARY (V1 -> V2)
# -----------------------------------------------------------------------------
# 1. PARALLELISM ENABLED  -- changed %do% to %dopar% and set the cluster to
#    12 workers. Each well is independent, so this is embarrassingly parallel.
#    Expected gain: up to ~12x, depending on the number of physical/logical
#    processors available on the machine this is run on.
#
# 2. O(N^2) -> O(N log N) MATCHING  -- replaced the for/while distance loop
#    with RANN::nn2(), which builds a k-d tree over the RT coordinates and
#    queries it once per CyCIF cell in O(log N) instead of O(N).
#    Expected gain: 100x-1000x per well for typical cell counts.
#
# 3. INCREMENTAL RBIND ELIMINATED  -- the old code appended rows one at a time
#    inside the inner loop (O(N^2) memory copies). Now the matched rows are
#    extracted in one vectorised cbind after nn2 returns.
#
# 4. TYPE COERCION MOVED OUT OF LOOP  -- as.numeric() on CYCIF_X_Loc /
#    CYCIF_Y_Loc was previously called once per CyCIF cell (nrowCy times per
#    well). It is now called once, before the matching step.
#
# 5. ROW DELETION ELIMINATED  -- RT_DF[-NObj,] inside the loop forced a full
#    data-frame copy for every match. 1-to-1 matching is now enforced by
#    deduplicating the nn2 results by RT index (keeping the closest CyCIF match
#    for each RT cell), with no in-loop mutation of the data frame.
# =============================================================================


#Set the square tolerance for finding the other images
# NOTE: nn2 returns EUCLIDEAN distance (not squared). toler here is treated as
# a squared-distance threshold to preserve the original matching criterion
# (x^2 + y^2 < toler). If you want a radius in pixels, set toler = radius^2.
toler <- 5;


#Location of the file list
#Set the directory to find the FileList:
WorkingDirList <- "C:/RTDBP/RUDBP_Primary/BatchAnalysis/14-CyCIFLink";
FileListName <- "CyCIF_Link_Files.csv"
setwd(WorkingDirList);

#Determine the number of files to undergo the secondary analysis
ListofFiles <-read.csv(FileListName,header=TRUE, sep=",");
totalfiles <- nrow(ListofFiles);

#Dummy variable
indfile <- 1;

#Loop over all of the files
for (indfile in 1:totalfiles){
  
  # Get the name of the plate
  PlateOfInt <- ListofFiles$PlateID[indfile];
  CellOfInt <- ListofFiles$CellID[indfile];
  
  # Make the names of the folders
  FolderOfInt <- paste("C:/RTDBP/RUDBP_Primary/", PlateOfInt,"/CyCIF/",CellOfInt ,"/CyCIF", sep = "");
  print(FolderOfInt);
  
  # Change the working directory
  setwd(FolderOfInt);
  
  # Make the name of the files
  # Open the tracked object file
  TrackedFileName <- paste("OUTPUT_ObjectSummary_",PlateOfInt, "_",CellOfInt, ".csv", sep = "");
  
  # If this file isn't already in FolderOfInt, check the Analysis folder for
  # this plate/cell and copy it over. Stop the script entirely if it isn't
  # found in either location.
  TrackedFallbackDir <- paste("C:/RTDBP/RUDBP_Primary/", PlateOfInt, "/Analysis/", CellOfInt, sep = "");
  EnsureFileAvailable(TrackedFileName, FolderOfInt, TrackedFallbackDir);
  
  ObjectSummaryDF <- vroom(TrackedFileName);
  ObjectSummaryDF <- as.data.frame(ObjectSummaryDF);
  
  # Rename the well name for the object track file:
  # NOTE: this renames by column POSITION (3), not by column name. It's
  # fragile -- if the object_summary.csv export ever adds, removes, or
  # reorders a column upstream, this will silently rename the wrong column
  # instead of throwing an error. Left as-is for now, but worth switching to
  # a name-based rename (matching on "Well_Name") if that export format ever
  # changes.
  names(ObjectSummaryDF)[3] <- "Well_Name_RT";
  
  # Open the CyCIF Data file
  CC_Name <- "RTDBP_CYCIF_DATA.csv";
  
  # If this file isn't already in FolderOfInt, check the CellProfiler folder
  # for this plate/cell and copy it over. Stop the script entirely if it
  # isn't found in either location.
  CC_FallbackDir <- paste("C:/RTDBP/RUDBP_Primary/", PlateOfInt, "/CyCIF/", CellOfInt, "/CellProfiler", sep = "");
  EnsureFileAvailable(CC_Name, FolderOfInt, CC_FallbackDir);
  
  CC_Raw <- vroom(CC_Name, col_names = FALSE, skip= 2);
  CC_Headers <- vroom(CC_Name, col_names = FALSE, skip= 0, n_max = 2);
  
  ## Rename the CyCIF headers
  CC_Headers <- as.data.frame(CC_Headers);
  
  # Transpose
  CC_Headers<- as.data.frame(t(CC_Headers));
  names(CC_Headers)[1] <- "C1";
  names(CC_Headers)[2] <- "C2";
  
  # Create a column that merges the two ids
  CC_Headers <- CC_Headers %>% mutate(ColID = paste(C1, C2, sep = "_"));
  CC_Headers <- CC_Headers %>% select(matches("ColID"));
  
  # Correct the names in the column
  CC_Headers$ColID <- str_replace_all(CC_Headers$ColID, "Image_Metadata_Well", "Well_Name");
  CC_Headers$ColID <- str_replace_all(CC_Headers$ColID, "Image_Metadata_", "");
  CC_Headers$ColID <- str_replace_all(CC_Headers$ColID, "All_ObjectNumber", "ObjectNumber");
  
  # Rename the X and Y location of the registered cells
  CC_Headers$ColID <- str_replace_all(CC_Headers$ColID, "Nuc_Location_CenterMassIntensity_X_W1_CYC00", "CYCIF_X_Loc");
  CC_Headers$ColID <- str_replace_all(CC_Headers$ColID, "Nuc_Location_CenterMassIntensity_Y_W1_CYC00", "CYCIF_Y_Loc");
  
  # Rename the CyCIF RawData File
  names(CC_Raw) <- CC_Headers$ColID;
  
  
  # Merge with the live cell imaging data
  
  # Identify the wells where CyCIF was performed
  CyCIF_Wells <- unique(CC_Raw$Well_Name);
  NumCyWell <- length(CyCIF_Wells);
  
  
  # ---------------------------------------------------------------------------
  # CHANGE 1: cluster size set to 12 workers.
  # Tune this number based on how many logical processors are free on the
  # machine this is run on -- leave some headroom for the OS/UI and any other
  # jobs running at the same time.
  # ---------------------------------------------------------------------------
  cl <- parallel::makeCluster(12);
  doParallel::registerDoParallel(cl);
  
  # Capture the output directory now, before spinning up the cluster.
  # makeCluster() defaults to PSOCK workers on Windows, which are fresh R
  # sessions -- they do NOT inherit the working directory (or anything else)
  # from this parent process automatically. foreach() auto-exports variables
  # referenced in the loop body (including OutputDir) to each worker, and
  # OutputDir is used below to build an absolute path for the progress-file
  # writes, so this works correctly regardless of each worker's own working
  # directory.
  OutputDir <- getwd();
  
  # Dummy variable
  wellind <- 1;
  
  # ---------------------------------------------------------------------------
  # CHANGE 1 (continued): %do% -> %dopar%
  # Added 'RANN' to .packages so each worker has the nn2() function available.
  # ---------------------------------------------------------------------------
  MasterDataFrameOutput <- foreach(wellind = 1:NumCyWell,
                                   .combine   = 'rbind',
                                   .inorder   = FALSE,
                                   .packages  = c('dplyr', 'RANN')) %dopar% {
                                     
                                     # Initialize the matched objects counter
                                     MatchedObjects <- 0;
                                     
                                     # Identify the well of interest
                                     WellOfInt <- CyCIF_Wells[wellind];
                                     
                                     # Progress marker file (same pattern as the original)
                                     OutputFileName <- file.path(OutputDir, paste("ParallelFile", WellOfInt, ".csv"));
                                     write.csv(MatchedObjects, OutputFileName);
                                     
                                     # Get the CyCIF data from the well of interest
                                     CyCIF_DF <- CC_Raw %>% filter(Well_Name == WellOfInt);
                                     
                                     # Get the RT-DBP data from the well of interest
                                     RT_DF <- ObjectSummaryDF %>% filter(Well_Name_RT == WellOfInt);
                                     
                                     # Determine the number of rows
                                     nrowCy <- nrow(CyCIF_DF);
                                     nrowRT  <- nrow(RT_DF);
                                     
                                     # Build the empty-result template (same approach as original: filter for
                                     # an impossible well name so the schema is correct but zero rows are returned)
                                     NullRT  <- RT_DF    %>% filter(Well_Name_RT == "XYZ");
                                     NullCYC <- CyCIF_DF %>% filter(Well_Name    == "XYZ");
                                     MergedData <- cbind(NullRT, NullCYC);
                                     
                                     # Only attempt matching if both data frames have rows
                                     if (nrowCy > 0 && nrowRT > 0) {
                                       
                                       # -----------------------------------------------------------------------
                                       # CHANGE 4: type coercion moved OUTSIDE the per-cell loop.
                                       # In V1 this ran nrowCy times per well; now it runs once.
                                       # -----------------------------------------------------------------------
                                       CyCIF_DF$CYCIF_X_Loc <- as.numeric(CyCIF_DF$CYCIF_X_Loc);
                                       CyCIF_DF$CYCIF_Y_Loc <- as.numeric(CyCIF_DF$CYCIF_Y_Loc);
                                       
                                       # -----------------------------------------------------------------------
                                       # CHANGES 2, 3, 5: replace the for/while O(N^2) loop with nn2().
                                       #
                                       # nn2() builds a k-d tree on RT_coords (the "reference" set) and for
                                       # each point in Cy_coords (the "query" set) returns:
                                       #   nn.idx   -- row index of the nearest RT cell
                                       #   nn.dists -- Euclidean distance to that nearest RT cell
                                       #
                                       # This is equivalent to the original while loop but runs in O(N log N)
                                       # instead of O(N^2), and returns results for all cells at once so no
                                       # in-loop rbind or RT_DF mutation is needed.
                                       # -----------------------------------------------------------------------
                                       
                                       # Build coordinate matrices (one row per cell)
                                       RT_coords <- cbind(RT_DF$FinalXLoc,       RT_DF$FinalYLoc);
                                       Cy_coords <- cbind(CyCIF_DF$CYCIF_X_Loc,  CyCIF_DF$CYCIF_Y_Loc);
                                       
                                       # Find the single nearest RT neighbor for every CyCIF cell.
                                       # searchtype = "standard" gives exact nearest neighbors (not approximate).
                                       nn_result <- nn2(data        = RT_coords,
                                                        query       = Cy_coords,
                                                        k           = 1,
                                                        searchtype  = "standard");
                                       
                                       # nn2 returns Euclidean distance; the original code compared squared
                                       # distance against toler. Convert to squared distance to preserve the
                                       # identical matching criterion (no change in which cells match).
                                       sq_dists   <- nn_result$nn.dists[, 1]^2;
                                       nn_RT_idx  <- nn_result$nn.idx[, 1];
                                       
                                       # Keep only CyCIF cells whose nearest RT neighbor is within tolerance
                                       within_tol <- sq_dists < toler;
                                       
                                       if (any(within_tol)) {
                                         
                                         Cy_matched <- which(within_tol);          # CyCIF row indices with a match
                                         RT_matched  <- nn_RT_idx[within_tol];     # corresponding RT row indices
                                         
                                         # -----------------------------------------------------------------------
                                         # CHANGE 5: enforce 1-to-1 matching (the original achieved this by
                                         # deleting matched RT rows from RT_DF). Here we deduplicate by RT index,
                                         # keeping whichever CyCIF cell was closest when two CyCIF cells both
                                         # claim the same RT cell.
                                         # -----------------------------------------------------------------------
                                         match_df <- data.frame(
                                           Cy_idx   = Cy_matched,
                                           RT_idx   = RT_matched,
                                           sq_dist  = sq_dists[within_tol]
                                         );
                                         
                                         # For each RT cell, keep only the CyCIF cell with the smallest distance
                                         match_df <- match_df %>%
                                           group_by(RT_idx) %>%
                                           slice_min(order_by = sq_dist, n = 1, with_ties = FALSE) %>%
                                           ungroup();
                                         
                                         MatchedObjects <- nrow(match_df);
                                         
                                         # Log matches (mirrors the original print statement)
                                         message(CellOfInt, " - ", WellOfInt, " - matched ", MatchedObjects, " objects");
                                         
                                         # -----------------------------------------------------------------------
                                         # CHANGE 3: single vectorised cbind instead of row-by-row rbind.
                                         # -----------------------------------------------------------------------
                                         MergedData <- cbind(
                                           RT_DF[match_df$RT_idx, ],
                                           CyCIF_DF[match_df$Cy_idx, ]
                                         );
                                         
                                       } # end if any matches
                                       
                                     } # end if both frames non-empty
                                     
                                     # Delete the temporary progress file
                                     if (file.exists(OutputFileName)){
                                       file.remove(OutputFileName);
                                     }
                                     
                                     # Output to bind (returned to foreach .combine = 'rbind')
                                     MergedData
                                     
                                   } # end %dopar% loop over wells
  
  
  parallel::stopCluster(cl);
  
  
  # Save the csv file of column names so that these can be chosen later
  OutputColNames <- as.data.frame(names(MasterDataFrameOutput));
  names(OutputColNames)[1] <- "OutputCols";
  write.csv(OutputColNames, "OUTPUT_ColumnNames.csv");
  
  # Save the csv file of the linked data
  write.csv(MasterDataFrameOutput, "OUTPUT_MergedOutput.csv");
  
} # End loop over files
```
