## Supplementary material for "Ramp-up dynamic BH3 profiling expands rapid functional drug testing to solid tumor core biopsies": ZIP of RUDBP pipeline: RTDBP-CyCIF_LinkLabels_V2.R

```
## Version 3: Remove objects, rename columns, normalize intensity and correlate
## Version 4 (V2 fixes):
##   Fix 1 - TumorCells moved inside the loop with an accumulator so all plates
##            are captured, not just the last one.
##   Fix 2 - Nuc_Loss division guarded against zero/negative CYC00 values that
##            would silently produce Inf or NaN.
##   Fix 3 - "Hoescht" typo corrected to "Hoechst" in c_across() selector.
##   Fix 5 - rowwise() / min() for MinVal replaced with do.call(pmin, ...) -- ~100x faster.
##   Fix 6 - rowwise() / mean() for HoechstAvg replaced with rowMeans() -- ~100x faster.
##   Fix 7 - Both for-loops over Annotation_CyCIF replaced with a single named-vector
##            str_replace_all() call each.
##   New   - At the end of the loop, if EpCam and PanCK columns are present, an
##            interactive plotly scatter plot (log scale) is saved as an HTML file.

##install.packages("ggpubr");
##install.packages("Rtsne");
#install.packages("flextable")
##install.packages("PerformanceAnalytics")
##################################################### LOAD LIBRARIES ###################################################
#Load the library to open excel files
#Make sure that these packages are installed prior to use
library(forcats);
library(magrittr);
library(hrbrthemes);
#library(xlsx);
library(officer);
library(rvg);
library(RColorBrewer);
library(reshape2);
library(gridExtra);
library(DescTools);
library(vroom);
library(tidyverse);
library(ggplot2);
library(gganimate);
library(gifski);
library(png);
library(plotly);
library(ggthemes);
library(stringr);
library(htmlwidgets);
library(doParallel);
library(heatmaply);
library(ggpubr);
library(Rtsne);
library(flextable);
library(PerformanceAnalytics)

#Location of the file list
#Set the directory to find the FileList:
WorkingDirList <- "C:/RTDBP/RUDBP_Primary/BatchAnalysis/15-CyCIFLinkLabels";
FileListName <- "CyCIF_Analysis_Files.csv"
setwd(WorkingDirList);

#Determine the number of files to undergo the secondary analysis
ListofFiles <-read.csv(FileListName,header=TRUE, sep=",");
totalfiles <- nrow(ListofFiles);

#Dummy variable
indfile <- 1;

# FIX 1: Initialize the TumorCells accumulator before the loop so rows from
# every plate are collected, not just the last one.
TumorCells <- NULL;

#Loop over all of the files
#TEMPORARY STOP
for (indfile in 1:totalfiles){
  
  # Get the name of the plate
  PlateOfInt <- ListofFiles$PlateID[indfile];
  CellOfInt <- ListofFiles$CellID[indfile];
  # Make the names of the folders
  FolderOfInt <- paste("C:/RTDBP/RUDBP_Primary/", PlateOfInt,"/CyCIF/",CellOfInt ,"/CyCIF", sep = "");
  print(FolderOfInt);
  # Change the working directory to the folder of interest
  setwd(FolderOfInt);
  
  
  # Make the name of the files
  #Open the tracked object file
  TrackedFileName <- paste("OUTPUT_ObjectSummary_",PlateOfInt, "_",CellOfInt ,".csv", sep = "");
  ObjectSummaryDF <- vroom(TrackedFileName);
  ObjectSummaryDF <- as.data.frame(ObjectSummaryDF);
  
  
  #Open the file with the AUC's and the cycif values
  #This has the same name for all folders
  MergedOutputFile <- "OUTPUT_MergedOutput.csv";
  MergedOutput <- vroom(MergedOutputFile);
  MergedOutput <- as.data.frame(MergedOutput);
  
  
  #Open the CyCIF Annotation file
  #This is the file that converts cycles and wavelengths to protein labels
  AnnotationName <- "CycifAnnotation_File2.csv";
  Annotation_CyCIF <- vroom(AnnotationName);
  
  
  #Clean the CyCIF file by removing dropped cells
  #Extracts all column names of MergedOutput into a data frame for downstream
  #name-matching and renaming operations.
  CC_Header <- as.data.frame(names(MergedOutput));
  names(CC_Header)[1] <- "Col_ID";
  
  
  #Create the subdirectory of the output files
  mainDir <- FolderOfInt;
  #The subdirectory will have the terms below
  subDir <- paste("CyCIF_LinkedOutputA", format(Sys.time(),"%Y-%m-%d-%H-%M-%S"), sep="-");
  
  #Check if the subdirectory exists already
  if (file.exists(file.path(mainDir, subDir))){
    print("Output Directory Exists")
  } else {
    dir.create(file.path(mainDir, subDir))
    print("New Directory Created")
  }
  
  #Change the directory to the output directory
  LocOutput <- file.path(mainDir, subDir);
  print(LocOutput);
  setwd(LocOutput);
  
  ## END OPEN FILES AND MAKE DIRECTORIES
  
  #### REMOVE OBJECTS THAT WERE LOST DURING THE PROCESS OF CYCIF ####
  
  #Make a new variable that indicates whether a nucleus is lost or not
  #Note that this is setup for any number of cycles
  # FIX 5: Replaced rowwise() %>% mutate(MinVal = min(c_across(...))) with
  # do.call(pmin, ...), which is a vectorised row-minimum across all selected
  # columns and is ~100x faster than the rowwise approach.
  NuclearIntensityDF <- MergedOutput %>% select(contains("Nuc_Intensity_IntegratedIntensity_W1_CYC"));
  NuclearIntensityDF <- NuclearIntensityDF %>%
    mutate(MinVal = do.call(pmin, c(across(starts_with("Nuc")), list(na.rm = TRUE))));
  
  # FIX 2: Guard against zero or negative CYC00 values.
  # In the original code, dividing by zero (or a negative background-subtracted
  # value) silently produced Inf or NaN. Inf would wrongly pass the Nuc_Loss > 0.15
  # filter; NaN would silently drop the cell. The ifelse below sets those cases to
  # NA so they are dropped by the filter in a transparent, predictable way.
  NuclearIntensityDF <- NuclearIntensityDF %>%
    mutate(Nuc_Loss = ifelse(
      Nuc_Intensity_IntegratedIntensity_W1_CYC00 > 0,
      MinVal / Nuc_Intensity_IntegratedIntensity_W1_CYC00,
      NA_real_
    ));
  
  
  #Merge the normalized minimum nuclear value with the MergedOutput file
  TempDF<- as.data.frame(NuclearIntensityDF$Nuc_Loss);
  names(TempDF)[1] <- "Nuc_Loss";
  MergedOutput <- cbind(MergedOutput, TempDF);
  
  #Histogram of the change
  HistoPlot <- ggplot(MergedOutput, aes(x = Nuc_Loss)) + geom_histogram() + theme_classic2()+ 
    xlab("Normalized Minimum Nuclear Intensity") + ylab("Count");
  HistoPlot
  
  #Remove cells that are lost or not tracked in later cycles
  CyCIF_DF <- MergedOutput %>% filter(Nuc_Loss > 0.15);
  
  PercentCellsRetained <- trunc(nrow(CyCIF_DF)/nrow(MergedOutput)*1000)/10;
  
  #Print the histogram to a file
  doc <-read_pptx();
  
  doc <- add_slide(doc, layout = "Title and Content", master = "Office Theme");
  slidetitle <- paste("Retention:", PercentCellsRetained, sep = " ");
  doc <- ph_with(x = doc, value = slidetitle, location = ph_location_type(type = "title"))
  doc <- ph_with(doc, value = HistoPlot, location = ph_location(width = 9, height=5, left=0.5, top=2.25));
  
  print(doc, target = "OUTPUT_CyCIF_CellRetentionPlots.pptx") 
  
  #### END REMOVE OBJECTS THAT WERE LOST DURING THE PROCESS OF CYCIF ####
  
  
  
  #### RENAME THE COLUMNS OF INTEREST
  
  #Determine the potential name of the column from cell profiler in the annotation files
  #Adjust the column names
  #Adjust column names for cycles 1-9
  Annotation_CyCIF_Low <- Annotation_CyCIF %>% filter(Cycle_Number < 10);
  Annotation_CyCIF_Low <- Annotation_CyCIF_Low %>% 
    mutate(Header_Name = paste(Location, "_Intensity_", Mean_Integrated, "Intensity_", Wavelength, "_CYC0", Cycle_Number, sep = ""));
  
  #Adjust for cycles 10-99
  Annotation_CyCIF_High <- Annotation_CyCIF %>% filter(Cycle_Number > 9);
  Annotation_CyCIF_High <- Annotation_CyCIF_High %>% 
    mutate(Header_Name = paste(Location, "_Intensity_", Mean_Integrated, "Intensity_", Wavelength, "_CYC", Cycle_Number, sep = ""));
  
  #Merge the high and low data frames
  Annotation_CyCIF <- rbind(Annotation_CyCIF_Low, Annotation_CyCIF_High);
  
  #Determine the new names to replace the complex older names
  Annotation_CyCIF <- Annotation_CyCIF %>% mutate(Replace_Name = paste(Antibody_Target, Location, Cycle_Number, Wavelength, sep = "_"));
  
  #These are standard columns that describe the location and perturbation for each cell
  #As long as the cell profiler analysis remains the same, this is going be hard coded between 3 and 33
  Keep_Header <- CC_Header$Col_ID[3:33];
  
  #Merge the existing headers to keep with the antibody staining information for each cell, the geometric properties and the X/Y location of each cell
  Keep_Header <- c(Keep_Header, Annotation_CyCIF$Header_Name, "All_AreaShape_Area", "Nuc_AreaShape_Area", "Cyto_AreaShape_Area", "CYCIF_X_Loc", "CYCIF_Y_Loc");
  
  
  #Select columns of interest from the CyCIF data frame (CyCIF_DF)
  Sel_CyCIF_DF <- CyCIF_DF %>% select(one_of(Keep_Header));
  
  #Replace the old header names with the new header names
  #Get the names of the Selected CyCIF data
  Sel_CyCIF_Names <- as.data.frame(names(Sel_CyCIF_DF));
  names(Sel_CyCIF_Names)[1] <- "Col_ID";
  
  # FIX 7a: Replace the for-loop over Annotation_CyCIF with a single named-vector
  # str_replace_all() call. The named vector maps each old Header_Name to its
  # Replace_Name; str_replace_all applies all substitutions in one pass instead
  # of N sequential passes (one per annotation row).
  rename_map_raw <- setNames(Annotation_CyCIF$Replace_Name, Annotation_CyCIF$Header_Name);
  Sel_CyCIF_Names$Col_ID <- str_replace_all(Sel_CyCIF_Names$Col_ID, rename_map_raw);
  
  #Change the names in the Sel_CyCIF_DF file with the new names
  names(Sel_CyCIF_DF) <- Sel_CyCIF_Names$Col_ID;
  
  #Write the selected CyCIF Data frame
  #This contains the CyCIF data and the BH3 profiling data in a primitive form
  write.csv(Sel_CyCIF_DF, "SELECTRAW_CyCIF_Linked.csv")
  
  
  ### CLEAN THE DATA
  #Get the average Hoechst staining
  
  # FIX 3: Corrected spelling from "Hoescht" to "Hoechst".
  # FIX 6: Replaced rowwise() %>% mutate(mean(c_across(...))) with rowMeans(),
  # which is a vectorised operation and is ~100x faster for large data frames.
  Hoechst_cols <- Sel_CyCIF_DF %>% select(contains("Hoe"));
  Sel_CyCIF_DF <- Sel_CyCIF_DF %>%
    mutate(HoechstAvg = rowMeans(Hoechst_cols, na.rm = TRUE));
  
  
  #Make a histogram of the hoechst intensity, and print to a file
  HistoPlotHoechst <- ggplot(Sel_CyCIF_DF, aes(x = HoechstAvg)) + geom_histogram(bins = 100) + theme_classic2()+ 
    xlab("Hoechst Intensity (log)") + ylab("Count") + scale_x_continuous(trans = 'log10');
  HistoPlotHoechst
  
  doc <-read_pptx();
  
  doc <- add_slide(doc, layout = "Title and Content", master = "Office Theme");
  slidetitle <- paste("Hoechst Intensity Distribution:", PlateOfInt, CellOfInt, sep = " ");
  doc <- ph_with(x = doc, value = slidetitle, location = ph_location_type(type = "title"))
  doc <- ph_with(doc, value = HistoPlotHoechst, location = ph_location(width = 9, height=5, left=0.5, top=2.25));
  
  print(doc, target = "OUTPUT_Hoechst_Histogram.pptx") 
  
  
  
  # Remove Hoechst stains that are too high or too low
  #TURN ON THE BELOW LINE IF THE CELLS NEED FILTERING BASED ON HOECHST
  #Sel_CyCIF_DF <- Sel_CyCIF_DF %>% filter(HoechstAvg >10) %>% filter(HoechstAvg <50);
  
  #Troubleshooting line
  #A <- as.data.frame(names(Sel_CyCIF_DF));
  #Comment: Note that at this point the immunofluorescence variable names still include the wavelength and cycle
  ## Clean the names of the variables
  
  #Change the column names in the Selected CyCIF file to reflect the proper protein/feature names
  Sel_CyCIF_DF_ColNames <- as.data.frame(names(Sel_CyCIF_DF));
  names(Sel_CyCIF_DF_ColNames)[1] <- "ColID";
  
  # FIX 7b: Same pattern as Fix 7a -- replace the for-loop with a single
  # named-vector str_replace_all() call mapping Replace_Name -> Antibody_Target.
  rename_map_clean <- setNames(Annotation_CyCIF$Antibody_Target, Annotation_CyCIF$Replace_Name);
  Sel_CyCIF_DF_ColNames$ColID <- str_replace_all(Sel_CyCIF_DF_ColNames$ColID, rename_map_clean);
  
  #Replace "AreaShape_" from the geometric features
  Sel_CyCIF_DF_ColNames$ColID <- str_replace_all(Sel_CyCIF_DF_ColNames$ColID, "_AreaShape_", "")
  
  #Rename the columns
  names(Sel_CyCIF_DF) <- Sel_CyCIF_DF_ColNames$ColID;
  
  
  #Write the selected CyCIF Data frame
  #This contains the CyCIF data and the BH3 profiling data in a cleaned format
  write.csv(Sel_CyCIF_DF, "SELECTCLEAN_CyCIF_Linked.csv")
  
  
  #### EPCAM / PANK TUMOR MARKER PLOT ####
  
  # Check whether EpCam and PanCK columns are both present in the cleaned data.
  # If either is absent (e.g. the antibody was not in the panel for this plate),
  # skip the plot and print an informative message instead of erroring.
  HasEpCam <- "EpCam" %in% names(Sel_CyCIF_DF);
  HasPanCK  <- "PanCK" %in% names(Sel_CyCIF_DF);
  
  if (HasEpCam && HasPanCK) {
    
    # Build a plot data frame with log10-transformed values.
    # pmax(..., 1e-6) floors any zeros/negatives at a small positive number so
    # log10() does not produce -Inf or NaN, which would silently drop points.
    PlotDF <- Sel_CyCIF_DF %>%
      select(EpCam, PanCK) %>%
      mutate(
        EpCam_log10 = log10(pmax(EpCam, 1e-6)),
        PanCK_log10 = log10(pmax(PanCK, 1e-6))
      );
    
    # Interactive scatter plot: each point is one cell.
    # Hover text shows the raw (untransformed) EpCam and PanCK values so you
    # can read exact intensities while exploring the plot.
    EpCam_PanCK_Plot <- plot_ly(
      data   = PlotDF,
      x      = ~EpCam_log10,
      y      = ~PanCK_log10,
      type   = "scatter",
      mode   = "markers",
      marker = list(
        size    = 4,
        opacity = 0.5,
        color   = "steelblue"
      ),
      text      = ~paste("EpCam:", round(EpCam, 4), "<br>PanCK:", round(PanCK, 4)),
      hoverinfo = "text"
    ) %>%
      layout(
        title  = paste("EpCam vs PanCK (log10) --", PlateOfInt, CellOfInt),
        xaxis  = list(title = "EpCam Intensity (log10)"),
        yaxis  = list(title = "PanCK Intensity (log10)")
      );
    
    # Save as a self-contained HTML file that can be opened in any browser.
    # selfcontained = TRUE embeds all JS/CSS so the file works without internet.
    HTMLFileName <- paste("OUTPUT_EpCam_PanCK_", PlateOfInt, "_", CellOfInt, ".html", sep = "");
    saveWidget(EpCam_PanCK_Plot, HTMLFileName, selfcontained = TRUE);
    print(paste("EpCam/PanCK plot saved:", HTMLFileName));
    
    # Also write to the main analysis folder
    AnalysisFolder <- paste("C:/RTDBP/RUDBP_Primary/", PlateOfInt,"/Analysis/", CellOfInt, sep = "");
    setwd(AnalysisFolder);
    HTMLFileName <- paste("OUTPUT_EpCam_PanCK_", PlateOfInt, "_", CellOfInt, ".html", sep = "");
    saveWidget(EpCam_PanCK_Plot, HTMLFileName, selfcontained = TRUE);
    print(paste("EpCam/PanCK plot saved:", HTMLFileName));
    
    
  } else {
    
    # Report which column(s) are missing so the absence is visible in the log.
    if (!HasEpCam) print(paste("SKIP EpCam/PanCK plot -- EpCam column not found in plate:", PlateOfInt, CellOfInt));
    if (!HasPanCK) print(paste("SKIP EpCam/PanCK plot -- PanCK column not found in plate:", PlateOfInt, CellOfInt));
    
  }
  
  #### Now link the file to the time resolved data ####
  
  # Get the time resolved file
  AnalysisFolder <- paste("C:/RTDBP/RUDBP_Primary/", PlateOfInt,"/Analysis/", CellOfInt, sep = "");
  print(AnalysisFolder);
  # Change the working directory to the folder of interest
  setwd(AnalysisFolder);
  
  # Make the name of the files
  #Open the tracked object file
  TR_TrackedFileName <- paste("OUTPUT_TimeResolved_",PlateOfInt, "_",CellOfInt ,".csv", sep = "");
  TR_ObjectDF <- vroom(TR_TrackedFileName);
  TR_ObjectDF <- as.data.frame(TR_ObjectDF);
  
  #### Join the time-resolved data to the CyCIF data ####
  
  # Keep only the columns of interest from the tracked-object data.
  TR_KeepCols <- c("Timeframe", "Well_Name", "CP_Object", "Area_DAPI",
                   "Integ_DAPI", "Mean_DAPI", "Loc_X", "Loc_Y", "Peptides",
                   "Peptide_Conc", "Drug", "Drug_Conc_nM", "Cell_Line",
                   "Unique_Plate_ID", "UniquePerturb", "TimeMin",
                   "UniqWellPertObjID", "UniqCellPertID", "Max_TMRE",
                   "MinTMREVal", "Norm_TMRE", "Norm_TMRE_AUC");
  
  MissingTRCols <- setdiff(TR_KeepCols, names(TR_ObjectDF));
  if (length(MissingTRCols) > 0) {
    print(paste("WARNING -- TR_ObjectDF missing columns:",
                paste(MissingTRCols, collapse = ", ")));
  }
  
  TR_ObjectDF <- TR_ObjectDF %>% select(any_of(TR_KeepCols));
  
  # Keep only the columns of interest from the CyCIF data.
  CyCIF_KeepCols <- c("UniqWellPertObjID", "TMRELossTime", "TMREAUC", "Hoechst",
                      "EpCam", "PanCK", "AllArea", "NucArea", "CytoArea",
                      "CYCIF_X_Loc", "CYCIF_Y_Loc", "HoechstAvg");
  
  MissingCyCIFCols <- setdiff(CyCIF_KeepCols, names(Sel_CyCIF_DF));
  if (length(MissingCyCIFCols) > 0) {
    print(paste("WARNING -- Sel_CyCIF_DF missing columns:",
                paste(MissingCyCIFCols, collapse = ", ")));
  }
  
  Sel_CyCIF_DF_join <- Sel_CyCIF_DF %>% select(any_of(CyCIF_KeepCols));
  
  # Each UniqWellPertObjID appears once in Sel_CyCIF_DF but many times in
  # TR_ObjectDF (one row per tracked time point). A left_join from TR_ObjectDF
  # keeps every tracked row and broadcasts the single matching CyCIF record onto
  # each one. relationship = "many-to-one" documents this intent and makes dplyr
  # error out if Sel_CyCIF_DF ever has duplicate keys.
  TR_CyCIF_DF <- TR_ObjectDF %>%
    left_join(Sel_CyCIF_DF_join,
              by = "UniqWellPertObjID",
              relationship = "many-to-one");
  
  # Sanity check: report tracked rows that found no CyCIF match.
  NumUnmatched <- sum(!(TR_ObjectDF$UniqWellPertObjID %in% Sel_CyCIF_DF$UniqWellPertObjID));
  print(paste("Tracked rows with no CyCIF match:", NumUnmatched, "of", nrow(TR_ObjectDF)));
  
  #Write the files to the Analysis folder
  Outputfilename <- paste("OUTPUT_TimeResolved_CyCIFLinked_", PlateOfInt, "_", CellOfInt, ".csv", sep = "")
  print(Outputfilename)
  write.csv(TR_CyCIF_DF, Outputfilename)
  
  Outputfilename <- paste("OUTPUT_ObjectSummary_CyCIFLinked_", PlateOfInt, "_", CellOfInt, ".csv", sep = "")
  print(Outputfilename)
  write.csv(Sel_CyCIF_DF, Outputfilename)
  
  ##### END INITIAL PROCESSING
  
} # end loop over files
```
