## Supplementary material for "Ramp-up dynamic BH3 profiling expands rapid functional drug testing to solid tumor core biopsies": ZIP of RUDBP pipeline: RUDBP-TertiaryAnalysis-V11.R

```
#Rudbp tertiaryanalysis v9 commented · R
## Ramp up secondary analysis program

## Version 4
## Upgrades: This integrates drug concentration into the unique perturbation id.  This enables comparisons between drugs at different concentrations.
## This produces widgets that enable the selection of cells based on the hoechst intensity or the maximum TMRE value

## =============================================================================
## OVERVIEW (added comments only -- no code was changed)
## -----------------------------------------------------------------------------
## This is the tertiary (final) stage of an image-analysis pipeline for a
## live-cell microscopy apoptosis experiment run in a multi-well plate.
##
## Biology in brief:
##   - TMRE  : a dye whose intensity reports mitochondrial membrane potential.
##             When a cell commits to apoptosis its mitochondria depolarize and
##             TMRE intensity drops. The timing/shape of that drop is the readout.
##   - DAPI / Hoechst : nuclear stain, used here as a marker / QC filter.
##   - Each well received a particular perturbation (cell line + drug + drug
##     concentration + peptide + peptide concentration).
##
## Input  : per-plate "TrackedObjects" CSV (one row per cell per timeframe)
##          plus a per-plate annotation CSV mapping wells to conditions.
## Output : PowerPoint decks (global / per-well / per-perturbation plots),
##          interactive plotly HTML files, and summary CSVs (per-cell,
##          per-well, per-perturbation).
##
## High-level flow:
##   1. Load tracked objects + annotation, join condition labels onto each cell.
##   2. Background-subtract and normalize TMRE; derive per-cell metrics
##      (AUC and "loss time" / halftime of TMRE loss).
##   3. Apply QC filters and remove tracking artifacts (blink correction +
##      object removal), both parallelized across wells.
##   4. Generate plots into PowerPoint decks and HTML widgets.
##   5. Write summary CSV files.
## =============================================================================

##################################################### LOAD LIBRARIES ###################################################
#Load the library to open excel files
#Make sure that these packages are installed prior to use
library(forcats);
library(magrittr);
library(hrbrthemes);
#library(xlsx);
library(officer);
library(rvg);
library(RColorBrewer);

library(reshape2);
library(gridExtra);
library(DescTools);
library(vroom);
library(tidyverse);
library(ggplot2);
library(gganimate);
library(gifski);
library(png);
library(plotly);
library(ggthemes);
library(stringr);
library(htmlwidgets);


#############FUNCTIONS


# LossTime determines the time at which TMRE reaches x % of its value
# -----------------------------------------------------------------------------
# Given a cell's time series (TimeMin) and its normalized TMRE values
# (TMREValue), this returns the time at which TMRE permanently drops below
# LossValue (a half-life-style "death time" / halftime of TMRE loss).
# Logic: walk every timepoint; if the maximum TMRE that still remains from this
# point onward is above LossValue, the loss has not yet happened, so push the
# recorded loss time forward to the next timepoint. The last time this is true
# marks where TMRE finally stays below the threshold.
LossTime <- function(TimeMin, TMREValue, LossValue){
  nrowsLDF <- length(TimeMin);                       # number of timepoints for this cell
  TimeOfLoss <- 0;                                   # default: loss never observed
  for (timeindex in 1:nrowsLDF){
    RemainingMax <- max(TMREValue[timeindex:nrowsLDF]);   # highest TMRE from here to the end
    if(RemainingMax > LossValue){                         # TMRE still above threshold => not lost yet
      MinValue <- min(timeindex + 1, nrowsLDF);           # advance one frame (clamped to the last)
      TimeOfLoss <- TimeMin[MinValue];                    # tentative loss time
    }
  }
  return (TimeOfLoss);
}

# Generate Rank returns the rank of an object (where the object is a time series of release of TMRE loss)
### This is quite inefficient
# -----------------------------------------------------------------------------
# Builds a column of integer rank labels for a long-format (already-sorted) data
# frame. Because each cell contributes NumFrames rows, every consecutive block of
# NumFrames rows gets the same rank: rows 1..NumFrames -> 1, next block -> 2, etc.
# This is used after arrange()-ing cells by AUC or loss time so the tsunami-plot
# heatmaps can stack cells in rank order.
GenerateRank <- function(NumFrames, LengthDF, NameColumn){
  ReturnDF <- data.frame(ColName = integer(LengthDF));   # pre-allocate the rank column
  names(ReturnDF)[1] <- NameColumn                       # rename it to the requested column name
  for (indx in 1:LengthDF){
    # floor((row-0.1)/NumFrames)+1 -> 1 for the first block of rows, 2 for the next, ...
    ReturnDF[indx, 1] <- floor((indx-0.1)/(NumFrames)) + 1;
  }
  return(ReturnDF)
}

## Plot global conditions
# -----------------------------------------------------------------------------
# Builds a set of plate-wide scatterplots (every cell as one point, colored by
# perturbation), drops them onto PowerPoint slides, and also exports interactive
# plotly HTML versions. BA_Label ("prior" / "after") distinguishes plots made
# before vs after object filtering. Returns the updated pptx object `doc`.
PlotGlobalCondition <- function(doc, SummTO, BA_Label){
  
  #Global comparisons before selection:
  #Think about making this into a function that passes the ppt file and passes the additional slides out.
  #Initial Intensity TMRE vs Area Under Curve TMRE
  # How bright a cell started vs total TMRE-time signal -- relates starting state to outcome.
  InitIntensity_vs_AUC <- ggplot(SummTO, aes(x =InitialIntensity, y = TMREAUC, color = UniquePerturb)) + geom_point(size = 1) +
    theme_tufte() + theme(axis.line = element_line(size = 1, colour = "black"), text=element_text(size=10,  family = "sans")) +
    labs(x = "Initial Object TMRE Intensity (RFU)", y = "TMRE-time AUC (RFU.Min)", title = "Init. TMRE Intensity vs TMRE AUC");
  
  #MAX TMRE vs Area Under Curve TMRE
  # Peak brightness vs total signal.
  MaxIntensity_vs_AUC <- ggplot(SummTO, aes(x =Max_TMRE, y = TMREAUC , color = UniquePerturb)) + geom_point(size = 1) +
    theme_tufte() + theme(axis.line = element_line(size = 1, colour = "black"), text=element_text(size=10,  family = "sans")) +
    labs(x = "Max TMRE Intensity (RFU)", y = "TMRE-time AUC (RFU.Min)", title = "Max TMRE Intensity vs TMRE AUC");
  
  #Initial TMRE Intensity vs TMRE Loss time  
  # Starting brightness vs how long the cell took to depolarize.
  InitIntensity_vs_T12 <- ggplot(SummTO, aes(x =InitialIntensity, y = TMRELossTime, color = UniquePerturb)) + geom_point(size = 1) +
    theme_tufte() + theme(axis.line = element_line(size = 1, colour = "black"), text=element_text(size=10,  family = "sans")) +
    labs(x = "Initial Object TMRE Intensity (RFU)", y = "TMRE halftime (Min)", title = "Init. TMRE Intensity vs TMRE Loss Time");
  
  #Maximum Intensity TMRE vs Mean Dapi Intensity
  # Peak TMRE vs nuclear stain (log2 axes) -- checks for size/health confounds.
  MaxTMRE_vs_meanDAPI <- ggplot(SummTO, aes(x =Max_TMRE, y = meanDAPI, color = UniquePerturb)) + geom_point(size = 1) +
    theme_tufte() + theme(axis.line = element_line(size = 1, colour = "black"), text=element_text(size=10,  family = "sans")) +
    scale_x_continuous(trans='log2') + scale_y_continuous(trans='log2') + 
    labs(x = "Maximum TMRE Intensity (RFU)", y = "Mean Hoechst Intensity (RFU)", title = "Max TMRE Intensity vs Mean Hoechst Intensity");
  
  #Area Under the cuvrve vs T12 measurement for all objects
  # Two death metrics against each other -- AUC and halftime should broadly agree.
  TMREAUC_vs_TMRELossTime <- ggplot(SummTO, aes(x =TMREAUC, y = TMRELossTime, color = UniquePerturb)) + geom_point(size = 1) +
    theme_tufte() + theme(axis.line = element_line(size = 1, colour = "black"), text=element_text(size=10,  family = "sans")) +
    labs(x = "TMRE AUC (RFU)", y = "Halftime of TMRE loss (min)", title = "AUC vs Halftime of TMRE Loss");
  
  #Print the global plots before object selection
  # Slide 1: three of the scatterplots above.
  doc <- add_slide(doc, layout = "Title and Content", master = "Office Theme");
  slidetitle <- paste("Global plots", BA_Label, "cell selection: 1", sep = " ");
  doc <- ph_with(x = doc, value = slidetitle, location = ph_location_type(type = "title"))
  doc <- ph_with(doc, value = InitIntensity_vs_AUC, location = ph_location(width = 4, height=3, left=0.5, top=1.25));
  doc <- ph_with(doc, value = InitIntensity_vs_T12, location = ph_location(width = 4, height=3, left=5.75, top=1.25));
  doc <- ph_with(doc, value = MaxTMRE_vs_meanDAPI, location = ph_location(width = 4, height=3, left=5.75, top=4.25));
  
  #Print the global plots before object selection
  # Slide 2: the AUC-vs-loss-time plot.
  doc <- add_slide(doc, layout = "Title and Content", master = "Office Theme");
  slidetitle <- paste("Global plots", BA_Label, "cell selection: 2", sep = " ");
  doc <- ph_with(x = doc, value = slidetitle, location = ph_location_type(type = "title"))
  doc <- ph_with(doc, value = TMREAUC_vs_TMRELossTime, location = ph_location(width = 4, height=3, left=0.5, top=1.25));
  
  # Export interactive (zoom/hover) plotly versions of selected plots as standalone HTML.
  HTMLPLOTLY <- ggplotly(InitIntensity_vs_AUC);
  saveWidget(HTMLPLOTLY, paste("OUTPUT_InitIntensity_vs_AUC_", BA_Label, ".html", sep=""), selfcontained = T);
  HTMLPLOTLY <- ggplotly(MaxIntensity_vs_AUC);
  saveWidget(HTMLPLOTLY, paste("OUTPUT_MaxIntensity_vs_AUC_", BA_Label, ".html", sep=""), selfcontained = T);
  HTMLPLOTLY <- ggplotly(MaxTMRE_vs_meanDAPI);
  saveWidget(HTMLPLOTLY, paste("OUTPUT_MaxIntensity_vs_MeanDAPI_", BA_Label, ".html", sep=""), selfcontained = T);
  
  
  return(doc);
}


## Plot Condition Loop
# This function loops across differnt conditions (either different wells, or different perturbations, and produces different plots)
# This section doens't perform any lasting calculations, but simply makes plots that may be of interest
# -----------------------------------------------------------------------------
# ConditName picks which column defines a "condition" (e.g. "Well_Name" to plot
# per well, or "UniqCellPertID" to plot per perturbation). For each distinct
# value of that column it produces a block of slides: single-cell traces,
# tsunami heatmaps, histograms, and spatial maps. Returns the updated `doc`.

PlotConditions <- function(TrackedObjectsDF, doc, ConditName, makegifs, DBPComp, NoDrugLabel){
  
  # Pull out the chosen condition column and standardize its name to "Condit",
  # then bind it back on so every row carries a generic grouping key.
  ConditionsBind <- TrackedObjectsDF %>% ungroup() %>% select(matches(ConditName));
  names(ConditionsBind)[1] <- "Condit";
  TrackedObjectsCondDF <- cbind(as.data.frame(TrackedObjectsDF), ConditionsBind);
  
  # List of the distinct conditions to iterate over.
  UniqueConditions <- ConditionsBind %>% distinct();
  NumConditions <- nrow(UniqueConditions);
  
  #Dummy Variable
  condind <- 5;                          # placeholder (overwritten by the loop below)
  
  WriteCondit <- FALSE;                  # toggle: also dump each condition's rows to CSV
  
  # ---- loop over every condition (well or perturbation) ----
  for (condind in 1:NumConditions){
    #select only those entries that are from the well
    CondOfInt <- UniqueConditions$Condit[condind];
    print(CondOfInt);
    ConditTrackedObject <- TrackedObjectsCondDF %>% filter(Condit == CondOfInt);
    
    # Optional debug/export of the raw rows for this condition.
    if (WriteCondit == TRUE){
      writefilename <- paste(CondOfInt, "_trackedobjects.csv", sep = "");
      write.csv(ConditTrackedObject, writefilename)
    }
    
    
    # Obtain secondary information about the well
    ConditionStatement <- paste("The next slides relate to:", CondOfInt, sep = " ");
    
    
    
    # Title slide that introduces this condition's block of slides.
    doc <- add_slide(doc, layout = "Title and Content", master = "Office Theme");
    slidetitle <- paste("Well Specific Information for well:", CondOfInt, sep = " ")
    doc <- ph_with(x = doc, value = slidetitle, location = ph_location_type(type = "title"), fp_text(font.size = 6))
    
    
    ### RANKINGS WITHIN WELLS
    # Rank objects based on the AreaUnderCurve
    # Sort cells by normalized AUC, then assign an integer rank per cell so the
    # tsunami heatmap can stack them in death order.
    ConditTrackedObject <- ConditTrackedObject %>% group_by(UniqWellPertObjID) %>% arrange(Norm_TMRE_AUC);
    LengthWTO <- nrow(ConditTrackedObject);
    MaxTimePoints <- max(ConditTrackedObject$Timeframe);
    RankBind <- GenerateRank(MaxTimePoints, LengthWTO, "AUC_Rank");
    ConditTrackedObject <- cbind(as.data.frame(ConditTrackedObject), RankBind);
    
    # Rank objects based on the loss time
    # Same idea, but ordered by loss time (halftime) instead of AUC.
    ConditTrackedObject <- ConditTrackedObject %>% group_by(UniqWellPertObjID) %>% arrange(Norm_TMRE_LT);
    LengthWTO <- nrow(ConditTrackedObject);
    names(RankBind)[1] <- "LT_Rank"
    ConditTrackedObject <- cbind(as.data.frame(ConditTrackedObject), RankBind);
    
    ConditTrackedObj2 <- ConditTrackedObject;
    
    # summarise key values
    # Collapse to one row per cell: its loss time, AUC, final position, mean DAPI.
    summarisedWTO <- ConditTrackedObj2 %>% group_by(UniqWellPertObjID) %>% summarise(Well_Name = first(Well_Name),TMRELossTime = first(Norm_TMRE_LT), TMREAUC = first(Norm_TMRE_AUC), FinalXLoc = last(Loc_X), FinalYLoc = last(Loc_Y),
                                                                                     meanDAPI = mean(Mean_DAPI), UniquePerturb = first(UniquePerturb));
    
    ## Visualization of data within a well
    # 1. Random traces of TMRE loss within a well
    #Select random objects
    # Pick 10 random cells so their individual TMRE-vs-time curves can be plotted.
    ObjectsInWell <- ConditTrackedObject %>% select(matches("UniqWellPertObjID")) %>% distinct() %>% sample_n(10, replace = TRUE);
    ObjectsInWellCharacter <- ObjectsInWell$UniqWellPertObjID;
    RandomObjects <- ConditTrackedObject %>% filter(UniqWellPertObjID %in% ObjectsInWellCharacter);
    
    # Plot Time vs Normalized TMRE
    # Line plot of the 10 sampled cells' normalized TMRE decay over time.
    PlotRandomObjects_TMRE <- ggplot(RandomObjects, aes(x = TimeMin, y = Norm_TMRE, color = UniqWellPertObjID)) + geom_line(size = 1) + 
      theme_tufte() + theme(axis.line = element_line(size = 1, colour = "black"), text=element_text(size=10,  family = "sans"), legend.position = "none") +
      labs(x = "Time (Min)", y = "TMRE Intensity (AU)", title = CondOfInt) + ylim(0,1);
    PlotRandomObjects_TMRE                       # (echo the plot object; no-op inside a function)
    
    # Plot Time vs Normalized TMREdMTG
    # PlotRandomObjects_TMREdMTG <- ggplot(RandomObjects, aes(x = TimeMin, y = Norm_TMREdMTG, color = UniqWellPertObjID)) + geom_line(size = 1) + 
    #   theme_tufte() + theme(axis.line = element_line(size = 1, colour = "black"), text=element_text(size=10,  family = "sans"), legend.position = "none") + 
    #   labs(x = "Time (Min)", y = "TMRE/Mitotracker Intensity (AU)", title = "Traces of TMRE/MTG Loss") + ylim(0,1);
    # PlotRandomObjects_TMREdMTG
    
    #Print the plots
    # Slide: the random single-cell trace plot.
    doc <- add_slide(doc, layout = "Title and Content", master = "Office Theme");
    slidetitle <- "Traces of Object Loss"
    doc <- ph_with(x = doc, value = slidetitle, location = ph_location_type(type = "title"))
    doc <- ph_with(doc, value = PlotRandomObjects_TMRE, location = ph_location(width = 5, height=3, left=0.5, top=1.25));
    # doc <- ph_with(doc, value = PlotRandomObjects_TMREdMTG, location = ph_location(width = 5, height=3, left=0.5, top=4.25));
    
    
    # 2. Make the tsunami plot - Based on TMRE
    # @ To make these plots prettier, consider making the x limit more dynamic
    # Setup the color scheme for the Tsunami Plot
    # Tsunami plot: a heatmap where each row is one cell (stacked by rank) and
    # color is TMRE intensity over time -- the population's "wave" of death.
    
    MaxTime <- max(ConditTrackedObject$TimeMin)+10;       # x-axis extent (a little padding)

    LineInserts <- c(17, 50, 83, 116);
    
    hex <- c("#FF0000", "#FFA500", "#FFFF00", "#008000", "#9999ff", "#000066", "#FF00CB");  # red->violet color ramp
    # Cells ordered by loss-time rank.
    LT_Org_Tsu_Plot <- ggplot(data = ConditTrackedObject, aes(x=TimeMin, y= LT_Rank, fill=Norm_TMRE)) + 
      geom_raster() + scale_fill_gradientn(colours = rev(hex), limits = c(0, 1)) +
      geom_segment(data = data.frame(x = LineInserts), aes(x = x, xend = x, y = 0, yend = max(ConditTrackedObject$LT_Rank, na.rm = TRUE)), inherit.aes = FALSE, color = "black", linewidth = 1) +
      labs(x = "Time (min)", y = "Cell ID",fill = "TMRE Intensity", title = "Tsunami Ranked by Halftime") + 
      xlim (-3, MaxTime) +
      theme(panel.grid.major = element_blank(), panel.grid.minor = element_blank(),panel.background = element_blank(),
            axis.title.y = element_text(margin = margin(r = 2)), axis.text.y = element_text(margin = margin(r = 2)));
    LT_Org_Tsu_Plot
    
    
    # Cells ordered by AUC rank.
    AUC_Org_Tsu_Plot <- ggplot(data = ConditTrackedObject, aes(x=TimeMin, y= AUC_Rank, fill=Norm_TMRE)) + 
      geom_raster() + scale_fill_gradientn(colours = rev(hex), limits = c(0, 1)) +
      geom_segment(data = data.frame(x = LineInserts), aes(x = x, xend = x, y = 0, yend = max(ConditTrackedObject$LT_Rank, na.rm = TRUE)), inherit.aes = FALSE, color = "black", linewidth = 1) +
      labs(x = "Time (min)", y = "Cell ID",fill = "TMRE Intensity", title = CondOfInt) + 
      xlim (-3, MaxTime) +
      theme(panel.grid.major = element_blank(), panel.grid.minor = element_blank(),panel.background = element_blank(),
            axis.title.y = element_text(margin = margin(r = 2)), axis.text.y = element_text(margin = margin(r = 2)));
    AUC_Org_Tsu_Plot
    
    #Print the plots
    # Slide: both tsunami heatmaps.
    doc <- add_slide(doc, layout = "Title and Content", master = "Office Theme");
    slidetitle <- "TsunamiPlots: TMRE"
    doc <- ph_with(x = doc, value = slidetitle, location = ph_location_type(type = "title"))
    doc <- ph_with(doc, value = LT_Org_Tsu_Plot, location = ph_location(width = 5, height=3, left=0.5, top=1.25));
    doc <- ph_with(doc, value = AUC_Org_Tsu_Plot, location = ph_location(width = 5, height=3, left=0.5, top=4.25));
    
    # 2. Make the tsunami plot - Based on TMRE/MTG
    # # @ To make these plots prettier, consider making the x limit more dynamic
    # # Setup the color scheme for the Tsunami Plot
    # hex <- c("#FF0000", "#FFA500", "#FFFF00", "#008000", "#9999ff", "#000066", "#FF00CB");
    # LT_Org_Tsu_Plot <- ggplot(data = ConditTrackedObject, aes(x=TimeMin, y= LT_Rank, fill=Norm_TMREdMTG)) + 
    #   geom_raster() + scale_fill_gradientn(colours = rev(hex), limits = c(0, 1)) +
    #   labs(x = "Time (min)", y = "Cell ID",fill = "TMRE Intensity", title = "Tsunami Ranked by Halftime") + xlim (-10, 80) +
    #   theme(panel.grid.major = element_blank(), panel.grid.minor = element_blank(),panel.background = element_blank());
    # LT_Org_Tsu_Plot
    # 
    # AUC_Org_Tsu_Plot <- ggplot(data = ConditTrackedObject, aes(x=TimeMin, y= AUC_Rank, fill=Norm_TMREdMTG)) + 
    #   geom_raster() + scale_fill_gradientn(colours = rev(hex), limits = c(0, 1)) +
    #   labs(x = "Time (min)", y = "Cell ID",fill = "TMRE Intensity", title = "Tsunami Ranked by AUC") + xlim (-10, 80) +
    #   theme(panel.grid.major = element_blank(), panel.grid.minor = element_blank(),panel.background = element_blank());
    # AUC_Org_Tsu_Plot
    # 
    # #Print the Tsunami plots
    # doc <- add_slide(doc, layout = "Title and Content", master = "Office Theme");
    # slidetitle <- "TsunamiPlots: TMRE/MTG"
    # doc <- ph_with(x = doc, value = slidetitle, location = ph_location_type(type = "title"))
    # doc <- ph_with(doc, value = LT_Org_Tsu_Plot, location = ph_location(width = 5, height=3, left=0.5, top=1.25));
    # doc <- ph_with(doc, value = AUC_Org_Tsu_Plot, location = ph_location(width = 5, height=3, left=0.5, top=4.25));
    
    # 3. Make the animated plots for each well
    # Optional: animated GIF of DAPI vs TMRE/MTG with time as the animation frame.
    if (makegifs == TRUE){ 
      Anim_Plot_TMREdMTG <- ggplot(ConditTrackedObject, aes(DAPI_Obj_Avg, Norm_TMREdMTG)) +
        geom_point(alpha = 0.75, size = 1, show.legend = FALSE) +
        labs(title = 'Time (min): {frame_time}', x = 'Normalized DAPI', y = 'Normalized TMRE/MTG') +
        transition_time(TimeMin) + ease_aes('linear');
      animate(Anim_Plot_TMREdMTG);
      animfilename <- paste(CondOfInt, ".gif", sep = "");
      anim_save(animfilename);
      
      # DBPComp branch: side-by-side ("drug vs no-drug peptide") faceted animation.
      if (DBPComp == TRUE){
        #Make a facet plot of the ConditTrackedObject and the no drug, but peptide condition
        NoDrugTrackedObject <- TrackedObjectsCondDF %>% filter(Condit == NoDrugLabel);
        PreConditTrackedObject <- TrackedObjectsCondDF %>% filter(Condit == CondOfInt); 
        
        
        #Think about selecting a random number of cells from the larger data frame
        # Subsample the larger group so the two facets contain comparable cell counts.
        adb_nrow <-nrow(NoDrugTrackedObject)/nrow(PreConditTrackedObject);
        bda_nrow <-nrow(PreConditTrackedObject)/nrow(NoDrugTrackedObject);      
        A <- NoDrugTrackedObject %>% group_by(UniqWellPertObjID) %>% mutate(Rando = runif(1)) %>% filter(Rando <bda_nrow);
        B <- PreConditTrackedObject %>% group_by(UniqWellPertObjID) %>% mutate(Rando = runif(1)) %>% filter(Rando <adb_nrow);
        
        TempConditTrackedObject <- rbind(A, B);
        FW_Anim_Plot_TMREdMTG <- ggplot(TempConditTrackedObject, aes(DAPI_Obj_Avg, Norm_TMREdMTG)) +
          geom_point(alpha = 0.75, size = 1, show.legend = FALSE) +
          labs(title = 'Time (min): {frame_time}', x = 'Normalized DAPI', y = 'Normalized TMRE/MTG') +
          facet_wrap(~Drug) + 
          transition_time(TimeMin) + ease_aes('linear');
        animate(FW_Anim_Plot_TMREdMTG);
        animfilename <- paste("DBP_Facet_Wrap_", CondOfInt, ".gif", sep = "");
        anim_save(animfilename);
      }      
      
    }
    
    # Generate summaries of the different objects in each well
    # Per-cell summary used for the within-well histograms / spatial plots below.
    WellTO <- ConditTrackedObject %>% group_by(UniqWellPertObjID) %>% 
      summarise(Well_Name = first(Well_Name), TMRELossTime = first(Norm_TMRE_LT), TMREAUC = first(Norm_TMRE_AUC), FinalXLoc = last(Loc_X), FinalYLoc = last(Loc_Y),
                meanDAPI = mean(Mean_DAPI), CP_Object = first(CP_Object));  
    
    # 3. Histogram of TMRE Loss metrics
    # Distribution of AUC across cells in this condition.
    Histo_TMRE_AUC<-ggplot(summarisedWTO, aes(x=TMREAUC)) + geom_histogram(color="black", fill="white") + theme_tufte() + 
      theme(axis.line = element_line(size = 1, colour = "black"), text=element_text(size=10,  family = "sans")) + 
      labs(x = "TMRE Area Under Curve (Min.RFU)", y = "Count", title = CondOfInt) + xlim(-10, MaxTime);
    Histo_TMRE_AUC
    
    # Distribution of loss time (halftime) across cells in this condition.
    Histo_TMRE_LT<-ggplot(summarisedWTO, aes(x=TMRELossTime)) + geom_histogram(color="black", fill="white") + theme_tufte() + 
      theme(axis.line = element_line(size = 1, colour = "black"), text=element_text(size=10,  family = "sans")) + 
      labs(x = "TMRE Half Time (Min)", y = "Count", title = "Histogram of TMRE Loss Halftime") + xlim(-10, MaxTime);
    Histo_TMRE_LT
    
    # #Marginal Histogram of TMRE loss against DAPI
    # MarginalHistoTMREAUC <- ggplot(summarisedWTO, aes(x=meanDAPI, y = TMREAUC)) +geom_point() +theme(legend.position="none") + theme_tufte() + 
    #   theme(axis.line = element_line(size = 1, colour = "black"), text=element_text(size=10,  family = "sans")) + 
    #   labs(x = "Hoechst 33342 Intensity (RFU)", y = "TMRE Loss AUC (Min.RFU)", title = "Hoechst Intensity vs TMRE Loss AUC") + ylim(-10, 140);
    # MarginalHistoTMREAUC <- ggMarginal(MarginalHistoTMREAUC, type="histogram")
    # MarginalHistoTMREAUC
    # 
    # MarginalHistoTMRELT <- ggplot(summarisedWTO, aes(x=meanDAPI, y = TMRELossTime)) +geom_point() +theme(legend.position="none") + theme_tufte() + 
    #   theme(axis.line = element_line(size = 1, colour = "black"), text=element_text(size=10,  family = "sans")) + 
    #   labs(x = "Hoechst 33342 Intensity (RFU)", y = "TMRE Loss AUC (Min.RFU)", title = "Hoechst Intensity vs TMRE Loss AUC") + ylim(-10, 140);
    # MarginalHistoTMRELT <- ggMarginal(MarginalHistoTMRELT, type="histogram")
    # MarginalHistoTMRELT
    
    #Print the Histograms
    # Slide: AUC and loss-time histograms for this condition.
    doc <- add_slide(doc, layout = "Title and Content", master = "Office Theme");
    slidetitle <- "Histogram of TMRE Loss in a Well"
    doc <- ph_with(x = doc, value = slidetitle, location = ph_location_type(type = "title"))
    doc <- ph_with(doc, value = Histo_TMRE_AUC, location = ph_location(width = 4, height=3, left=0.5, top=1.25));
    doc <- ph_with(doc, value = Histo_TMRE_LT, location = ph_location(width = 4, height=3, left=5.75, top=1.25));
    #doc <- ph_with(doc, MarginalHistoTMRELT, location = ph_location(width = 4, height=3, left=0.5, top=4.25));
    #doc <- ph_with(doc, value = MarginalHistoTMRELT, location = ph_location(width = 4, height=3, left=5.75, top=4.25));
    
    
    ### POSTIONAL LOSS
    #Plot the XY position of the cells and a color plot indicating the T12
    # Spatial map: each cell at its final XY position, colored by AUC -- reveals
    # whether death clusters in particular regions of the well (edge effects, etc).
    xyAUC <- ggplot(WellTO, aes(x=FinalXLoc, y=FinalYLoc, color=TMREAUC)) + geom_point() + scale_color_gradientn(colours = rev(hex), limits = c(0,MaxTime)) + 
      theme(panel.grid.major = element_blank(), panel.grid.minor = element_blank(),panel.background = element_blank()) + 
      labs(x = "Final x Position (pixels)", y = "Final y Position (pixels)",fill = "TMRE Halftime");
    xyAUC
    
    #plot the XY position of the cells and a color plot indicating the AUC value
    # Same spatial map, colored by loss time instead.
    xyT12 <- ggplot(WellTO, aes(x=FinalXLoc, y=FinalYLoc, color=TMRELossTime)) + geom_point() + scale_color_gradientn(colours = rev(hex), limits = c(0,MaxTime)) + 
      theme(panel.grid.major = element_blank(), panel.grid.minor = element_blank(),panel.background = element_blank()) + 
      labs(x = "Final x Position (pixels)", y = "Final y Position (pixels)",fill = "TMRE Halftime");
    xyT12
    
    #Print the graphs where loss occurs
    # Slide: the two spatial maps.
    doc <- add_slide(doc, layout = "Title and Content", master = "Office Theme");
    slidetitle <- "Positional Loss in a Well"
    doc <- ph_with(x = doc, value = slidetitle, location = ph_location_type(type = "title"))
    doc <- ph_with(doc, value = xyAUC, location = ph_location(width = 4, height=3, left=0.5, top=1.25));
    doc <- ph_with(doc, value = xyT12, location = ph_location(width = 4, height=3, left=5.75, top=1.25));
    
  } #End Condition specific information
  
  return(doc);                          # hand the populated pptx object back to the caller
}

##

#############END FUNCTIONS


#############START PROGRAM

#################################################### LOCATE THE INPUT FILES ###################################################
#################################################### CREATE THE OUTPUT DIRECTORY ##############################################
## This segment establishes the directory to get the files, and establishes the directory to put the files into
##  The output directory is a subdirectory with the name R-AnalysisOutput, and the date


SECONDARY <- FALSE;          # run secondary-analysis behavior (off; this is the tertiary script)
TERTIARY <- TRUE;            # run tertiary behavior: final filtering + summary CSV output
PLOTGLOBAL <-  TRUE;         # produce the plate-wide global scatterplot deck
PLOTWELL <-  TRUE;           # produce the per-well plot deck
PLOTCONDITIONS <-  TRUE;     # produce the per-perturbation plot deck
ISDBP = FALSE;               # drug-vs-bound-peptide comparison mode toggle
VIOLINPLOT <- FALSE;         # produce violin plots (off)
FILTEROBJECTS <- TRUE;       # apply object filtering
REMOVEOBJ <-  TRUE;          # remove badly tracked cells (TMRE recovering = artifact)
BLINKCORR <- TRUE;           # correct single-frame "blink" spikes in TMRE traces
EXCLUDEWELLS <- FALSE;       # global well-exclusion toggle (per-plate file checked separately)
TIMECORR <- 0;               # number of leading timeframes to discard
# ALL = cytosol + nucleus; #CYTO = cytoplasm
# INT = integrated intensity, Area = ALL
TMREQUANT <- "INT"           # which TMRE measurement to use (see if/else block below)
FLOORZERO <- TRUE;           # floor negative background-subtracted values at 0

#Time between frames in minutes
MinBetFrame <- 3;            # imaging interval -> used to convert frame number to minutes
#Root name of the files
RootName <- "C:/RTDBP/RUDBP_Primary/"     # base folder for all input data


#Location of input files
#Set the directory to find the FileList:
# The driver CSV lists every plate/cell-line to process plus its per-plate cutoffs.
WorkingDirList <- paste(RootName, "/BatchAnalysis/9-TertiaryDataClean", sep = "");
FileListName <- "ListOfSecondaryFiles.csv"
setwd(WorkingDirList);

#Determine the number of files to undergo the secondary analysis
ListofFiles <-read.csv(FileListName,header=TRUE, sep=",");
totalfiles <- nrow(ListofFiles);

#Dummy variable
indfile <- 1;                # placeholder (overwritten by the loop)

#Loop over all of the files
#TEMPORARY STOP
# ---- MAIN LOOP: process each plate / cell line in the driver list ----
for (indfile in 1:totalfiles){
  
  PlateIdentifier <- ListofFiles$PlateID[indfile];     # plate ID for this iteration
  CellIdentifier <- ListofFiles$CellLine[indfile];     # cell line for this iteration
  
  ## Get the directory with the tracked object file
  WorkingDir <- paste(RootName, PlateIdentifier, "/Analysis/", CellIdentifier, sep = "");
  print(WorkingDir);
  
  #set working directory to find the input files
  setwd(WorkingDir);
  
  #Create the subdirectory
  #The subdirectory will have the terms below
  # Timestamped output folder so each run is kept separate.
  subDir <- paste(WorkingDir, "/Tertiary-", format(Sys.time(),"%Y-%m-%d-%H-%M-%S"), sep="");
  print(subDir)
  
  #Check if the subdirectory exists already
  if (file.exists(subDir)){
    print("Output Directory Exists");
  } else {
    dir.create(subDir);
    print("New Directory Created");
  }
  
  #Set the new output directory for the files
  LocOutput <- subDir;
  print(LocOutput)
  
  ### CREATE THE COLLECTOR DATA FOR EACH FILE
  ### This generally corresponds to the final powerpoint file generated
  ### Also create the collection folders for the different gifs (unless they can eventually be imported into powerpoint)
  doc <-read_pptx();                                   # start an empty PowerPoint to collect slides
  
  ### OPEN THE DATA FRAME CORRESPONDING TO TRACKED OBJECTS FROM THE EXPERIMENT
  # TrackedObjects: one row per cell per timeframe. Annotation: well -> condition map.
  TrackedFileName <- paste("TrackedObjects-Plate-", PlateIdentifier, "-Cell-", CellIdentifier, ".csv", sep = "");
  print(TrackedFileName);
  AnnotateFileName <- paste(PlateIdentifier, "Annotation.csv", sep = "");
  print(AnnotateFileName);
  
  #Open the tracked objects and annotation data frames
  TrackedObjectsDF <- vroom(TrackedFileName);
  AnnotatePlateDF <- vroom(AnnotateFileName);
  AnnotatePlateDF <- AnnotatePlateDF [, 1:8];          # keep only the first 8 annotation columns
  
  #Get the TMRE and DAPI cutoffs
  # Per-plate QC thresholds, read from the driver CSV.
  MinimumTMRECut <- ListofFiles$MinTMRE[indfile];
  MinimumDAPICut <- ListofFiles$MinDAPI[indfile];
  CutoffTime <- ListofFiles$CutoffTime[indfile];
  MinBetFrame <- ListofFiles$MinBetween[indfile];
  
  #Determine if well exclusion needs to occur
  # If a WellExclusion.csv exists (and is non-empty), some wells will be dropped.
  WELLEXCLUSION <- FALSE;
  if (file.exists("WellExclusion.csv")){
    #IF the file exists, well exclusion is true
    WELLEXCLUSION <- TRUE;
    #Open the file
    WellExclusionDF <- vroom("WellExclusion.csv", delim = ",");
    #If the file has no well names, then well exclusion should be false
    if (nrow(WellExclusionDF == 0)){
      WELLEXCLUSION <- FALSE;
    }
  }
  
  
  #Change the working directory to the output directory
  setwd(LocOutput);
  
  OutputFileName <- paste("LOG_Tertiary_", PlateIdentifier,".csv", sep = "");
  write.csv(ListofFiles, OutputFileName);
  
  #Modify the plate annotation
  # Build the perturbation label: cell line + drug + drug conc + peptide + peptide conc.
  AnnotatePlateDF <- AnnotatePlateDF %>% mutate(UniquePerturb = paste(Cell_Line, Drug, Drug_Conc_nM, Peptides, Peptide_Conc, sep = "_"));
  
  #Determine the number of unique wells
  UniqueWells <- TrackedObjectsDF %>% select(matches("Well_Name")) %>% distinct();
  NumWells <- nrow(UniqueWells);
  
  
  # Link tracked objects by annotation
  # Attach condition info to every cell; drop cells in unannotated wells.
  TrackedObjectsDF <- TrackedObjectsDF %>% ungroup() %>% left_join(AnnotatePlateDF, by = "Well_Name")
  TrackedObjectsDF <- TrackedObjectsDF %>% filter(!is.na(UniquePerturb))
  
  ### Exclude Wells
  # Remove any wells listed in WellExclusion.csv.
  if (WELLEXCLUSION == TRUE){
    for (wellremind in 1:nrow(WellExclusionDF)){
      WellRem <- WellExclusionDF$WellName[wellremind];
      TrackedObjectsDF <- TrackedObjectsDF %>% filter(Well_Name != WellRem);
    }
  }
  ###
  
  
  ### Exclude the first X time points where X = TIMECORR
  # Shift timeframes back by TIMECORR and drop the now non-positive frames.
  TrackedObjectsDF$Timeframe <- TrackedObjectsDF$Timeframe - TIMECORR;
  TrackedObjectsDF <-TrackedObjectsDF %>% filter(Timeframe > 0);
  
  
  ### Create extra variables
  #Time = TimeFrame * MinBetwFrame
  # Convert frame index to elapsed minutes (frame 1 -> time 0).
  TrackedObjectsDF <- TrackedObjectsDF %>% mutate(TimeMin = Timeframe*MinBetFrame-MinBetFrame);
  #Create a unique well and object ID
  # One ID per tracked cell: well + perturbation + the tracking object number.
  TrackedObjectsDF <- TrackedObjectsDF %>% mutate(UniqWellPertObjID = paste(Well_Name, UniquePerturb, CP_Object, sep = "_"));
  #Create a unique cell and perturb
  # Grouping key for plotting/aggregating by perturbation (cell line + perturbation).
  TrackedObjectsDF <- TrackedObjectsDF %>% mutate(UniqCellPertID = paste(Cell_Line, UniquePerturb, sep = "_"));
  
  ###Calculate the area of the cell
  # Total cell footprint = nucleus area + cytoplasm area (used to scale background).
  TrackedObjectsDF <- TrackedObjectsDF %>% mutate(TotalArea = Area_DAPI + Cyto_Area);
  
  #TMREQUANT <- "INT";
  
  #### TMRE RELATED CALCULATIONS
  #TMREDiff: MeanTMRE - MinTMRE
  # Background-subtracted TMRE signal. Which formula is used depends on TMREQUANT:
  #   ALL    -> whole-cell mean minus local background
  #   CYTO   -> cytoplasmic mean minus local background
  #   INTLOG -> log of integrated intensity
  #   INT    -> integrated intensity minus (background * cell area); negatives floored at 0
  if (TMREQUANT == "ALL"){
    TrackedObjectsDF <- TrackedObjectsDF %>% mutate(Diff_TMRE = pmax(0, Expand_Mean_TMRE - LocBKG_LQ_TMRE));
  } else if (TMREQUANT == "CYTO"){
    TrackedObjectsDF <- TrackedObjectsDF %>% mutate(Diff_TMRE = Cyto_Mean_TMRE - LocBKG_LQ_TMRE);
  } else if (TMREQUANT == "INTLOG"){
    TrackedObjectsDF <- TrackedObjectsDF %>% mutate(Diff_TMRE = log(Expand_INT_TMRE));
  } else if (TMREQUANT == "INT"){
    TrackedObjectsDF <- TrackedObjectsDF %>% mutate(Diff_TMRE = pmax(0, Expand_INT_TMRE - LocBKG_LQ_TMRE*TotalArea));
  }
  
  
  #MaxTMREDiff: The maximum TMREDiff value for each object
  # Running (cumulative) max of TMRE for each cell -- the brightest it has been so far.
  TrackedObjectsDF <- TrackedObjectsDF %>% group_by(UniqWellPertObjID) %>% mutate(Max_TMRE = cummax(Diff_TMRE));
  
  
  #Minimum TMRE Value
  ##For now the minimum TMRE value is included as a part of the Diff-TMRE calculation
  # Floor for normalization is fixed at 0 here (alternative per-cell min is commented out).
  TrackedObjectsDF <- TrackedObjectsDF %>% group_by(UniqWellPertObjID) %>% mutate(MinTMREVal = 0);
  #TrackedObjectsDF <- TrackedObjectsDF %>% group_by(UniqWellPertObjID) %>% mutate(MinTMREVal = min(Diff_TMRE)-0.001);
  #TrackedObjectsDF <- TrackedObjectsDF %>% filter(MinTMREVal > 0);
  
  
  #TMRENorm: TMREDiff normalized to the cumulative max for each object
  # Scale each cell's trace to 0-1 against its own running max (1 = peak, 0 = floor).
  TrackedObjectsDF <- TrackedObjectsDF %>% group_by(UniqWellPertObjID) %>% mutate(Norm_TMRE = (Diff_TMRE-MinTMREVal)/(Max_TMRE-MinTMREVal));
  
  
  #Calculate the max for each object at each time point
  #This current approach floors everything to 0
  #TrackedObjectsDF <- TrackedObjectsDF %>% group_by(UniqWellPertObjID) %>% mutate(Norm_TMREte = (Diff_TMRE-MinTMREVal)/(Max_TMRE-MinTMREVal));
  #TrackedObjectsDF <- TrackedObjectsDF %>% mutate(UniqWOT = paste(UniqWellPertObjID, Timeframe, sep = "_"));
  #TrackedObjectsDF <- TrackedObjectsDF %>% group_by(UniqWOT) %>% mutate(Norm_TMRE = max(Norm_TMREte, 0));
  
  #Exclude objects where the NormTMRE is a number divided by 0
  #If for any object the Max_TMRE value was 0, the cell should be excluded
  #Note that this would only happen is the TMRE value starts at 0
  # Drop any cell whose max TMRE was 0 (normalization would divide by zero).
  TrackedObjectsDF <- TrackedObjectsDF %>% group_by(UniqWellPertObjID) %>% mutate(MaxWasZero = min(Max_TMRE));
  TrackedObjectsDF <- TrackedObjectsDF %>% filter(MaxWasZero > 0);
  
  
  
  
  #TMRENormCumMin:
  # Running minimum of the normalized trace (monotonically non-increasing "envelope").
  TrackedObjectsDF <- TrackedObjectsDF %>% group_by(UniqWellPertObjID) %>% mutate(Norm_TMRE_CMin = cummin(Norm_TMRE));
  #Minimum Normalized TMRE Intensity
  # The lowest normalized value the cell ever reached.
  TrackedObjectsDF <- TrackedObjectsDF %>% group_by(UniqWellPertObjID) %>% mutate(Norm_TMRE_TotMin = min(Norm_TMRE));
  #TMRENormAUC: Area under curve of TMREDiff normalized to the cumulative max for each object
  # Trapezoidal area under the normalized TMRE-vs-time curve: a key per-cell death metric.
  TrackedObjectsDF <- TrackedObjectsDF %>% group_by(UniqWellPertObjID) %>% mutate(Norm_TMRE_AUC = AUC(TimeMin, Norm_TMRE, method = "trapezoid"));
  
  #Remove data that was not properly tracked
  #Remove NaN
  # Drop every cell that has any NaN in its normalized trace.
  RemObj <- TrackedObjectsDF %>% filter(is.na(Norm_TMRE));
  lenRem <- nrow(RemObj);
  if (lenRem > 0){
    for (remI in 1:lenRem){
      RemID <- RemObj$UniqWellPertObjID[remI];
      TrackedObjectsDF<-TrackedObjectsDF %>% filter(UniqWellPertObjID != RemID)
    }
  }
  
  
  #TMRELossTime: The time at which TMRE gets to a specified value = LossValue
  # Per-cell "death time": time at which normalized TMRE permanently drops below 0.6.
  TrackedObjectsDF <- TrackedObjectsDF %>% group_by(UniqWellPertObjID) %>% mutate(Norm_TMRE_LT = LossTime(TimeMin, Norm_TMRE, 0.6));
  #F_Max_TMRE: The overall maximum TMRE value for filtering
  # Overall (not running) max TMRE for each cell -- used as a QC filter value.
  TrackedObjectsDF <- TrackedObjectsDF %>% group_by(UniqWellPertObjID) %>% mutate(F_Max_TMRE = max(Diff_TMRE));
  
  #### DAPI RELATED CALCULATIONS
  #DAPIDiff: MeanDAPI-MinDAPI
  # DAPI signal per timepoint (here simply the mean DAPI value).
  TrackedObjectsDF <- TrackedObjectsDF %>% mutate(Diff_DAPI = Mean_DAPI);
  #DAPI_Obj_Avg: Average of DAPI intensity across all conditions
  # Per-cell average DAPI -- used as a QC filter and for animations.
  TrackedObjectsDF <- TrackedObjectsDF %>% group_by(UniqWellPertObjID) %>% mutate(DAPI_Obj_Avg = mean(Diff_DAPI));
  
  ######## START GLOBAL PLOTS
  
  if (PLOTGLOBAL == TRUE){
    
    #### GLOBAL PLOTS BEFORE OBJECT SELECTION
    # Generate summaries of the different objects in all wells
    # One row per cell across the whole plate, used for the "prior" global plots.
    SummTO <- TrackedObjectsDF %>% group_by(UniqWellPertObjID) %>% 
      summarise(Well_Name = first(Well_Name), TMRELossTime = first(Norm_TMRE_LT), TMREAUC = first(Norm_TMRE_AUC), FinalXLoc = last(Loc_X), FinalYLoc = last(Loc_Y),
                meanDAPI = mean(Mean_DAPI), CP_Object = first(CP_Object), InitialIntensity = first(Diff_TMRE), 
                Max_TMRE = first(Max_TMRE), meanDAPI = mean(Diff_DAPI), F_Max_TMRE = first(F_Max_TMRE), UniquePerturb = first(UniquePerturb));
    
    # Build the global deck and add the pre-filtering slides.
    GlobalDoc <- read_pptx();
    GlobalDoc <- PlotGlobalCondition(GlobalDoc, SummTO, "prior");
    
  } 
  
  if (TERTIARY == TRUE) {
    ## Select Objects based on the filters
    # Apply the per-plate QC cutoffs: minimum TMRE brightness, minimum DAPI,
    # and a maximum time. Cells/timepoints failing these are dropped.
    TrackedObjectsDF <- TrackedObjectsDF %>% filter(Max_TMRE > MinimumTMRECut);
    TrackedObjectsDF <- TrackedObjectsDF %>% filter(DAPI_Obj_Avg > MinimumDAPICut);
    TrackedObjectsDF <- TrackedObjectsDF %>% filter(TimeMin < CutoffTime);
    # Plate-specific extra rule: for plate 36742, keep only cells that actually
    # depolarized substantially (normalized min below 0.5).
    if (PlateIdentifier == 36742){
      print("Plate36742");
      TrackedObjectsDF <- TrackedObjectsDF %>% filter(Norm_TMRE_TotMin < 0.5)
      
    }
    
    # TrackedObjectsDF <- TrackedObjectsDF %>% group_by(UniqWellPertObjID) %>% filter(F_Max_MTG < 0.25);
    # TrackedObjectsDF <- TrackedObjectsDF %>% group_by(UniqWellPertObjID) %>% filter(F_Max_TMRE < 0.03);
    #TrackedObjectsDF <- TrackedObjectsDF %>% group_by(UniqWellPertObjID) %>% filter(DAPI_Obj_Avg > 0.0025)
    print("Tertiary Filtering Complete");
  }
  
  if (PLOTGLOBAL == TRUE){  
    #### GLOBAL PLOTS AFTER OBJECT SELECTION  
    # Generate summaries of the different objects in all wells
    # Re-summarize the now-filtered data for the "after" global plots.
    SummTO <- TrackedObjectsDF %>% group_by(UniqWellPertObjID) %>% 
      summarise(Well_Name = first(Well_Name), TMRELossTime = first(Norm_TMRE_LT), TMREAUC = first(Norm_TMRE_AUC), FinalXLoc = last(Loc_X), FinalYLoc = last(Loc_Y),
                meanDAPI = mean(Mean_DAPI), CP_Object = first(CP_Object), InitialIntensity = first(Diff_TMRE), 
                Max_TMRE = first(Max_TMRE), meanDAPI = mean(Diff_DAPI), F_Max_TMRE = first(F_Max_TMRE), UniquePerturb = first(UniquePerturb));
    
    GlobalDoc <- PlotGlobalCondition(GlobalDoc, SummTO, "after");
    
    # Print global plots
    # Write the global deck (before + after slides) to disk.
    TargetName <- paste(PlateIdentifier, "_global_plots.pptx", sep = "");
    print(GlobalDoc, target = TargetName);
    
  }
  
  
  
  
  
  
  
  # Remove objects where there is a major fluctuation in the TMRE intensity
  # BLINKCORR: TMRE should decay monotonically; a sudden one-frame spike up is a
  # tracking/segmentation artifact ("blink"). This pass detects such spikes and
  # repairs the offending point by averaging its two neighbors. Work is split
  # across wells and run in parallel.
  if (BLINKCORR == TRUE){
    
    #Removing objects
    print("Correcting Objects")
    
    library(foreach);
    library(doParallel);
    
    # Spin up a 25-worker parallel cluster.
    cl <- parallel::makeCluster(25);
    doParallel::registerDoParallel(cl);
    
    
    #Generate a data frame with the total number of wells
    WellNames <- as.data.frame(TrackedObjectsDF$Well_Name);
    WellNames <- distinct(WellNames);
    
    #Determine the total number of wells
    numwells <- nrow(WellNames);
    
    
    #Troubleshooting variable
    ind <- 2;                            # placeholder (overwritten by foreach)
    
    #For every well (marked by ind), run through the object tracking
    # foreach over wells; each worker returns a corrected data frame, all rbind-ed.
    MasterDataFrameOutput <- foreach(ind=1:numwells, .combine = 'rbind', .inorder = FALSE, .packages = c('dplyr')) %dopar% {
      
      #Determine the well of interest
      WellofInterest <- as.character(WellNames[ind,1]);
      
      #Select data from only the well of interest
      WellTrackedObjectsDF <- filter(TrackedObjectsDF, Well_Name == WellofInterest);
      
      #Create a list of all of the different objects from the entire experiment
      UniqueObjects <- WellTrackedObjectsDF %>% select(matches("UniqWellPertObjID"));
      UniqueObjects <- distinct(UniqueObjects);
      TotalObjects <- 0;                 # counter of cells kept for this well
      
      #write the file name
      # A small marker file written then deleted -- acts as a crude progress indicator.
      OutputFileName <- paste("ParallelFile-", WellofInterest, "-Rows-",nrow(UniqueObjects),".csv", sep = "");
      write.csv(WellofInterest, OutputFileName);
      
      #troubleshoot
      objid <- 3;                        # placeholder (overwritten by the loop)
      
      #Determine the maximum timeframe
      MaxTimeF <- max(WellTrackedObjectsDF$Timeframe);
      MaxTimeM2 <- MaxTimeF - 2;
      
      #Make sure that the objects don't positibely fluctuate between 2 time points
      # ---- loop over every cell in this well ----
      for (objid in 1:nrow(UniqueObjects)){
        
        #Select the object
        print(objid);
        ObjOfInt <- UniqueObjects$UniqWellPertObjID[objid];
        TrackedObjOfInt <- WellTrackedObjectsDF %>% filter(UniqWellPertObjID == ObjOfInt);
        
        #Determine the maximum and minimum time frame
        MaxTimeF <- max(TrackedObjOfInt$Timeframe);
        MaxTimeM2 <- MaxTimeF - 1;
        
        #Unclear why, but occasionally, the first time point is lost.
        #This eliminates any time points that do not start with t = 1
        #We can make this more generalizable to exclude anything with "NA"
        MinTimeF <- min(TrackedObjOfInt$Timeframe)
        
        # Only process cells whose track actually starts at frame 1.
        if (MinTimeF == 1){
          # Compare each frame to the one two steps later; a large positive
          # difference (TMRE jumping back up) flags a blink.
          PreTMRE <- TrackedObjOfInt$Norm_TMRE[1:MaxTimeM2];
          PostTMRE <- TrackedObjOfInt$Norm_TMRE[2:MaxTimeF];
          DiffTMRE <- PreTMRE - PostTMRE;
          MinDiff <- min(DiffTMRE);
          print(MinDiff)
          
          
          #If there is a rebound greater than -0.2, this should be corrected
          #In it's current form, this reviews every single data point.
          
          DiffThreshold <- -0.2;
          
          #if something in the object is below the rebound threshold, this needs to be corrected
          # A drop more negative than -0.2 means TMRE rebounded sharply -> fix needed.
          if (MinDiff < DiffThreshold){
            #Fix the object
            #Loop over the time frames
            fixtimeind <- 3;             # placeholder (overwritten by the loop)
            
            #FIX LOOP
            #This can only start at the second time point, and go to one timepoint before the end
            for (fixtimeind in 2:(nrow(TrackedObjOfInt)-1)){
              
              #Calculate the difference between the first and second time frame
              TMREDiffVal <- TrackedObjOfInt$Norm_TMRE[fixtimeind + 1] - TrackedObjOfInt$Norm_TMRE[fixtimeind];
              
              #If the rebound difference is greater than the threshold, then calculate the new value of the intermediate time frame
              # Replace the dipped point with the average of its neighbors.
              ReboundThreshold <- 0.2;
              if (TMREDiffVal > ReboundThreshold){
                TrackedObjOfInt$Norm_TMRE[fixtimeind] <- (TrackedObjOfInt$Norm_TMRE[fixtimeind + 1] + TrackedObjOfInt$Norm_TMRE[fixtimeind-1])/2;
                print("FIXPOINT");
              }
              
            }#end the fix loop
          }#end diff threshold
          
          
          #Once fixed, or if no fix was actually needed, add the object
          # Keep the cell (corrected or not) by appending it to this well's output.
          TotalObjects <- TotalObjects + 1;
          
          #Attach the object
          if (TotalObjects == 1){
            NewTrackedObjectsDF <- TrackedObjOfInt;
          }
          if (TotalObjects > 1){
            NewTrackedObjectsDF <- rbind(NewTrackedObjectsDF, TrackedObjOfInt);
          }
          
          
        }
        
        
      }
      
      #Delete the temporary file
      if (file.exists(OutputFileName)){ 
        #Delete file if it exists
        file.remove(OutputFileName);
      }
      
      #If there is nothing tracked
      # Guard: if no cells qualified, return an empty (impossible-frame) data frame.
      if (TotalObjects == 0){
        NewTrackedObjectsDF <- WellTrackedObjectsDF %>% filter(Timeframe == 999999);
      }
      
      
      #Output to bind
      NewTrackedObjectsDF                # this well's result, fed to .combine = 'rbind'
      
    }
    
    parallel::stopCluster(cl);           # shut the parallel cluster down
    
    TrackedObjectsDF <- MasterDataFrameOutput;     # replace data with the blink-corrected version
    
  }# End if BLINKCORR is TRUE
  
  
  
  # Remove objects where there is a major fluctuation in the TMRE intensity
  # REMOVEOBJ: unlike BLINKCORR (which repairs points), this pass DISCARDS whole
  # cells whose TMRE rises substantially between non-adjacent frames -- a sign of
  # bad tracking, since real TMRE should not recover. Also parallelized by well.
  if (REMOVEOBJ == TRUE){
    
    #Removing objects
    print("Removing Objects")
    
    library(foreach);
    library(doParallel);
    
    # Spin up a 25-worker parallel cluster.
    cl <- parallel::makeCluster(25);
    doParallel::registerDoParallel(cl);
    
    
    #Generate a data frame with the total number of wells
    WellNames <- as.data.frame(TrackedObjectsDF$Well_Name);
    WellNames <- distinct(WellNames);
    
    #Determine the total number of wells
    numwells <- nrow(WellNames);
    
    
    #Troubleshooting variable
    ind <- 2;                            # placeholder (overwritten by foreach)
    
    #For every well (marked by ind), run through the object tracking
    # foreach over wells; each worker returns its kept cells, all rbind-ed together.
    MasterDataFrameOutput <- foreach(ind=1:numwells, .combine = 'rbind', .inorder = FALSE, .packages = c('dplyr')) %dopar% {
      
      #Determine the well of interest
      WellofInterest <- as.character(WellNames[ind,1]);
      
      #Select data from only the well of interest
      WellTrackedObjectsDF <- filter(TrackedObjectsDF, Well_Name == WellofInterest);
      
      #Create a list of all of the different objects from the entire experiment
      UniqueObjects <- WellTrackedObjectsDF %>% select(matches("UniqWellPertObjID"));
      UniqueObjects <- distinct(UniqueObjects);
      TotalObjects <- 0;                 # counter of cells kept for this well
      
      #write the file name
      # Crude progress-marker file (written then deleted).
      OutputFileName <- paste("ParallelFile-", WellofInterest, "-Rows-",nrow(UniqueObjects),".csv", sep = "");
      write.csv(WellofInterest, OutputFileName);
      
      #troubleshoot
      objid <- 9;                        # placeholder (overwritten by the loop)
      
      #Determine the maximum timeframe
      MaxTimeF <- max(WellTrackedObjectsDF$Timeframe);
      MaxTimeM2 <- MaxTimeF - 2;
      
      #Make sure that the objects don't positibely fluctuate between 2 time points
      # ---- loop over every cell in this well ----
      for (objid in 1:nrow(UniqueObjects)){
        
        #Select the object
        print(objid);
        ObjOfInt <- UniqueObjects$UniqWellPertObjID[objid];
        TrackedObjOfInt <- WellTrackedObjectsDF %>% filter(UniqWellPertObjID == ObjOfInt);
        
        #Determine the maximum and minimum time frame
        MaxTimeF <- max(TrackedObjOfInt$Timeframe);
        MaxTimeM2 <- MaxTimeF - 2;
        
        #Unclear why, but occasionally, the first time point is lost.
        #This eliminates any time points that do not start with t = 1
        #We can make this more generalizable to exclude anything with "NA"
        MinTimeF <- min(TrackedObjOfInt$Timeframe)
        
        # Only consider cells whose track starts at frame 1.
        if (MinTimeF == 1){
          # Difference between each frame and the frame two steps later.
          PreTMRE <- TrackedObjOfInt$Norm_TMRE[1:MaxTimeM2];
          PostTMRE <- TrackedObjOfInt$Norm_TMRE[3:MaxTimeF];
          DiffTMRE <- PreTMRE - PostTMRE;
          MinDiff <- min(DiffTMRE);
          print(MinDiff)
          
          #Conditions to keep the object
          # Keep the cell only if TMRE never rebounds by more than 0.25;
          # otherwise it is treated as a tracking error and dropped entirely.
          if (MinDiff > -0.25){
            TotalObjects <- TotalObjects + 1;
            if (TotalObjects == 1){
              NewTrackedObjectsDF <- TrackedObjOfInt;
            }
            if (TotalObjects > 1){
              NewTrackedObjectsDF <- rbind(NewTrackedObjectsDF, TrackedObjOfInt);
            }
          }
        }
        
        
      }
      
      #Delete the temporary file
      if (file.exists(OutputFileName)){ 
        #Delete file if it exists
        file.remove(OutputFileName);
      }
      
      #If there is nothing tracked
      # Guard: if no cells survived, return an empty (impossible-frame) data frame.
      if (TotalObjects == 0){
        NewTrackedObjectsDF <- WellTrackedObjectsDF %>% filter(Timeframe == 999999);
      }
      
      
      #Output to bind
      NewTrackedObjectsDF                # this well's surviving cells
      
    }
    
    parallel::stopCluster(cl);           # shut the parallel cluster down
    
    TrackedObjectsDF <- MasterDataFrameOutput;     # replace data with the cleaned version
    
  }# End if REMOVEOBJ is TRUE
  
  
  
  
  
  
  
  ####### END GLOBAL PLOTS
  ### CONDITION PLOTS: WELL
  
  # Per-well deck: one block of slides for each well, written to its own pptx.
  if (PLOTWELL == TRUE){
    
    doc <- read_pptx();
    #Starting page of the well document
    doc <- add_slide(doc, layout = "Title and Content", master = "Office Theme");
    slidetitle <- "Well Specific Information";
    doc <- ph_with(x=doc, value = slidetitle, location = ph_location_type(type = "title"));
    ConditName <- "Well_Name";                     # group plots by well
    doc <- PlotConditions(TrackedObjectsDF, doc, ConditName, makegifs=FALSE, DBPComp = FALSE)
    TargetName <- paste(PlateIdentifier, "_well_plots.pptx", sep = "");
    print(doc, target = TargetName);
    
  }
  
  # Per-perturbation deck: one block of slides per cell-line+perturbation combo.
  if (PLOTCONDITIONS == TRUE){
    
    TrackedSubset <- TrackedObjectsDF;
    
    ### CONDITION PLOTS: PERTURB
    doc <- read_pptx();
    #Starting page of the well document
    doc <- add_slide(doc, layout = "Title and Content", master = "Office Theme");
    slidetitle <- "Perturbation Specific Information";
    doc <- ph_with(x=doc, value = slidetitle,  location = ph_location_type(type = "title"));
    ConditName <- "UniqCellPertID";                # group plots by perturbation
    location                                       # NOTE: stray statement -- has no effect / likely leftover
    ####
    
    doc <- PlotConditions(TrackedObjectsDF, doc, ConditName, makegifs=FALSE, DBPComp = FALSE, NoDrugLabel = "NONE_PUMA_66.6");
    TargetName <- paste(PlateIdentifier, "_perturbation_plots.pptx", sep = "");
    print(doc, target = TargetName);
    
    
  }
  
  
  ##################################################################
  
  ##### GENERATE SUMMARY CSV FILES
  ##### Note that these summary files are independent of whether the plotting by wel
  ##### or by perturbation have occured
  ##### only do this if this is the tertiary analysis
  
  if (TERTIARY == TRUE){
    
    ##### Generate summaries of the different objects in all wells
    # PER-CELL summary: one row per tracked cell with its death metrics, position,
    # DAPI stats, and identifiers. This is the main object-level output table.
    SummTO <- TrackedObjectsDF %>% group_by(UniqWellPertObjID) %>% 
      summarise(Well_Name = first(Well_Name), 
                TMRELossTime = first(Norm_TMRE_LT), 
                TMREAUC = first(Norm_TMRE_AUC),
                FinalXLoc = last(Loc_X), 
                FinalYLoc = last(Loc_Y),
                meanDAPI = mean(Mean_DAPI), 
                CP_Object = first(CP_Object), 
                InitialIntensity = first(Diff_TMRE), 
                Max_TMRE = first(Max_TMRE), 
                F_Max_TMRE = first(F_Max_TMRE), 
                meandiffDAPI = mean(Diff_DAPI), 
                finalDAPI = last(Diff_DAPI),
                DAPI_Obj_Avg = first(DAPI_Obj_Avg));
    
    # Link the well information to the information from the plate
    # Re-attach plate annotation (drug, peptide, etc.) to the per-cell summary.
    SummTO <- SummTO %>% left_join(AnnotatePlateDF, by = "Well_Name");
    

    # Write the per-cell summary CSV.
    TargetName <- paste("OUTPUT_ObjectSummary_", PlateIdentifier,"_", CellIdentifier, ".csv", sep = "");
    setwd(LocOutput);
    write.csv(SummTO, TargetName);
    setwd(WorkingDir);
    write.csv(SummTO, TargetName);
    #####
    
    
    # Build a combined cell-line + perturbation key for the next grouping.
    SummTO <- SummTO %>% ungroup() %>% mutate(Uniq = paste(Cell_Line, UniquePerturb, sep = "_")); #Exclude wells that did not have annotation
    
    ##### Generate summary metrics within a specific perturbation
    # PER-PERTURBATION summary: for each perturbation, the mean/SD/Gini/IQR of the
    # death metrics across all its cells. Gini captures population HETEROGENEITY
    # (how uniformly or variably the cells responded), not just the average.
    PerturbSummTO <- SummTO %>% group_by(Uniq) %>% 
      summarise(CP_Count = max(CP_Object),
                TMRE_LT_Mean = mean(TMRELossTime), 
                TMRE_LT_SD = sd(TMRELossTime), 
                TMRE_LT_Gini = Gini(TMRELossTime), 
                TMRE_AUC_Mean = mean(TMREAUC), 
                TMRE_AUC_SD = sd(TMREAUC), 
                TMRE_AUC_Gini = Gini(TMREAUC),
                TMRE_AUC_iQR = IQR(TMREAUC),
                TotObj = n());
    
    # Write the per-perturbation summary CSV.
    TargetName <- paste("OUTPUT_PerturbationSummary_", PlateIdentifier,"_", CellIdentifier,".csv", sep = "");
    setwd(LocOutput)
    write.csv(PerturbSummTO, TargetName);
    setwd(WorkingDir)
    write.csv(PerturbSummTO, TargetName);
    #####
    
    
    ##### Generate summary metrics within a specific perturbation
    # PER-WELL summary: same statistics as above but grouped by individual well.
    WellSummTO <- SummTO %>% group_by(Well_Name) %>% 
      summarise(CP_Count = max(CP_Object), 
                TMRE_LT_Mean = mean(TMRELossTime), 
                TMRE_LT_SD = sd(TMRELossTime), 
                TMRE_LT_Gini = Gini(TMRELossTime), 
                TMRE_AUC_Mean = mean(TMREAUC), 
                TMRE_AUC_SD = sd(TMREAUC), 
                TMRE_AUC_Gini = Gini(TMREAUC),
                UniquePerturb = first(UniquePerturb),
                TotObj = n());
    
    # Write the per-well summary CSV.
    TargetName <- paste("OUTPUT_WellSummary_", PlateIdentifier,"_", CellIdentifier, ".csv", sep = "");
    setwd(LocOutput)
    write.csv(WellSummTO, TargetName);
    setwd(WorkingDir)
    write.csv(WellSummTO, TargetName);
    
    # Also write the full processed long-format table (every cell, every frame).
    TargetName <- paste("OUTPUT_TimeResolved_", PlateIdentifier,"_", CellIdentifier, ".csv", sep = "");
    setwd(LocOutput)
    write.csv(TrackedObjectsDF, TargetName);
    setwd(WorkingDir)
    write.csv(TrackedObjectsDF, TargetName);
    
    ##### END WRITE KEY FILES
  } #end if statement for writing the files
  
} #end loop over all of the files
```
