## Supplementary material for "Ramp-up dynamic BH3 profiling expands rapid functional drug testing to solid tumor core biopsies": ZIP of RUDBP pipeline: RUDBP_README.pdf

### RUDBP Primary Tumor Analysis Pipeline

#### Overview

This pipeline processes Ramp-Up Dynamic BH3 Profiling (RUDBP) experiments performed on primary tumor samples. It takes raw microscopy images as input and produces per-cell delta priming measurements, time-resolved mitochondrial potential traces, cyclic immunofluorescence (CyCIF) molecular identity assignments, and publication-quality figures.

The pipeline is designed for primary tumor samples where immunofluorescence staining is performed after the live-cell assay to assign molecular identity (e.g. EpCAM/PanCK positivity to gate tumor epithelial cells) to each tracked cell. Cell line experiments are a subset of this pipeline and do not require Steps 11–16.

All scripts run on Windows (`C:/RTDBP/RUDBP_Primary/` as the root directory). Batch processing is controlled by small CSV driver files in `BatchAnalysis/<StepNumber>-<StepName>/`.

---

#### Conceptual background

**RUDBP** delivers BH3 peptides in a ramp (increasing concentration over time) rather than a fixed titration, eliminating the pilot experiment required by classical DBP. A single imaging run captures the full peptide response curve. TMRE (tetramethylrhodamine ethyl ester) fluorescence tracks mitochondrial membrane potential in live cells; loss of TMRE signal indicates mitochondrial outer membrane permeabilization (MOMP) in response to peptide.

**Delta priming** quantifies how much a drug treatment shifts a cell's apoptotic sensitivity relative to DMSO-treated cells at the same peptide exposure:

> `DeltaPriming = DMSO_Mean_TMREAUC − cell's TMREAUC`

Positive values indicate increased sensitivity (priming); negative values indicate decreased sensitivity (de-priming).

**TimeDeltaPriming** is the time-resolved analogue, computed at each imaging timepoint:

> `TimeDeltaPriming = Mean_Norm_TMRE_DMSO(t) − cell's Norm_TMRE(t)`

**CyCIF** (cyclic immunofluorescence) is performed after the live-cell assay. Cells are fixed, stained with antibody panels across multiple cycles, and the resulting images are registered back to the live-cell coordinate system to assign molecular identity to each tracked cell.

---

#### Directory structure

```
C:/RTDBP/RUDBP_Primary/
├── BatchAnalysis/
│   ├── 01-PlateAnnotation/
│   ├── 02-FileFinder/
│   ├── 03-Rename/
```

```
│   ├── 04-Registration/
│   ├── 05-FileSplit/
│   ├── 06-CellProfiler_RUDBP/        (run interactively)
│   ├── 07-ObjectTracking/
│   ├── 08-SecondaryAnalysis/
│   ├── 09-TertiaryAnalysis/
│   ├── 10-CellLine_DeltaPriming/     (cell lines only)
│   ├── 11-CyCIF_CopyFile/
│   ├── 12-CyCIF_Registration/        (run interactively in ImageJ)
│   ├── 13-CyCIF_CellProfiler/        (run interactively)
│   ├── 14-CyCIFLink/
│   ├── 15-CyCIFLinkLabels/
│   ├── 16-Select_DeltaPriming/
│   ├── 17-TimeResolvedPPTX/
│   └── 18-TsunamiPlot/
└── <PlateID>/
    ├── RawData/                       (original microscopy files)
    ├── Analysis/
    │   └── <CellID>/
    │       ├── CellProfiler/          (RUDBP pipeline output)
    │       ├── DeltaPriming/          (Step 16 plots)
    │       ├── PeakTimePriming/       (Step 17 outputs)
    │       ├── PlotOfDelta/           (Step 17 SVGs)
    │       └── TsunamiPlots/
    │           ├── BIM/
    │           └── PUMA/
    └── CyCIF/
        └── <CellID>/
            ├── RawData/               (CyCIF microscopy files)
            ├── CellProfiler/          (CyCIF pipeline output)
            └── CyCIF/                 (working folder for Steps 14–15)
```

---

#### Pipeline steps

##### Step 1 — Plate annotation

**Script:** `FullVariableTransform-v2.R`
**Batch folder:** `01-PlateAnnotation/`

Generates a plate annotation file mapping well positions to experimental conditions (drug, drug concentration, peptide, peptide concentration, cell line). Not always used — experiments with a simple, manually specified layout may skip this step and provide the annotation directly. Output feeds into downstream steps as the metadata table that gets joined to cell-level measurements.

---

##### Step 2 — File finder

**Script:** `FileFinder_V2_Seagate.R`<br>
**Batch folder:** `02-FileFinder/`

Locates raw microscopy image files for each plate on the Seagate drive and builds a file manifest. Handles the case where images are distributed across multiple drive locations or naming conventions. Output is a CSV mapping PlateID to file paths used by the rename step.

---

##### Step 3 — File rename

**Script:** `1-Rename.py`<br>
**Batch folder:** `03-Rename/`

Renames raw image files into a standardized naming convention expected by downstream CellProfiler and ImageJ scripts. Python script; run from the command line or an IDE.

---

##### Step 4 — ImageJ registration (RUDBP)

**Script:** `RUDBP_YESShrinkRegister_V5.ijm`<br>
**Batch folder:** `04-Registration/`<br>
**Run:** Interactively in ImageJ/Fiji

Registers image stacks for each well across the RUDBP time course. Uses rolling-ball background subtraction (radius 15 px) followed by MultiStackReg rigid-body registration, with the Hoechst/DAPI channel (w1) as the reference. The registration transform computed for w1 is applied to the remaining wavelength channels (w2, w3, w4). This corrects for stage drift and cell movement across the imaging time course.

Output: registered multi-channel TIFF stacks per well, used as input for CellProfiler.

---

##### Step 5 — File split

**Script:** `FileSplit_V5_Batch.R`<br>
**Batch folder:** `05-FileSplit/`

Splits multi-well or multi-site image files into per-well files in the format expected by the CellProfiler RUDBP pipeline. Handles plate-level file organization prior to CellProfiler processing.

---

##### Step 6 — CellProfiler RUDBP pipeline

**Pipeline:** `RTDBP_V6_BATCH.cppipe`<br>
**Run:** Interactively in CellProfiler 4.1.3

Segments nuclei and cells in each registered image, tracks objects across the time course, and measures per-cell TMRE intensity at each timepoint. Key measurements extracted: nuclear area, nuclear integrated DAPI intensity, mean DAPI intensity, nuclear centroid (X/Y), mean TMRE intensity per timepoint.

This step produces the primary cell-level measurement data used by all downstream analysis steps. Run interactively — CellProfiler pipelines are not scripted in this workflow.

**Note:** This pipeline works for cell line experiments without secondary staining. For primary tumor experiments, the same pipeline is used; the CyCIF steps (11–15) run after this step and are matched back to these cell measurements in Step 14.

---

##### Step 7 — Object tracking

**Script:** `HeteroRTDBP_BATCH_Object_Track_v9-FLEX.R`
**Batch folder:** `07-ObjectTracking/`

Links CellProfiler-detected objects across timepoints into continuous cell tracks. Handles the heterogeneous (multi-peptide, multi-drug) plate layout. Key outputs per cell: `UniqWellPertObjID` (unique identifier linking a cell across all timepoints and downstream steps), `FinalXLoc`/`FinalYLoc` (last-recorded nuclear centroid position, used for spatial matching in Step 14), TMRE trace per timepoint.

Parallelized across wells using `doParallel`/`foreach` with PSOCK workers. `vroom` used for fast CSV reading.

**Driver file columns:** `PlateID`, `CellID`

---

##### Step 8 — Secondary analysis

**Script:** `RUDBP-SecondaryAnalysis-V7-BATCH.R`
**Batch folder:** `08-SecondaryAnalysis/`

Computes per-cell summary statistics from the tracked TMRE traces: AUC (area under the normalized TMRE curve), TMRE loss time, minimum TMRE value. Applies QC filters (e.g. nuclear loss check). Annotates cells with experimental metadata (drug, concentration, peptide, cell line) from the plate annotation. Produces `OUTPUT_ObjectSummary_<PlateID>_<CellID>.csv` — the per-cell summary table that feeds Steps 10, 14, and 16.

---

##### Step 9 — Tertiary analysis

**Script:** `RUDBP-TertiaryAnalysis-V11.R`
**Batch folder:** `09-TertiaryAnalysis/`

Computes normalized TMRE traces (`Norm_TMRE`: each cell's TMRE divided by its value at t=0) and the per-cell AUC of the normalized trace (`Norm_TMRE_AUC`). Produces `OUTPUT_TimeResolved_<PlateID>_<CellID>.csv` — the long-format time-resolved table (one row per cell per timepoint) used by Steps 10 and 15–18.

Also produces interactive Plotly HTML plots of the population-level TMRE traces for QC inspection.

---

##### Step 10 — Cell line delta priming *(cell lines only)*

**Script:** `Cell_Line_DeltaPriming_v8.R`
**Batch folder:** `10-CellLine_DeltaPriming/`

Terminal analysis step for **cell line experiments** (no CyCIF). Computes TMREAUC-based delta priming, Wilcoxon rank-sum tests with BH FDR correction, three effect size measures (Probability of Superiority, Cliff's Delta, Standardized Mean Difference), time-resolved delta priming, and peak-time analyses. Produces the same output structure as Step 16 (the primary tumor equivalent) without the EpCAM/PanCK tumor cell gate.

No hardcoded drug exclusions are applied on data load — filtering should be performed upstream if needed.

**For primary tumor experiments, skip to Step 11.**

---

##### Step 11 — CyCIF file copy and rename

**Script:** `CyCIF_CopyFile_V3.R`
**Batch folder:** `11-CyCIF_CopyFile/`

Copies CyCIF raw image files from their acquisition location into the standardized working folder structure (`<PlateID>/CyCIF/<CellID>/RawData/`) and renames them to the convention expected by the ImageJ registration script. Handles multi-cycle CyCIF experiments where each cycle is acquired as a separate image set.

Also handles missing wavelength channels: if a cycle is missing w2, w3, or w4, the w1 (Hoechst/DAPI) channel is duplicated into the missing slot so CellProfiler and ImageJ scripts see a consistent 4-channel structure.

Orphaned wells (wells present in early cycles but not surviving to the final CyCIF cycle) are removed from the working set.

---

##### Step 12 — ImageJ CyCIF registration

**Script:** `PB_CyCIF_Registration.ijm`
**Run:** Interactively in ImageJ/Fiji

Registers CyCIF image stacks across cycles so that the same cell can be identified in each antibody panel. Uses the same approach as Step 4: rolling-ball background subtraction (radius 15 px), MultiStackReg rigid-body registration, w1 (Hoechst/DAPI) as reference channel, transform applied to w2–w4.

**Cycle 0** is the last live-cell imaging timepoint (acquired before fixation). It serves as the morphological anchor linking the live-cell coordinate system to the CyCIF coordinate system. All subsequent CyCIF cycles are registered relative to Cycle 0.

---

##### Step 13 — CellProfiler CyCIF pipeline

**Pipeline:** `RTDBP_Hetero_CyCIF_1_cyc.cppipe`
**Run:** Interactively in CellProfiler 4.1.3 (same version as Step 6)

Segments nuclei and measures per-cell fluorescence intensity across all CyCIF cycles and wavelengths. Three measurement compartments: All (whole cell), Nuc (nucleus), Cyto (cytoplasm).

Key outputs: nuclear centroid coordinates (`Nuc_Location_CenterMassIntensity_X/Y_W1_CYC00`) used as the spatial matching key in Step 14, integrated and mean intensities per channel per cycle.

Output file: `RTDBP_CYCIF_DATA.csv` with a two-row CellProfiler header (object type row + measurement name row).

---

##### Step 14 — CyCIF spatial cell matching

**Script:** `RTDBP-CyCIF_Linker_BATCH_V3.R`
**Batch folder:** `14-CyCIFLink/`

Links each CyCIF-detected cell to its corresponding live-cell tracked object by matching nuclear centroid coordinates. The live-cell final position (`FinalXLoc`/`FinalYLoc` from Step 7) is matched to the CyCIF Cycle 0 nuclear centroid (`CYCIF_X_Loc`/`CYCIF_Y_Loc` from Step 13) using a k-d tree spatial index.

**Matching parameters:**

- Tolerance: `toler = 5` (squared Euclidean distance in $px^2$; effective radius ≈ 2.24 px)
- 1-to-1 matching enforced: when two CyCIF cells claim the same tracked object, the closer one is kept (`slice_min` on squared distance)
- Algorithm: `RANN::nn2()` k-d tree, $O(N \log N)$; replaces original $O(N^2)$ while-loop

**File availability helper:** `EnsureFileAvailable()` checks for required input files in the working folder first; if absent, copies them from a known fallback location. Stops with an informative error if the file is not found in either location.

**Parallelism:** 12 PSOCK workers via `doParallel`/`foreach %dopar%`; `OutputDir` captured before cluster creation so workers can write progress marker files using absolute paths.

**CellProfiler header parsing:** `vroom(..., skip=2)` for data rows; `vroom(..., n_max=2)` for the two header rows, which are transposed and concatenated (`paste(C1, C2, sep="_")`) to form column names.

**Outputs:** `OUTPUT_ColumnNames.csv` + `OUTPUT_MergedOutput.csv` in the CyCIF working folder.

**Note:** The `Well_Name` column in the object summary is renamed by position (column 3) rather than by name. This is a known fragility — if the upstream export format changes, this rename will silently apply to the wrong column.

---

##### Step 15 — CyCIF label assignment and tumor cell scatter plot

**Script:** `RTDBP-CyCIF_LinkLabels_V2.R`
**Batch folder:** `15-CyCIFLinkLabels/`

Cleans the merged output from Step 14, translates CellProfiler compound column names to human-readable antibody labels, applies a nuclear loss filter, and joins the CyCIF molecular identity data to the time-resolved live-cell traces.

**Nuclear loss filter (`Nuc_Loss`):** retains cells where the minimum Hoechst integrated intensity across all CyCIF cycles divided by the Cycle 0 value exceeds 0.15. Cells below this threshold have lost their nucleus during the staining protocol and are excluded.

```
Nuc_Loss = min(W1_integrated_all_cycles) / W1_CYC00  >  0.15
```

**Column name translation:** `CycifAnnotation_File2.csv` maps CellProfiler compound names to antibody targets. Two rename passes are applied:

1. Raw rename: `CellProfiler_compound_name → Antibody_Location_Cycle_Wavelength` (preserves cycle and wavelength information) → saved as `SELECTRAW_CyCIF_Linked.csv`
2. Clean rename: strips cycle/wavelength suffixes → `Antibody_Target` only → saved as `SELECTCLEAN_CyCIF_Linked.csv`

**EpCAM/PanCK scatter plot:** an interactive Plotly HTML scatter plot of EpCAM vs. PanCK intensity is saved to both the CyCIF folder and the Analysis folder. This plot is the basis for setting the tumor cell gate in Step 16 — the user inspects it and manually records thresholds in `INPUT_EpCamPanCK_Cutoffs.csv`.

**Join:** time-resolved data joined to CyCIF data via `left_join` on `UniqWellPertObjID` (`relationship="many-to-one"` — many timepoints per cell, one CyCIF measurement per cell).

**Outputs:** `OUTPUT_TimeResolved_CyCIFLinked_*` and `OUTPUT_ObjectSummary_CyCIFLinked_*` in a timestamped subdirectory.

---

##### Step 16 — Primary tumor delta priming

**Script:** `PrimaryTumor_DeltaPriming_v11.R`
**Batch folder:** `16-Select_DeltaPriming/`

Terminal analysis step for primary tumor experiments. Applies the EpCAM/PanCK tumor epithelial cell gate, computes delta priming, runs statistical tests, and produces the full suite of output tables and plots.

**Manual input required:** Before running this step, inspect the EpCAM/PanCK scatter plot saved in Step 15 and create `INPUT_EpCamPanCK_Cutoffs.csv` in the Analysis folder. This file must have a single row with columns `EpCam` and `PanCK` holding the intensity thresholds for the gate. This is the human-in-the-loop intervention that separates primary tumor analysis from cell line analysis.

**Tumor cell gate:**

```r
EpCam > EpCamCutoff  AND  PanCK > PanCKCutoff
```

Non-tumor cells are saved to separate output files for reference but are not used further.

**Delta priming:**

```
DeltaPriming = DMSO_Mean_TMREAUC (per peptide) − cell's TMREAUC
```

**Statistical testing:** Wilcoxon rank-sum test (each non-DMSO treatment vs. DMSO within each peptide), BH FDR correction across all comparisons. Three effect size measures computed from the same test:

- Probability of Superiority: $W / (N_1 \times N_2)$; 0.5 = no effect
- Cliff's Delta: $2 \times PS - 1$; range −1 to +1
- Standardized Mean Difference: (mean difference) / pooled SD

**Time-resolved delta priming:**

```
TimeDeltaPriming = Mean_Norm_TMRE_DMSO(peptide, time) − cell's
Norm_TMRE(time)
```

**Peak-time analyses (two variants):**

- *Shared peak:* one peak timepoint per peptide, pooling all non-DMSO cells; all treatments read out at that shared time
- *Per-perturbation peak:* each drug finds its own peak independently; DMSO drawn at the same timepoint and tagged with `ComparisonGroup` to match reference to treatment

**Outputs** (in `DeltaPriming/` subfolder):

- Per-peptide wide CSVs of raw DeltaPriming values
- Summary statistics table (Mean/SD/N per Peptide × UniquePerturb)
- Statistical comparison table with BH-adjusted p-values and effect sizes
- BIM/PUMA time-resolved Excel workbooks (one sheet per timepoint)
- Shared and per-perturbation peak-time CSVs and Excel workbooks
- 13 plot types (Plotly HTML interactive and ggplot2 PNG/SVG)

---

##### Step 17 — Time-resolved delta priming PowerPoint and peak-time analysis

**Script:** `TimeResolved_DeltaPriming_PPTX_V10.R`
**Batch folder:** `17-TimeResolvedPPTX/`

Takes the time-resolved tumor data from Step 16 and produces: a PowerPoint deck per peptide (one slide per timepoint), peak-time selection outputs, publication-quality SVGs at the optimal timepoint, and summary statistics tables.

**Peak-time selection (`ComputePeakTimeLookup`):** Five independent metrics are computed for each peptide and recorded in `OUTPUT_PeakTimeLookup_*.csv` for transparency:

| Metric | Method |
| --- | --- |
| PseudoF | Between/within variance ratio of group medians |
| EffectSize (M2) | Mean standardised effect size vs. DMSO |
| NPositive (M3) | Count of treatments > 0.05 above DMSO median |
| Shared (M4) | Pooled median across all non-DMSO cells (reference baseline) |
| **Metric5 (M5)** | **Sum of \|mean(TimeDeltaPriming)\| across all non-DMSO treatments** |

**Metric 5 is used in the paper.** It is robust to directional heterogeneity: if one treatment primes and another de-primes, their signed means cancel in M2 but their absolute values add in M5. The other metrics are retained in the code for transparency and to allow independent verification of the timepoint choice — a principled justification for why M5 was selected over the alternatives.

Combo treatments are excluded from peak-time selection by default (they can pull the metric to early timepoints before single-agent drugs have acted). Override with `INPUT_ExcludePatterns.csv` per experiment.

**PlotOfDelta SVGs** (at M5 peak time, in `PlotOfDelta/` subfolder): violin+boxplot, boxplot only, beeswarm (downsampled to 200 pts/group), raincloud, and combined 2×2 panel. Dimensions: 180 × 120 mm, 8 pt Arial (Science Advances double-column format). Groups with fewer than 2 cells are dropped before passing to singleton-sensitive geoms.

**PowerPoint deck:** one `.pptx` per peptide; one slide per timepoint; shared y-axis across all slides (comparable across time); treatments ordered DMSO first then by median TimeDeltaPriming descending. Inserted as flat PNG (faster than editable DrawingML for large decks). Speaker notes record timepoint, plate, cell, and N cells per treatment.

**Excel outputs** (in `PeakTimePriming/`): per-cell data at M2 and M5 peak times; summary statistics (Cliff's Delta, Mann-Whitney U, BH FDR) at both peak times.

---

##### Step 18 — Tsunami plots

**Script:** `TsunamiPlot_Primary_V4.R`
**Batch folder:** `18-TsunamiPlot/`

Generates publication-quality tsunami heatmaps from the tumor-cell-filtered time-resolved data produced by Step 16. Each heatmap shows all cells from one treatment as a 2D raster: time on the x-axis, cells ranked by AUC (or loss time) on the y-axis, Norm_TMRE as fill colour. The ranking creates the characteristic "wave" pattern as MOMP propagates through the population.

**Input:** `OUTPUT_TimeResolved_Tumor_*` from Step 16 (pre-filtered to tumor cells; no additional EpCAM/PanCK filtering needed here).

**Optional config files (per experiment):**

- `TsunamiPlot_Config.csv`: controls which treatments are plotted, their display labels, and panel order. Without it, all treatments are plotted alphabetically. With it, the figure is publication-ready.
- `INPUT_TimeScaler.csv` (`MinBetweenFrames`, `TotalImagedFrames`, `FramesPerPeptide`): drives automatic computation of vertical guide lines marking peptide block boundaries. Without it, falls back to `LineInserts_Default`.

**Colour palettes:** ORIGINAL (red→violet, visually striking), VIRIDIS (colorblind-safe, recommended for final publication), INFERNO (high contrast), WHITEFIRE (intuitive heat-loss reading).

**Matched DMSO downsampling:** because DMSO wells contain more cells than treated wells, additional `_MATCHED` SVGs are produced with DMSO cell count capped to the largest non-DMSO treatment count in that peptide. Full-count DMSO SVGs are always produced as well.

**Outputs** (in `TsunamiPlots/<Peptide>/`):

- Individual SVGs per treatment per rank metric (AUC and optionally loss time)
- `_MATCHED` SVGs for DMSO treatments
- Combined stacked SVG of all treatments per peptide per rank metric
- `TSUNAMI_Data_<PlateID>_<CellID>_<Peptide>.xlsx`: one sheet per treatment × rank combination; rows = timepoints, columns = individual cells in rank order

**Figure dimensions:** 88 × 70 mm per panel (Science Advances single-column).

---

#### Key data structures

##### Per-cell identifiers

| Column | Meaning |
| --- | --- |
| `UniqWellPertObjID` | Unique cell identifier across all timepoints and all downstream steps; format: `<Well>_<Perturbation>_<ObjectNumber>` |
| `UniqCellPertID` | Alternative unique identifier |
| `CP_Object` | CellProfiler object number within a well |

##### Core measurements

| Column | Meaning |
| --- | --- |
| `TMREAUC` | Area under the Norm_TMRE curve (per-cell summary) |
| `Norm_TMRE` | TMRE normalized to t=0 value (0–1 scale) |
| `Norm_TMRE_AUC` | Equivalent to TMREAUC |
| `TMRELossTime` | Time at which TMRE falls below 50% of initial value |
| `DeltaPriming` | DMSO_Mean_TMREAUC − cell's TMREAUC |
| `TimeDeltaPriming` | Mean_Norm_TMRE_DMSO(t) − cell's Norm_TMRE(t) |
| `TimeDeltaPrimingPercent` | TimeDeltaPriming × 100 |

##### CyCIF columns (added in Steps 14–15)

| Column | Meaning |
| --- | --- |
| `CYCIF_X_Loc` / `CYCIF_Y_Loc` | Nuclear centroid in CyCIF coordinate system |
| `Nuc_Loss` | Nuclear integrity metric; threshold > 0.15 |
| `EpCam` / `PanCK` | Tumor epithelial marker intensities (clean names from Step 15) |
| `HoechstAvg` | Mean Hoechst intensity across all CyCIF cycles |

---

#### Software requirements

| Software | Version | Steps |
| --- | --- | --- |
| R | ≥ 4.x | 1, 2, 5, 7–10, 14–18 |
| Python | 3.x | 3 |
| ImageJ/Fiji | — | 4, 12 |
| CellProfiler | **4.1.3** | 6, 13 |

**Key R packages:** `tidyverse`, `vroom`, `doParallel`, `foreach`, `RANN`, `plotly`, `htmlwidgets`, `ggbeeswarm`, `openxlsx`, `officer`, `rvg`, `svglite`, `patchwork`

---

#### Running the pipeline

##### Full primary tumor run (Steps 1–18)

1. Acquire images; run Steps 1–3 to organize and rename files
2. Register images in ImageJ (Step 4)
3. Split files if needed (Step 5)
4. Run CellProfiler RUDBP pipeline interactively (Step 6)
5. Run object tracking and secondary/tertiary analysis (Steps 7–9)
6. Copy and rename CyCIF files (Step 11)
7. Register CyCIF images in ImageJ (Step 12)
8. Run CellProfiler CyCIF pipeline interactively (Step 13)
9. Run spatial cell matching (Step 14)
10. Run label assignment; inspect EpCAM/PanCK scatter plot; create `INPUT_EpCamPanCK_Cutoffs.csv` (Step 15)
11. Run primary tumor delta priming (Step 16)
12. Run peak-time analysis and PowerPoint generation (Step 17)
13. Run tsunami plots (Step 18)

##### Cell line run (Steps 1–10)

Steps 1–9 as above, then Step 10 in place of Steps 11–18.

##### Batch driver files

Each R script reads a small CSV from its `BatchAnalysis/` subfolder listing the experiments to process. The standard format is two columns: `PlateID` and `CellID`. Add rows to process additional experiments; the scripts loop over all rows.

---

#### Notes on pipeline design

**Gradual construction.** This pipeline was built incrementally as the measurement problem revealed its complexity. The resulting structure reflects genuine biological and technical requirements rather than over-engineering. Each step addresses a specific challenge: multi-peptide plate layouts, cell tracking across time, spatial registration across imaging modalities, molecular identity assignment, and peak-time selection for heterogeneous drug responses.

**QC architecture.** Multiple QC checkpoints are embedded throughout: nuclear loss filtering (Step 15), orphaned well removal (Step 11), spatial matching tolerance (Step 14), and the manual EpCAM/PanCK gate (Step 16). These are not arbitrary hurdles — each removes a specific class of measurement artifact.

**Human-in-the-loop interventions.** Two steps require manual user input that cannot be automated: the EpCAM/PanCK gate thresholds (Step 15→16) and, optionally, the per-experiment exclude patterns for peak-time selection (Step 17). Both are recorded in small CSV files in the experiment folder, making them reproducible and auditable.

**Peak-time selection rationale.** Five metrics for selecting the optimal single timepoint for delta priming comparisons are computed and saved (Step 17). Metric 5 — maximising the sum of |mean(TimeDeltaPriming)| across all non-DMSO treatments — is used in the paper because it captures diverging signals (one treatment priming, another de-priming) that a signed mean average can miss. The other metrics are retained for completeness and to allow independent verification of the timepoint choice.

**Parallelism.** Steps 7 and 14 use `doParallel`/`foreach %dopar%` with PSOCK workers for well-level parallelism. The number of workers (12) is set at the top of each script and should be adjusted to match the available logical processors on the machine.

**File naming conventions.** All output files include `PlateID` and `CellID` in the filename to avoid collisions when results from multiple experiments are collected in the same folder. Input files are named with the `INPUT_` prefix; output files with `OUTPUT_`; plots with `PLOT_`.
