## Supplementary material for "Ramp-up dynamic BH3 profiling expands rapid functional drug testing to solid tumor core biopsies": ZIP of RUDBP pipeline: RUDBP_YESShrinkRegister_V5.ijm

```
// ImageJ Script for merge CycIF imaging & measure single-cell data
// Jerry 2020/12/16
// for IXM imaging
// Cytosol/Ring measurement
// Patrick's CycIF exp


//-----Initialization-----

numdirectories = getNumber("Enter the number of folders to process", 1);

selmypath = newArray(" ", " ", " ", " ", " ", " ", " ", " ", " ", " ", " ", " ", " ", " ", " ", " ", " ", " ", " ", " ", " ", " ", " ", " ");

for (pathind = 1; pathind <=numdirectories; pathind++){
selmypath[pathind] = getDirectory("Select the image directory");
}

for (pathind = 1; pathind <=numdirectories; pathind++){
mypath = selmypath[pathind];
waitForUser("Pause",mypath);
}


waitForUser("Pause","Press Ok to start quantification");
start = getTime;

for (pathind = 1; pathind <=numdirectories; pathind++){
	mypath = selmypath[pathind];

row = newArray(" ","A","B","C","D","E","F","G","H", "I", "J", "K", "L", "M", "N", "O", "P");
col =newArray("00","01","02","03","04","05","06","07","08","09","10","11","12", "13", "14", "15", "16", "17", "18", "19", "20", "21", "22", "23", "24");
//chs = newArray("none","DAPI","FITC","Cy3","Cy5");
//chname = newArray("none","wv Blue - FITC","wv Green - dsRed","wv Red - Cy5","wv UV - DAPI"); 

//Cycles
//The initial cycle = 0 corresponds to the last image 
//intT = 1;
//maxT = 33;

intR = 1;
endR = 16;

intC = 1;
endC = 24;

//total wavelengths in these experiments are 4
totalw = 2;


//-------Main loop----------

for (r=intR;r<=endR;r++)		//row array
{
for (c=intC;c<=endC;c++)		//column array
{

// Close any open images
while (nImages>0) {
          selectImage(nImages);
          close();
}

// Close any open ROI managers
if (isOpen("ROI Manager")) {
      selectWindow("ROI Manager");
      run("Close");
}

print(mypath+row[r]+col[c] +"_w1_t01.tif");


if (File.exists(mypath+row[r]+col[c] +"_w1_t01.tif")){


print("---------------------------------------------");
print(mypath);
print("Procssing: Well="+row[r]+col[c]);

print("Openining: Well ",row[r],"-",col[c]," finished:",(getTime-start)/1000);

W1_Seq = "open="+mypath+row[r]+col[c] +"_w1_t01.tif file="+row[r]+col[c]+"_w1_t sort";
run("Image Sequence...", W1_Seq);
rename("w1");
//Don't shrink the image
run("Size...", "width=1080 height=1080 constrain average interpolation=Bilinear");
run("Subtract Background...", "rolling=75 stack");

W2_Seq = "open="+mypath+row[r]+col[c] +"_w2_t01.tif file="+row[r]+col[c]+"_w2_t sort";
run("Image Sequence...", W2_Seq);
rename("w2");
//Don't shrink the image
run("Size...", "width=1080 height=1080 constrain average interpolation=Bilinear");
run("Subtract Background...", "rolling=75 stack");


//-----MultiStackReg------

selectWindow("w1");

run("MultiStackReg", "stack_1=w1 action_1=Align file_1="+mypath+"reg1.txt stack_2=None action_2=Ignore file_2=[] transformation=[Rigid Body] save");

selectWindow("w2");
run("MultiStackReg", "stack_1=w2 action_1=[Load Transformation File] file_1="+mypath+"reg1.txt stack_2=None action_2=Ignore file_2=[] transformation=[Rigid Body]");

print("Registration: Well ",row[r],"-",col[c]," finished:",(getTime-start)/1000);


//------Save all files ------
selectWindow("w1");
run("Stack to Images");
selectWindow("w2");
run("Stack to Images");


while (nImages>0) {
          selectImage(nImages);
          imagename  = getTitle();
          saveAs("Tiff", mypath+"Reg_"+ imagename +".tif");
          close();
}


} //end if file exists

} //for c
} //for r

} //pathind

//setBatchMode(false);
```
