## Supplementary material for "Ramp-up dynamic BH3 profiling expands rapid functional drug testing to solid tumor core biopsies": ZIP of RUDBP pipeline: TimeResolved_DeltaPriming_PPTX_V10.R

```
## =============================================================================
## TimeResolved_DeltaPriming_PPTX_V8.R
##
## PURPOSE:
##   For each experiment (PlateID / CellID) listed in the batch Excel file,
##   open the time-resolved tumor delta-priming CSV produced by
##   PrimaryTumor_DeltaPriming_v8.R and build a PowerPoint deck per peptide.
##   Each slide in the deck shows a violin plot of TimeDeltaPriming for one
##   time point, with Uniq_Drug_Conc on the x-axis. All slides within a deck
##   share the same y-axis scale so time points are directly comparable.
##
## KEY INPUT FILES:
## ---------------------------------------------------------------------------
## 1) PPTX_Batch_Files.xlsx  (location: BatchFileDir, set below)
##    Two columns, one row per experiment:
##      - PlateID : plate number (e.g. 49607)
##      - CellID  : cell-line identifier (e.g. OV005)
##
## 2) OUTPUT_TimeResolved_Tumor_<PlateID>_<CellID>.csv
##    Written by PrimaryTumor_DeltaPriming_v8.R into FolderOfInt.
##    Key columns used here:
##      - Peptides          : BH3 peptide name (one deck per unique value)
##      - TimeMin           : imaging time point in minutes (one slide per value)
##      - Uniq_Drug_Conc    : drug + concentration label (x-axis of each plot)
##      - TimeDeltaPriming  : per-cell delta priming at this time point (y-axis)
##      - Drug              : used to pin DMSO as the first x-axis position
##
## KEY OUTPUT FILES (written into PeakTimePriming subfolder for each experiment):
## ---------------------------------------------------------------------------
##   All outputs land in:
##     MasterRootDir/<PlateID>/Analysis/<CellID>/PeakTimePriming/
##   The subfolder is created automatically if it does not already exist.
##
##   PLOT_TimeResolved_DeltaPriming_<Peptide>_<PlateID>_<CellID>.pptx
##     One deck per peptide; one slide per time point; shared y-axis across all
##     slides in the deck.
##
##   OUTPUT_PeakTimeLookup_<PlateID>_<CellID>.csv
##     One row per Peptide x Uniq_Drug_Conc. Four columns give the peak time
##     chosen by each selection method (PseudoF, EffectSize, NPositive,
##     Shared). Use this table to decide which time point to extract for a
##     single-timepoint metric per experiment.
##
##   OUTPUT_SummaryStats_<Peptide>_<PlateID>_<CellID>.xlsx
##     One file per peptide. One row per non-DMSO Uniq_Drug_Conc, computed at
##     the Metric 2 (EffectSize) peak time. Columns:
##       Uniq_Drug_Conc, PeakTimeMin, N_Treatment, N_DMSO,
##       Median_Treatment, Median_DMSO,
##       CliffsDelta, Magnitude,
##       MannWhitney_P, MannWhitney_P_BH (Benjamini-Hochberg FDR).
##     Rows ordered by median TimeDeltaPriming descending.
##
##   OUTPUT_PeakTimeEffectSize_<Peptide>_<PlateID>_<CellID>.xlsx
##     One file per peptide. A single sheet named "<Peptide>_<PeakTime>min"
##     contains per-cell TimeDeltaPriming values at the Metric 2 (mean
##     standardised effect size vs DMSO) peak time. Each column is one
##     Uniq_Drug_Conc; DMSO is first, remaining treatments are ranked by
##     their median TimeDeltaPriming (highest first).
##
##   OUTPUT_PeakTimeMetric5_<Peptide>_<PlateID>_<CellID>.xlsx
##     One file per peptide. A single sheet named "<Peptide>_M5_<PeakTime>min"
##     contains per-cell TimeDeltaPriming values at the Metric 5 peak time.
##     Metric 5 peak = timepoint maximising sum(|mean(TimeDeltaPriming)|)
##     across all non-DMSO Uniq_Drug_Conc. Captures diverging signals
##     (one treatment primed, another de-primed) that Metric 2's signed mean
##     can miss. Column order: DMSO first, then treatments ranked by median
##     TimeDeltaPriming (highest first).
##
##   OUTPUT_SummaryStats_Metric5_<Peptide>_<PlateID>_<CellID>.xlsx
##     Same structure as OUTPUT_SummaryStats but computed at the Metric 5
##     peak time instead of the Metric 2 peak time.
##
##   OUTPUT_TimeResolved_Tumor_<PlateID>_<CellID>.csv  (copy)
##     Copy of the input time-resolved CSV placed in the subfolder for
##     provenance -- so the PeakTimePriming folder is self-contained.
## =============================================================================

library(vroom);
library(tidyverse);
library(ggbeeswarm);
library(openxlsx);
library(officer);       # PowerPoint via officer
library(rvg);           # editable ggplot objects in pptx via dml()
library(svglite);       # SVG output for PlotOfDelta violin plots
library(patchwork);     # combine multiple ggplots into one panel (Combined SVG)


# =============================================================================
# PEAK-TIME SELECTION PARAMETERS
# =============================================================================
# Treatments whose Uniq_Drug_Conc contains any of these strings are excluded
# from the peak-time selection metrics (they are still plotted in the PPTX).
# Combo is excluded by default -- its outsized signal can pull the metric to
# an early time point before single-agent drugs have had time to act.
#
# Per-experiment override (optional):
#   Place a file named INPUT_ExcludePatterns.csv in
#   file.path(MasterRootDir, PlateID, "Analysis", CellID).
#   The file must have a single column called ExcludePatterns, one pattern
#   per row (e.g. "Combo", "BYL719"). When present it REPLACES the default
#   list below for that experiment. When absent the default is used.
PeakTime_ExcludePatterns_Default <- c("Combo");

# Hardcoded filename for the per-experiment exclude list.
ExcludePatternsFileName <- "INPUT_ExcludePatterns.csv";

# Time points where DMSO std < this threshold are excluded from all peak-time
# metrics. Very low DMSO std means the signal hasn't spread yet and tiny
# random fluctuations produce spuriously large standardised effect values.
PeakTime_DMSONoiseFloor  <- 0.05;


# =============================================================================
# PEAK-TIME SELECTION FUNCTION
# =============================================================================
# Returns a data frame with one row per Peptide x Uniq_Drug_Conc and five
# peak-time columns, one per selection method:
#   PeakTime_PseudoF      between/within variance ratio maximised
#   PeakTime_EffectSize   mean standardised effect size vs DMSO maximised
#   PeakTime_NPositive    count of perturbations > 0.05 above DMSO maximised
#   PeakTime_Shared       pooled median across all non-DMSO perturbations
#                         (no exclusions, no noise filter -- reference baseline)
#   PeakTime_Metric5      sum(|mean(TimeDeltaPriming)|) across all non-DMSO
#                         Uniq_Drug_Conc maximised; captures diverging signals
#                         that Metric 2's signed mean averages out
# Ties in any metric are broken by taking the earliest time point.
# =============================================================================
ComputePeakTimeLookup <- function(TimeResolvedDF,
                                  ExcludePatterns,
                                  DMSONoiseFloor) {

  AllPeptides <- unique(TimeResolvedDF$Peptides);
  LookupRows  <- list();

  for (ThisPeptide in AllPeptides) {

    PeptideDF <- TimeResolvedDF %>%
      filter(Peptides == ThisPeptide, !is.na(TimeDeltaPriming));

    # Flag any Uniq_Drug_Conc matching an exclusion pattern (case-insensitive).
    ExcludeFlag <- Reduce(`|`, lapply(ExcludePatterns, function(pat) {
      grepl(pat, PeptideDF$Uniq_Drug_Conc, ignore.case = TRUE);
    }));
    PeptideDF_Filtered <- PeptideDF %>% filter(!ExcludeFlag);

    # Per-timepoint DMSO std and median (noise floor filter reference).
    DMSO_StdByTime <- PeptideDF_Filtered %>%
      filter(Drug == "DMSO") %>%
      group_by(TimeMin) %>%
      summarise(DMSO_Std    = sd(TimeDeltaPriming,     na.rm = TRUE),
                DMSO_Median = median(TimeDeltaPriming, na.rm = TRUE),
                .groups = "drop");

    ValidTimes <- DMSO_StdByTime %>%
      filter(DMSO_Std >= DMSONoiseFloor) %>%
      pull(TimeMin);

    PeptideDF_Valid <- PeptideDF_Filtered %>% filter(TimeMin %in% ValidTimes);

    # --- Metric 1: Pseudo-F ---
    PseudoF_ByTime <- PeptideDF_Valid %>%
      group_by(TimeMin, Uniq_Drug_Conc) %>%
      summarise(GroupMedian = median(TimeDeltaPriming, na.rm = TRUE),
                GroupVar    = var(TimeDeltaPriming,    na.rm = TRUE),
                .groups = "drop") %>%
      group_by(TimeMin) %>%
      summarise(BetweenVar = var(GroupMedian, na.rm = TRUE),
                WithinVar  = mean(GroupVar,   na.rm = TRUE),
                PseudoF    = BetweenVar / (WithinVar + 1e-9),
                .groups = "drop") %>%
      arrange(TimeMin);  # ascending so ties go to earliest time

    PeakTime_PseudoF <- PseudoF_ByTime %>%
      slice_max(PseudoF, n = 1, with_ties = FALSE) %>%
      pull(TimeMin);

    # --- Metric 2: Mean standardised effect size vs DMSO ---
    ES_ByTime <- PeptideDF_Valid %>%
      filter(Drug != "DMSO") %>%
      group_by(TimeMin, Uniq_Drug_Conc) %>%
      summarise(PerturbMedian = median(TimeDeltaPriming, na.rm = TRUE),
                .groups = "drop") %>%
      left_join(DMSO_StdByTime %>% filter(TimeMin %in% ValidTimes),
                by = "TimeMin") %>%
      mutate(EffectSize = (PerturbMedian - DMSO_Median) / (DMSO_Std + 1e-9)) %>%
      group_by(TimeMin) %>%
      summarise(MeanEffectSize = mean(EffectSize, na.rm = TRUE),
                .groups = "drop") %>%
      arrange(TimeMin);

    PeakTime_EffectSize <- ES_ByTime %>%
      slice_max(MeanEffectSize, n = 1, with_ties = FALSE) %>%
      pull(TimeMin);

    # --- Metric 3: N perturbations positive ---
    NPos_ByTime <- PeptideDF_Valid %>%
      filter(Drug != "DMSO") %>%
      group_by(TimeMin, Uniq_Drug_Conc) %>%
      summarise(PerturbMedian = median(TimeDeltaPriming, na.rm = TRUE),
                .groups = "drop") %>%
      left_join(DMSO_StdByTime %>%
                  filter(TimeMin %in% ValidTimes) %>%
                  select(TimeMin, DMSO_Median),
                by = "TimeMin") %>%
      mutate(IsPositive = (PerturbMedian - DMSO_Median) > 0.05) %>%
      group_by(TimeMin) %>%
      summarise(NPositive = sum(IsPositive, na.rm = TRUE),
                .groups = "drop") %>%
      arrange(TimeMin);

    PeakTime_NPositive <- NPos_ByTime %>%
      slice_max(NPositive, n = 1, with_ties = FALSE) %>%
      pull(TimeMin);

    # --- Metric 4: Shared peak (reference baseline, no exclusions/filter) ---
    Shared_ByTime <- PeptideDF %>%
      filter(Drug != "DMSO") %>%
      group_by(TimeMin) %>%
      summarise(PooledMedian = median(TimeDeltaPriming, na.rm = TRUE),
                .groups = "drop") %>%
      arrange(TimeMin);

    PeakTime_Shared <- Shared_ByTime %>%
      slice_max(PooledMedian, n = 1, with_ties = FALSE) %>%
      pull(TimeMin);

    # --- Metric 5: Sum of |mean(TimeDeltaPriming)| across non-DMSO treatments ---
    # For each non-DMSO Uniq_Drug_Conc x TimeMin, compute the mean TimeDeltaPriming,
    # take its absolute value, then sum across all treatments. The time point with
    # the maximum sum is the Metric 5 peak. This captures diverging signals (e.g. one
    # treatment positive, another negative) that Metric 2's signed average cancels out.
    # Uses PeptideDF (unfiltered by exclusion patterns) so all treatments contribute.
    # No DMSO noise-floor filter applied -- Metric 5 works in raw TimeDeltaPriming units.
    M5_ByTime <- PeptideDF %>%
      filter(Drug != "DMSO") %>%
      group_by(TimeMin, Uniq_Drug_Conc) %>%
      summarise(MeanDP = mean(TimeDeltaPriming, na.rm = TRUE),
                .groups = "drop") %>%
      mutate(AbsMeanDP = abs(MeanDP)) %>%
      group_by(TimeMin) %>%
      summarise(SumAbsMeanDP = sum(AbsMeanDP, na.rm = TRUE),
                .groups = "drop") %>%
      arrange(TimeMin);  # ascending so ties go to earliest time

    PeakTime_Metric5 <- M5_ByTime %>%
      slice_max(SumAbsMeanDP, n = 1, with_ties = FALSE) %>%
      pull(TimeMin);

    # Broadcast the five peak times to every perturbation in this peptide.
    UniquePerturbs <- unique(PeptideDF$Uniq_Drug_Conc);
    for (ThisPerturb in UniquePerturbs) {
      LookupRows[[length(LookupRows) + 1]] <- data.frame(
        Peptides            = ThisPeptide,
        Uniq_Drug_Conc      = ThisPerturb,
        PeakTime_PseudoF    = ifelse(length(PeakTime_PseudoF)    > 0, PeakTime_PseudoF,    NA_real_),
        PeakTime_EffectSize = ifelse(length(PeakTime_EffectSize)  > 0, PeakTime_EffectSize, NA_real_),
        PeakTime_NPositive  = ifelse(length(PeakTime_NPositive)   > 0, PeakTime_NPositive,  NA_real_),
        PeakTime_Shared     = ifelse(length(PeakTime_Shared)      > 0, PeakTime_Shared,     NA_real_),
        PeakTime_Metric5    = ifelse(length(PeakTime_Metric5)     > 0, PeakTime_Metric5,    NA_real_),
        stringsAsFactors    = FALSE
      );
    }

    print(paste("  PeakTimeLookup -- Peptide:", ThisPeptide,
                "| PseudoF:",    ifelse(length(PeakTime_PseudoF)    > 0, PeakTime_PseudoF,    NA),
                "| EffectSize:", ifelse(length(PeakTime_EffectSize)  > 0, PeakTime_EffectSize, NA),
                "| NPositive:",  ifelse(length(PeakTime_NPositive)   > 0, PeakTime_NPositive,  NA),
                "| Shared:",     ifelse(length(PeakTime_Shared)      > 0, PeakTime_Shared,     NA),
                "| Metric5:",    ifelse(length(PeakTime_Metric5)     > 0, PeakTime_Metric5,    NA)));
  }

  return(bind_rows(LookupRows));
}


# =============================================================================
# CONFIGURATION
# =============================================================================

# Top-level folder where PPTX_Batch_Files.xlsx lives.
BatchFileDir <- "C:/RTDBP/RUDBP_Primary/BatchAnalysis/17-TimeResolvedPPTX";
setwd(BatchFileDir);

# Batch file: two columns (PlateID, CellID), one row per experiment.
BatchFileName <- "PPTX_Batch_Files.csv";
BatchFiles    <- vroom(BatchFileName);

# Root directory under which each experiment's FolderOfInt is constructed.
# FolderOfInt = MasterRootDir/<PlateID>/Analysis/<CellID>/DeltaPriming
MasterRootDir <- "C:/RTDBP/RUDBP_Primary";


# =============================================================================
# PLOT-OF-DELTA SVG CONFIGURATION
# =============================================================================
# Figure dimensions for the Metric 5 peak-time distribution SVGs written to
# PlotOfDelta/.  Adjust to suit your publication or presentation requirements.

# Single-column width for Science Advances: ~88 mm; double-column: ~180 mm.
DeltaSVG_Width_mm  <- 180;

# Panel height (mm).
DeltaSVG_Height_mm <- 120;

# Base font size (pt).  Science Advances minimum is 5 pt; 7-8 pt recommended.
DeltaSVG_FontSize_pt <- 8;

# Dimensions for the combined 2x2 panel SVG (all four styles in one figure).
DeltaSVG_Combined_Width_mm  <- 360;
DeltaSVG_Combined_Height_mm <- 240;

# Maximum points per group for beeswarm and raincloud (keeps SVG file size
# manageable for large tumour datasets).
BeeswarmMaxN_Delta <- 200L;

# KDE bandwidth for geom_violin() -- 0.04 matches the HTML reference plot.
DeltaViolinBW <- 0.04;

# Categorical colour palette (8 slots; wraps if more groups).
DeltaPaletteSlots <- c("#2a78d6", "#eb6834", "#1baf7a", "#eda100",
                       "#e87ba4", "#008300", "#4a3aa7", "#e34948");


# =============================================================================
# HELPER: build the folder path for a given PlateID / CellID
# =============================================================================
GetFolderOfInt <- function(PlateID, CellID) {
  file.path(MasterRootDir, PlateID, "Analysis", CellID);
}


# =============================================================================
# MAIN LOOP -- one iteration per experiment row in the batch file
# =============================================================================
NumBatch <- nrow(BatchFiles);

BatchInd <- 1;

for (BatchInd in 1:NumBatch) {
  
  PlateOfInt <- as.character(BatchFiles[BatchInd, "PlateID"]);
  CellOfInt  <- as.character(BatchFiles[BatchInd, "CellID"]);
  
  print(paste("---- Processing:", PlateOfInt, "/", CellOfInt, "----"));
  
  FolderOfInt <- GetFolderOfInt(PlateOfInt, CellOfInt);

  if (!dir.exists(FolderOfInt)) {
    print(paste("SKIP -- folder not found:", FolderOfInt));
    next;
  }

  # ---------------------------------------------------------------------------
  # Per-experiment exclude-pattern list
  # If INPUT_ExcludePatterns.csv exists in FolderOfInt, load it and use its
  # ExcludePatterns column in place of PeakTime_ExcludePatterns_Default.
  # If the file is absent, fall back to the default defined at the top.
  # ---------------------------------------------------------------------------
  ExcludePatternsPath <- file.path(FolderOfInt, ExcludePatternsFileName);
  if (file.exists(ExcludePatternsPath)) {
    ExcludeDF <- as.data.frame(vroom(ExcludePatternsPath,
                                     show_col_types = FALSE, delim = ","));
    PeakTime_ExcludePatterns <- ExcludeDF$ExcludePatterns;
    # Drop any blank rows that crept in (e.g. trailing newline in CSV).
    PeakTime_ExcludePatterns <- PeakTime_ExcludePatterns[
      !is.na(PeakTime_ExcludePatterns) & nchar(trimws(PeakTime_ExcludePatterns)) > 0
    ];
    print(paste("Loaded custom exclude patterns from", ExcludePatternsFileName,
                ":", paste(PeakTime_ExcludePatterns, collapse = ", ")));
  } else {
    PeakTime_ExcludePatterns <- PeakTime_ExcludePatterns_Default;
    print(paste("No", ExcludePatternsFileName, "found -- using default exclude patterns:",
                paste(PeakTime_ExcludePatterns, collapse = ", ")));
  }

  # ---------------------------------------------------------------------------
  # PeakTimePriming output subfolder
  # All outputs (peak-time lookup CSV, PPTX decks) are written here, and a
  # copy of the input time-resolved CSV is placed here for reference.
  # ---------------------------------------------------------------------------
  PeakTimePrimingDir <- file.path(MasterRootDir, PlateOfInt,
                                  "Analysis", CellOfInt, "PeakTimePriming");
  if (!dir.exists(PeakTimePrimingDir)) {
    dir.create(PeakTimePrimingDir, recursive = TRUE);
    print(paste("Created output subfolder:", PeakTimePrimingDir));
  } else {
    print(paste("Output subfolder exists:", PeakTimePrimingDir));
  }
  
  # ---------------------------------------------------------------------------
  # Open the time-resolved tumor CSV for this experiment
  # ---------------------------------------------------------------------------
  TimeResolvedTumorCSVName <- paste("OUTPUT_TimeResolved_Tumor_",
                                    PlateOfInt, "_", CellOfInt, ".csv",
                                    sep = "");
  TimeResolvedTumorPath <- file.path(FolderOfInt, TimeResolvedTumorCSVName);
  
  if (!file.exists(TimeResolvedTumorPath)) {
    print(paste("SKIP -- time-resolved tumor file not found:",
                TimeResolvedTumorPath));
    next;
  }
  
  TimeResolvedDF <- as.data.frame(vroom(TimeResolvedTumorPath));
  print(paste("Loaded:", TimeResolvedTumorCSVName,
              "(", nrow(TimeResolvedDF), "rows )"));

  # Copy the input CSV into the PeakTimePriming subfolder for provenance.
  InputCopyPath <- file.path(PeakTimePrimingDir, TimeResolvedTumorCSVName);
  if (!file.exists(InputCopyPath)) {
    file.copy(TimeResolvedTumorPath, InputCopyPath);
    print(paste("Copied input CSV to:", InputCopyPath));
  } else {
    print(paste("Input CSV copy already exists:", InputCopyPath));
  }
  
  # Drop rows with no TimeDeltaPriming (shouldn't be many, but defensive).
  TimeResolvedDF <- TimeResolvedDF %>% filter(!is.na(TimeDeltaPriming));
  
  # Ensure Uniq_Drug_Conc exists (v8 builds it on the fly; it's in the saved
  # CSV, but rebuild here in case an older CSV pre-dates that column).
  if (!"Uniq_Drug_Conc" %in% names(TimeResolvedDF)) {
    TimeResolvedDF$Uniq_Drug_Conc <- paste(TimeResolvedDF$Drug,
                                           TimeResolvedDF$Drug_Conc_nM);
  }
  
  
  # ---------------------------------------------------------------------------
  # PEAK-TIME LOOKUP TABLE
  # ---------------------------------------------------------------------------
  # Compute all four peak-time selection methods for this experiment and write
  # them to a CSV. One row per Peptide x Uniq_Drug_Conc; four peak-time
  # columns. Inspect this table to decide which method's time point to use
  # when extracting a single-timepoint metric per experiment.
  PeakTimeLookup <- ComputePeakTimeLookup(
    TimeResolvedDF  = TimeResolvedDF,
    ExcludePatterns = PeakTime_ExcludePatterns,
    DMSONoiseFloor  = PeakTime_DMSONoiseFloor
  );
  
  PeakTimeLookupName <- file.path(PeakTimePrimingDir,
                                  paste0("OUTPUT_PeakTimeLookup_",
                                         PlateOfInt, "_", CellOfInt, ".csv"));
  write.csv(PeakTimeLookup, file = PeakTimeLookupName, row.names = FALSE);
  print(paste("Saved peak-time lookup:", PeakTimeLookupName));


  # ---------------------------------------------------------------------------
  # METRIC 2 PEAK-TIME EXCEL EXTRACTION
  # ---------------------------------------------------------------------------
  # For each peptide, identify the Metric 2 (EffectSize) peak time from the
  # lookup table and extract all cells at that single time point.  The result
  # is written as an Excel file with one column per Uniq_Drug_Conc, each
  # column containing the per-cell TimeDeltaPriming values at that time point.
  # DMSO is always the first column; remaining treatments are ordered by their
  # median TimeDeltaPriming (highest first), matching the PPTX plot order.
  # One .xlsx file per peptide, written into PeakTimePrimingDir.
  # ---------------------------------------------------------------------------
  for (ThisPeptide_ES in sort(unique(TimeResolvedDF$Peptides))) {

    # Pull the Metric 2 peak time for this peptide (all rows have the same
    # value per peptide, so just take the first non-NA).
    PeakTime_ES <- PeakTimeLookup %>%
      filter(Peptides == ThisPeptide_ES) %>%
      pull(PeakTime_EffectSize) %>%
      na.omit() %>%
      .[1];

    if (length(PeakTime_ES) == 0 || is.na(PeakTime_ES)) {
      print(paste("  EffectSize peak time -- no valid time found for peptide:",
                  ThisPeptide_ES, "-- skipping Excel export"));
      next;
    }

    print(paste("  EffectSize peak time for", ThisPeptide_ES, ":",
                PeakTime_ES, "min"));

    # Subset to this peptide and this single time point.
    PeakSlice <- TimeResolvedDF %>%
      filter(Peptides == ThisPeptide_ES, TimeMin == PeakTime_ES);

    if (nrow(PeakSlice) == 0) {
      print(paste("  No data at peak time", PeakTime_ES, "for peptide:",
                  ThisPeptide_ES, "-- skipping Excel export"));
      next;
    }

    # Determine column order: DMSO Uniq_Drug_Conc first, then non-DMSO
    # treatments ranked by median TimeDeltaPriming (descending).
    # DMSO is identified by the Drug column, not by a hardcoded "DMSO" string,
    # because Uniq_Drug_Conc for DMSO includes a concentration suffix
    # (e.g. "DMSO 0") and would otherwise be silently dropped.
    DMSOCols_ES <- PeakSlice %>%
      filter(Drug == "DMSO") %>%
      pull(Uniq_Drug_Conc) %>%
      unique();

    MedianOrder_ES <- PeakSlice %>%
      filter(Drug != "DMSO") %>%
      group_by(Uniq_Drug_Conc) %>%
      summarise(MedianDP = median(TimeDeltaPriming, na.rm = TRUE),
                .groups = "drop") %>%
      arrange(desc(MedianDP));

    ColOrder_ES <- c(DMSOCols_ES, MedianOrder_ES$Uniq_Drug_Conc);

    # Pivot wide: one column per Uniq_Drug_Conc, rows = individual cell values.
    # Cells within each group are numbered so pivot_wider has a unique row key.
    PeakWide <- PeakSlice %>%
      select(Uniq_Drug_Conc, TimeDeltaPriming) %>%
      group_by(Uniq_Drug_Conc) %>%
      mutate(CellIndex = row_number()) %>%
      ungroup() %>%
      pivot_wider(names_from  = Uniq_Drug_Conc,
                  values_from = TimeDeltaPriming) %>%
      select(-CellIndex) %>%           # drop the index helper column
      select(any_of(ColOrder_ES));     # reorder columns: DMSO first

    # Write to Excel.
    SafePeptide_ES <- gsub("[^A-Za-z0-9._-]", "_", ThisPeptide_ES);
    ExcelName_ES   <- file.path(PeakTimePrimingDir,
                                paste0("OUTPUT_PeakTimeEffectSize_",
                                       SafePeptide_ES, "_",
                                       PlateOfInt, "_", CellOfInt, ".xlsx"));

    WB <- createWorkbook();
    SheetName_ES <- paste0(ThisPeptide_ES, "_", PeakTime_ES, "min");
    # Sheet names are limited to 31 characters in Excel.
    SheetName_ES <- substr(SheetName_ES, 1, 31);
    addWorksheet(WB, SheetName_ES);
    writeData(WB, SheetName_ES, PeakWide);
    saveWorkbook(WB, ExcelName_ES, overwrite = TRUE);
    print(paste("  Saved EffectSize peak Excel:", ExcelName_ES));

  }  # end Metric 2 Excel loop


  # ---------------------------------------------------------------------------
  # METRIC 5 PEAK-TIME EXCEL EXTRACTION
  # ---------------------------------------------------------------------------
  # For each peptide, identify the Metric 5 peak time from the lookup table and
  # extract all cells at that single time point.  Metric 5 = timepoint where
  # sum(|mean(TimeDeltaPriming)|) across all non-DMSO Uniq_Drug_Conc is maximum.
  # It captures diverging signals that Metric 2's signed average can miss.
  # Column layout matches the Metric 2 Excel: DMSO first, non-DMSO treatments
  # ranked by median TimeDeltaPriming (highest first).
  # One .xlsx per peptide, written into PeakTimePrimingDir.
  # ---------------------------------------------------------------------------
  for (ThisPeptide_M5 in sort(unique(TimeResolvedDF$Peptides))) {

    PeakTime_M5 <- PeakTimeLookup %>%
      filter(Peptides == ThisPeptide_M5) %>%
      pull(PeakTime_Metric5) %>%
      na.omit() %>%
      .[1];

    if (length(PeakTime_M5) == 0 || is.na(PeakTime_M5)) {
      print(paste("  Metric5 peak time -- no valid time found for peptide:",
                  ThisPeptide_M5, "-- skipping Excel export"));
      next;
    }

    print(paste("  Metric5 peak time for", ThisPeptide_M5, ":", PeakTime_M5, "min"));

    PeakSlice_M5 <- TimeResolvedDF %>%
      filter(Peptides == ThisPeptide_M5, TimeMin == PeakTime_M5);

    if (nrow(PeakSlice_M5) == 0) {
      print(paste("  No data at Metric5 peak time", PeakTime_M5, "for peptide:",
                  ThisPeptide_M5, "-- skipping Excel export"));
      next;
    }

    DMSOCols_M5 <- PeakSlice_M5 %>%
      filter(Drug == "DMSO") %>%
      pull(Uniq_Drug_Conc) %>%
      unique();

    MedianOrder_M5 <- PeakSlice_M5 %>%
      filter(Drug != "DMSO") %>%
      group_by(Uniq_Drug_Conc) %>%
      summarise(MedianDP = median(TimeDeltaPriming, na.rm = TRUE),
                .groups = "drop") %>%
      arrange(desc(MedianDP));

    ColOrder_M5 <- c(DMSOCols_M5, MedianOrder_M5$Uniq_Drug_Conc);

    PeakWide_M5 <- PeakSlice_M5 %>%
      select(Uniq_Drug_Conc, TimeDeltaPriming) %>%
      group_by(Uniq_Drug_Conc) %>%
      mutate(CellIndex = row_number()) %>%
      ungroup() %>%
      pivot_wider(names_from  = Uniq_Drug_Conc,
                  values_from = TimeDeltaPriming) %>%
      select(-CellIndex) %>%
      select(any_of(ColOrder_M5));

    SafePeptide_M5 <- gsub("[^A-Za-z0-9._-]", "_", ThisPeptide_M5);
    ExcelName_M5   <- file.path(PeakTimePrimingDir,
                                paste0("OUTPUT_PeakTimeMetric5_",
                                       SafePeptide_M5, "_",
                                       PlateOfInt, "_", CellOfInt, ".xlsx"));

    WB_M5 <- createWorkbook();
    SheetName_M5 <- paste0(ThisPeptide_M5, "_M5_", PeakTime_M5, "min");
    SheetName_M5 <- substr(SheetName_M5, 1, 31);
    addWorksheet(WB_M5, SheetName_M5);
    writeData(WB_M5, SheetName_M5, PeakWide_M5);
    saveWorkbook(WB_M5, ExcelName_M5, overwrite = TRUE);
    print(paste("  Saved Metric5 peak Excel:", ExcelName_M5));

  }  # end Metric 5 Excel loop


  # ---------------------------------------------------------------------------
  # SUMMARY STATISTICS TABLE AT METRIC 2 PEAK TIME
  # ---------------------------------------------------------------------------
  # For each peptide, at the Metric 2 (EffectSize) peak time, produce one row
  # per non-DMSO Uniq_Drug_Conc containing:
  #   Uniq_Drug_Conc   : treatment label
  #   PeakTimeMin      : the Metric 2 peak time used
  #   N_Treatment      : non-NA cell count for this treatment
  #   N_DMSO           : non-NA DMSO cell count
  #   Median_Treatment : median TimeDeltaPriming for this treatment
  #   Median_DMSO      : median TimeDeltaPriming for DMSO
  #   CliffsDelta      : Cliff's delta vs DMSO (-1 to +1)
  #   Magnitude        : negligible / small / medium / large (Romano et al.)
  #   MannWhitney_P    : two-sided Mann-Whitney U p-value vs DMSO
  #   MannWhitney_P_BH : Benjamini-Hochberg FDR-adjusted p across all
  #                      treatments in this peptide
  #
  # Cliff's delta range -1 to +1; thresholds: |d|<0.147 negligible,
  # <0.330 small, <0.474 medium, >=0.474 large.
  # One .xlsx per peptide, written to PeakTimePrimingDir.
  # ---------------------------------------------------------------------------

  # Helper: Cliff's delta (no external package required).
  CliffsDelta <- function(TreatVec, DMSOVec) {
    TreatVec <- TreatVec[!is.na(TreatVec)];
    DMSOVec  <- DMSOVec[!is.na(DMSOVec)];
    if (length(TreatVec) == 0 || length(DMSOVec) == 0) return(NA_real_);
    Diffs <- outer(TreatVec, DMSOVec, "-");
    (sum(Diffs > 0) - sum(Diffs < 0)) / (length(TreatVec) * length(DMSOVec));
  }

  CliffsMagnitude <- function(d) {
    ad <- abs(d);
    if (is.na(ad))   return(NA_character_);
    if (ad >= 0.474) return("large");
    if (ad >= 0.330) return("medium");
    if (ad >= 0.147) return("small");
    return("negligible");
  }

  for (ThisPeptide_ST in sort(unique(TimeResolvedDF$Peptides))) {

    # Reuse the Metric 2 peak time.
    PeakTime_ST <- PeakTimeLookup %>%
      filter(Peptides == ThisPeptide_ST) %>%
      pull(PeakTime_EffectSize) %>%
      na.omit() %>%
      .[1];

    if (length(PeakTime_ST) == 0 || is.na(PeakTime_ST)) {
      print(paste("  Summary stats -- no Metric 2 peak time for peptide:",
                  ThisPeptide_ST, "-- skipping"));
      next;
    }

    PeakSlice_ST <- TimeResolvedDF %>%
      filter(Peptides == ThisPeptide_ST, TimeMin == PeakTime_ST);

    if (nrow(PeakSlice_ST) == 0) {
      print(paste("  Summary stats -- no data at peak time", PeakTime_ST,
                  "for peptide:", ThisPeptide_ST, "-- skipping"));
      next;
    }

    # DMSO values (comparator for all treatments).
    DMSOVals_ST <- PeakSlice_ST %>%
      filter(Drug == "DMSO") %>%
      pull(TimeDeltaPriming);

    if (length(DMSOVals_ST) == 0) {
      print(paste("  Summary stats -- no DMSO data for peptide:",
                  ThisPeptide_ST, "-- skipping"));
      next;
    }

    DMSO_Median_ST <- median(DMSOVals_ST, na.rm = TRUE);
    N_DMSO_ST      <- sum(!is.na(DMSOVals_ST));

    # Non-DMSO treatments ordered by median TimeDeltaPriming (descending).
    TreatOrder_ST <- PeakSlice_ST %>%
      filter(Drug != "DMSO") %>%
      group_by(Uniq_Drug_Conc) %>%
      summarise(MedianDP = median(TimeDeltaPriming, na.rm = TRUE),
                .groups = "drop") %>%
      arrange(desc(MedianDP));

    # Compute per-treatment statistics (one row each).
    STRows <- lapply(TreatOrder_ST$Uniq_Drug_Conc, function(UDC) {
      TreatVals <- PeakSlice_ST %>%
        filter(Uniq_Drug_Conc == UDC) %>%
        pull(TimeDeltaPriming);
      TreatVals <- TreatVals[!is.na(TreatVals)];

      cd <- CliffsDelta(TreatVals, DMSOVals_ST);

      # Mann-Whitney U test (two-sided). Suppress warnings for ties
      # (common with many zero values) -- the p-value is still valid.
      mw_p <- tryCatch(
        suppressWarnings(
          wilcox.test(TreatVals, DMSOVals_ST,
                      alternative = "two.sided",
                      exact = FALSE)$p.value
        ),
        error = function(e) NA_real_
      );

      data.frame(
        Uniq_Drug_Conc   = UDC,
        PeakTimeMin      = PeakTime_ST,
        N_Treatment      = length(TreatVals),
        N_DMSO           = N_DMSO_ST,
        Median_Treatment = round(median(TreatVals), 4),
        Median_DMSO      = round(DMSO_Median_ST, 4),
        CliffsDelta      = round(cd, 4),
        Magnitude        = CliffsMagnitude(cd),
        MannWhitney_P    = signif(mw_p, 4),
        MannWhitney_P_BH = NA_real_,   # filled in below after p-value vector known
        stringsAsFactors = FALSE
      );
    });

    STTable <- bind_rows(STRows);

    # BH correction across all treatments in this peptide.
    STTable$MannWhitney_P_BH <- signif(
      p.adjust(STTable$MannWhitney_P, method = "BH"), 4
    );

    # Write to Excel.
    SafePeptide_ST <- gsub("[^A-Za-z0-9._-]", "_", ThisPeptide_ST);
    STExcelName    <- file.path(PeakTimePrimingDir,
                                paste0("OUTPUT_SummaryStats_",
                                       SafePeptide_ST, "_",
                                       PlateOfInt, "_", CellOfInt, ".xlsx"));

    WB_ST <- createWorkbook();
    SheetName_ST <- paste0(ThisPeptide_ST, "_", PeakTime_ST, "min");
    SheetName_ST <- substr(SheetName_ST, 1, 31);
    addWorksheet(WB_ST, SheetName_ST);
    writeData(WB_ST, SheetName_ST, STTable);
    saveWorkbook(WB_ST, STExcelName, overwrite = TRUE);
    print(paste("  Saved summary stats Excel:", STExcelName));

  }  # end summary stats loop (Metric 2)


  # ---------------------------------------------------------------------------
  # SUMMARY STATISTICS TABLE AT METRIC 5 PEAK TIME
  # ---------------------------------------------------------------------------
  # Same structure as the Metric 2 summary stats block above, but computed at
  # the Metric 5 peak time (timepoint maximising sum(|mean(TimeDeltaPriming)|)
  # across all non-DMSO treatments). Captures cases where treatments diverge
  # in direction -- e.g. one treatment primed, another de-primed -- which
  # Metric 2's signed mean can miss.
  #
  # Columns:
  #   Uniq_Drug_Conc, PeakTimeMin, N_Treatment, N_DMSO,
  #   Median_Treatment, Median_DMSO,
  #   CliffsDelta, Magnitude,
  #   MannWhitney_P, MannWhitney_P_BH
  # Rows ordered by median TimeDeltaPriming descending.
  # One .xlsx per peptide, written to PeakTimePrimingDir.
  # ---------------------------------------------------------------------------

  for (ThisPeptide_M5S in sort(unique(TimeResolvedDF$Peptides))) {

    PeakTime_M5S <- PeakTimeLookup %>%
      filter(Peptides == ThisPeptide_M5S) %>%
      pull(PeakTime_Metric5) %>%
      na.omit() %>%
      .[1];

    if (length(PeakTime_M5S) == 0 || is.na(PeakTime_M5S)) {
      print(paste("  Summary stats (Metric5) -- no peak time for peptide:",
                  ThisPeptide_M5S, "-- skipping"));
      next;
    }

    PeakSlice_M5S <- TimeResolvedDF %>%
      filter(Peptides == ThisPeptide_M5S, TimeMin == PeakTime_M5S);

    if (nrow(PeakSlice_M5S) == 0) {
      print(paste("  Summary stats (Metric5) -- no data at peak time", PeakTime_M5S,
                  "for peptide:", ThisPeptide_M5S, "-- skipping"));
      next;
    }

    DMSOVals_M5S <- PeakSlice_M5S %>%
      filter(Drug == "DMSO") %>%
      pull(TimeDeltaPriming);

    if (length(DMSOVals_M5S) == 0) {
      print(paste("  Summary stats (Metric5) -- no DMSO data for peptide:",
                  ThisPeptide_M5S, "-- skipping"));
      next;
    }

    DMSO_Median_M5S <- median(DMSOVals_M5S, na.rm = TRUE);
    N_DMSO_M5S      <- sum(!is.na(DMSOVals_M5S));

    TreatOrder_M5S <- PeakSlice_M5S %>%
      filter(Drug != "DMSO") %>%
      group_by(Uniq_Drug_Conc) %>%
      summarise(MedianDP = median(TimeDeltaPriming, na.rm = TRUE),
                .groups = "drop") %>%
      arrange(desc(MedianDP));

    STRows_M5S <- lapply(TreatOrder_M5S$Uniq_Drug_Conc, function(UDC) {
      TreatVals <- PeakSlice_M5S %>%
        filter(Uniq_Drug_Conc == UDC) %>%
        pull(TimeDeltaPriming);
      TreatVals <- TreatVals[!is.na(TreatVals)];

      cd <- CliffsDelta(TreatVals, DMSOVals_M5S);

      mw_p <- tryCatch(
        suppressWarnings(
          wilcox.test(TreatVals, DMSOVals_M5S,
                      alternative = "two.sided",
                      exact = FALSE)$p.value
        ),
        error = function(e) NA_real_
      );

      data.frame(
        Uniq_Drug_Conc   = UDC,
        PeakTimeMin      = PeakTime_M5S,
        N_Treatment      = length(TreatVals),
        N_DMSO           = N_DMSO_M5S,
        Median_Treatment = round(median(TreatVals), 4),
        Median_DMSO      = round(DMSO_Median_M5S, 4),
        CliffsDelta      = round(cd, 4),
        Magnitude        = CliffsMagnitude(cd),
        MannWhitney_P    = signif(mw_p, 4),
        MannWhitney_P_BH = NA_real_,
        stringsAsFactors = FALSE
      );
    });

    STTable_M5S <- bind_rows(STRows_M5S);

    STTable_M5S$MannWhitney_P_BH <- signif(
      p.adjust(STTable_M5S$MannWhitney_P, method = "BH"), 4
    );

    SafePeptide_M5S <- gsub("[^A-Za-z0-9._-]", "_", ThisPeptide_M5S);
    STExcelName_M5S <- file.path(PeakTimePrimingDir,
                                 paste0("OUTPUT_SummaryStats_Metric5_",
                                        SafePeptide_M5S, "_",
                                        PlateOfInt, "_", CellOfInt, ".xlsx"));

    WB_M5S <- createWorkbook();
    SheetName_M5S <- paste0(ThisPeptide_M5S, "_M5_", PeakTime_M5S, "min");
    SheetName_M5S <- substr(SheetName_M5S, 1, 31);
    addWorksheet(WB_M5S, SheetName_M5S);
    writeData(WB_M5S, SheetName_M5S, STTable_M5S);
    saveWorkbook(WB_M5S, STExcelName_M5S, overwrite = TRUE);
    print(paste("  Saved summary stats (Metric5) Excel:", STExcelName_M5S));

  }  # end summary stats loop (Metric 5)


  # ---------------------------------------------------------------------------
  # PLOT-OF-DELTA: distribution SVGs + raw-delta Excel at the Metric 5 peak time
  # ---------------------------------------------------------------------------
  # For each peptide, extract data at the Metric 5 peak time and save five SVGs
  # (violin, boxplot, beeswarm, raincloud, combined 2x2 panel) plus a wide-format
  # Excel of single-cell TimeDeltaPriming values into the PlotOfDelta folder.
  # Perturbation order: DMSO first, then non-DMSO treatments ranked by median
  # TimeDeltaPriming (highest first).  y-axis auto-scaled to data at peak time.
  # ---------------------------------------------------------------------------
  PlotOfDeltaDir <- file.path(MasterRootDir, PlateOfInt,
                              "Analysis", CellOfInt, "PlotOfDelta");
  if (!dir.exists(PlotOfDeltaDir)) {
    dir.create(PlotOfDeltaDir, recursive = TRUE);
    print(paste("Created PlotOfDelta folder:", PlotOfDeltaDir));
  } else {
    print(paste("PlotOfDelta folder exists:", PlotOfDeltaDir));
  }

  for (ThisPeptide_PD in sort(unique(TimeResolvedDF$Peptides))) {

    # Metric 5 peak time for this peptide.
    PeakTime_PD <- PeakTimeLookup %>%
      filter(Peptides == ThisPeptide_PD) %>%
      pull(PeakTime_Metric5) %>%
      na.omit() %>%
      .[1];

    if (length(PeakTime_PD) == 0 || is.na(PeakTime_PD)) {
      print(paste("  PlotOfDelta -- no Metric5 peak time for peptide:",
                  ThisPeptide_PD, "-- skipping SVGs"));
      next;
    }

    print(paste("  PlotOfDelta -- peptide:", ThisPeptide_PD,
                "| Metric5 peak time:", PeakTime_PD, "min"));

    # Subset: this peptide at Metric 5 peak time (all treatments retained;
    # exclusions are for peak-time selection only, not for visualisation).
    PD_Slice <- TimeResolvedDF %>%
      filter(Peptides == ThisPeptide_PD,
             TimeMin  == PeakTime_PD);

    if (nrow(PD_Slice) == 0) {
      print(paste("  PlotOfDelta -- no data at peak time", PeakTime_PD,
                  "for peptide:", ThisPeptide_PD, "-- skipping SVGs"));
      next;
    }

    # Perturbation order: DMSO first, then non-DMSO by median (highest first).
    DMSOCols_PD <- PD_Slice %>%
      filter(Drug == "DMSO") %>%
      pull(Uniq_Drug_Conc) %>%
      unique();

    MedianOrder_PD <- PD_Slice %>%
      filter(Drug != "DMSO") %>%
      group_by(Uniq_Drug_Conc) %>%
      summarise(MedianDP = median(TimeDeltaPriming, na.rm = TRUE),
                .groups = "drop") %>%
      arrange(desc(MedianDP));

    PerturbOrder_PD <- c(DMSOCols_PD, MedianOrder_PD$Uniq_Drug_Conc);

    PD_Slice$Uniq_Drug_Conc <- factor(PD_Slice$Uniq_Drug_Conc,
                                      levels = PerturbOrder_PD);

    # y-axis limits: 5% buffer around the observed range at this time point.
    YMin_PD_Raw <- min(PD_Slice$TimeDeltaPriming, na.rm = TRUE);
    YMax_PD_Raw <- max(PD_Slice$TimeDeltaPriming, na.rm = TRUE);
    YRange_PD   <- YMax_PD_Raw - YMin_PD_Raw;
    YBuf_PD     <- YRange_PD * 0.05;
    YMin_PD     <- YMin_PD_Raw - YBuf_PD;
    YMax_PD     <- YMax_PD_Raw + YBuf_PD;

    # Shared title and safe filename stem.
    SafePeptide_PD <- gsub("[^A-Za-z0-9._-]", "_", ThisPeptide_PD);
    PD_MainTitle   <- paste0(ThisPeptide_PD,
                             "  |  Metric 5 peak: ", PeakTime_PD, " min",
                             "  |  ", PlateOfInt, " - ", CellOfInt);

    # Colour palette: map DeltaPaletteSlots to factor levels in order.
    PD_GroupNames   <- levels(PD_Slice$Uniq_Drug_Conc);
    PD_Colours      <- setNames(
      DeltaPaletteSlots[(seq_along(PD_GroupNames) - 1) %% length(DeltaPaletteSlots) + 1],
      PD_GroupNames
    );
    PD_ScaleFill   <- scale_fill_manual(values = PD_Colours,   guide = "none");
    PD_ScaleColour <- scale_colour_manual(values = PD_Colours, guide = "none");

    # Shared themes.
    PD_Theme <- theme_bw(base_size = DeltaSVG_FontSize_pt,
                         base_family = "Arial") +
      theme(
        axis.text.x      = element_text(angle = 45, hjust = 1, vjust = 1),
        plot.title       = element_text(size = DeltaSVG_FontSize_pt + 1, face = "bold"),
        plot.subtitle    = element_text(size = DeltaSVG_FontSize_pt - 1, colour = "grey40"),
        panel.grid.minor = element_blank(),
        legend.position  = "none"
      );

    PD_ThemeRain <- theme_bw(base_size = DeltaSVG_FontSize_pt,
                             base_family = "Arial") +
      theme(
        axis.text.x      = element_text(angle = 0, hjust = 0.5),
        axis.text.y      = element_text(hjust = 1),
        plot.title       = element_text(size = DeltaSVG_FontSize_pt + 1, face = "bold"),
        plot.subtitle    = element_text(size = DeltaSVG_FontSize_pt - 1, colour = "grey40"),
        panel.grid.minor = element_blank(),
        legend.position  = "none"
      );

    # Helper: save one SVG into PlotOfDeltaDir with Arial font.
    SaveDeltaSVG <- function(Plot, TypeLabel) {
      SVGPath <- file.path(PlotOfDeltaDir,
                           paste0("PLOT_DeltaPriming_", TypeLabel, "_Metric5_",
                                  SafePeptide_PD, "_",
                                  PlateOfInt, "_", CellOfInt, ".svg"));
      ggsave(filename = SVGPath, plot = Plot,
             device = svglite::svglite,
             width  = DeltaSVG_Width_mm, height = DeltaSVG_Height_mm,
             units  = "mm",
             system_fonts = list(sans = "Arial"));
      print(paste("  Saved PlotOfDelta SVG:", SVGPath));
    };

    # ------------------------------------------------------------------
    # Plot 1 -- Violin + boxplot
    # ------------------------------------------------------------------
    PD_Plot_Violin <- ggplot(PD_Slice,
                             aes(x = Uniq_Drug_Conc, y = TimeDeltaPriming,
                                 fill = Uniq_Drug_Conc)) +
      geom_violin(scale = "width", trim = FALSE, alpha = 0.6, bw = DeltaViolinBW) +
      geom_boxplot(width = 0.1, outlier.size = 0.5, alpha = 0.8) +
      coord_cartesian(ylim = c(YMin_PD, YMax_PD)) +
      labs(title    = PD_MainTitle,
           subtitle = "Violin + boxplot",
           x = "Treatment", y = "Delta Priming") +
      PD_Theme +
      PD_ScaleFill +
      PD_ScaleColour;
    SaveDeltaSVG(PD_Plot_Violin, "Violin");

    # ------------------------------------------------------------------
    # Plot 2 -- Boxplot only
    # ------------------------------------------------------------------
    PD_Plot_Box <- ggplot(PD_Slice,
                          aes(x = Uniq_Drug_Conc, y = TimeDeltaPriming,
                              fill = Uniq_Drug_Conc)) +
      geom_boxplot(width = 0.5, outlier.size = 0.5, outlier.alpha = 0.4) +
      coord_cartesian(ylim = c(YMin_PD, YMax_PD)) +
      labs(title    = PD_MainTitle,
           subtitle = "Boxplot",
           x = "Treatment", y = "Delta Priming") +
      PD_Theme +
      PD_ScaleFill +
      PD_ScaleColour;
    SaveDeltaSVG(PD_Plot_Box, "Boxplot");

    # ------------------------------------------------------------------
    # Plot 3 -- Beeswarm (downsampled to BeeswarmMaxN_Delta pts / group)
    # Groups with < 2 points are dropped before passing to geom_beeswarm
    # because its bandwidth estimator requires at least 2 observations.
    # ------------------------------------------------------------------
    PD_Plot_Bee <- NULL;   # initialise; set below if sufficient data
    PD_Bee <- PD_Slice %>%
      group_by(Uniq_Drug_Conc) %>%
      filter(n() >= 2) %>%                          # guard: need >= 2 pts
      slice_sample(n = BeeswarmMaxN_Delta, replace = FALSE) %>%
      ungroup();

    if (nrow(PD_Bee) >= 2) {
      PD_Plot_Bee <- ggplot(PD_Bee,
                            aes(x = Uniq_Drug_Conc, y = TimeDeltaPriming,
                                colour = Uniq_Drug_Conc)) +
        geom_beeswarm(cex = 1.2, size = 0.6, alpha = 0.7,
                      method = "swarm", priority = "density") +
        coord_cartesian(ylim = c(YMin_PD, YMax_PD)) +
        labs(title    = PD_MainTitle,
             subtitle = paste0("Beeswarm (max ", BeeswarmMaxN_Delta, " pts / group; singleton groups omitted)"),
             x = "Treatment", y = "Delta Priming") +
        PD_Theme +
        PD_ScaleColour;
      SaveDeltaSVG(PD_Plot_Bee, "Beeswarm");
    } else {
      message("  Skipping Beeswarm SVG for ", ThisPeptide_PD,
              " — too few observations after singleton-group removal.");
    }

    # ------------------------------------------------------------------
    # Plot 4 -- Raincloud (horizontal layout via coord_flip)
    # Layers: jitter strip (below) | narrow boxplot (centre) | half-violin (above)
    # All layers use a fully numeric x-axis to avoid ggplot2 discrete/continuous
    # scale conflicts; group labels restored with scale_x_continuous.
    # Groups with < 2 points are dropped before passing to geom_violin,
    # which (like geom_beeswarm) requires at least 2 observations.
    # ------------------------------------------------------------------
    PD_Rain <- PD_Slice %>%
      group_by(Uniq_Drug_Conc) %>%
      filter(n() >= 2) %>%                          # guard: need >= 2 pts
      slice_sample(n = BeeswarmMaxN_Delta, replace = FALSE) %>%
      ungroup();

    # Re-factor so dropped singleton groups don't appear on axis
    PD_Rain$Uniq_Drug_Conc <- droplevels(PD_Rain$Uniq_Drug_Conc);

    set.seed(42);
    PD_Rain <- PD_Rain %>%
      mutate(
        GroupIdx = as.numeric(Uniq_Drug_Conc),
        StripX   = GroupIdx - 0.22 + runif(n(), -0.05, 0.05),
        BoxX     = GroupIdx,
        ViolinX  = GroupIdx + 0.22
      );

    RainBreaks <- seq_along(levels(PD_Rain$Uniq_Drug_Conc));
    RainLabels <- levels(PD_Rain$Uniq_Drug_Conc);

    if (nrow(PD_Rain) >= 2) {
      PD_Plot_Rain <- ggplot(PD_Rain,
                             aes(colour = Uniq_Drug_Conc, fill = Uniq_Drug_Conc)) +
        geom_point(aes(x = StripX, y = TimeDeltaPriming),
                   size = 0.5, alpha = 0.45) +
        geom_boxplot(aes(x = BoxX, y = TimeDeltaPriming, group = GroupIdx),
                     width = 0.1, outlier.shape = NA, alpha = 0.85,
                     colour = "black", fill = NA) +
        geom_violin(aes(x = ViolinX, y = TimeDeltaPriming, group = GroupIdx),
                    scale = "width", trim = FALSE, alpha = 0.55, width = 0.4,
                    bw = DeltaViolinBW) +
        scale_x_continuous(breaks = RainBreaks, labels = RainLabels) +
        coord_flip(ylim = c(YMin_PD, YMax_PD)) +
        labs(title    = PD_MainTitle,
             subtitle = paste0("Raincloud (max ", BeeswarmMaxN_Delta, " pts / group; singleton groups omitted)"),
             x = "Treatment", y = "Delta Priming") +
        PD_ThemeRain +
        PD_ScaleFill +
        PD_ScaleColour;
      SaveDeltaSVG(PD_Plot_Rain, "Raincloud");
    } else {
      PD_Plot_Rain <- NULL;
      message("  Skipping Raincloud SVG for ", ThisPeptide_PD,
              " — too few observations after singleton-group removal.");
    }

    # ------------------------------------------------------------------
    # Plot 5 -- Combined panel (patchwork)
    # Violin and Boxplot are always present.  Beeswarm and Raincloud are
    # NULL when a treatment had < 2 cells; in that case we assemble only
    # the two plots that are available, or fall back to a 1-column stack.
    # ------------------------------------------------------------------
    PD_Tag_Violin <- PD_Plot_Violin +
      labs(title = NULL, subtitle = "A  Violin + boxplot",
           x = NULL, y = "Delta Priming");
    PD_Tag_Box    <- PD_Plot_Box +
      labs(title = NULL, subtitle = "B  Boxplot",
           x = NULL, y = NULL);

    PD_PanelAnnot <- plot_annotation(
      title   = PD_MainTitle,
      caption = paste0("Metric 5 peak time: ", PeakTime_PD, " min"),
      theme   = theme(
        plot.title   = element_text(size = DeltaSVG_FontSize_pt + 1, face = "bold"),
        plot.caption = element_text(size = DeltaSVG_FontSize_pt - 1, colour = "grey40")
      )
    );

    if (!is.null(PD_Plot_Bee) && !is.null(PD_Plot_Rain)) {
      PD_Tag_Bee  <- PD_Plot_Bee +
        labs(title = NULL,
             subtitle = paste0("C  Beeswarm (max ", BeeswarmMaxN_Delta, " pts / group)"),
             x = "Treatment", y = "Delta Priming");
      PD_Tag_Rain <- PD_Plot_Rain +
        labs(title = NULL,
             subtitle = paste0("D  Raincloud (max ", BeeswarmMaxN_Delta, " pts / group)"),
             x = NULL, y = "Delta Priming");
      PD_Combined <- (PD_Tag_Violin | PD_Tag_Box) /
                     (PD_Tag_Bee   | PD_Tag_Rain) +
        PD_PanelAnnot;
    } else {
      # One or both singleton-sensitive plots are absent — stack what we have
      PD_AvailPanels <- list(PD_Tag_Violin, PD_Tag_Box);
      if (!is.null(PD_Plot_Bee)) {
        PD_AvailPanels[[length(PD_AvailPanels) + 1]] <- PD_Plot_Bee +
          labs(title = NULL,
               subtitle = paste0("C  Beeswarm (max ", BeeswarmMaxN_Delta, " pts / group)"),
               x = "Treatment", y = "Delta Priming");
      }
      if (!is.null(PD_Plot_Rain)) {
        PD_AvailPanels[[length(PD_AvailPanels) + 1]] <- PD_Plot_Rain +
          labs(title = NULL,
               subtitle = paste0("D  Raincloud (max ", BeeswarmMaxN_Delta, " pts / group)"),
               x = NULL, y = "Delta Priming");
      }
      PD_Combined <- wrap_plots(PD_AvailPanels, ncol = 2) + PD_PanelAnnot;
    }

    CombinedSVGPath <- file.path(PlotOfDeltaDir,
                                 paste0("PLOT_DeltaPriming_Combined_Metric5_",
                                        SafePeptide_PD, "_",
                                        PlateOfInt, "_", CellOfInt, ".svg"));
    ggsave(filename = CombinedSVGPath, plot = PD_Combined,
           device = svglite::svglite,
           width  = DeltaSVG_Combined_Width_mm,
           height = DeltaSVG_Combined_Height_mm,
           units  = "mm",
           system_fonts = list(sans = "Arial"));
    print(paste("  Saved PlotOfDelta Combined SVG:", CombinedSVGPath));

    # ------------------------------------------------------------------
    # Excel: raw single-cell TimeDeltaPriming values at Metric 5 peak time
    # One column per treatment (DMSO first, then non-DMSO by median desc).
    # Written into PlotOfDeltaDir alongside the SVGs.
    # ------------------------------------------------------------------
    PD_Wide <- PD_Slice %>%
      select(Uniq_Drug_Conc, TimeDeltaPriming) %>%
      group_by(Uniq_Drug_Conc) %>%
      mutate(CellIndex = row_number()) %>%
      ungroup() %>%
      pivot_wider(names_from  = Uniq_Drug_Conc,
                  values_from = TimeDeltaPriming) %>%
      select(-CellIndex) %>%
      select(any_of(PerturbOrder_PD));

    WB_PD <- createWorkbook();
    SheetName_PD <- paste0(ThisPeptide_PD, "_M5_", PeakTime_PD, "min");
    SheetName_PD <- substr(SheetName_PD, 1, 31);
    addWorksheet(WB_PD, SheetName_PD);
    writeData(WB_PD, SheetName_PD, PD_Wide);

    ExcelName_PD <- file.path(PlotOfDeltaDir,
                              paste0("OUTPUT_RawDelta_Metric5_",
                                     SafePeptide_PD, "_",
                                     PlateOfInt, "_", CellOfInt, ".xlsx"));
    saveWorkbook(WB_PD, ExcelName_PD, overwrite = TRUE);
    print(paste("  Saved PlotOfDelta raw-delta Excel:", ExcelName_PD));

  }  # end PlotOfDelta loop


  # ---------------------------------------------------------------------------
  # Build one PowerPoint deck per peptide
  # ---------------------------------------------------------------------------
  UniquePeptides <- sort(unique(TimeResolvedDF$Peptides));
  
  ThisPeptide <- "BIM"
  
  for (ThisPeptide in UniquePeptides) {
    
    print(paste("  Building PPTX for peptide:", ThisPeptide));
    
    PeptideData <- TimeResolvedDF %>% filter(Peptides == ThisPeptide);
    
    if (nrow(PeptideData) == 0) {
      print(paste("  SKIP -- no data for peptide:", ThisPeptide));
      next;
    }
    
    # -------------------------------------------------------------------------
    # Shared y-axis limits across ALL time points for this peptide.
    # Calculated once here so every slide in the deck is directly comparable.
    # A small 5% buffer is added above and below the observed range.
    # -------------------------------------------------------------------------
    YMin_Raw <- min(PeptideData$TimeDeltaPriming, na.rm = TRUE);
    YMax_Raw <- max(PeptideData$TimeDeltaPriming, na.rm = TRUE);
    YRange   <- YMax_Raw - YMin_Raw;
    YBuffer  <- YRange * 0.05;
    YMin     <- YMin_Raw - YBuffer;
    YMax     <- YMax_Raw + YBuffer;
    
    # -------------------------------------------------------------------------
    # Perturbation order: DMSO Uniq_Drug_Conc pinned first, then remaining
    # treatments ranked by their median TimeDeltaPriming (highest = most
    # primed, leftmost after DMSO). Consistent across all time points in
    # this deck.
    # Note: DMSO is identified via the Drug column because Uniq_Drug_Conc
    # includes a concentration suffix (e.g. "DMSO 0").
    # -------------------------------------------------------------------------
    DMSOCols_PPTX <- PeptideData %>%
      filter(Drug == "DMSO") %>%
      pull(Uniq_Drug_Conc) %>%
      unique();

    MedianByPerturb <- PeptideData %>%
      filter(Drug != "DMSO") %>%
      group_by(Uniq_Drug_Conc) %>%
      summarise(MedianDP = median(TimeDeltaPriming, na.rm = TRUE),
                .groups = "drop") %>%
      arrange(desc(MedianDP));

    PerturbOrder <- c(DMSOCols_PPTX, MedianByPerturb$Uniq_Drug_Conc);
    
    PeptideData$Uniq_Drug_Conc <- factor(PeptideData$Uniq_Drug_Conc,
                                         levels = PerturbOrder);
    
    # -------------------------------------------------------------------------
    # Build the deck: one officer pptx, landscape 10" x 7.5"
    # -------------------------------------------------------------------------
    Deck <- read_pptx();   # blank deck
    
    SortedTimes <- sort(unique(PeptideData$TimeMin));
    
    ThisTime <- 0;
    
    for (ThisTime in SortedTimes) {
      
      SlideData <- PeptideData %>% filter(TimeMin == ThisTime);
      
      if (nrow(SlideData) == 0) next;
      
      # Violin + boxplot, matching the style used in v8.
      # DMSO is always the leftmost violin (factor level 1).
      SlidePlot <- ggplot(SlideData,
                          aes(x = Uniq_Drug_Conc,
                              y = TimeDeltaPriming,
                              fill = Uniq_Drug_Conc)) +
        geom_violin(scale = "width", trim = FALSE, alpha = 0.6) +
        geom_boxplot(width = 0.1, outlier.size = 0.5, alpha = 0.8) +
        # Shared y-axis enforced here -- same limits on every slide.
        coord_cartesian(ylim = c(YMin, YMax)) +
        labs(title    = paste0(ThisPeptide,
                               "  |  Time: ", ThisTime, " min",
                               "  |  ", PlateOfInt, " - ", CellOfInt),
             subtitle = paste("Y-axis fixed across all time points:",
                              round(YMin, 3), "to", round(YMax, 3)),
             x        = "Perturbation",
             y        = "Time Delta Priming",
             fill     = "Condition") +
        theme_bw(base_size = 11) +
        theme(axis.text.x  = element_text(angle = 45, hjust = 1, vjust = 1),
              plot.title    = element_text(size = 12, face = "bold"),
              plot.subtitle = element_text(size = 9, colour = "grey40"),
              legend.position = "none");
      
      SlidePlot
      
      # Save the plot to a temporary PNG, then insert it into the slide as a
      # flat image. This is much faster than dml() for large numbers of slides
      # because ggsave() is quick and officer's image insertion is near-instant,
      # whereas dml() serialises the full ggplot object to DrawingML XML per slide.
      TempPNG <- tempfile(fileext = ".png");
      ggsave(filename = TempPNG, plot = SlidePlot,
             width = 9.2, height = 6.9, dpi = 150, units = "in");
      
      Deck <- add_slide(Deck, layout = "Blank", master = "Office Theme");
      Deck <- ph_with(Deck,
                      value    = external_img(TempPNG),
                      location = ph_location(left   = 0.4,
                                             top    = 0.3,
                                             width  = 9.2,
                                             height = 6.9));
      
      # Clean up the temp file immediately after insertion.
      file.remove(TempPNG);
      
      # Speaker note: record the time point and N cells per perturbation so
      # the slide is self-documenting without cluttering the plot area.
      NCells <- SlideData %>%
        group_by(Uniq_Drug_Conc) %>%
        summarise(N = n(), .groups = "drop") %>%
        mutate(Label = paste0(Uniq_Drug_Conc, " (n=", N, ")")) %>%
        pull(Label) %>%
        paste(collapse = "; ");
      
      Deck <- set_notes(Deck,
                        value    = paste0("Peptide: ", ThisPeptide,
                                          " | Time: ", ThisTime, " min",
                                          " | Plate: ", PlateOfInt,
                                          " | Cell: ", CellOfInt,
                                          "\nN cells -- ", NCells),
                        location = notes_location_type("body"));
    }
    
    # -------------------------------------------------------------------------
    # Save the deck
    # -------------------------------------------------------------------------
    SafePeptide <- gsub("[^A-Za-z0-9._-]", "_", ThisPeptide);
    PPTXName    <- file.path(PeakTimePrimingDir,
                             paste0("PLOT_TimeResolved_DeltaPriming_",
                                    SafePeptide, "_",
                                    PlateOfInt, "_", CellOfInt, ".pptx"));
    
    print(Deck, target = PPTXName)
    print(paste("  Saved:", PPTXName));
    
  } # end peptide loop
  
} # end batch loop
```
