## Supplementary material for "Ramp-up dynamic BH3 profiling expands rapid functional drug testing to solid tumor core biopsies": ZIP of RUDBP pipeline: TsunamiPlot_Primary_V4.R

```
## =============================================================================
## TsunamiPlot_Primary_V1.R
##
## PURPOSE:
##   Generate publication-quality tsunami heatmaps from
##   OUTPUT_TimeResolved_Tumor_<PlateID>_<CellID>.csv files produced by
##   PrimaryTumor_DeltaPriming (the tumour-cell-filtered time-resolved table).
##   Runs as a batch: one iteration per plate / tumour row in
##   Tsunami_Primary_Batch_Files.csv.
##
##   Adapted from TsunamiPlot_V11.R (cell line version).  Key differences:
##     - Input file is OUTPUT_TimeResolved_Tumor_* (pre-filtered to tumor cells;
##       no EpCam/PanCK filtering step needed here).
##     - Treatment column is Uniq_Drug_Conc (not UniquePerturb).
##     - Root directory is RUDBP_Primary (not RUDBP).
##
##   For each experiment, a per-experiment TsunamiPlot_Config.csv controls
##   which Uniq_Drug_Conc values are plotted, their display labels, and panel
##   order.  If no config is found the script plots every treatment.
##
##   This script does NO QC filtering, blink correction, or normalisation.
##   The OUTPUT_TimeResolved_Tumor CSV is the post-QC, tumor-only table and
##   is the only cell-data input.
##
## KEY COLUMNS USED FROM OUTPUT_TimeResolved_Tumor:
##   Uniq_Drug_Conc    : treatment label (used to select perturbations)
##   UniqWellPertObjID : unique per-cell identifier (one row = one heatmap row)
##   TimeMin           : elapsed time in minutes (x-axis)
##   Norm_TMRE         : normalised TMRE intensity 0-1 (fill colour)
##   Norm_TMRE_AUC     : per-cell AUC (used for AUC rank)
##   TMRELossTime      : per-cell TMRE loss time / halftime (used for LT rank)
##
## INPUT FILES:
## ---------------------------------------------------------------------------
## 1) Tsunami_Primary_Batch_Files.csv  (location: BatchFileDir, set below)
##    Two columns, one row per experiment:
##      PlateID  : plate number (e.g. 37690)
##      CellID   : tumour identifier (e.g. MMTV)
##
## 2) OUTPUT_TimeResolved_Tumor_<PlateID>_<CellID>.csv
##    Written by PrimaryTumor_DeltaPriming into:
##      MasterRootDir/<PlateID>/Analysis/<CellID>/
##
## 3) TsunamiPlot_Config.csv  (optional, per-experiment)
##    Placed in:
##      MasterRootDir/<PlateID>/Analysis/<CellID>/TsunamiPlot_Config.csv
##    Three columns:
##      Uniq_Drug_Conc : exact string matching Uniq_Drug_Conc in the data
##      Label          : display name used in SVG title and filename
##      Order          : integer (1 = first panel, 2 = second, ...)
##    If absent the script plots every Uniq_Drug_Conc, in alphabetical order.
##
## 4) INPUT_TimeScaler.csv  (optional, per-experiment)
##    Placed in:
##      MasterRootDir/<PlateID>/Analysis/<CellID>/INPUT_TimeScaler.csv
##    Three columns:
##      MinBetweenFrames  : minutes between successive imaging frames (e.g. 3 or 5)
##      TotalImagedFrames : total frames in the experiment AFTER any trimming (e.g. 55)
##      FramesPerPeptide  : number of frames allocated to each peptide block (e.g. 11)
##    When present the script computes LineInserts automatically, working backwards
##    from max(TimeMin) so that trimmed-frame offsets are handled correctly.
##      BlockDuration_min = FramesPerPeptide x MinBetweenFrames
##      NumBlocks         = round(TotalImagedFrames / FramesPerPeptide)
##      LineInserts       = max(TimeMin) - BlockDuration_min x (1 : NumBlocks-1)
##    If absent the script falls back to LineInserts_Default.
##
## OUTPUT FILES:
## ---------------------------------------------------------------------------
##   SVGs are written into per-peptide subfolders:
##     MasterRootDir/<PlateID>/Analysis/<CellID>/TsunamiPlots/<Peptide>/
##   Subfolders are created automatically, one per peptide in the data.
##   BIM and PUMA (or any other peptide combination) are always kept separate.
##
##   TSUNAMI_AUC_<PlateID>_<CellID>_<Peptide>_<Label>.svg
##     Cells ranked by Norm_TMRE_AUC (primary rank).
##
##   TSUNAMI_LT_<PlateID>_<CellID>_<Peptide>_<Label>.svg
##     Cells ranked by TMRELossTime (secondary rank, if GenerateSecondaryRank = TRUE).
##
##   TSUNAMI_Data_<PlateID>_<CellID>_<Peptide>.xlsx  (one per peptide subfolder)
##     Combined Excel workbook with one sheet per treatment x rank combination.
##     Sheet names: <Label>_AUC  and  <Label>_LT  (LT sheet only when
##     GenerateSecondaryRank = TRUE).
##     Layout: rows = time points (ascending), columns = individual cells
##     (left-to-right in ascending rank order, matching the y-axis in the SVG).
##     The first column is TimeMin.
##
## =============================================================================


################################################## LIBRARIES ###################

library(tidyverse);
library(vroom);
library(svglite);   # install once with: install.packages("svglite")
library(patchwork); # combine per-treatment panels into one combined SVG
library(openxlsx);  # install once with: install.packages("openxlsx")


# =============================================================================
# CONFIGURATION
# =============================================================================

# Top-level folder where Tsunami_Primary_Batch_Files.csv lives.
BatchFileDir <- "C:/RTDBP/RUDBP_Primary/BatchAnalysis/18-TsunamiPlot";

# Batch file name.
BatchFileName <- "Tsunami_Primary_Batch_Files.csv";

# Root directory under which each experiment's folder is constructed.
# TimeResolved Tumor CSV path: MasterRootDir/<PlateID>/Analysis/<CellID>/OUTPUT_TimeResolved_Tumor_...csv
# TsunamiPlots output:         MasterRootDir/<PlateID>/Analysis/<CellID>/TsunamiPlots/
MasterRootDir <- "C:/RTDBP/RUDBP_Primary";

# Name of the per-experiment config file (looked for in each experiment's folder).
TsunamiConfigFileName <- "TsunamiPlot_Config.csv";

# Name of the per-experiment time-scaler file (looked for in each experiment's folder).
# When present LineInserts are computed automatically from the frame timing.
# When absent the script falls back to LineInserts_Default.
TimeScalerFileName <- "INPUT_TimeScaler.csv";


# ---- Ranking -----------------------------------------------------------------

# Which metric to use as the PRIMARY rank (determines cell stacking order).
# "AUC"  : Norm_TMRE_AUC  (area under the TMRE curve; recommended)
# "LT"   : TMRELossTime   (TMRE loss / halftime)
PrimaryRank <- "AUC";

# Set TRUE to also generate the secondary-rank SVG alongside the primary.
GenerateSecondaryRank <- TRUE;


# ---- Vertical time-marker lines (plate-specific; see batch CSV) --------------

# Default LineInserts used when the batch CSV row has no LineInserts value.
# These typically mark experimental events (peptide / drug addition times).
# Set to c() to suppress guide lines by default.
LineInserts_Default <- c(17, 50, 83, 116);

# Appearance of guide lines (applied to all plates).
LineInsert_lwd   <- 0.5;
LineInsert_Color <- "black";

# Half-frame right-shift so each guide line sits at the RIGHT edge of the last
# frame in a block rather than through its centre (geom_raster centres tiles).
# Set to MinBetweenFrames/2 for auto-scaler experiments; the value here is used
# only when INPUT_TimeScaler.csv is absent and LineInserts_Default applies.
# For 3-min experiments: 3/2 = 1.5.  For 5-min experiments: 5/2 = 2.5.
LineInsert_Offset <- 1.5;


# ---- Cell downsampling -------------------------------------------------------

# Maximum cells per perturbation panel.  Random sample drawn if exceeded.
# Set to Inf to keep all cells.
MaxCells <- 500;

# Seed for reproducible downsampling.
DownsampleSeed <- 42;


# ---- Matched DMSO downsampling -----------------------------------------------
#
# DMSO wells often contain more cells than treated wells, which can visually
# dominate combined plots.  When GenerateMatchedDMSO = TRUE, the script produces
# ADDITIONAL SVGs for DMSO in which the cell count is capped at the maximum
# non-DMSO cell count observed for that peptide.  The standard (full) DMSO SVG
# is always produced as well.
#
# DMSOPatterns : character vector of substrings used to identify DMSO wells.
#                A well's Uniq_Drug_Conc is treated as DMSO if it contains any
#                of these strings (case-insensitive).  Add alternatives if your
#                data uses a different label (e.g. "Vehicle", "Veh").
# GenerateMatchedDMSO : set FALSE to skip the matched SVGs entirely.
#
GenerateMatchedDMSO <- TRUE;
DMSOPatterns        <- c("DMSO", "dmso", "Vehicle", "vehicle", "Veh ", "veh ");


# ---- Colour palette ----------------------------------------------------------
#
# PaletteChoice selects the fill colour ramp for Norm_TMRE (0 = low, 1 = high).
#
#   "ORIGINAL"  : red -> orange -> yellow -> green -> blue -> violet
#                 The ramp from the tertiary script. Visually striking;
#                 not CVD-safe.
#
#   "VIRIDIS"   : perceptually uniform, colorblind-safe, prints in greyscale.
#                 High TMRE = yellow; low TMRE = dark purple.
#                 Recommended for final publication.
#
#   "INFERNO"   : similar to viridis; high TMRE = pale yellow/white,
#                 low TMRE = black.  High contrast; prints very well.
#
#   "WHITEFIRE" : white (high TMRE) -> orange -> dark red (low TMRE).
#                 Intuitive "heat loss" reading.
#
PaletteChoice <- "ORIGINAL";

# Hex ramp for PaletteChoice = "ORIGINAL".  Edit colours here without touching
# any other code.
OriginalHex <- c("#FF0000",   # red         (high TMRE, high potential)
                 "#FFA500",   # orange
                 "#FFFF00",   # yellow
                 "#008000",   # green
                 "#9999ff",   # light blue
                 "#000066",   # dark blue
                 "#FF00CB");  # magenta/violet (low TMRE, depolarised)

# Hex ramp for PaletteChoice = "WHITEFIRE".
WhiteFireHex <- c("#FFFFFF",   # white  (high TMRE)
                  "#FFD580",   # pale gold
                  "#FF8C00",   # dark orange
                  "#CC2200",   # deep red
                  "#440000");  # near-black red (low TMRE, depolarised)


# ---- Figure dimensions -------------------------------------------------------

# Single-column width for Science Advances: ~88 mm.
# Double-column: ~180 mm.
FigWidth_mm  <- 88;

# Fixed height per panel (mm).  Set to NULL for automatic (scales with cell count).
FigHeight_mm <- 70;

# Base font size (pt).  Science Advances minimum is 5 pt; 7-8 pt recommended.
BaseFontSize_pt <- 12;


################################################## FUNCTIONS ###################

# BuildRank --------------------------------------------------------------------
# Given a per-cell summary data frame with a numeric column named RankMetric,
# sort ascending and assign integer rank 1..N.
# Returns the summary with an added "Rank" column.
BuildRank <- function(SummDF, RankMetric) {
  SummDF <- SummDF %>%
    arrange(!!sym(RankMetric)) %>%
    mutate(Rank = row_number());
  return(SummDF);
}


# IsDMSO -----------------------------------------------------------------------
# Returns TRUE if the treatment label matches any entry in DMSOPatterns.
# Used to identify DMSO / vehicle wells for matched downsampling.
IsDMSO <- function(label, patterns) {
  any(sapply(patterns, function(p) grepl(p, label, ignore.case = TRUE)));
}


# BuildPalette -----------------------------------------------------------------
# Return the appropriate ggplot2 scale_fill_* object for the chosen palette.
BuildPalette <- function(choice, originalHex, whitefireHex) {
  choice <- toupper(trimws(choice));
  SharedBreaks <- c(0, 0.5, 1);
  SharedLabels <- c("0", "0.5", "1");
  SharedName   <- "TMRE\nIntensity";
  SharedGuide  <- guide_colorbar(ticks = FALSE, frame.colour = NA);
  if (choice == "ORIGINAL") {
    return(scale_fill_gradientn(
      colours = rev(originalHex),
      limits  = c(0, 1),
      name    = SharedName,
      breaks  = SharedBreaks,
      labels  = SharedLabels,
      guide   = SharedGuide
    ));
  } else if (choice == "VIRIDIS") {
    return(scale_fill_viridis_c(
      option    = "viridis",
      limits    = c(0, 1),
      direction = 1,
      name      = SharedName,
      breaks    = SharedBreaks,
      labels    = SharedLabels,
      guide     = SharedGuide
    ));
  } else if (choice == "INFERNO") {
    return(scale_fill_viridis_c(
      option    = "inferno",
      limits    = c(0, 1),
      direction = 1,
      name      = SharedName,
      breaks    = SharedBreaks,
      labels    = SharedLabels,
      guide     = SharedGuide
    ));
  } else if (choice == "WHITEFIRE") {
    return(scale_fill_gradientn(
      colours = rev(whitefireHex),
      limits  = c(0, 1),
      name    = SharedName,
      breaks  = SharedBreaks,
      labels  = SharedLabels,
      guide   = SharedGuide
    ));
  } else {
    stop(paste("Unknown PaletteChoice:", choice,
               "-- must be ORIGINAL, VIRIDIS, INFERNO, or WHITEFIRE."));
  }
}


# MakeTsunamiPlot --------------------------------------------------------------
# Build and return one ggplot tsunami heatmap.
#   LongDF           : long-format data for ONE perturbation (all timepoints)
#   RankSummDF       : per-cell summary with Rank column already assigned
#   RankLabel        : string for y-axis label  ("AUC" or "Loss Time")
#   DisplayLabel     : perturbation display name used in the SVG title
#   LineInserts      : numeric vector of guide-line time points (or NULL)
#   PalScale         : ggplot2 scale_fill_* from BuildPalette()
#   BaseFontSize     : base font size in pt
#   LineInsert_lwd   : guide-line thickness
#   LineInsert_Color : guide-line colour
MakeTsunamiPlot <- function(LongDF, RankSummDF, RankLabel, DisplayLabel,
                            LineInserts, PalScale, BaseFontSize,
                            LineInsert_lwd, LineInsert_Color) {

  # Join rank onto long data; drop any cell not in the rank table.
  PlotDF <- LongDF %>%
    left_join(RankSummDF %>% select(UniqWellPertObjID, Rank),
              by = "UniqWellPertObjID") %>%
    filter(!is.na(Rank));

  MaxRank <- max(PlotDF$Rank, na.rm = TRUE);
  MaxTime <- max(PlotDF$TimeMin, na.rm = TRUE);

  p <- ggplot(PlotDF, aes(x = TimeMin, y = Rank, fill = Norm_TMRE)) +
    geom_raster() +
    PalScale +
    labs(
      title = DisplayLabel,
      x     = "Time (min)",
      y     = "Cell"
    ) +
    scale_x_continuous(limits = c(0, MaxTime), expand = c(0, 0), breaks = seq(0, MaxTime, by = 30)) +
    scale_y_continuous(expand = c(0, 0),
                       breaks = pretty(c(1, MaxRank), n = 4)) +
    theme(
      panel.background  = element_blank(),
      plot.background   = element_blank(),
      panel.grid.major  = element_blank(),
      panel.grid.minor  = element_blank(),
      axis.line         = element_blank(),          # no axis lines -- open style
      axis.ticks        = element_line(linewidth = 0.25, colour = "black"),
      axis.ticks.length = unit(1.5, "pt"),
      text              = element_text(size = BaseFontSize,
                                       family = "Arial", colour = "black"),
      axis.text         = element_text(size = BaseFontSize,
                                       family = "Arial", colour = "black"),
      axis.title        = element_text(size = BaseFontSize,
                                       family = "Arial", colour = "black"),
      plot.title        = element_text(size = BaseFontSize + 1,
                                       family = "Arial", colour = "black",
                                       face = "bold", hjust = 0),
      legend.text       = element_text(size = BaseFontSize - 0.5,
                                       family = "Arial", colour = "black"),
      legend.title      = element_text(size = BaseFontSize,
                                       family = "Arial", colour = "black",
                                       hjust = 0.5),
      legend.key.height = unit(20, "pt"),
      legend.key.width  = unit(15, "pt"),
      legend.position   = "right",
      plot.margin       = margin(t = 4, r = 4, b = 2, l = 0, unit = "pt")
    );

  # Vertical guide lines.
  if (!is.null(LineInserts) && length(LineInserts) > 0) {
    LineDF <- data.frame(x = LineInserts);
    p <- p +
      geom_segment(
        data        = LineDF,
        aes(x = x, xend = x, y = 0, yend = MaxRank),
        inherit.aes = FALSE,
        colour      = LineInsert_Color,
        linewidth   = LineInsert_lwd
      );
  }

  return(p);
}


# SaveSVG ----------------------------------------------------------------------
# Save a ggplot as an SVG at the given dimensions.
SaveSVG <- function(plot, filepath, width_mm, height_mm) {
  ggsave(
    filename     = filepath,
    plot         = plot,
    device       = svglite::svglite,
    width        = width_mm,
    height       = height_mm,
    units        = "mm",
    system_fonts = list(sans = "Arial")
  );
  print(paste("  Saved:", filepath));
}


# GetTsunamiDir ----------------------------------------------------------------
# Construct the TsunamiPlots output subfolder path for a plate / tumour / peptide.
# Each peptide gets its own subfolder so BIM and PUMA SVGs never mix.
GetTsunamiDir <- function(PlateID, CellID, Peptide) {
  file.path(MasterRootDir, PlateID, "Analysis", CellID, "TsunamiPlots", Peptide);
}

# GetFolderOfInt ---------------------------------------------------------------
# Construct the experiment folder path for a plate / cell-line.
GetFolderOfInt <- function(PlateID, CellID) {
  file.path(MasterRootDir, PlateID, "Analysis", CellID);
}


################################################## MAIN PROGRAM ################

# ---- Load batch file ---------------------------------------------------------
setwd(BatchFileDir);
BatchFiles <- vroom(BatchFileName, col_types = cols(
  PlateID = col_character(),
  CellID  = col_character()
));
NumBatch <- nrow(BatchFiles);
print(paste("Tsunami batch loaded:", NumBatch, "experiment(s)."));

# ---- Build palette scale object (shared across all plates and perturbations) -
PalScale <- BuildPalette(PaletteChoice, OriginalHex, WhiteFireHex);

# ---- Placeholder for the loop -----------------------------------------------
BatchInd <- 1;

# =============================================================================
# MAIN LOOP -- one iteration per experiment row in the batch file
# =============================================================================
for (BatchInd in 1:NumBatch) {

  PlateOfInt <- as.character(BatchFiles$PlateID[BatchInd]);
  CellOfInt  <- as.character(BatchFiles$CellID[BatchInd]);

  print(paste("---- Processing:", PlateOfInt, "/", CellOfInt, "----"));

  FolderOfInt  <- GetFolderOfInt(PlateOfInt, CellOfInt);

  # ---- Validate experiment folder --------------------------------------------
  if (!dir.exists(FolderOfInt)) {
    print(paste("SKIP -- experiment folder not found:", FolderOfInt));
    next;
  }
  # Per-peptide TsunamiPlots subfolders are created inside the peptide loop.

  # ---- Load per-experiment TsunamiPlot_Config.csv ----------------------------
  ConfigPath <- file.path(FolderOfInt, TsunamiConfigFileName);
  if (file.exists(ConfigPath)) {
    ConfigDF <- vroom(ConfigPath, col_types = cols(
      Uniq_Drug_Conc = col_character(),
      Label          = col_character(),
      Order          = col_integer()
    ), show_col_types = FALSE);
    ConfigDF <- ConfigDF %>% arrange(Order);
    print(paste("Config loaded:", nrow(ConfigDF), "perturbation(s) to plot."));
  } else {
    ConfigDF <- NULL;
    print(paste("No", TsunamiConfigFileName, "found -- will plot all perturbations."));
  }

  # ---- Load per-experiment INPUT_TimeScaler.csv (optional) -------------------
  # Drives automatic computation of LineInserts inside the perturbation loop.
  # If absent, the script falls back to LineInserts_Default.
  TimeScalerPath <- file.path(FolderOfInt, TimeScalerFileName);
  if (file.exists(TimeScalerPath)) {
    TimeScalerDF <- vroom(TimeScalerPath, col_types = cols(
      MinBetweenFrames  = col_double(),
      TotalImagedFrames = col_double(),
      FramesPerPeptide  = col_double()
    ), show_col_types = FALSE);
    TS_MinBetweenFrames  <- TimeScalerDF$MinBetweenFrames[1];
    TS_TotalImagedFrames <- TimeScalerDF$TotalImagedFrames[1];
    TS_FramesPerPeptide  <- TimeScalerDF$FramesPerPeptide[1];
    UseTimeScaler <- TRUE;
    print(paste("TimeScaler loaded: MinBetweenFrames =", TS_MinBetweenFrames,
                "| TotalImagedFrames =", TS_TotalImagedFrames,
                "| FramesPerPeptide =", TS_FramesPerPeptide));
  } else {
    UseTimeScaler <- FALSE;
    print(paste("No", TimeScalerFileName, "found -- LineInserts will use default:",
                paste(LineInserts_Default, collapse = ", ")));
  }

  # ---- Load OUTPUT_TimeResolved_Tumor CSV ------------------------------------
  TimeResolvedCSVName <- paste0("OUTPUT_TimeResolved_Tumor_",
                                PlateOfInt, "_", CellOfInt, ".csv");
  TimeResolvedPath    <- file.path(FolderOfInt, TimeResolvedCSVName);

  if (!file.exists(TimeResolvedPath)) {
    print(paste("SKIP -- time-resolved CSV not found:", TimeResolvedPath));
    next;
  }

  AllData <- as.data.frame(vroom(TimeResolvedPath, show_col_types = FALSE));
  print(paste("Loaded:", TimeResolvedCSVName,
              "(", nrow(AllData), "rows,",
              n_distinct(AllData$Uniq_Drug_Conc), "treatments )"));

  # ---- Build treatment list --------------------------------------------------
  # Used to determine which Uniq_Drug_Conc values to plot (and their labels /
  # order).  Built once here; the same list is reused inside each peptide loop.
  if (!is.null(ConfigDF)) {
    PerturbList <- ConfigDF;
  } else {
    # No config: plot everything, alphabetical order.
    UniqueTreatments <- sort(unique(AllData$Uniq_Drug_Conc));
    PerturbList <- data.frame(
      Uniq_Drug_Conc   = UniqueTreatments,
      Label            = UniqueTreatments,
      Order            = seq_along(UniqueTreatments),
      stringsAsFactors = FALSE
    );
  }

  # ---- Loop over peptides ----------------------------------------------------
  # Each peptide in the data is processed independently so that BIM and PUMA
  # (or any other peptide combination) never share a heatmap panel or a
  # combined SVG.  Each peptide gets its own TsunamiPlots/<Peptide>/ subfolder.
  PeptideList <- sort(unique(AllData$Peptides));
  print(paste("Peptides found:", paste(PeptideList, collapse = ", ")));

  for (ThisPeptide in PeptideList) {

    print(paste("-- Peptide:", ThisPeptide, "--"));

    # Data subset for this peptide only.
    PeptideData <- AllData %>% filter(Peptides == ThisPeptide);

    if (nrow(PeptideData) == 0) {
      print(paste("  WARNING: no data for peptide:", ThisPeptide, "-- skipping."));
      next;
    }

    # Per-peptide output subfolder.
    TsunamiDir <- GetTsunamiDir(PlateOfInt, CellOfInt, ThisPeptide);
    if (!dir.exists(TsunamiDir)) {
      dir.create(TsunamiDir, recursive = TRUE);
      print(paste("  Created subfolder:", TsunamiDir));
    }

    # ---- Workbook for tsunami data export (one per peptide) -------------------
    WB_Tsunami <- createWorkbook();
    HeaderStyle_T <- createStyle(fontName = "Arial", fontSize = 10,
                                 textDecoration = "Bold",
                                 fgFill = "#DDEEFF",
                                 border = "Bottom");
    DataStyle_T   <- createStyle(fontName = "Arial", fontSize = 10,
                                 numFmt  = "0.0000");

    # ---- Collectors for combined multi-treatment SVGs (per peptide) ----------
    CombinedPlots_Primary   <- list();
    CombinedPlots_Secondary <- list();
    CombinedHeights_Primary   <- numeric(0);
    CombinedHeights_Secondary <- numeric(0);

    # ---- Compute matched DMSO cap (per peptide) ------------------------------
    # For each non-DMSO treatment, count unique cells in this peptide subset.
    # The cap = max of those counts, bounded by MaxCells.
    # Computed once here and reused when the DMSO treatment is processed below.
    if (GenerateMatchedDMSO) {
      NonDMSOCounts <- c();
      for (pi_scan in seq_len(nrow(PerturbList))) {
        lbl_scan <- PerturbList$Uniq_Drug_Conc[pi_scan];
        if (!IsDMSO(lbl_scan, DMSOPatterns)) {
          n_scan <- n_distinct(
            (PeptideData %>% filter(Uniq_Drug_Conc == lbl_scan))$UniqWellPertObjID
          );
          NonDMSOCounts <- c(NonDMSOCounts, n_scan);
        }
      }
      if (length(NonDMSOCounts) > 0 && max(NonDMSOCounts) > 0) {
        MatchedDMSOCap <- min(max(NonDMSOCounts), MaxCells);
        print(paste("  Matched DMSO cap for peptide", ThisPeptide, ":",
                    MatchedDMSOCap, "cells (max non-DMSO =", max(NonDMSOCounts), ")"));
      } else {
        MatchedDMSOCap <- NULL;
        print(paste("  No non-DMSO treatments found for matched DMSO cap -- skipping matched SVGs."));
      }
    } else {
      MatchedDMSOCap <- NULL;
    }

    # ---- Loop over treatments ------------------------------------------------
    set.seed(DownsampleSeed);

    for (pi in seq_len(nrow(PerturbList))) {

      ThisTreatment <- PerturbList$Uniq_Drug_Conc[pi];
      ThisLabel     <- PerturbList$Label[pi];

      print(paste0("  Treatment ", pi, "/", nrow(PerturbList),
                   ": ", ThisLabel, " [", ThisTreatment, "]"));

      # Filter to this peptide x treatment combination.
      PertDF <- PeptideData %>% filter(Uniq_Drug_Conc == ThisTreatment);

      if (nrow(PertDF) == 0) {
        print(paste("  WARNING: no data for Uniq_Drug_Conc:", ThisTreatment,
                    "in peptide:", ThisPeptide, "-- skipping."));
        next;
      }

      # ---- Compute LineInserts for this treatment ---------------------------
      # Work backwards from max(TimeMin) so any frame-trimming offset is absorbed.
      # Each line is shifted right by half a frame width so it falls at the RIGHT
      # edge of the last frame in a block (geom_raster centres tiles on TimeMin).
      if (UseTimeScaler) {
        MaxTimeInData     <- max(PertDF$TimeMin, na.rm = TRUE);
        BlockDuration_min <- TS_FramesPerPeptide * TS_MinBetweenFrames;
        HalfFrame         <- TS_MinBetweenFrames / 2;
        NumBlocks         <- round(TS_TotalImagedFrames / TS_FramesPerPeptide);
        NumTransitions    <- NumBlocks - 1L;
        if (NumTransitions > 0) {
          RawInserts      <- MaxTimeInData - BlockDuration_min * seq_len(NumTransitions);
          # Shift to right edge of the tile, then drop any that fall at/before 0.
          ThisLineInserts <- sort((RawInserts + HalfFrame)[RawInserts > 0]);
        } else {
          ThisLineInserts <- NULL;
        }
        print(paste("  LineInserts (auto, right-edge):", paste(round(ThisLineInserts, 1), collapse = ", ")));
      } else {
        ThisLineInserts <- LineInserts_Default + LineInsert_Offset;
        print(paste("  LineInserts (default, right-edge):", paste(ThisLineInserts, collapse = ", ")));
      }

      # Per-cell summary: one row per cell.
      # Norm_TMRE_AUC and Norm_TMRE_LT are the same for every row of a given cell,
      # so first() is sufficient.
      CellSumm <- PertDF %>%
        group_by(UniqWellPertObjID) %>%
        summarise(
          Norm_TMRE_AUC = first(Norm_TMRE_AUC),
          TMRELossTime  = first(TMRELossTime),
          .groups       = "drop"
        );

      TotalCells <- nrow(CellSumm);
      print(paste("  Total cells:", TotalCells));

      # Downsample if needed.
      if (is.finite(MaxCells) && TotalCells > MaxCells) {
        CellSumm <- CellSumm %>% sample_n(MaxCells);
        print(paste("  Downsampled to:", MaxCells, "cells (seed =", DownsampleSeed, ")"));
      }

      # Filter long data to the sampled cells only.
      PertDF <- PertDF %>% filter(UniqWellPertObjID %in% CellSumm$UniqWellPertObjID);

      # Assign ranks.
      SummAUC <- BuildRank(CellSumm, "Norm_TMRE_AUC");
      SummLT  <- BuildRank(CellSumm, "TMRELossTime");

      # Figure height: fixed if set, otherwise auto-scaled from cell count.
      NCells <- nrow(CellSumm);
      if (is.null(FigHeight_mm)) {
        ThisHeight <- min(200, max(40, NCells * 0.1));
      } else {
        ThisHeight <- FigHeight_mm;
      }

      # Safe label for filenames: replace whitespace and special chars.
      SafeLabel   <- gsub("[^A-Za-z0-9_-]", "_", ThisLabel);
      SafePeptide <- gsub("[^A-Za-z0-9_-]", "_", ThisPeptide);

      # File name prefix: PlateID + CellID + Peptide so SVGs are unambiguous.
      FilePrefix <- paste0("TSUNAMI_", PlateOfInt, "_", CellOfInt, "_",
                           SafePeptide, "_");

      # Resolve primary / secondary rank objects and labels.
      if (PrimaryRank == "AUC") {
        PrimaryLabel  <- "AUC";    PrimaryRankDF  <- SummAUC;
        SecondLabel   <- "LT";     SecondRankDF   <- SummLT;
      } else {
        PrimaryLabel  <- "LT";     PrimaryRankDF  <- SummLT;
        SecondLabel   <- "AUC";    SecondRankDF   <- SummAUC;
      }

      # ---- Primary SVG -------------------------------------------------------
      pPrimary <- MakeTsunamiPlot(
        LongDF           = PertDF,
        RankSummDF       = PrimaryRankDF,
        RankLabel        = PrimaryLabel,
        DisplayLabel     = paste0(ThisLabel, " (", ThisPeptide, ")"),
        LineInserts      = ThisLineInserts,
        PalScale         = PalScale,
        BaseFontSize     = BaseFontSize_pt,
        LineInsert_lwd   = LineInsert_lwd,
        LineInsert_Color = LineInsert_Color
      );

      PrimaryPath <- file.path(TsunamiDir,
                               paste0(FilePrefix, PrimaryLabel, "_", SafeLabel, ".svg"));
      SaveSVG(pPrimary, PrimaryPath, FigWidth_mm, ThisHeight);

      # ---- Secondary SVG (optional) ------------------------------------------
      if (GenerateSecondaryRank) {
        pSecondary <- MakeTsunamiPlot(
          LongDF           = PertDF,
          RankSummDF       = SecondRankDF,
          RankLabel        = SecondLabel,
          DisplayLabel     = paste0(ThisLabel, " (", ThisPeptide, ")"),
          LineInserts      = ThisLineInserts,
          PalScale         = PalScale,
          BaseFontSize     = BaseFontSize_pt,
          LineInsert_lwd   = LineInsert_lwd,
          LineInsert_Color = LineInsert_Color
        );

        SecondaryPath <- file.path(TsunamiDir,
                                   paste0(FilePrefix, SecondLabel, "_", SafeLabel, ".svg"));
        SaveSVG(pSecondary, SecondaryPath, FigWidth_mm, ThisHeight);
      }

      # ---- Matched DMSO SVGs (DMSO wells only, capped at MatchedDMSOCap) -----
      # Produced in addition to the standard SVGs; file names include "_MATCHED".
      # Skipped if this treatment is not DMSO, or if no cap was computed.
      if (GenerateMatchedDMSO &&
          !is.null(MatchedDMSOCap) &&
          IsDMSO(ThisTreatment, DMSOPatterns) &&
          MatchedDMSOCap < TotalCells) {

        set.seed(DownsampleSeed);
        CellSumm_M <- CellSumm %>% sample_n(MatchedDMSOCap);
        PertDF_M   <- PertDF %>%
          filter(UniqWellPertObjID %in% CellSumm_M$UniqWellPertObjID);
        SummAUC_M  <- BuildRank(CellSumm_M, "Norm_TMRE_AUC");
        SummLT_M   <- BuildRank(CellSumm_M, "TMRELossTime");

        if (PrimaryRank == "AUC") {
          PrimRankDF_M <- SummAUC_M; SecRankDF_M <- SummLT_M;
        } else {
          PrimRankDF_M <- SummLT_M;  SecRankDF_M <- SummAUC_M;
        }

        MatchedHeight <- if (is.null(FigHeight_mm)) {
          min(200, max(40, MatchedDMSOCap * 0.1));
        } else { FigHeight_mm; }

        MatchedLabel <- paste0(ThisLabel, " (", ThisPeptide, ") [n=", MatchedDMSOCap, "]");

        pPrim_M <- MakeTsunamiPlot(
          LongDF = PertDF_M, RankSummDF = PrimRankDF_M,
          RankLabel = PrimaryLabel, DisplayLabel = MatchedLabel,
          LineInserts = ThisLineInserts, PalScale = PalScale,
          BaseFontSize = BaseFontSize_pt,
          LineInsert_lwd = LineInsert_lwd, LineInsert_Color = LineInsert_Color
        );
        SaveSVG(pPrim_M,
                file.path(TsunamiDir, paste0(FilePrefix, PrimaryLabel, "_", SafeLabel, "_MATCHED.svg")),
                FigWidth_mm, MatchedHeight);

        if (GenerateSecondaryRank) {
          pSec_M <- MakeTsunamiPlot(
            LongDF = PertDF_M, RankSummDF = SecRankDF_M,
            RankLabel = SecondLabel, DisplayLabel = MatchedLabel,
            LineInserts = ThisLineInserts, PalScale = PalScale,
            BaseFontSize = BaseFontSize_pt,
            LineInsert_lwd = LineInsert_lwd, LineInsert_Color = LineInsert_Color
          );
          SaveSVG(pSec_M,
                  file.path(TsunamiDir, paste0(FilePrefix, SecondLabel, "_", SafeLabel, "_MATCHED.svg")),
                  FigWidth_mm, MatchedHeight);
        }

        print(paste("  Matched DMSO SVG(s) saved (", MatchedDMSOCap, "cells )."));
      }

      # ---- Write data sheets to workbook ---------------------------------------
      AddTsunamiSheet <- function(LongDF, RankSummDF, SheetName) {
        PlotDF_W <- LongDF %>%
          inner_join(RankSummDF %>% select(UniqWellPertObjID, Rank),
                     by = "UniqWellPertObjID") %>%
          arrange(TimeMin, Rank);
        CellOrder <- RankSummDF %>% arrange(Rank) %>% pull(UniqWellPertObjID);
        WideDF <- PlotDF_W %>%
          select(TimeMin, UniqWellPertObjID, Norm_TMRE) %>%
          pivot_wider(names_from  = UniqWellPertObjID,
                      values_from = Norm_TMRE) %>%
          arrange(TimeMin) %>%
          select(TimeMin, any_of(CellOrder));
        SheetName <- substr(SheetName, 1, 31);
        addWorksheet(WB_Tsunami, SheetName);
        writeData(WB_Tsunami, SheetName, WideDF, headerStyle = HeaderStyle_T);
        addStyle(WB_Tsunami, SheetName, DataStyle_T,
                 rows = seq_len(nrow(WideDF)) + 1,
                 cols = seq_len(ncol(WideDF)),
                 gridExpand = TRUE);
        setColWidths(WB_Tsunami, SheetName, cols = seq_len(ncol(WideDF)),
                    widths = "auto");
        freezePane(WB_Tsunami, SheetName, firstRow = TRUE);
      }

      AddTsunamiSheet(PertDF, PrimaryRankDF,
                      paste0(substr(SafeLabel, 1, 27), "_", PrimaryLabel));
      if (GenerateSecondaryRank) {
        AddTsunamiSheet(PertDF, SecondRankDF,
                        paste0(substr(SafeLabel, 1, 29), "_", SecondLabel));
      }

      # ---- Collect plots for combined SVGs -----------------------------------
      # Strip the x-axis title from all but the last panel; the combined layout
      # shares one x-axis label at the bottom.  The title (DisplayLabel) is kept
      # on every panel so each treatment is self-labelling in the stack.
      pPrimary_Collected <- pPrimary + labs(x = NULL);
      CombinedPlots_Primary[[length(CombinedPlots_Primary) + 1]]   <- pPrimary_Collected;
      CombinedHeights_Primary[length(CombinedHeights_Primary) + 1] <- ThisHeight;

      if (GenerateSecondaryRank) {
        pSecondary_Collected <- pSecondary + labs(x = NULL);
        CombinedPlots_Secondary[[length(CombinedPlots_Secondary) + 1]]   <- pSecondary_Collected;
        CombinedHeights_Secondary[length(CombinedHeights_Secondary) + 1] <- ThisHeight;
      }

    } # end loop over treatments

    # ---- Save tsunami data workbook (per peptide) ------------------------------
    ExcelPath_T <- file.path(TsunamiDir,
                             paste0("TSUNAMI_Data_", PlateOfInt, "_", CellOfInt,
                                    "_", SafePeptide, ".xlsx"));
    saveWorkbook(WB_Tsunami, ExcelPath_T, overwrite = TRUE);
    print(paste("  Saved tsunami data workbook:", ExcelPath_T));

    # ---- Combined SVGs: all treatments for THIS PEPTIDE stacked --------------
    # One combined file per peptide per rank metric.
    FilePrefix_Combined <- paste0("TSUNAMI_", PlateOfInt, "_", CellOfInt, "_",
                                  SafePeptide, "_");

    if (length(CombinedPlots_Primary) > 0) {
      NPanel_P <- length(CombinedPlots_Primary);
      CombinedPlots_Primary[[NPanel_P]] <- CombinedPlots_Primary[[NPanel_P]] +
        labs(x = "Time (min)");

      Combined_P <- wrap_plots(CombinedPlots_Primary, ncol = 1,
                               heights = CombinedHeights_Primary) +
        plot_annotation(
          theme = theme(plot.background = element_blank())
        );

      CombinedPath_P <- file.path(TsunamiDir,
                                  paste0(FilePrefix_Combined, PrimaryRank,
                                         "_AllTreatments.svg"));
      TotalHeight_P  <- sum(CombinedHeights_Primary);
      ggsave(
        filename     = CombinedPath_P,
        plot         = Combined_P,
        device       = svglite::svglite,
        width        = FigWidth_mm,
        height       = TotalHeight_P,
        units        = "mm",
        system_fonts = list(sans = "Arial")
      );
      print(paste("  Saved combined", PrimaryRank, "SVG:", CombinedPath_P));
    }

    if (GenerateSecondaryRank && length(CombinedPlots_Secondary) > 0) {
      NPanel_S <- length(CombinedPlots_Secondary);
      CombinedPlots_Secondary[[NPanel_S]] <- CombinedPlots_Secondary[[NPanel_S]] +
        labs(x = "Time (min)");

      Combined_S <- wrap_plots(CombinedPlots_Secondary, ncol = 1,
                               heights = CombinedHeights_Secondary) +
        plot_annotation(
          theme = theme(plot.background = element_blank())
        );

      SecondaryRankLabel <- if (PrimaryRank == "AUC") "LT" else "AUC";
      CombinedPath_S <- file.path(TsunamiDir,
                                  paste0(FilePrefix_Combined, SecondaryRankLabel,
                                         "_AllTreatments.svg"));
      TotalHeight_S  <- sum(CombinedHeights_Secondary);
      ggsave(
        filename     = CombinedPath_S,
        plot         = Combined_S,
        device       = svglite::svglite,
        width        = FigWidth_mm,
        height       = TotalHeight_S,
        units        = "mm",
        system_fonts = list(sans = "Arial")
      );
      print(paste("  Saved combined", SecondaryRankLabel, "SVG:", CombinedPath_S));
    }

    print(paste("  -- Peptide", ThisPeptide, "complete --"));

  } # end loop over peptides

  print(paste("---- Done:", PlateOfInt, "/", CellOfInt,
              "-- SVGs written to:", TsunamiDir, "----"));

} # end loop over batch


print("=== TsunamiPlot_Primary_V1.R complete ===");


## =============================================================================
## EXAMPLE Tsunami_Primary_Batch_Files.csv
## (save with comma delimiter; two columns only)
##
## PlateID,CellID
## 37690,MMTV
## 37691,MMTV
##
## LineInserts are computed automatically when INPUT_TimeScaler.csv is present
## in the experiment folder; otherwise LineInserts_Default is used.
##
## EXAMPLE INPUT_TimeScaler.csv
## (place one copy in each experiment folder; columns are self-describing)
##
## MinBetweenFrames,TotalImagedFrames,FramesPerPeptide
## 3,55,11
##
## With these values and max(TimeMin) = 159:
##   BlockDuration = 11 x 3 = 33 min
##   NumBlocks     = 55 / 11 = 5  =>  4 transition lines
##   LineInserts   = 159 - 33*(1:4) = c(126, 93, 60, 27)  [sorted: c(27,60,93,126)]
##
## =============================================================================
##
## EXAMPLE TsunamiPlot_Config.csv
## (place in MasterRootDir/<PlateID>/Analysis/<CellID>/)
##
## Uniq_Drug_Conc,Label,Order
## DMSO 0,DMSO,1
## ABT-263 1000,ABT-263 1000 nM,2
## ABT-199 1000,ABT-199 1000 nM,3
##
## =============================================================================
```
